# High-resolution prediction and *in silico* mutagenesis of 3D genome structure in unseen cell types

**DOI:** 10.64898/2026.12.04.771483

**Authors:** Xu Yan, Masahiro Nagano, Benson Weng, Clarice K. Y. Hong, Feiya Ou, Anders S. Hansen

## Abstract

Cell types share nearly identical genomes, yet establish distinct gene expression programs partly through cell-type-specific enhancer–promoter (E–P) loops ^1–4^. Ultra-high-resolution 3D genome mapping requires deep sequencing of millions of cells, leaving rare developmental and disease states experimentally inaccessible ^5,6^. Predicting how DNA sequence changes reshape these interactions is an even greater challenge. Here we show that XChroma, trained only on mouse embryonic stem cell Micro-C, accurately predicts 1-kb-resolution 3D contact maps in unseen human cell types and across mouse differentiation without contact-model fine-tuning. Combining XChroma with cell-type-specific sequence-to-accessibility predictors enables *in silico* mutagenesis from DNA sequence alone in unseen cell types. XChroma predicts E–P loops formed by synthetic DNA insertions that AlphaGenome ^7^ cannot, and predicts structural changes following regulatory editing in human cells. During germline differentiation, we experimentally validated the functional importance of two regulatory elements implicated by XChroma-predicted E–P loops at the *T* (*Brachyury*) locus, as their deletion reduced early *T* expression and impaired germline specification. XChroma also predicts chromatin reorganization following acute CTCF depletion when provided with corresponding accessibility changes. Together, XChroma enables prediction of the 3D consequences of regulatory DNA edits in unseen cell types, thereby facilitating the discovery of functionally important regulatory elements.

## Introduction

Proper regulation of gene expression is essential for cell function, and dysregulation of gene expression is a primary cause of disease ^1,8^. Enhancers are the primary units of gene control in mammals and are often located distally to their target genes in the genome^1,8,9^. Understanding mammalian gene regulation therefore requires understanding cell-type-specific 3D genome structure: which enhancers loop to which promoters ^9^, and which enhancers and promoters reside within the same topologically associating domain (TAD) ^10–12^. This is important because recent studies have shown that 3D genome structure at the fine-scale relevant to gene regulation is highly cell-type specific ^13^.

Micro-C enables high-resolution genome-wide 3D genome mapping and captures all known 3D features, including A/B compartments, TADs, structural CTCF–cohesin loops, cis-regulatory loops involving enhancers and promoters (E–P, E–E, and P–P), stripes, and microcompartments ^2,3,5,14,15^. Achieving this requires extremely deep sequencing, however: the deepest genome-wide map reported to date reaches 54 billion unique ligations ^6^, which in turn requires hundreds of millions of cells and hundreds of billions of sequencing reads ^16^. This is in principle possible in cell lines, though it requires immense resources^4,6^. However, the requirement for tens-to-hundreds of millions of homogeneous cells makes high-resolution mapping infeasible for rare populations during development or in heterogeneous clinical specimens.

Deep learning offers a potential solution. Recent advances have demonstrated accurate cross-cell-type 3D map prediction and *in silico* mutagenesis, which predicts the structural consequences of DNA edits without generating each edit experimentally^17^. Current 3D genome prediction models fall into three broad categories.

First, DNA-sequence-based models, including AlphaGenome, DeepC, Akita, and Orca, predict contact maps and enable *in silico* mutagenesis^7,18–26^. However, DNA-sequence-based models intrinsically cannot predict unseen cell types because all cell types have the same DNA sequence.

Second, epigenomics-based models, including Epiphany, CAESAR, and Cleopatra, overcome this limitation and can predict cell-type-specific maps^13,27–31^. However, a major limitation of epigenomics-based models is that they are DNA-sequence blind and thus cannot perform *in silico* mutagenesis.

Third, hybrid models, including EPCOT and C.Origami, combine DNA sequence with epigenomic tracks for cross-cell-type prediction ^32–34^. ChromaFold combines single-cell accessibility and co-accessibility with sequence-derived CTCF motifs to predict maps^35^; other models integrate sequence or sequence-derived features with epigenomic signals to predict selected interactions ^36–39^.

Despite these advances, no model exists that simultaneously enables: (1) accurate 3D map prediction at high resolution (1-kb bins over 1-Mb windows); (2) cross-cell-type as well as cross-species (mouse-to-human) prediction; (3) *in silico* mutagenesis in unseen cell types; and (4) experimentally validated predictions across diverse cell types and species.

Here we report XChroma, which combines these four capabilities. XChroma is a convolutional model that takes DNA sequence and chromatin accessibility (ATAC-seq) as input and predicts 3D maps at 1-kb resolution. To capture long-range dependencies efficiently, the XChroma decoder replaces fixed dilated convolution with dilated convolution with learnable spacings (DCLS) ^40^. Trained only on mouse embryonic stem cell (mESC) Micro-C data ^6^, XChroma generalizes to unseen cell types and species (mouse-to-human) without fine-tuning, outperforming models trained on human 3D genomics data across most benchmark metrics in unseen human cell types. Accessibility distillation couples cell-specific sequence-to-accessibility models to XChroma with fixed model weights, enabling DNA-only prediction and *in silico* mutagenesis in unseen cell types. We establish this capability with regulatory-element insertions and CTCF-site edits, then connect predicted contact changes to developmental regulation and the structural response to acute perturbation. Together, these applications extend high-resolution 3D genome analysis to cellular systems beyond the reach of comprehensive experimental mapping.

## Results

### XChroma predicts contact maps zero-shot across cell types and species

To predict 3D genome structure at high resolution across cell types and species, we developed XChroma, a convolutional model that couples DNA sequence with chromatin accessibility measured by ATAC-seq. As input, XChroma takes a 1-Mb DNA sequence and the matched ATAC-seq track. An encoder reduces these inputs to a cell-specific representation, and a decoder predicts the contact map for the same window at 1-kb resolution (Fig. 1a; Supplementary Note 1). Its decoder learns the positions sampled by its convolutional kernels, adapting spatial sampling to contact-map structure.

**Figure 1.**
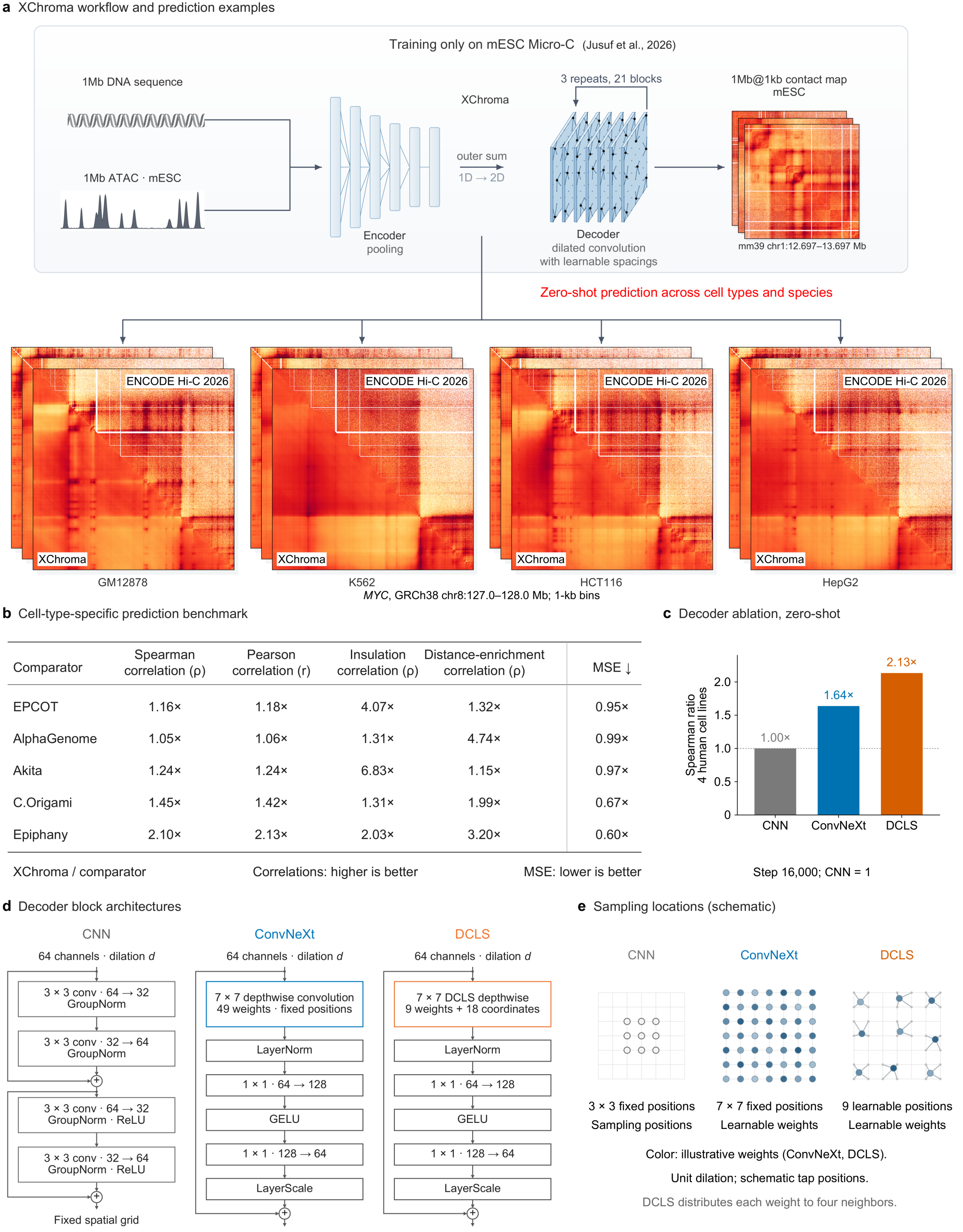
XChroma predicts contact maps across cell types and species. **a**, mESC training Micro-C ^6^ and human *MYC* maps (1 kb; upper right, ENCODE Hi-C ^4^; lower left, XChroma). Human maps share per-cell limits; rear layers are illustrative. **b**, XChroma/comparator mean-score ratios with equal cell weights; EPCOT, best-performing head. Insulation (five-bin cooltools) and distance enrichment use Spearman *ρ*. Values above one favor XChroma for correlations and below one for MSE (Source Data for Fig. 1). **c**, Chromosome-17 zero-shot Spearman at 16,000 steps. Four-cell mean of within-cell medians, normalized to CNN; one run per decoder. **d**, Decoder blocks; *d*, dilation; GN, group normalization. **e**, Fixed CNN/ConvNeXt sampling positions and learnable DCLS positions. Outlines, CNN positions; colors, ConvNeXt/DCLS weights.

Inspired by EPCOT ^32^, we reasoned that DNA sequence and chromatin accessibility together ought to be sufficient to predict 3D structure in unseen cell types. DNA sequence encodes CTCF and transcription factor motifs, their orientation and arrangement, but is shared across cell types. ATAC-seq identifies the regulatory elements accessible in each cell type. Conditioning on accessibility therefore allows XChroma to predict cell-type-specific maps from the same DNA sequence.

In training XChroma, we prioritized 3D-map depth over training in many cell types. We reasoned that learning fine structure from an ultra-deep map should support accurate predictions in unseen cell types. We therefore trained XChroma on the deepest available 3D map, an mESC Micro-C map containing 54 billion unique ligations^6^ (Supplementary Tables 1 and 2). To produce genome-wide predictions, we tiled overlapping 1-Mb windows across the genome.

To evaluate transfer across cell types and species, we applied the mESC-trained model to GM12878, K562, HCT116, and HepG2 cells without fine-tuning. From human DNA and matched ATAC-seq, XChroma predicted domains and loops that closely resembled deep ENCODE “MNase Hi-C” ^4^ in these human cell lines (Fig. 1a).

We benchmarked zero-shot XChroma against five published models spanning the three input classes: sequence-based Akita ^19^ and AlphaGenome ^7^, epigenomics-based Epiphany ^27,41^, and hybrid EPCOT ^33^ and C.Origami ^34^ (Supplementary Fig. 1). EPCOT, like XChroma, uses DNA sequence and accessibility; C.Origami combines these inputs with CTCF ChIP-seq, whereas Epiphany uses accessibility and ChIP-seq tracks. We compared models on matched measurements and model-specific intervals and grids (Methods). All five comparators were trained on human contact data, including cell types evaluated here (Supplementary Methods). XChroma was trained exclusively on mESC Micro-C ^6^, making this a cross-cell-type and cross-species test against models with prior exposure to human contact maps. As such, the evaluation was deliberately strongly biased against XChroma.

Nevertheless, XChroma systematically outperformed and achieved higher mean correlations and lower mean squared error (MSE) than each comparator across five complementary metrics (Fig. 1b; Supplementary Fig. 2; absolute scores in Source Data for Fig. 1). We evaluated contact-map agreement using the framework of Gjoni et al. ^42^, with scores averaged equally across available cell lines (Methods). Evaluations include Spearman and Pearson correlations that quantify ranked and linear agreement between contact strengths, respectively; Mean-Squared Error (MSE) between experimental and predicted 3D maps; Insulation correlation which measures contacts crossing each genomic position and identifies domain boundaries; and finally, distance enrichment which summarizes contact enrichment as a function of genomic separation. We compared each predicted profile with its measured counterpart using Spearman correlation.

However, we noticed that over-smoothed maps scored highly despite failing to predict functionally important 3D structures, including small domains and enhancer–promoter (E–P) loops. This is partly because these functionally important features occupy only a small fraction of the pixels in a contact map, such that whole-map similarity metrics can be dominated by broad, smoothly varying structures. For example, AlphaGenome scored highly despite completely failing to predict the vast majority of loops visible in both ENCODE Hi-C data and XChroma-predicted maps in a chromosome 20 region in GM12878 cells (Supplementary Fig. 3). Indeed, we found that low-spatial-frequency components dominate metrics such as whole-map Pearson correlation (Supplementary Fig. 4a–c and Supplementary Note 2). We therefore extracted fine-scale contact features using difference-of-Gaussians (DoG) filtering ^43^, a spatial band-pass filtering approach also used by the Mustache loop caller ^44^. To test whether this comparison detects loss of structural detail, we progressively smoothed one of two independently generated Micro-C maps and compared it with the unchanged other map. Strikingly, smoothing increased common whole-map correlation benchmark metrics, despite actively obscuring the most functionally important fine-scale loops (Supplementary Fig. 5a–c). Thus, DoG filtering allows evaluation of whether or not a deep learning model can predict transcriptionally important fine-scale looping interactions.

We evaluated both whole maps and DoG-derived fine-structure maps using the benchmark framework of Gjoni et al. ^42^ and multiscale cooltools insulation^45^. XChroma outperformed each comparator on most metrics though not all, with particularly strong agreement between predicted and measured fine-structure maps (Supplementary Figs. 6–24). We assessed individual loops by correlating predicted and measured focal strengths. XChroma outperformed all other high-resolution models in mean Pearson correlation across cell lines (Supplementary Fig. 25).

Prediction agreement increased with measurement depth across three human cell lines, underscoring the importance of deep references for benchmarking (Supplementary Figs. 26–28). In mESC genomic regions excluded from training, XChroma also outperformed AlphaGenome and EPCOT (Supplementary Fig. 29). At the human *MYC* and *HBB* loci, XChroma recovered local domains and focal loops visible in measured Hi-C (Supplementary Figs. 30–33). Together, these benchmarks establish accurate prediction across cell types and species: Despite being trained only on mouse ESC Micro-C data, XChroma outperformed models trained on human data in human cell lines seen by the comparison models but not by XChroma.

We next examined the architecture underlying this performance. Predicting a contact map is a dense two-dimensional prediction, a class of computer vision problems for which convolutional networks transfer effectively to new tasks ^46^. At 1-kb resolution over 1 Mb, the output contains 10^6^ pixels. Full self-attention across these pixels would require 10^12^ pairwise interactions, making dense pixel-level attention computationally prohibitive. XChroma therefore uses fully convolutional architecture, which offers a more efficient alternative while incorporating useful spatial inductive biases ^46^. The encoder down-samples the one-dimensional inputs using anti-aliased max pooling ^47^, and the decoder predicts the two-dimensional contact map without attention.

XChroma’s central architectural innovation is the use of dilated convolution with learnable spacings (DCLS) in the 3D-map decoder ^40^. Conventional 3D-map decoders commonly enlarge their receptive fields through predefined dilation ^17^. To test the contribution of learnable sampling, we compared standard convolutional neural network (CNN), ConvNeXt, and DCLS decoders, retaining the same encoder, inputs, and optimization settings. At the same training step, DCLS achieved higher zero-shot Spearman correlations than both alternatives in all four human cell lines. Mean Spearman correlation across the four cell lines was 1.30 times that of ConvNeXt and 2.13 times that of CNN (Fig. 1c).

Standard convolutions couple spatial sampling with channel mixing, making large kernels expensive. ConvNeXt separates depthwise spatial sampling from pointwise channel mixing ^46^, enabling a larger spatial kernel (Fig. 1d). DCLS further replaces fixed kernel positions with nine learnable sampling locations per channel. Because these locations occupy continuous coordinates and are bilinearly interpolated, the decoder can learn its optimal spatial sampling geometry (Fig. 1e).

Indeed, we found that the learned sampling locations formed non-uniform patterns within the kernel support (Supplementary Fig. 34), illustrating how DCLS adapts its receptive field beyond a fixed grid. We optimized decoder depth, tap number, dilation configuration, decoder construction, and accessibility depth through systematic ablations (Supplementary Figs. 35–37). Together, these comparisons established the mESC-trained DCLS model as our best-performing configuration and supported learnable spatial sampling for zero-shot transfer.

We also asked whether XChroma’s advantage persisted when a comparator learned from the same deep contact dataset. XChroma outperformed C.Origami retrained on the same 54-billion-ligation mESC Micro-C map across all 12 whole-map metrics in each human cell line (Supplementary Fig. 38). Thus, the difference between the models persisted under matched contact-training data.

In summary, despite being trained only on mESC data, XChroma accurately predicts 3D maps in unseen human cell types and outperforms benchmarked models trained on these human cell types. To further test XChroma, we next asked whether XChroma could predict the structural effects of sequence edits in unseen cellular contexts.

### Accessibility distillation enables zero-shot *in silico* mutagenesis

We next sought to predict *in silico* DNA mutagenesis in unseen cell types. Notably, because most disease-associated genetic variants are non-coding, *in silico* DNA mutagenesis in unseen cell types would allow prediction of the 3D consequences of genetic variants in experimentally inaccessible cell types^48^. XChroma normally requires measured accessibility, which is unknown for a proposed edit. We introduce accessibility distillation, a framework that extends XChroma’s learned genome-folding capabilities to DNA-only prediction and *in silico* mutagenesis by coupling it with cell-specific sequence-to-accessibility models. We therefore trained a separate sequence-to-accessibility model for each cell type using experimental ATAC-seq as its training target, and supplied its predictions together with the same DNA sequence to XChroma with its model weights held fixed (Fig. 2a). This accessibility distillation makes both inputs responsive to a sequence edit while retaining the contact-mapping function learned from mESC Micro-C. At *MYC*, the resulting DNA-only predictions recovered cell-specific contacts in four unseen human cell lines (Fig. 2a).

**Figure 2.**
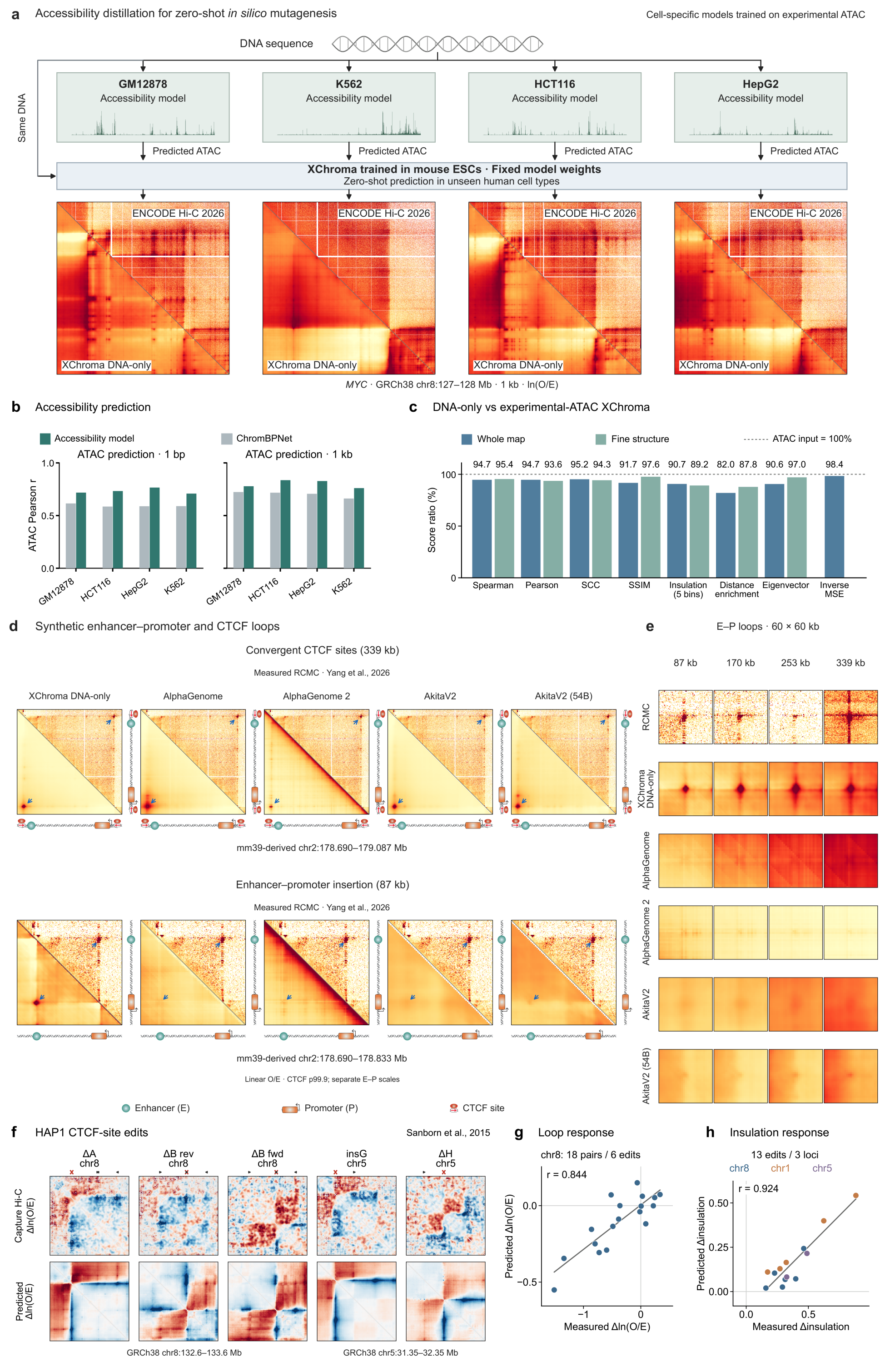
Accessibility distillation enables DNA-only contact prediction and zero-shot *in silico* mutagenesis. **a**, Cell-specific accessibility models trained on experimental ATAC-seq supply sequence-derived accessibility to XChroma with fixed model weights. At *MYC* (hg38 chr8:127–128 Mb), each 1-Mb, 1-kb-resolution map pairs ENCODE Hi-C ^4^ (upper right) with XChroma DNA-only prediction (lower left). Color limits are the 1st–99th percentiles for each cell and source in ln(O/E). **b**, Pearson correlation with measured ATAC-seq at 1 bp and 1 kb, pooled over 24 matched regions per cell; ChromBPNet uses its full output including the bias component. **c**, DNA-only contact-score retention relative to experimental-ATAC-input XChroma against the same measured Hi-C. Bars show the mean of four within-cell ratios; the dashed line marks 100%, the experimental-ATAC-input reference. MSE uses the inverse ratio. Fine structure denotes DoG-filtered maps. **d**, Synthetic CTCF and enhancer–promoter loops ^50^: a 339-kb construct with convergent engineered CTCF sites (upper row) and an 87-kb enhancer–promoter construct without engineered flanking CTCF sites (lower row). Columns show XChroma, AlphaGenome, AlphaGenome 2, released AkitaV2 and AkitaV2 retrained on 54-billion-ligation mESC Micro-C. Each map pairs clone-matched RCMC above the diagonal with a model prediction below. Measured RCMC and all predictions are shown as linear O/E on their native grids; RCMC uses 800-bp bins. Each method has fixed enhancer–promoter and separate CTCF color ranges, shared across the corresponding constructs and controls (Supplementary Methods). AlphaGenome 2 uses the ES-E14 imputed contact output. Coordinates refer to the corresponding edited mm39 genome. Schematics show enhancers (E), promoters (P), and engineered CTCF sites. Arrows mark the enhancer–promoter or CTCF loop in both measured and predicted halves. **e**, 60×60-kb enhancer–promoter loop patches at separations of 87, 170, 253 and 339 kb, comparing measured RCMC with XChroma, AlphaGenome, AlphaGenome 2, released AkitaV2 and AkitaV2 retrained on 54-billion-ligation mESC Micro-C (AkitaV2 54B). The complete construct series is shown in Supplementary Figs. 41–43. **f**, Five HAP1 edits: measured and predicted edited-minus-WT ln(O/E) maps at 5 kb, aligned to the indicated hg38 WT reference intervals. Each map uses independent symmetric color limits set by its 99th percentile of absolute differences. **g**, Measured and predicted loop-strength changes for 18 edit–loop pairs across six chromosome-8 edits. Strength is the mean ln(O/E) within a 3×3 patch. **h**, Edit-site insulation responses, log_2_(edited/WT), for all 13 edits; blue, chromosome 8; orange, chromosome 1; purple, chromosome 5. Positive values indicate weaker insulation. Lines in **g**,**h** are linear fits; *r*, Pearson correlation.

We evaluated whether predicted accessibility could preserve the accuracy of contact prediction. The accessibility models slightly outperformed ChromBPNet ^49^ in Pearson correlation with measured ATAC-seq at both single-base and 1-kb resolution across matched held-out regions in all four cell lines (Fig. 2b). Genome-wide DNA-only predictions retained 94.7% of whole-map Pearson agreement and 93.6% of fine-structure Pearson agreement obtained with experimental accessibility, averaged across the four cell lines (Fig. 2c; Supplementary Figs. 39–40). Most insulation agreement was also retained across 5–250-kb windows in each cell line (Supplementary Figs. 39–40). Thus, sequence-derived accessibility preserved most of XChroma’s agreement with both broad folding patterns and local contact structure, providing a basis for testing edited sequences.

We next asked whether XChroma can predict fully synthetic unseen DNA insertions. We recently introduced a fully synthetic enhancer and promoter into a “vacant” genomic mESC region at different separations (87, 170, 253, 339 kb) with and without flanking CTCF sites ^50^, and measured their 3D interactions using region capture Micro-C (RCMC) ^5^. While predicting CTCF-CTCF loops is relatively straightforward, predicting E-P loops formed by a fully synthetic E-P pair is more challenging. AlphaGenome, AlphaGenome 2^51^, AkitaV2, and XChroma accurately predicted the CTCF-CTCF loop in the 339 kb cell line with flanking CTCF sites, but only XChroma could predict the E-P loop formed by the fully synthetic E-P pair without engineered flanking CTCF sites (Fig. 2d). XChroma also successfully predicted the 87-kb synthetic E-P loop, whereas AlphaGenome, AlphaGenome 2 and AkitaV2 did not recover this focal loop (Fig. 2d,e; Supplementary Figs. 41–42). AkitaV2 retrained on the same 54-billion-ligation mESC Micro-C map also predicted the CTCF loop, but did not recover the 87-kb E-P loop (Fig. 2d,e). We also compared predictions and RCMC for constructs containing an additional CTCF cassette between the enhancer and promoter, with or without flanking CTCF sites ^50^ (Supplementary Fig. 43). Thus, while all tested models can predict CTCF-CTCF loops, only XChroma predicted the experimentally validated synthetic E-P loop. This validates XChroma’s ability to accurately predict the 3D structure of unseen fully synthetic genomic insertions in mESCs and further highlights how common whole-map benchmarking metrics (Fig. 1b) can fail to fully capture a model’s ability to predict unseen E–P loops.

We also applied the DNA-to-contact-map function to the *Sox2* insertion series of Koska et al. ^52^, who placed large transgenes between the promoter and enhancer in mESCs. Each cassette was tested in both orientations, and the resulting 3D genome changes were measured by region capture Micro-C (RCMC). XChroma recovered increased insulation at the insertion site. For all four promoter-bearing constructs, local predicted insulation profiles agreed more closely with RCMC than the WT prediction did (Supplementary Fig. 44).

Having validated *in silico* mutagenesis in mESCs, we next tested XChroma in zero-shot *in silico* mutagenesis in HAP1 cells, a human cell line absent from training. Sanborn et al. ^53^ systematically deleted CTCF sites in HAP1 cells and evaluated the 3D genome changes using capture Hi-C (Fig. 2f). To test XChroma, we trained a HAP1 accessibility model on experimental ATAC-seq and then supplied these predictions to XChroma, with its model weights held fixed, for the same CTCF-site edits. XChroma accurately predicted the experimentally observed 3D structure changes (Fig. 2f) as well as the loop strength changes across all experimental edits (Pearson *r* = 0.844; Fig. 2g). XChroma further predicted experimentally observed changes in insulation score (Pearson *r* = 0.924; Fig. 2h; Supplementary Fig. 45).

To test zero-shot mutagenesis in a second human cell type, we trained a THP-1 accessibility model on experimental ATAC-seq and used it with XChroma to predict regulatory-element replacements at the *PPIF* locus. XChroma reproduced the increase in looping between the promoter and a downstream silencer following replacement of a CTCF-binding element, as observed by RCMC ^54^ (Supplementary Fig. 46).

Together, these results establish DNA-only prediction of regulatory-element insertion effects and zero-shot *in silico* mutagenesis in an unseen cell type. We next applied these capabilities to regulatory changes during cell differentiation.

### XChroma recapitulates chromatin reorganization across germline development

To connect 3D map prediction and *in silico* mutagenesis with developmental regulation, we analyzed an *in vitro* reconstitution of germline development from mESCs to germline stem cells (GSCs) ^55–57^, for which we generated high-resolution RCMC data ^58^. The differentiation series includes mESCs, epiblast-like cells (EpiLCs), day-1, day-2, and day-4 primordial germ cell-like cells (PGCLCs), PGCLCs expanded for 7 additional days (d4c7PGCLCs), and GSCs, spanning developmental states from preimplantation epiblast through primordial germ cells to undifferentiated spermatogonia (Fig. 3a). We used XChroma to predict zero-shot 3D maps across differentiation from DNA sequence and available ATAC-seq data, without fine-tuning.

**Figure 3.**
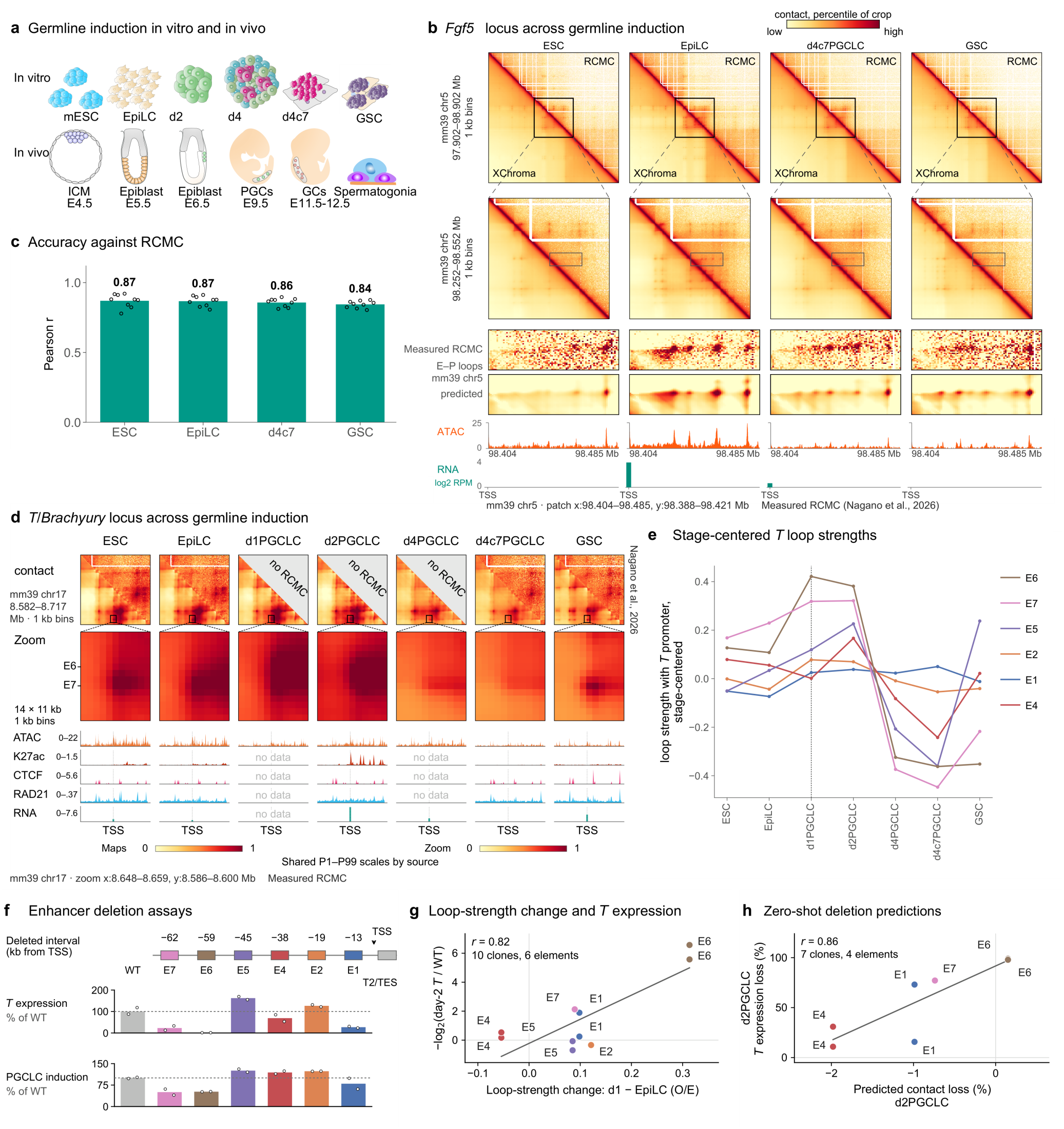
XChroma recapitulates chromatin reorganization across germline development. **a**, In vitro PGCLC induction and corresponding in vivo stages. d1, d2, and d4 denote induction days; d4c7 denotes day-4 PGCLCs expanded for 7 further days. **b**, *Fgf5* maps: measured RCMC in the upper-right triangle and XChroma in the lower-left; boxed regions are enlarged beneath with promoter-contact strips and ATAC-seq aligned to the same 81-kb horizontal interval. RNA bars at the *Fgf5* TSS show mean expression from two replicates (log_2_ RPM). RCMC: Nagano et al. ^58^. White indicates no measured contact. **c**, Prediction–RCMC Pearson correlation on observed-contact representations; dots, individual loci; bars, mean (*n* = 9 loci per stage). **d**, *T* /*Brachyury* across seven stages, with candidate regulatory elements and transcription start site (TSS) marked. Insets show E6/E7–TSS loops. In this panel, genomic coordinates decrease rightwards and downwards, and tracks follow the horizontal map axis. Measured maps are stage-matched RCMC from the same Nagano et al. study (2026). Measured maps share color limits set by the pooled 1st–99th percentiles of their four full 1-Mb maps. Predictions and insets share a separate scale derived from the seven prediction maps. ATAC-seq tracks use a shared square-root scale (50-bp display bins; Supplementary Methods). RNA values are available for six stages; unavailable tracks are labeled “no data”. **e**, Mean linear observed/expected loop strength over 5×5 bins at each element–promoter pair for the six assayed elements, centered on that element’s seven-stage mean. Colors identify elements; rule, d1PGCLC. **f**, Day-2 *T* expression (RT-qPCR) and day-4 Blimp1–mVenus-positive cells (flow cytometry), relative to wild type, one clone per element; dots, two RNA-sample means or two induction measurements; bars, their mean, with WT expression shown as the 100% reference. All ten clones are in Supplementary Table 3. **g**, EpiLC-to-d1 loop-strength change versus −log_2_(day-2 *T* /wild type), with each of the ten deletion clones plotted separately. Clones targeting the same element share its predicted loop-strength change; colors and labels identify the six elements. Line, linear fit; Pearson *r* = 0.82. Supplementary Methods describe the loop-strength and expression summaries. **h**, Predicted net contact loss versus measured *T* expression loss in d2PGCLCs for the seven clones with reduced expression, representing four elements. Contact loss is 100× (1 − edited/WT) for total predicted observed contact over the aligned 80-kb regulatory region; expression loss is 100 minus the expression percentage of WT. Clones targeting the same element share a predicted contact score and retain their own expression measurements. Line, linear fit; Pearson *r* = 0.86.

We first evaluated XChroma against measured 3D maps. At the *Fgf5* locus, XChroma reproduced stage-specific gains and losses of local 3D structure across mESCs, EpiLCs, d4c7PGCLCs, and GSCs, including stronger E-P loops in EpiLCs (Fig. 3b). Across the nine regions with RCMC data, prediction and experiment were strongly correlated at every measured stage (mean Pearson *r* = 0.84–0.87 across loci; Fig. 3c; Supplementary Figs. 47–49). For cross-model comparisons across these stages, we used EPCOT, which also accepts stage-matched accessibility. On matched 500-kb RCMC windows, XChroma outperformed all three EPCOT heads across most whole-map and fine-structure metrics (Supplementary Figs. 50–51).

A major motivation for our development of XChroma was to enable 3D map prediction in experimentally inaccessible cell types. Because we were unable to experimentally study the transient PGCLC stages, we used XChroma to predict 3D maps for these and focused on the *T* (*Brachyury*) locus, which is activated as cells acquire germ-cell fate (Fig. 3d). The T transcription factor links WNT3 signaling to the germline program by directly activating *Blimp1* and *Prdm14* ^59^.

We identified seven candidate cis-regulatory elements (cCREs), E1–E7, numbered by increasing distance upstream of the *T* promoter (approximately 13, 20, 26, 38, 45, 59, and 62 kb, respectively). XChroma predicted distinct promoter loop trajectories for the six assayed cCREs (Fig. 3d,e; Supplementary Fig. 52a). The E6–promoter loop strengthened at d1PGCLC, whereas the E4–promoter loop peaked at d2PGCLC. E4 lies 38 kb upstream of *T*, within the notochord enhancer region implicated in notochord and tail development ^60^; its accessibility also peaked at d2PGCLC, when *T* transcription was highest. These differences suggested that the cCREs might contribute to *T* activation during different developmental windows.

We therefore experimentally tested whether the XChroma-predicted loops identified cCREs required for early *T* activation. We generated and assayed ten independently derived biallelic deletion clones spanning six cCREs in the BDF1-2-1 Blimp1–mVenus and Stella–ECFP (BVSC) germline reporter line ^56,61,62^, measuring *T* expression and PGCLC induction (Fig. 3f; Supplementary Table 3). Deleting E6 reduced day-2 *T* expression by 97.9–98.9 % in the two clones, despite near-wild-type levels in mESCs. E6 was already accessible at d1PGCLC, when its predicted promoter loop strengthened. Its activity during this early window could therefore contribute to the transcriptional response measured at day 2.

E7 deletion reduced day-2 *T* expression by 77 %, with mESC expression largely preserved. The displayed E6 and E7 deletion clones also exhibited approximately half the wild-type PGCLC induction efficiency at day 4 (Fig. 3f). CTCF and cohesin (RAD21) ChIP-seq profiles show enrichment near E7 (Supplementary Fig. 53a), suggesting that this element may facilitate communication between E6 and the *T* promoter. The milder expression phenotype of E7 deletion could reflect residual E6 activity when E7 is removed but the E6 sequence remains intact.

In the E1 deletion clone, day-2 *T* expression was reduced by 73.1 %, with a smaller effect on PGCLC induction. In contrast, E2 and E5 deletions did not reduce *T* expression (Fig. 3f). E4 showed a more modest effect on day-2 expression despite its accessibility and predicted loop peaking at d2PGCLC. This later activity suggests that E4 may act after the initial induction of *T*, or that the promoter becomes less dependent on enhancer input once expression is established. E5 may overlap the promoter of the non-coding RNA gene *Gm16702*, suggesting a role distinct from a conventional *T* enhancer.

Across six regulatory elements tested in ten deletion clones, XChroma-predicted loop-strength gains from EpiLC to d1PGCLC correlated with deletion-induced loss of day-2 *T* expression (Pearson *r* = 0.82; Fig. 3g). E6 combined the largest predicted loop-strength gain and expression loss.

We then took advantage of XChroma’s ability to perform *in silico* mutagenesis in unseen cell types and predicted 3D maps for each enhancer deletion from DNA alone in d2PGCLCs and compared their predicted structural effects with expression measured at that stage. Predicted net contact loss across the *T* regulatory region correlated with day-2 *T* expression loss among the seven clones with reduced expression (Pearson *r* = 0.86; Fig. 3h). Using the same clones and expression measurements for matched comparisons, XChroma showed stronger expression associations than ATAC-only summaries in both analyses (Supplementary Fig. 53b–e).

Thus, XChroma linked both developmental loop trajectories and experimentally validated predicted deletion responses to regulatory function, with the experiments establishing previously unknown roles for E6 and E7 in early *T* expression and PGCLC induction.

### Predicted E-P loops change with enhancer requirements during cDC1 differentiation

We next tested whether XChroma could accurately predict E-P loops and enhancer deletion effects during immune cell differentiation *in vivo*. Conventional type 1 dendritic cell (cDC1) differentiation is governed by the transcription factor IRF8 ^63^. Genetic studies have established the successive requirement for the +56-, +41-, and +32-kb enhancers at the *Irf8* locus as monocyte–dendritic cell progenitors (MDPs) progress through common dendritic cell progenitor (CDP) and pre-cDC1 stages to mature cDC1 cells^64–66^ (Fig. 4a). These progenitors are rare, and available Hi-C maps lack the depth to resolve individual E-P loops. Accordingly, no experimental high-resolution 3D map is available for pre-cDC1 cells ^67^ and we therefore predicted contact maps across all four stages using DNA sequence and available ATAC-seq ^64^.

**Figure 4.**
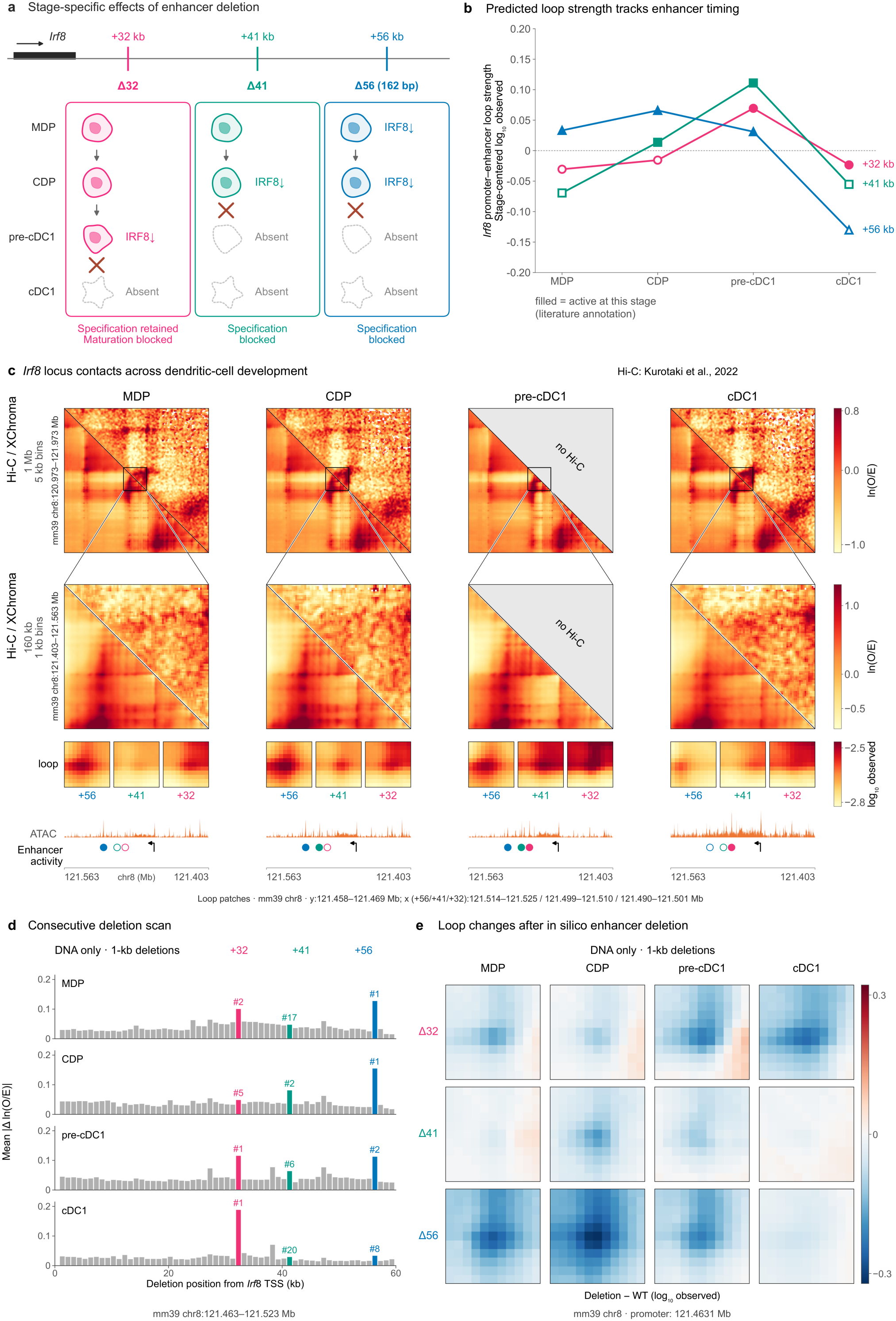
XChroma resolves stage-dependent *Irf8* enhancer–promoter loops. **a**, The *Irf8* locus (schematic, not to scale) and reported effects of homozygous deletions of its +32- and +41-kb enhancers ^64^, or a 162-bp deletion spanning both C/EBP-binding sites within the +56-kb enhancer ^66^. IRF8*↓* denotes reduced expression relative to wild type at the labeled stage; crosses mark impaired developmental transitions, and dotted cells indicate absent populations. The +32-kb deletion retains pre-cDC1 specification but impairs subsequent maturation. Colors identify enhancers throughout. **b**, Predicted loop strength in the central 3×3 promoter–enhancer bins, expressed as log_10_ observed with each enhancer’s four-stage mean subtracted. Filled markers denote literature-based developmental associations with IRF8 regulation, including effects inherited from earlier progenitors. **c**, Contact maps across four stages. Top, the 1-Mb interval at 5 kb; middle, the 160-kb close-up with native 1-kb predictions and measured Hi-C at 2 kb. Measured Hi-C ^67^ is above the diagonal and prediction below, in natural-log observed/expected, with a shared scale across stages within each row. Gray indicates unavailable pre-cDC1 Hi-C. Measured maps were smoothed for display (Methods). Lower rows show predicted 11-kb promoter–enhancer patches in log_10_ observed, reconstructed using the distance-specific expectation at each pixel, with one scale across all twelve patches. Genomic coordinates decrease rightwards and downwards throughout this panel; maps, loop patches, and ATAC-seq tracks follow the same horizontal genomic direction. Stage comparisons are made within each enhancer. ATAC-seq tracks use a shared square-root scale with 2-bp display bins; filled circles show the same developmental annotations. **d**, DNA-only deletion scan. The magnitude of local contact-map change after each of 59 independent 1-kb deletions at each stage. Bars show mean absolute change in ln(O/E) over aligned surviving-bin contacts; highlighted intervals contain the +32-, +41-, and +56-kb enhancers. Numbers above these bars give their rank among the 59 deletions within each stage (1, largest change). **e**, Predicted deletion-minus-WT log_10_ observed contacts for those three enhancer-containing deletions (rows) across MDP, CDP, pre-cDC1, and cDC1 stages (columns). Each 11-kb patch uses 1-kb bins; WT is centered on the original enhancer and the deletion on its joined flanks, with the promoter coordinate fixed. All twelve patches share one symmetric color scale. Exact intervals and scoring are specified in Supplementary Methods.

XChroma predicted stage-dependent loops that matched the genetically validated enhancer requirements (Fig. 4b). The +56-kb loop was maintained from MDPs through pre-cDC1 cells and decreased in mature cDC1 cells, consistent with the early reduction in IRF8 expression and loss of downstream pre-cDC1 and cDC1 cells following +56-kb enhancer deletion ^66^. The +41-kb loop increased from MDPs to CDPs and peaked in pre-cDC1 cells, matching reduced IRF8 expression in CDPs and the absence of pre-cDC1 and cDC1 cells after deletion of this enhancer^64^. The +32-kb loop likewise peaked in pre-cDC1 cells, the stage at which deletion of this enhancer reduces IRF8 expression and prevents maturation into cDC1 cells^64^. Both the available Hi-C maps and XChroma predictions captured the CTCF-anchored boundaries that support optimal IRF8 expression ^67,68^, but XChroma further resolved the genetically validated E-P loops that cannot be observed in existing Hi-C data ^67^ (Fig. 4c).

We next scanned the *Irf8* locus with 59 independent *in silico* 1-kb deletions from DNA alone at each stage. Deletion overlapping the +56-kb enhancer produced the largest predicted change in 3D interactions in MDPs and CDPs; the +41-kb enhancer ranked second in CDPs, and the +32-kb enhancer ranked first in pre-cDC1 and cDC1 cells (Fig. 4d). Promoter-interaction patches showed stronger reductions after +56-kb deletion in early progenitors, after +32-kb deletion in the later stages, and after +41-kb deletion in CDPs (Fig. 4e). Strikingly, the three 1-kb segments (+32, +41, +56) predicted by XChroma to have the strongest stage-dependent 3D effects exactly match the enhancer segments validated by experimental genetic deletion studies ^64,66^. Thus, XChroma successfully recovered genetically validated but experimentally unobservable 3D interactions from the super-enhancer cluster to the *Irf8* promoter, including at the transient pre-cDC1 stage without a measured contact map.

### XChroma predicts loop loss from accessibility changes after acute CTCF degradation

We next asked whether accessibility changes are sufficient to capture the loss of CTCF loops observed after acute CTCF depletion. Cohesin-mediated loop extrusion is halted at CTCF-bound sites, and acute depletion of CTCF leads to near-complete loss of CTCF-loops ^69–74^. Because CTCF protein depletion leaves the DNA sequence unchanged, DNA-only models such as AlphaGenome must predict the same map before and after CTCF-depletion. Using ENCODE4 CTCF depletion intact Hi-C data in human HCT116 cells ^4^, we tested transfer from mESC Micro-C across species, cell type, and assay. After 6 h of CTCF depletion, XChroma correctly predicted the weakening of a representative loop domain (Fig. 5a; Supplementary Figs. 54–55).

**Figure 5.**
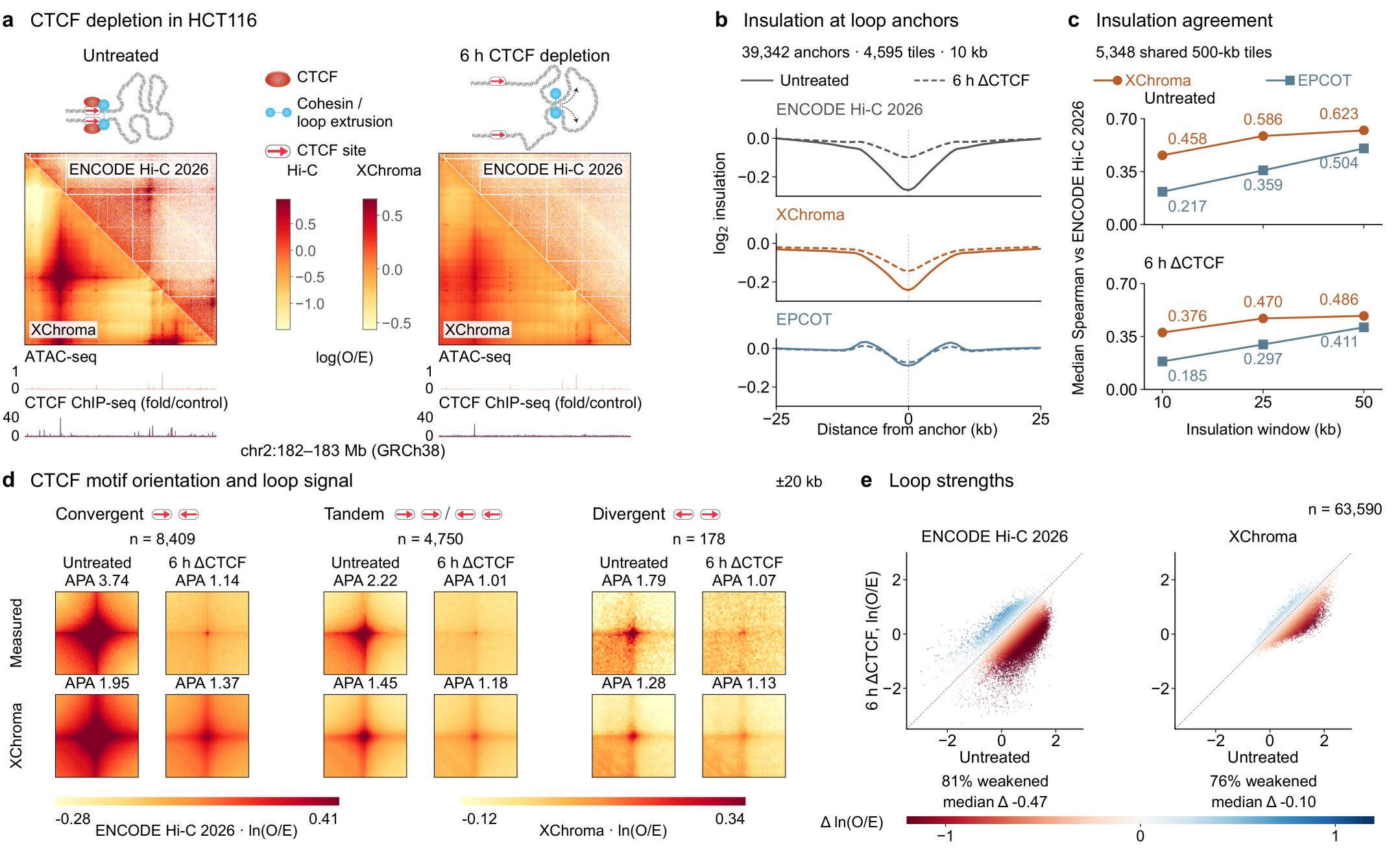
XChroma predicts loop loss after acute CTCF degradation. **a**, HCT116 maps before and 6 h after CTCF depletion, with ATAC-seq and CTCF ChIP-seq. Upper and lower triangles show measured ENCODE Hi-C ^4^ and XChroma, respectively. **b**, Mean 10-kb insulation at 39,342 CTCF-annotated anchors in 4,595 tiles; solid, untreated; dashed, 6 h CTCF depletion. **c**, Median predicted–measured insulation Spearman correlation across 5,348 shared 500-kb tiles. EPCOT uses its human intact Hi-C head (**b**,**c**). **d**, APA by CTCF motif orientation, with loop counts and central 3 × 3 enrichment shown. Conditions share loops within each class. Source-specific color limits are fixed across conditions (**a**,**d**) and orientations (**d**). **e**, Untreated versus 6-h CTCF-depleted loop strength for 63,590 shared loops; colors show the 6-h-minus-untreated change in ln(O/E), and diagonals indicate no change.

Aggregate peak analysis confirmed loss of CTCF-anchored loop enrichment after depletion (Supplementary Fig. 56). At loop anchors annotated by CTCF binding, XChroma recovered the pronounced insulation valley and its weakening after depletion, whereas EPCOT showed a shallower untreated valley and less separation between conditions (Fig. 5b). XChroma insulation profiles agreed more closely with measurements than EPCOT’s default human intact Hi-C head in both conditions at 10-, 25-, and 50-kb windows, with the greatest advantage at 10 kb (Fig. 5c).

The strongest CTCF loops should form when the pair of CTCF sites are in the convergent orientation ^11,75–77^. Indeed, convergent CTCF loops showed the strongest relative loss after depletion in both measurements and XChroma predictions (Fig. 5d). For aggregate peak analysis, we grouped untreated ENCODE HiCCUPS loops into convergent, tandem, and divergent classes by CTCF motif orientation. This orientation-dependent response suggests that XChroma captured aspects of the convergent rule, whereby loops preferentially form between CTCF sites facing one another despite often being located hundreds of kilobases apart ^11,75–77^. In contrast, E–P loops outside the CTCF–CTCF class retained similar enrichment in both measurements and predictions (Supplementary Figs. 57–58). XChroma thus successfully captured that CTCF loops were weakened, while E–P loops were largely unaffected.

At 63,590 matched individual loops, 81.2% weakened in measured Hi-C and 75.6% weakened in the XChroma predictions (Fig. 5e). Predicted and measured changes showed 76.8% direction agreement. XChroma also predicted insulation changes more accurately than EPCOT at all six scales (Supplementary Fig. 59a). Motif-stratified aggregate maps extended the comparison with EPCOT (Supplementary Fig. 60a). XChroma’s rank correlations with measured loop changes were approximately twice those of ATAC-only baselines for convergent and tandem CTCF loops (Supplementary Fig. 60b). With DNA sequence and model parameters held fixed, accessibility changes thus enabled XChroma to predict the loss of domain insulation and CTCF-loop strength after acute depletion.

## Discussion

A major long-term goal of the 3D genome field is to obtain high-resolution 3D maps of all human cell types. This is important because 3D interaction strength predicts the gene regulatory contributions of distal enhancers^9,50,78–81^. Thus, understanding distal gene regulation across human cell types requires sufficiently high-resolution 3D maps of all human cell types to quantify fine-scale 3D interactions including E–P loops. However, this goal remains vastly out of reach: despite two decades of advances in 3D genomics only a single genome-wide 3D map exists with approximately 54 billion unique ligations ^6^. This 3D map was obtained by merging datasets across numerous studies and required profiling hundreds of millions of cells. While single-cell 3D genomics has made impressive advances, an intrinsic limitation is that human cells contain only two genome copies and even the best single-cell 3D genomics approaches ^82–88^ capture at least four orders of magnitude fewer interactions than bulk maps^6^. Thus, even with unlimited resources, it is in our view not possible to obtain 3D genome maps across all human cell types of sufficient depth and resolution to capture all known 3D genome features from A/B-compartments and TADs to fine-scale microcompartments ^5^. This is especially true for rare cell types^89^.

Here, we introduce XChroma to overcome this bottleneck. Trained exclusively on an exceptionally deep mouse Micro-C map ^6^, XChroma predicts 1-kb-resolution contact maps in unseen human cell types and across mouse differentiation without contact-model fine-tuning. The key is to combine DNA sequence with chromatin accessibility, which is widely available through scATAC-Seq atlasses even for rare cell populations. We then couple XChroma to cell-type-specific sequence-to-accessibility predictors, enabling DNA-only *in silico* mutagenesis even when no contact map has been measured in the target cell type. XChroma can therefore predict not only how chromosomes are organized, but also how regulatory sequence edits are expected to change that organization.

We believe that the unique ability of XChroma to accurately perform *in silico* mutagenesis in unseen human cell types has particularly broad implications for human genetics. Disease-associated variants are predominantly non-coding, and many perturb enhancer activity or other distal regulatory mechanisms ^48,90^. For example, the obesity-associated rs1421085 T *→* C variant in *FTO* alters enhancer activity and the expression of *IRX3* and *IRX5* specifically in adipocyte progenitors, with regulatory effects spanning approximately 0.5–1.2 Mb ^91–93^. Similarly, a noncoding risk variant at the *GATA3* locus increases enhancer activity and causes widespread changes in gene expression and 3D genome organization in acute lymphoblastic leukemia^94^. Interpreting such variants requires knowing both which cell type matters and which distant genes are regulated. This remains difficult for current sequence-to-function models, which can predict local regulatory changes more reliably than effects on distal target genes ^54^. Importantly, XChroma predicted E–P loops created by fully synthetic DNA insertions that AlphaGenome and AlphaGenome 2 did not recover ^7,51^. Although these experiments do not yet establish prediction of disease-variant effects on gene expression, they demonstrate the ability to predict newly formed regulatory contacts, an important step towards that goal.

We validated XChroma across substantially different settings. It captured the structure of synthetic enhancer–promoter insertions, CTCF-site deletions in human HAP1 cells, and regulatory-element replacement in THP-1 cells. During germline differentiation, predicted interactions at the *T* (*Brachyury*) locus identified regulatory elements whose experimental deletion markedly reduced early *T* expression and impaired germline specification. At *Irf8*, XChroma predicted stage-dependent E–P interactions and deletion effects consistent with known enhancer requirements, including in pre-cDC1 cells where the available experimental maps cannot resolve these loops. XChroma also predicted diminished CTCF looping acute CTCF depletion from accessibility alone and appears to have learned aspects of the CTCF convergent rule ^11,75–77^. These results establish a route from 3D genome prediction to experimentally testable hypotheses about distal gene regulation.

Our results also highlight a limitation of standard 3D genome benchmarks. A model can achieve high whole-map correlation while missing the small domains and focal loops most relevant to gene regulation. We therefore suggest DoG filtering, which emphasizes fine-scale contact features, as a useful complementary benchmark for future studies.

In the future, further performance improvements may come from improved training data. Furthermore, predicting a structural interaction is not equivalent to predicting its effect on gene expression. Expanding training data to include additional deep Micro-C maps, integrating information from single-cell multi-omics ^83–85,88^, extending the genomic prediction range, and incorporating experimental perturbation benchmarks should provide further improvements. Nevertheless, we anticipate that XChroma will enable a prediction-first, experimental-validation-second approach to 3D genome biology, making it possible to discover and test distal regulatory mechanisms in cell types that cannot currently be mapped at sufficient resolution.

## Methods

### Data sources

XChroma was trained using a deep mouse embryonic stem cell (mESC) Micro-C dataset ^6^. Human predictions were evaluated against ENCODE4 Hi-C maps from GM12878, K562, HCT116, and HepG2 cells ^4^. The HCT116 reference combined untreated degron-cell datasets; the accessibility input was matched to the corresponding untreated conditions. Developmental analyses used germline region capture Micro-C (RCMC) data from Nagano et al. (GEO GSE352731) ^58^, and published dendritic-cell Hi-C data ^67^. The germline comparison comprised nine gene-centered capture regions with measurements in mESCs, epiblast-like cells (EpiLCs), expanded day-4 primordial germ cell-like cells (d4c7PGCLCs), and germline stem cells (GSCs). Germline ESC accessibility was derived from pooled single-cell ATAC-seq data from Nagano et al. (GEO GSE352593) ^58^. Day-1 PGCLC accessibility data were obtained by single-cell ATAC-seq as part of a Multiome assay (GEO GSE352593). Bulk ATAC-seq data for day-2 and day-4 PGCLCs were generated in previous bulk ATAC-seq experiments (GSE183801) ^56^. Dendritic-cell accessibility inputs were from GSE132240 for MDPs, CDPs, and pre-cDC1 cells ^64^, and GSE210151 for cDC1 cells ^95^. Accessibility was the only cell-type-specific input to XChroma. ChIP-seq, expression measurements, and published enhancer annotations provided biological context for interpreting the predictions. Dataset sources are listed in Supplementary Table 1.

### DNA and accessibility inputs

Mouse and human sequences were represented on GRCm39 and GRCh38, respectively. A 1-Mb interval was encoded at single-base resolution as four channels for A, C, G, and T. In the training encoding, N bases were assigned a value of 0.25 in each channel. Unavailable sequence at chromosome ends was padded with the same values.

ATAC-seq reads were pooled into cell-type-specific accessibility tracks. For the mESC training track (GSE227320) ^96^, paired reads were aligned with bwa-mem2^97^, processed with samtools fixmate, and deduplicated with samtools markdup ^98^. Fragment coverage was calculated at 1-bp resolution using bamCoverage with read extension ^99^. The training input was log(1 + fragment count), divided by 5.527300, an estimate of its 99th percentile from regularly spaced 1,000-bp segments sampled across chromosomes. For genome-wide human predictions, each ATAC-seq track was transformed as ln(1 + *c*_*b*_), where *c*_*b*_ is fragment coverage, and divided by its own fixed genome-wide 99th-percentile estimate of the transformed signal. This track-specific constant was applied unchanged across genomic intervals. Missing accessibility values were set to zero. The reported genome-wide human predictions used zero encoding for unknown DNA bases, whereas the training input used 0.25 per channel.

### Contact targets and network architecture

Training contact maps were binned at 1 kb, giving a 1,000 × 1,000 target for each 1-Mb input interval. Contact counts were balanced using the weight column stored in the training cooler^100^ and adaptively coarse-grained with cooltools ^45^ to reduce sparse-pixel noise, with up to 12 pooling levels. A fixed distance-dependent expectation profile was used to construct the training target. For balanced contact *O*_*ij*_ and expected contact *E*_|*i−j*|_, the target was

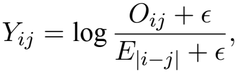

where *ϵ* was the minimum value in the expectation matrix. The loss excluded unavailable target entries.

XChroma was implemented in PyTorch and combined the four DNA channels and accessibility as a fifth channel. A one-dimensional convolutional encoder^101^ reduced the sequence to 1,000 position-wise representations through pooling factors of 5, 5, 5, 4, and 2. Anti-aliased max pooling combined stride-one max pooling with a fixed low-pass filter and subsampling ^47^. The double-convolution encoder used width-9 convolutions and group normalization ^102^. Each transition path was followed by a two-convolution refinement branch; its output was added to the transition features before the next stage. The input refinement used post-normalization with ReLU, while subsequent stages used pre-normalization with GELU ^103^. Encoder features were converted to a pairwise representation by an outer sum, *F*_*cij*_ = *f*_*ci*_ + *f*_*cj*_, followed by a 1 × 1 projection to 64 channels.

The decoder contained 21 residual blocks combining depthwise spatial operations with pointwise channel mixing ^46^. Dilated convolution with learnable spacings (DCLS) replaced the fixed spatial kernel ^40^. Each channel contained nine learnable taps on a 7 × 7 support, with continuous positions represented by bilinear interpolation onto neighboring grid points. The dilation sequence 1, 2, 4, 8, 16, 32, and 64 was repeated three times. A pointwise output head produced one contact channel, which was averaged with its transpose to enforce symmetry. Separate architecture comparisons replaced the decoder with CNN^101^, ConvNeXt ^46^, or DCLS ^40^ blocks while retaining the encoder, input data, and optimization settings. Figure 1c compares the three decoder architectures at a fixed budget of 16,000 training steps, using one run per architecture. Zero-shot evaluation used GM12878, K562, HepG2, and HCT116, whose contact maps were not used for training or fine-tuning. All three decoders received the same human accessibility dataset, normalized within each window by its 99th percentile. Spearman correlation was evaluated at 1-kb resolution on every fourth tile of a non-overlapping 1-Mb chromosome-17 grid, excluding pixels within two bins of the diagonal. Per-window correlations were summarized by their median within each cell line, then averaged with equal weight across the four cell lines. Figure 1c shows these mean scores relative to CNN. Supplementary Figure 34 describes the tap-position comparison.

### Training

Training sampled 1-Mb intervals from the mESC genome and minimized mean squared error in the log observed/expected target space. We used Adam ^104^ with learning rate 5 × 10^−4^, coefficients (0.9, 0.999), and batch size 4, in single precision on one H200 GPU. DCLS positions were optimized in a separate parameter group at five times the base learning rate, without weight decay, and were constrained to their kernel support after each optimizer update. Reverse-complement augmentation was disabled. During sampling, the DNA sequence was randomly shifted by up to 100 bp while the accessibility coordinates remained fixed.

Chromosomes 8, 9, and 10 were excluded from training-window sampling. Scores on chromosomes 9 and 10 were used during model development. For transfer evaluations, the contact-prediction network was held fixed and supplied with sequence and accessibility from the target cell type. The separate training required for accessibility distillation is described below. XChroma predictions used the equal-weight mean of ten checkpoints at 500-step intervals from 30,500 to 35,000 optimization steps. Native natural-log observed/expected outputs were averaged before scoring or analysis-specific transformations. Ablation studies used their separately specified models; the accessibility models used for DNA-only prediction are specified below.

### Comparison with other prediction models

Comparisons in Fig. 1b and the extended quantitative benchmark in Supplementary Figs. 2 and 6–24 included EPCOT v2 outputs for intact Hi-C, Micro-C, and RCMC ^33^, AlphaGenome ^7^, Akita ^19^, released C.Origami ^34^, and Epiphany ^27^. The intact Hi-C head performed best among the three EPCOT heads on eight of the nine whole-map metrics when scores were averaged equally across the four benchmark cell lines, and represents EPCOT in Fig. 1b. All seven comparison configurations are reported in the Supplementary Information. EPCOT, C.Origami, and Epiphany were compared in GM12878, HCT116, HepG2, and K562; AlphaGenome in GM12878, HCT116, and HepG2; and Akita in GM12878 and HCT116. These 25 configuration–cell-line combinations differ in training-data exposure and output coverage (Supplementary Methods). We additionally evaluated mESC-retrained C.Origami on matched windows (Supplementary Fig. 38a; Supplementary Methods).

Within each comparison, XChroma and comparator predictions were scored against measured intact Hi-C over matching genomic intervals. The scoring grids were 1 kb for EPCOT, 2 kb for AlphaGenome and Akita, and 10 kb for C.Origami and Epiphany. Native outputs have 2,048-bp bins for Akita and 8,192-bp bins for C.Origami ^19,34^. The models also differ in prediction extent. EPCOT produces a central 500-kb map, whereas Akita’s cropped output spans 917,504 bp. Window coverage and score counts were summarized separately for each comparator.

Maps were evaluated in natural-log observed/expected space. Map agreement was evaluated using the contact-map comparison framework of Gjoni *et al*. ^42^, supplemented with whole-map Pearson correlation. The framework supplied Spearman correlation, stratum-adjusted correlation (SCC) ^105^, structural similarity (SSIM) ^106^, mean squared error (MSE), and correlations of distance-enrichment, eigenvector, and contact-directionality profiles. Insulation agreement was calculated separately using cooltools diamond profiles ^45^.

Pearson and Spearman quantify linear and rank agreement between map entries, whereas MSE measures their squared differences. SCC combines correlations within genomic-distance strata, and SSIM compares local image structure in both whole maps and DoG-extracted fine structure ^43,44^. The four profile metrics use Spearman correlation between corresponding summaries. Insulation summarizes contacts across a sliding diamond, and distance enrichment summarizes contact values by genomic separation. Eigenvector agreement compares first-principal-component profiles, whereas contact directionality compares directional profiles derived from the map. Figure 1b reports Spearman, Pearson, insulation, distance enrichment, and MSE. The fixed insulation window spans five bins, corresponding to 5, 10, or 50 kb on the respective scoring grids. Supplementary Methods define all scoring operators, including the PCA implementation and separate analyses of multiscale insulation and maps filtered with a difference of Gaussians (DoG). All nine metrics and scale-dependent scores are reported in Supplementary Figures 2 and 6–24. Focal loop strength was measured after DoG filtering as the mean of the central 3 × 3 bins minus the mean of the surrounding 7 × 7 border. Pearson correlation quantified agreement between predicted and measured strengths at matched loop positions (Supplementary Fig. 25).

For each metric and comparison, both models were restricted to windows with finite scores in both. Scores were summarized within each cell line before taking an unweighted mean across the available cell lines. Figure 1b gives the ratio of these means, XChroma divided by the comparator. MSE ratios below one indicate lower error; correlation ratios above one indicate higher correlation. Absolute mean scores and metric-specific window counts for Fig. 1b are provided in its Source Data.

### Developmental enhancer–promoter loops

At the *T* locus, predicted loop strengths were extracted between the promoter and seven candidate elements spanning approximately 13–62 kb upstream. Loop-strength extraction exponentiated the symmetric model output, divided each diagonal by its own mean within the 1-Mb window, and averaged the central 5 × 5 bins at each element–promoter coordinate. Stage profiles subtract each element’s mean across the displayed stages. The centered profiles quantify developmental changes within each element. Deletion phenotypes were measured for six elements. Figure 3g uses the resulting linear observed/expected 5 ×5 means before any clipping or color scaling, subtracting EpiLC from d1PGCLC for each element. Measured contacts in Fig. 3d were taken from stage-matched RCMC, including ESC ^58^. Natural-log observed/expected maps were clipped to [−2, 2]. The pooled 1st and 99th percentiles of the seven prediction crops defined common color limits for predictions and close-ups. Measured RCMC maps used a separate shared scale, defined by pooling finite natural-log observed/expected values from the four full 1-Mb maps before extracting the displayed crops. Insets are direct crops of the displayed predictions, rendered without interpolation or an additional color stretch. Quantitative loop-strength profiles and the prediction–deletion comparison used contact values before display scaling.

The *Irf8* analysis compared monocyte–dendritic cell progenitors, common dendritic cell progenitors, pre-cDC1 cells, and mature cDC1 cells. Published genetic studies defined the stage-specific requirements for the +56-, +41-, and +32-kb enhancers^64–66^. These annotations were compared with predictions after inference. Predicted observed contacts were reconstructed as *Ô*_*ij*_ = exp(*Ŷ*_*ij*_)(*E*_|*i−j*|_ + *ϵ*) − *ϵ*, using the distance-specific training expectation and the same *ϵ* as in training. Stage profiles averaged log_10_ *Ô* over the central 3 × 3 promoter–enhancer bins and subtracted each enhancer’s mean across stages. The 11 × 11-bin loop patches used the same pixel-wise transformation and a shared color scale. For display, measured Hi-C maps at 5 kb over the full window and at 2 kb over the close-up were smoothed with a 3 × 3 finite-pixel mean, retaining positions with at least two finite pixels in the window. The 2-kb close-up pixels were repeated on a 1-kb display grid; predicted close-ups remained at native 1-kb resolution without smoothing. The full-window and close-up rows each used a shared natural-log observed/expected color scale across stages. Contact-map agreement was assessed in MDPs, CDPs, and cDC1 cells, the three stages with measured Hi-C.

### Acute CTCF depletion

The CTCF-depletion analysis used HCT116 CTCF-AID contact maps and matched accessibility from untreated cells and cells exposed to auxin for 6 h^4^. DNA sequence and model parameters were held fixed between conditions.

Insulation was calculated from linear observed/expected contacts using median-normalized cooltools diamond profiles ^45^. For Fig. 5b, 10-kb profiles were aligned to loop anchors annotated by CTCF binding and averaged within, then across, 4,595 500-kb tiles. The same 39,342 anchors had finite profiles throughout *±*25 kb in all six source–condition combinations. Higher log_2_ scores indicate relatively weaker insulation. Separately, insulation profiles were compared with measurements by Spearman correlation within each condition across 5,348 common 500-kb tiles. Figure 5c compares XChroma with EPCOT’s default human intact Hi-C head at 10-, 25-, and 50-kb diamond windows. Correlations of insulation changes are reported in Supplementary Fig. 59a. Supplementary Methods describe the distinct cohorts, normalization, common support, and anchor-selection rules.

In the locus display, measured maps were depth-matched and normalized to the untreated distance-dependent expectation (Supplementary Methods). The loop analyses in Fig. 5 used ENCODE^4^ HiCCUPS ^11^ loops called in untreated cells. Of 95,005 loop entries, 63,590 had positive finite measured strengths and finite predicted strengths in both conditions. Measured strength was the natural logarithm of the mean linear observed/expected contact in the central 3 × 3 bins. The expectation was computed separately for each condition and genomic separation within the interval spanning the two anchors, extended by 21 kb on each side. Predicted strength was the mean of the corresponding 3 ×3 entries in the stored natural-log observed/expected map, without additional local normalization. Change was the 6-h value minus untreated; direction agreement and Spearman correlation used the same 63,590 loops. The median changes were −0.468 for measurement and −0.100 for prediction. These magnitudes depend on the respective normalization and averaging operators.

For the orientation-stratified aggregate peak analysis in Fig. 5d, we classified 16,203 CTCF–CTCF loops from the common-support cohort described in Supplementary Methods. Motif orientations defined 8,409 convergent, 4,750 tandem, and 178 divergent loops; 2,866 loops without confident assignments were not included in these three groups. Patches spanned 41 × 41 bins at 1 kb. Measured maps were normalized by the per-distance mean of positive finite contacts in the full 1-Mb parent before taking natural logarithms; predictions retained their stored log observed/expected values. Each aggregate pixel used the same loops and finite support across measurements, XChroma, and EPCOT in both conditions. Central enrichment was the exponential of the central 3 × 3 mean ln(O/E).

Motif calling, cohort definitions, and regulatory-class analyses are described in Supplementary Methods.

For Supplementary Fig. 60b, 52,545 deduplicated ENCODE loops (ENCFF302ANN) passed the genomic-span, prediction-window, and read-support filters described in Supplementary Methods. Measured enrichment was the sum of ICE-balanced observed contacts ^107^ divided by the sum of condition-specific distance-dependent expected contacts in the central 3 × 3 bins (ENCFF040CMB, untreated; ENCFF541GZF, 6 h; 1-kb bins). Measured change was log_2_ of the 6-h-to-untreated enrichment ratio. Zero 6-h enrichments were represented by finite log-ratios corresponding numerically to a 10^−12^ floor on 6-h enrichment. Predicted change was the 6-h-minus-untreated difference in mean stored ln(O/E) over the same 3 × 3 bins. Anchor accessibility was mean linear ATAC-seq coverage within *±*2 kb. Two ATAC baselines used log_2_ 6-h-to-untreated ratios of anchor sums or products (Supplementary Methods). Matching wild-type CTCF motif annotations identified 7,471 convergent and 4,076 tandem loops. Supplementary Figure 60b compares XChroma and ATAC-only Spearman correlations within each stratum. This cohort and measured-strength operator were distinct from the 63,590-loop analysis in Fig. 5e.

### Sequence-based accessibility prediction and DNA-only inference

We implemented the sequence-to-accessibility models in PyTorch and trained a separate model for each cellular context using experimental ATAC insertion-site signals. The four human-cell models used the corresponding released AlphaGenome tracks ^7^; the mESC model used independently processed V6.5 ATAC-seq (4DNESQIDKLL7) ^81^. Each model accepted 1,048,576 bp of one-hot-encoded DNA. A convolutional encoder, dilated residual tower, and skip-connected decoder produced a non-negative single-base signal. Supervision combined total-intensity and positional losses at 1-bp and 128-bp resolution ^7^. Targets were normalized by their nonzero-base mean and soft-clipped before loss calculation. Supplementary Methods describe the architecture, target transformation, and objective.

For contact prediction, accessibility outputs were inverse-transformed to linear signal and cropped to the central 1 Mb. A fixed scalar aligned the predicted insertion-site signal with the experimental fragment-coverage input used by XChroma. For the four-cell genome-wide benchmark, this scalar was estimated from 16 training intervals per cell. For the editing series, a WT-derived scalar was held fixed across edits at each locus. Scaled predictions were transformed by log(1 + *x*) and divided by the experimental track’s fixed genome-wide 99th-percentile normalization constant. XChroma received the same DNA sequence together with predicted accessibility, with its contact-model parameters frozen.

The human accessibility comparison, *MYC* examples and genome-wide contact benchmark averaged the native-count predictions of ten cell-specific accessibility checkpoints, from 41,000 to 50,000 steps at 1,000-step intervals, before input conversion. Editing applications used ten cell-specific checkpoints as detailed in Supplementary Methods. The frozen XChroma ensemble was the main contact model defined above.

### Accessibility and DNA-only contact benchmarks

Accessibility predictions were compared with experimental insertion-site signals in 24 matched regions per human cell line, covering 4.704 Mb. Pearson correlation was calculated over pooled single-base values and pooled 1-kb sums. The comparator was the released ChromBPNet Fold 0 full model, including its bias component^49^.

DNA-only and experimental-ATAC-input contact predictions were compared with the same ENCODE Hi-C measurements^4^ over non-overlapping 1-Mb autosomal windows at 1-kb resolution. Whole-map and fine-structure scores used the xbench operators, including missing-preserving DoG filtering and cooltools insulation. Each metric used identical finite windows for the two input configurations. Figure 2c averages four within-cell ratios of mean scores, with the MSE ratio inverted. Full per-cell scores, window coordinates, and multiscale insulation results accompany the source data.

### *In silico* sequence editing

Wild-type and edited sequences were passed through the same cell-specific accessibility model and frozen XChroma within each system. The synEP series comprised twelve mESC clones with synthetic enhancer–promoter insertions, changes in their genomic separation, alternative engineered CTCF configurations, insertions between the enhancer and promoter, and enhancer/promoter excision controls^50^. Clone-specific RCMC measurements were compared with DNA-only XChroma, AlphaGenome ^7^, AlphaGenome 2^51^, and AkitaV2 ^20^ predictions in the corresponding edited genomes. We also trained the AkitaV2 architecture with a single output head on the same 54-billion-ligation mESC Micro-C resource used for XChroma ^6^, and averaged predictions from three late-training checkpoints (Supplementary Methods). Figure 2d pairs upper-triangle clone-matched RCMC with lower-triangle predictions over the same native interval; Fig. 2e shows 60 × 60-kb enhancer–promoter patches. Measured RCMC (800-bp bins) and predictions use linear O/E on native grids, with per-method enhancer–promoter and separate CTCF ranges fixed across corresponding constructs and controls. AlphaGenome 2 uses its ES-E14 imputed contact output. Supplementary maps use the same linear-O/E representations for RCMC and predictions, pairing edited constructs (upper) with Dre+Vika-S+V-A6B8-E11 (lower). This labels-only control contains parS and ANCH3 imaging labels without the synthetic enhancer, promoter, or engineered flanking CTCF sites; complete control maps are also shown. Supplementary Methods detail native intervals, model settings, the two sets of fixed per-method color limits, and processing.

For promoter insertions at the *Sox2* locus ^52^, we evaluated the uninserted reference and forward and reverse *Ef1a, Rpl13a*, and neutral insertions using the mESC accessibility predictor and frozen XChroma. Predicted maps and insulation responses were compared with RCMC. Local agreement was evaluated on a common reference-coordinate grid, comparing edited and WT predictions with the same edited RCMC profile (Supplementary Fig. 44).

The HAP1 accessibility predictor used WT ATAC-seq from GSE148175 ^108^. For HAP1, edited-minus-WT contact changes were compared with capture Hi-C ^53^. Focal loop responses used the change in mean ln(O/E) across 3 × 3 patches on the shared 5-kb grid. Edit-site insulation responses were log_2_(edited/WT) changes in 50-kb cooltools diamond profiles. Pearson correlations compared measured and predicted responses at the same loop pairs or edited sites. Supplementary Methods specify reference mapping, finite-value support, and display transformations.

For the THP-1 *PPIF* locus ^54^, WT and five replacement alleles were evaluated with the THP-1 accessibility model and frozen XChroma. Accessibility predictions averaged ten checkpoints at 49,100–50,000 steps (100-step intervals). Each allele replaced a 69–188-bp element with a 71-bp cassette; RCMC and predicted maps were compared at 1-kb resolution (Supplementary Fig. 46).

For developmental enhancer deletions, cell-specific accessibility models supplied DNA-only predictions for d2PGCLCs at *T* and the four dendritic-cell stages at *Irf8*. Edited DNA was generated by joining the flanks of each deleted interval and extending the downstream context to retain the input length. WT and edited predictions used the same WT-derived accessibility scaling factor. At *T*, net observed-contact loss across the 80-kb regulatory region was compared with day-2 expression loss in the seven deletion clones whose mean expression was below WT (Fig. 3h). These clones were selected from the ten assayed clones using measured expression loss greater than zero. At *Irf8*, we scanned 59 consecutive 1-kb intervals and quantified local contact-map responses in each stage; promoter-contact patches show the three intervals containing the +32-, +41-, and +56-kb enhancers (Fig. 4e). Supplementary Methods specify coordinate alignment, contact summaries, and the native loop-patch display.

### Deletion of T regulatory elements and clone validation

Candidate regulatory elements at *T* were deleted in BDF1-2-1 mESCs carrying *Blimp1*–mVenus and *Stella*–ECFP reporters, using a previously described editing procedure with modifications ^50^. Two guide RNAs flanking each element were cloned separately into PX459 V2.0 Cas9 plasmids ^109^ and delivered together. Correct sgRNA insertion was confirmed by Plasmid-EZ whole-plasmid sequencing (GENEWIZ). Approximately 8 × 10^4^ cells were transfected with Lipofectamine 2000 and 1 *µ*g total DNA, comprising the two guide plasmids at a 1:1 molar ratio. Selection used 1 *µ*g ml^−1^ puromycin from 24 to 48 h after transfection. Colonies were picked after growth in puromycin-free medium and expanded in parallel for genotyping and maintenance. Guide sequences and genotyping reactions are provided in Supplementary Table 3.

Clones were screened with internal and deletion-spanning primer pairs. Deletion-spanning products were gel-purified and sequenced; two distinct indel patterns confirmed deletion of both alleles. The phenotype dataset contains ten deletion clones representing E1, E2, E4, E5, E6, and E7, including E2del_H4. Clone identities, copy-number measurements, and genotype calls are given in Supplementary Table 3.

### PGCLC induction and phenotype measurements

Reporter mESCs were maintained without feeders in gelatin-coated plates at 37 ^*°*^C and 5% CO_2_. The culture medium contained serum, LIF, and MEK/GSK inhibitors. PGCLC induction followed the published BVSC system with modifications ^55–57^. Cells were preconditioned for 6 days in N2B27 with 0.4 *µ*M PD0325901, 3 *µ*M CHIR99021, and 1,000 U ml^−1^ LIF. EpiLCs were generated over 2 days on fibronectin with 20 ng ml^−1^ activin A, 12 ng ml^−1^ basic fibroblast growth factor, and 1% KnockOut Serum Replacement. Day-2 EpiLCs were seeded as aggregates of 4 × 10^3^ cells in low-binding U-bottom wells. PGCLC medium contained 500 ng ml^−1^ BMP4, 1,000 U ml^−1^ LIF, 100 ng ml^−1^ stem cell factor, and 50 ng ml^−1^ epidermal growth factor. Full medium formulations are given in the Supplementary Methods.

*T* expression was measured in mESCs and on day 2 of PGCLC induction. RNA was isolated with the RNeasy Micro Kit, and one-step reverse transcription and qPCR used the Luna Universal One-Step RT-qPCR Kit. Technical wells sharing an RNA-sample identifier were averaged before averaging across sample identifiers within each clone and stage. Two RNA samples were analyzed per clone and stage, except for wild-type mESCs and the E7 deletion clone in mESCs, which each had three. Supplementary Table 3 reports the mean and sample standard deviation across these RNA-sample means. Induction efficiency was the percentage of Blimp1–mVenus-positive cells on day 4, measured by flow cytometry, with two measurements per clone. Figure 3f expresses their mean relative to the wild-type mean of 23.3%.

### Statistics and reproducibility

The unit of analysis was a genomic window for contact-map benchmarking and a clone or assay sample for phenotype measurements. Figure 3f shows one clone per element; Fig. 3g plots all ten measured deletion clones across six elements, with clone identities listed in Supplementary Table 3. Each clone retains its own expression mean, whereas clones of the same element share one predicted contact change. Pearson correlation and a linear fit summarize the association between predicted contact changes and clone-level expression changes in Fig. 3g. Summary statistics are reported in the Supplementary Methods. The decoder comparison summarizes four cell lines for one trained model per architecture.

## Data availability

Dataset sources are listed in Supplementary Table 1. Guide and genotyping-primer sequences, clone-level copy-number measurements, and phenotype summaries are provided in Supplementary Table 3. The germline datasets have been deposited in NCBI Gene Expression Omnibus under SuperSeries accession GSE352738 ^58^, including RCMC data (GSE352731) and single-cell Multiome data (GSE352593). The deletion clones are available from the corresponding author upon reasonable request.

## Code availability

Code for XChroma training and inference (xtrain), sequence-to-accessibility training and inference (xatac), and contact-map evaluation metrics (xbench) is provided at https://github.com/ahansenlab/XChroma. The Supplementary Methods describe the model architecture, preprocessing, and scoring procedures.

## Acknowledgments

We thank Bin Zhang, Bojun Liu, Jie Liu, Geoff Fudenberg and members of the Hansen lab for insightful discussions and suggestions. We acknowledge computational resources and support provided by the MIT Office of Research Computing and Data (ORCD). AI tools were used to assist with manuscript writing and editing and to provide code assistance. All resulting text was reviewed and further edited by the authors, who take responsibility for the final manuscript.

