## Supplementary Information for "High-resolution prediction and *in silico* mutagenesis of 3D genome structure in unseen cell types"

Supplementary Methods, Supplementary Figures 1–60, Supplementary Notes 1–2,
and descriptions of Supplementary Tables 1–3 (three accompanying workbooks)

#### Contents

**Supplementary Methods** 3
- DNA sequence preprocessing 3
- ATAC-seq preprocessing 3
- Accessibility normalization 3
- Contact-map processing 4
- Training and evaluation partitions 4
- Network architecture 4
- Model training 5
- Decoder-training comparisons 5
- Comparison models and evaluation geometry 6
- Benchmark scoring and aggregation 8
- Difference of Gaussians filtering 10
- Measurement-depth and mouse reference comparisons 12
- Loop-strength agreement and anchor composition 12
- Germline contact-map display and cross-model evaluation 13
- Regulatory-element knockout series 15
- PGCLC induction and germline culture 16
- Phenotype summary statistics 17
- CTCF-depletion analyses 17
- Sequence-based accessibility prediction 20
- Accessibility and DNA-only contact benchmarks 21
- DNA-only sequence-edit applications 22

**Benchmark** 27
- Supplementary Figure 1 | Overview of the contact-map benchmark 27
- Supplementary Figure 2 | Relative benchmark scores before and after DoG filtering 28
- Supplementary Figure 3 | Whole maps and fine structure 29
- Supplementary Figure 4 | Spatial components underlying whole-map agreement 30
- Supplementary Figure 5 | Independent Micro-C validation of fine-structure agreement 31
- Supplementary Figure 6 | Spearman correlation for whole maps 32
- Supplementary Figure 7 | Spearman correlation for fine structure 33
- Supplementary Figure 8 | Pearson correlation for whole maps 34
- Supplementary Figure 9 | Pearson correlation for fine structure 35
- Supplementary Figure 10 | Stratum-adjusted correlation for whole maps 36
- Supplementary Figure 11 | Stratum-adjusted correlation for fine structure 37
- Supplementary Figure 12 | Five-bin cooltools insulation correlation for whole maps 38
- Supplementary Figure 13 | Five-bin cooltools insulation correlation for fine structure 39
- Supplementary Figure 14 | Multiscale insulation correlation for whole maps 40
- Supplementary Figure 15 | Multiscale insulation correlation for fine structure 41
- Supplementary Figure 16 | Distance-enrichment correlation for whole maps 42
- Supplementary Figure 17 | Distance-enrichment correlation for fine structure 43
- Supplementary Figure 18 | Eigenvector correlation for whole maps 44
- Supplementary Figure 19 | Eigenvector correlation for fine structure 45
- Supplementary Figure 20 | Directionality correlation for whole maps 46
- Supplementary Figure 21 | Directionality correlation for fine structure 47
- Supplementary Figure 22 | Structural similarity for whole maps 48
- Supplementary Figure 23 | Structural similarity for fine structure 49
- Supplementary Figure 24 | Mean squared error of whole contact maps 50
- Supplementary Figure 25 | Loop-strength agreement and anchor composition 51
- Supplementary Figure 26 | Effect of measurement depth on whole-map agreement 52
- Supplementary Figure 27 | Effect of measurement depth on fine-structure agreement 53
- Supplementary Figure 28 | Effect of measurement depth on multiscale insulation agreement 54
- Supplementary Figure 29 | Prediction accuracy in the training cell type 55
- Supplementary Figure 30 | XChroma and EPCOT intact Hi-C and Micro-C maps at *MYC* 56
- Supplementary Figure 31 | XChroma, EPCOT RCMC, and AlphaGenome maps at *MYC* 57
- Supplementary Figure 32 | XChroma, C.Origami, and Epiphany maps at *MYC* and *HBB* 58
- Supplementary Figure 33 | XChroma and Akita maps at *MYC* 59

**Architecture and input ablations** 60
- Supplementary Figure 34 | Learned sampling patterns within the DCLS kernel 60
- Supplementary Figure 35 | Decoder-depth and sampling-density comparisons 61
- Supplementary Figure 36 | Dilation and decoder-construction comparisons 62
- Supplementary Figure 37 | Accessibility-depth comparison 63
- Supplementary Figure 38 | XChroma and C.Origami trained on the same mESC Micro-C dataset 64

**Case studies** 65
- Supplementary Figure 39 | DNA-only XChroma benchmark of whole maps 65
- Supplementary Figure 40 | DNA-only XChroma benchmark of fine structure 66
- Supplementary Figure 41 | DNA-only prediction across the synthetic enhancer–promoter distance series 67
- Supplementary Figure 42 | DNA-only prediction of synthetic CTCF configurations and regulatory-element excisions 68
- Supplementary Figure 43 | DNA-only prediction of synthetic constructs with an intervening CTCF cassette 69
- Supplementary Figure 44 | Promoter-insertion responses at the *Sox2* locus 70
- Supplementary Figure 45 | Complete HAP1 CTCF-edit difference maps 71
- Supplementary Figure 46 | Measured and predicted loop organization after regulatory-element replacement in THP-1 72
- Supplementary Figure 47 | Germline-stage maps at *Prdm14*, *Dnmt3b*, and *Tfap2c* 73
- Supplementary Figure 48 | Germline-stage maps at *Fgf5*, *Klf1*, and *Otx2* 74

### Supplementary Methods

#### DNA sequence preprocessing

DNA sequence was encoded as four channels corresponding to A, C, G, and T.

**Assembly and one-hot encoding.** The reference genome was GRCm39 for mouse analyses and GRCh38 for human evaluations. Repeat masking, soft masking, and blacklist filtering were not applied; lowercase sequence characters were read as their corresponding bases. Each position was one-hot encoded as a length-4 vector over A, C, G, and T and stored in a memory-mapped `float32` array.

**Unknown bases and chromosome ends.** In the training input, N was encoded as 0.25 in each of the four channels. Unavailable sequence at chromosome ends was padded with the same vector. The reported genome-wide human predictions encoded non-ACGT bases as zero in all four channels, whereas the training input used 0.25. Predictions in windows containing ambiguous sequence can therefore differ with the encoding used.

Accessibility was appended as the fifth input channel. Each input contained 1,000,000 genomic positions.

#### ATAC-seq preprocessing

The model takes DNA sequence and an ATAC-seq chromatin-accessibility track. Supplementary Table 1 lists the ATAC experiment used for each cell type. For the mESC training input, single-cell ATAC-seq data from GSE227320[110] were aggregated into a pseudo-bulk track and processed as follows.

**Alignment.** Mouse paired-end FASTQ files were aligned to GRCm39 using `bwa-mem2 mem`[111], and the output was piped directly to `samtools sort`[112] to generate a coordinate-sorted BAM.

**Duplicate removal.** `samtools markdup` requires the `ms` and `MC` tags written by `samtools fixmate -m`, which in turn requires name-sorted input. The BAM was therefore name-sorted, processed with `fixmate -m`, coordinate-sorted, and then processed with `markdup -r`.

**Fragment occupancy at 1-bp resolution.** Coverage was generated with `bamCoverage -binSize 1 -extendReads`[113], excluding chrX, chrY, and chrM from normalization. The `-extendReads` option assigns coverage across the full insert for each read pair, yielding a fragment-occupancy track.

The accessibility input represents fragment occupancy: each paired-end fragment contributes signal across its full insert. Tn5 insertion-site tracks quantify events at fragment ends and therefore encode a different signal, even when peak locations agree. Fragment occupancy was retained before logarithmic transformation and genome-wide scaling.

**Memory-mapped ATAC-seq arrays.** Each bigWig was converted into one chromosome-length `float16` array per main chromosome containing `log(1+x)` signal. Chromosome lengths were checked against the reference assembly before conversion. Contiguous slices of these arrays supplied the 1-Mb accessibility inputs.

#### Accessibility normalization

Training used fragment-count accessibility values without RPGC normalization.

At base pair $b$, the mESC training accessibility input was $\log(1 + c_b)$, where $c_b$ is the fragment count, divided by a fixed scaling constant estimated from regularly spaced 1,000-bp segments sampled across chromosomes.

The order of these transformations matters. Multiplying fragment counts by a depth-normalization factor $a$ before transformation produces $\log(1 + ac)$. Subsequent percentile scaling does not, in general, make this representation equivalent to scaled $\log(1 + c)$. The training input used unnormalized fragment counts.

**Genome-wide scaling.** The mESC training track used a fixed scaling constant of 5.527300 and a scale multiplier of 1.0. Approximately one million bases per chromosome were sampled in 1,000-bp segments at fixed strides, and their combined 99th percentile was used for scaling. The sampled 99th-percentile estimate was finite and positive.

For genome-wide human inference, fragment coverage in each ATAC-seq track was first transformed as $\ln(1 + c_b)$ and then divided by that track's own fixed genome-wide 99th-percentile estimate of the transformed signal. The same scalar was applied across all prediction intervals for that track.

Missing bigWig values were set to zero before log transformation. Missing chromosome tracks and unavailable portions of accessibility slices also yielded zeros, without a separate missingness channel.

**Developmental accessibility sources.** Germline ESC accessibility was derived from pooled single-cell ATAC-seq data from Nagano et al. (GEO GSE352593)[114]. Day-1 PGCLC accessibility data were obtained by single-cell ATAC-seq as part of a Multiome assay (GEO GSE352593). Bulk ATAC-seq data for day-2 and day-4 PGCLCs were generated in previous bulk ATAC-seq experiments (GSE183801)[115]. These experimental sources are distinct from the mESC training accessibility data. Day-1 PGCLC Multiome data are separate from the published germline ATAC-seq series listed in Supplementary Table 1.

#### Contact-map processing

The model was trained exclusively on a deep mESC Micro-C map containing approximately 54 billion unique ligations[116]; no other contact data were used. The map was genome-wide rather than capture-based. The following steps generated the training-target array.

**Resolution and window size.** Reads were processed into a cooler[117] at 1-kb resolution. Each 1-Mb training window therefore comprised $1000 \times 1000$ bins, matching the decoder output.

**Balancing.** Training used balanced contact counts obtained by applying the bin weights stored with the mESC Micro-C map in cooler format. A fixed distance-dependent expectation was used for target normalization.

**Adaptive coarse-graining.** Targets were adaptively coarse-grained with cooltools[118]. Bins of 1 kb far from the diagonal contain few contacts even in a 54-billion-ligation map. Bins with sufficient counts remained at 1-kb resolution, whereas sparse bins were pooled with neighboring bins until they contained sufficient signal, for up to 12 levels. Blocks smaller than $9 \times 9$ were padded with NaN to meet the routine's minimum input size and cropped afterward. This procedure reduced the Poisson noise in sparse long-range targets that the model could otherwise overfit.

**Observed/expected normalization.** The target was the natural logarithm of the ratio of the coarse-grained balanced contact matrix to a fixed per-distance expectation. Training minimized masked mean squared error between the prediction and this target; unavailable target entries were excluded. The distance-dependent expectation was expanded into a $1000 \times 1000$ matrix according to absolute bin separation. Its smallest value was added to both the contact and expectation before taking their ratio. Transformations used for the benchmark maps are described under Benchmark scoring and aggregation.

#### Training and evaluation partitions

Mouse embryonic stem cell Micro-C was the only contact dataset used for training. Chromosomes 8, 9, and 10 were excluded from training-window sampling. Chromosomes 9 and 10 were used for model-development evaluation.

The contact-prediction backbone was trained on mESC Micro-C. Human predictions and predictions for non-mESC germline stages were generated without contact-model fine-tuning. Sequence-based accessibility prediction and its use for DNA-only contact prediction are described below.

#### Network architecture

XChroma and the cell-specific sequence-to-accessibility models were implemented in PyTorch.

XChroma is a one-dimensional encoder followed by a two-dimensional decoder, using convolutional networks[119]. The encoder reads a 1-Mb window as five channels, four for the one-hot DNA and one for accessibility, and reduces it to 1,000 bins of 1 kb through six transitions after the input stage. Five transitions downsample the sequence; the final transition preserves its length. In the double-convolution encoder, each transition after the input stage consists of an anti-aliased max pool followed by two width-9 convolutions, each preceded by group normalization[120] and GELU[121]; the last transition omits pooling. Each transition is followed by a separate two-convolution refinement branch. Its output is added to the transition features before the next stage, while the final refinement output supplies the pairwise bridge. The input transition contains two convolutions, each followed by group normalization, and its refinement uses convolution, group normalization, and ReLU; subsequent refinement branches use pre-normalization and GELU. The decoder forms a pairwise map from the encoder's output by an outer sum, $F_{cij} = f_{ci} + f_{cj}$, where $f$ is the encoder feature, $c$ indexes channels, and $i, j$ index 1-kb positions. The map is refined through two-dimensional residual blocks with dilated convolutions with learnable spacings (DCLS)[122].

Supplementary Note 1 gives the parameter distribution and why the decoder blocks learn their tap positions within a fixed dilation ladder.

| Stage | Operation | Output shape | Channels |
| --- | --- | --- | --- |
| Input | one-hot DNA (4) + accessibility (1) | $5 \times 1{,}000{,}000$ | 5 |
| Input transition | input, two convolutions | $64 \times 1{,}000{,}000$ | 64 |
| Input refinement | refinement, two convolutions | $64 \times 1{,}000{,}000$ | 64 |
| Encoder stage 2 | pool 5, then two convolutions | $96 \times 200{,}000$ | 96 |
| Encoder stage 3 | pool 5, then two convolutions | $128 \times 40{,}000$ | 128 |
| Encoder stage 4 | pool 5, then two convolutions | $128 \times 8{,}000$ | 128 |
| Encoder stage 5 | pool 4, then two convolutions | $128 \times 2{,}000$ | 128 |
| Encoder stage 6 | pool 2, then two convolutions | $128 \times 1{,}000$ | 128 |
| Encoder stage 7 | two convolutions, no pooling | $128 \times 1{,}000$ | 128 |
| bridge | outer sum, $F_{cij} = f_{ci} + f_{cj}$ | $128 \times 1{,}000 \times 1{,}000$ | 128 |
| stem | $1 \times 1$ projection | $64 \times 1{,}000 \times 1{,}000$ | 64 |
| decoder | 21 DCLS blocks; 9 learnable taps per channel within $7 \times 7$ support | $64 \times 1{,}000 \times 1{,}000$ | 64 |
| output | $1 \times 1$ to 5 channels, then $1 \times 1$ to 1 | $1 \times 1{,}000 \times 1{,}000$ | 1 |

Pooling factors are $5, 5, 5, 4, 2, 1$, so the 1-Mb window arrives at the decoder as 1,000 bins of 1 kb. The pool is the anti-aliased max pool of [123] and carries no learnable parameters. A $1 \times 1$ projection followed by group normalization and GELU maps the 128-channel bridge output to the decoder's 64 channels. The output is one channel of natural-log observed/expected contact at 1-kb resolution.

#### Model training

XChroma was trained from scratch. Supplementary Table 2 summarizes the training configuration. The main prediction model is specified in Methods; ablation studies retain their separately specified models; accessibility models are specified below.

**Training hardware.** Training used one H200 GPU with single-precision computation.

**Training samples.** Each sample comprised a 1-Mb DNA interval, its accessibility track, and a contact target in natural-log observed/expected space. Training used a batch size of 4. DNA was randomly shifted by up to 100 bp while accessibility and contact-map coordinates remained unchanged. Reverse-complement augmentation was disabled.

**Optimization.** Adam[124] used a learning rate of $5 \times 10^{-4}$ and $\beta = (0.9, 0.999)$. DCLS tap coordinates used a separate parameter group at five times the base learning rate and zero weight decay. After each optimizer update, tap coordinates were projected onto their permitted kernel support.

**Initialization.** No pretrained weights were loaded. The data loader used a base seed of 314; model-weight initialization was not seeded.

#### Decoder-training comparisons

Supplementary Figures 35 and 36 compare one recorded training run per decoder configuration. The reference uses 21 DCLS blocks, nine taps per channel, and a dilation ladder from 1 to 64 repeated three times. The depth comparison uses 7, 14, and 21 blocks. The sampling comparison uses 4, 9, 16, 25, and 36 taps within the same $7 \times 7$ support. The alternative dilation configuration repeats the 1–128 ladder twice, giving 16 blocks. Conventional convolution[119] and fixed-grid ConvNeXt[125] provide the decoder-construction comparisons.

All decoder configurations used 1-Mb mouse windows at 1-kb resolution, mESC Micro-C targets, pseudo-bulk mESC accessibility, and a batch size of 4. Scores are the median per-window Pearson correlation on $\ln(\mathrm{O/E})$ development regions on chromosomes 9 and 10. We summarize training progress using the score at a common budget of 16,000 recorded optimizer steps and the first recorded step whose score equals or exceeds 0.500. The common budget is the first recorded step at which the reference reached 0.500; all ten configurations had an evaluation at that step.

Both summaries use raw observations, without smoothing or interpolation. Evaluations were generally recorded every 1,000 steps. NR indicates that 0.500 was not observed by the last recorded evaluation, whose step is reported alongside it. Each configuration contributes one recorded run, summarized by its fixed-budget agreement and time to the correlation threshold.

**Accessibility depth.** Supplementary Figure 37a compares full-depth, 50%, and 25% mESC ATAC-seq inputs. Retained fractions were checked from the fragment-coverage sum on chromosome 19. Each model used its corresponding accessibility input during both training and evaluation; full-depth Micro-C targets and their distance-dependent expectation were held fixed. Global 99th-percentile normalization was calculated separately for each input (5.527300, 4.914062, and 4.234375 for 100%, 50%, and 25%, respectively). The learning rate was $5 \times 10^{-4}$. The three runs were summarized at 16,000 steps and by their first recorded attainment of a median Pearson correlation of 0.500, without smoothing or interpolation.

**C.Origami retraining on mESC Micro-C.** C.Origami was retrained with its official implementation and training procedure[126] on the same 54-billion-ligation mESC Micro-C resource[116]. Training used mm39 DNA, mESC ATAC-seq from GSE227320[110], and mESC CTCF ChIP-seq from GSE183828 (ENA PRJNA762069)[115]. CTCF reads were merged, subsampled to 30 million with `seqtk`[127] (seed 2021), aligned to mm39 with BWA-MEM[128], and processed with `bamCoverage` (RPKM, 1-bp bins) and `bigwigCompare`[113]. The 1-kb contact resource was coarsened to 10 kb and balanced with `cooler balance`[117, 129]; training targets retained 256 diagonals per chromosome. Predictions were generated zero-shot from human inputs on GRCh38. We evaluated mESC-retrained C.Origami and XChroma (Supplementary Fig. 38a) against the same human ENCODE Hi-C references on the 10-kb scoring grid, using $\ln(\mathrm{O/E})$ clipped to $[-2, 2]$, retained missing values, and the off-diagonal mask $|i - j| > 2$. Each model was scored against measured Hi-C using its own finite support. Finite per-window scores were matched by cell line, metric, chromosome, and start, yielding 2,612 GM12878, 2,611 HCT116, 2,613 HepG2, and 2,607 K562 windows. We evaluated the eight whole-map metrics and insulation correlations at 50, 100, 150, and 250 kb, without DoG filtering. Violin plots show the eight whole-map metrics and fixed five-bin (50-kb) insulation score; curves show insulation correlations at 50, 100, 150, and 250 kb for each cell line. Both displays summarize the median and interquartile range across windows. Violin densities use Scott's bandwidth[130] within observed ranges. MSE densities were estimated in $\log_{10}$ space and displayed on a logarithmic axis. Lower MSE indicates better agreement.

#### Comparison models and evaluation geometry

We compared XChroma with five methods: EPCOT[131], AlphaGenome[132], Akita[133], C.Origami[126], and Epiphany[134]. EPCOT's intact Hi-C, Micro-C, and RCMC heads were scored separately, giving seven comparison configurations. Per-cell means and window counts for Fig. 1b are provided in the Source Data for Fig. 1.

**Training data and model inputs.** XChroma and the comparison configurations differ in training data and input modalities, as summarized below.

| Model or configuration | Contact-map training data | Inputs |
| --- | --- | --- |
| XChroma | Mouse embryonic stem cell (mESC) Micro-C[116]; no human contact data | DNA and ATAC-seq |

| Model or configuration | Contact-map training data | Inputs |
| --- | --- | --- |
| EPCOT, intact Hi-C head | Human intact Hi-C, including GM12878, HCT116, HepG2, and K562; shared encoder also trained with H1 and HFFc6 Micro-C[131] | DNA and ATAC-seq |
| EPCOT, Micro-C head | H1 and HFFc6 Micro-C; shared encoder also trained with human intact Hi-C[131] | DNA and ATAC-seq |
| EPCOT, RCMC head | mESC RCMC; fine-tuned from a human model[131] | DNA and ATAC-seq |
| AlphaGenome | Human and mouse contact maps from the 4D Nucleome collection[132] | DNA; cell-type-specific output |
| Akita | HFF, H1ESC, GM12878, HCT116, and IMR90 Hi-C or Micro-C[133] | DNA; dataset-specific output |
| C.Origami | IMR-90 Hi-C[126] | DNA, ATAC-seq, and CTCF ChIP-seq |
| Epiphany | GM12878 Hi-C[134] | DNase-seq, CTCF, H3K27ac, H3K4me3, and H3K27me3 ChIP-seq |

Training-cell exposure therefore differs among methods. Akita was trained on both evaluated cell lines, whereas C.Origami was trained on a different human cell line. Epiphany was trained on GM12878 with chromosomes 3, 11, and 17 held out. The EPCOT human contact heads share a jointly trained encoder; the mouse model containing the RCMC head was fine-tuned from this human model[131]. The mouse EPCOT models used in developmental case studies are described separately. XChroma used mESC contact data only; its training and development chromosome partition is described under Training and evaluation partitions.

**Evaluation coverage.** The benchmark contains 25 configuration–cell-line combinations. EPCOT's three heads, C.Origami, and Epiphany were evaluated in GM12878, HCT116, HepG2, and K562. AlphaGenome was evaluated in GM12878, HCT116, and HepG2, and Akita in GM12878 and HCT116. These comparisons use genome-wide prediction windows, distinct from the local RCMC regions used for the developmental applications. The genomic window set depends on the comparison configuration. Epiphany's GM12878 evaluation is restricted to its held-out chromosomes 3, 11, and 17.

**C.Origami CTCF inputs.** CTCF signal tracks were generated following the official C.Origami preprocessing pipeline[126]. For HCT116, HepG2, and K562, merged ChIP-seq and control BAMs were capped near 30 million reads (`samtools`[112], seed 2021). `bamCoverage` produced 1-bp RPKM tracks and `bigwigCompare` $\log_2$ ChIP/control signals[113]. GM12878 used the official tracks. Both released and mESC-retrained models used these human inputs (Supplementary Table 1).

**Scoring grids.** The benchmark scoring grids are 1 kb for EPCOT, 2 kb for AlphaGenome and Akita, and 10 kb for C.Origami and Epiphany. These labels describe the benchmark arrays. They are distinct from the native output grids of AlphaGenome and Akita (2,048 bp) and C.Origami (8,192 bp). Akita takes a 1,048,576-bp sequence and emits a central $448 \times 448$ map at 2,048 bp, spanning 917,504 bp[133]. EPCOT uses 600 kb of context to predict the central 500 kb at 1 kb. Within each configuration, XChroma and the comparison model are evaluated against the same measured-map source and scoring geometry.

**Map orientation.** Contact maps are oriented with the main diagonal from the upper-left to the lower-right corner. Genomic axes follow the direction indicated for each panel. Composite maps place measured contacts above the diagonal and predictions below it. Insets and positional annotations follow the corresponding genomic axes.

**Overview contact maps (Fig. 1a).** The four foreground human maps show GRCh38 chr8:127.0–128.0 Mb, containing *MYC*, at native 1-kb resolution. Each square combines ENCODE Hi-C[135] in the upper-right triangle with XChroma predictions in the lower-left triangle. The four cell lines are GM12878, K562, HCT116, and HepG2. Human measured counts were balanced by 20 iterations of

ICE[129] within the full 1-Mb window. Balanced measurements and exponentiated native XChroma predictions were divided by their respective per-diagonal arithmetic means across that window. The ratios were transformed to natural-log observed/expected, and clipped to $[-2, 2]$. Each cell's measurement and prediction share color limits set by the pooled 1st and 99th percentiles of the displayed arrays. The mESC training-target stack shows measured Micro-C at *Fgf5*, *Otx2*, and *Prdm14*, from back to front, in 1-Mb windows at 1-kb resolution. These already ICE-balanced contacts were processed directly by the same full-window observed/expected transformation and clipping, with separate 1st–99th percentile limits for each map. The foreground human and mESC maps use the same orange palette and retain their native grids. Missing and zero-count entries remain white; finite zeros in natural-log observed/expected remain valid values. Human rear stack layers provide illustrative context.

#### Benchmark scoring and aggregation

The benchmark uses seven metrics from the contact-map comparison framework of Gjoni *et al.*[136]: Spearman correlation, stratum-adjusted correlation (SCC), structural similarity (SSIM), mean squared error (MSE), and Spearman correlations of distance-enrichment, eigenvector, and contact-directionality profiles. Pearson correlation and cooltools insulation agreement[118] complete the nine-metric comparison. Insulation is evaluated with a fixed five-bin window and at multiple physical window sizes. Figure 1b reports five of the nine metrics: Spearman, Pearson, insulation, distance enrichment, and MSE. Supplementary Figures 2 and 6–24 give all 597 supported metric and filter combinations.

**Map representation.** Whole-map scoring is expressed in natural-log observed/expected contact space. Observed contacts are divided by a per-diagonal expectation and log-ratios are clipped to $[-2, 2]$; model-specific transformations account for outputs already in observed/expected space. Whole-map evaluation scores normalized maps directly; fine-structure evaluation scores measurements and predictions after the same difference-of-Gaussians (DoG) filter. Missing log-ratios are retained as NaN during clipping; finite zero log-ratios represent contact equal to its expectation. For observed maps, per-diagonal expectations are computed from finite positive contacts; zero observed counts have undefined logarithms and enter the missing-value mask. Before scoring, the band $|i - j| \leq 2$ was masked for AlphaGenome, Akita, and C.Origami, using two bins on each configuration's scoring grid; EPCOT and Epiphany did not receive this additional mask. Each prediction was scored separately against the measurement. Missing entries were then handled by the metric-specific operators below, and the common window set for aggregation was defined from finite scalar scores.

**Correlation and squared error.** For vectors $x$ and $y$ containing the corresponding entries supplied to a metric, Pearson correlation is

$$r(x, y) = \frac{\sum_{i=1}^{m} (x_i - \bar{x})(y_i - \bar{y})}{\sqrt{\sum_{i=1}^{m} (x_i - \bar{x})^2} \sqrt{\sum_{i=1}^{m} (y_i - \bar{y})^2}}.$$

Spearman correlation applies this expression to the ranks, assigning average ranks to ties. Mean squared error is

$$\mathrm{MSE}(x, y) = \frac{1}{m} \sum_{i=1}^{m} (x_i - y_i)^2.$$

Pearson and Spearman quantify linear and rank agreement, respectively; MSE quantifies mean squared differences. Window-level summaries use each configuration and cell line (Aggregation and distributions).

**Stratum-adjusted correlation.** SCC was calculated with the HiCRep implementation[137] distributed with the scoring framework[136]. Missing entries in either matrix were replaced with zero in both matrices. The implementation uses upper-triangle strata at separations $d = 1, \ldots, N - 1$ bins, without an additional smoothing step. Within stratum $d$, let $n_d$ be the number of nonzero entries in the sum of the two sparse stratum vectors. The stratum correlation is computed from sparse row moments using this $n_d$. With stratum correlation $r_d$ and variance-stabilized weight $w_d = n_d(1 + 1/n_d)/12$ for $n_d \geq 2$, the score is

$$\mathrm{SCC} = \frac{\sum_d w_d r_d}{\sum_d w_d}.$$

Nonfinite stratum correlations and weights are individually replaced with zero. Strata with $n_d < 2$ therefore have zero weight. The near-diagonal positions masked by the comparison configuration also enter the symmetric zero fill.

**Structural similarity.** SSIM[138] compares local means, variances, and covariance using the scoring framework's call to `skimage.metrics.structural_similarity`[136, 139]. For local patches $x$ and $y$, its local score is

$$\mathrm{SSIM}(x, y) = \frac{(2\mu_x\mu_y + C_1)(2\sigma_{xy} + C_2)}{(\mu_x^2 + \mu_y^2 + C_1)(\sigma_x^2 + \sigma_y^2 + C_2)}.$$

The scalar score averages local similarities. The metric wrapper supplies the measured map first, defining $L$ as its dynamic range after paired missing entries are filled with zero. Default settings use uniform $7 \times 7$ patches, sample covariance, $C_1 = (0.01L)^2$, and $C_2 = (0.03L)^2$. SSIM is evaluated on whole maps and on fine-structure maps produced by applying the same DoG filter to measurements and predictions. In both cases, comparisons use paired windows with finite scores for XChroma and the comparison model; the measured map defines the dynamic range for each scoring call.

**Contact-profile metrics.** Fixed-window insulation, distance enrichment, eigenvector, and contact directionality are scored by Spearman correlation between the corresponding profiles. For the distance-enrichment and contact-directionality operators, missing positions in either map are set to NaN in both maps before constructing the profiles. Their individual constructions are defined below.

**Fixed-window insulation.** Scored natural-log observed/expected maps were exponentiated to linear observed/expected before applying the dense cooltools diamond operator[118] with a window of five bins, `ignore_diags=2`, and median normalization. The operator averages finite contacts between bins on opposite sides of each genomic position within the diamond window; undefined values remain missing. Predicted and measured profiles were compared by Spearman correlation over shared finite positions, requiring at least ten positions and non-constant profiles. The five-bin window corresponds to 5, 10, or 50 kb on the 1-, 2-, and 10-kb scoring grids, respectively.

**Distance enrichment.** Following the scoring implementation[136], NaNs are replaced with zero and zero entries are excluded. Remaining values receive a constant offset equal to the absolute minimum retained value. Their median is then calculated separately at each genomic separation. The distance-enrichment score is the Spearman correlation between the resulting ordered profiles. The constant offset does not alter ranks. Separations without retained entries are omitted; profiles of unequal length are truncated to the shorter length before comparison.

**Eigenvector agreement.** The eigenvector metric follows the first-principal-component profile comparison of Gjoni *et al.*[136]. Positions missing in either map were masked in both maps before NaNs were replaced with zero. Each map's columns were then centered without variance scaling. For the singular value decomposition $X_c = U\Sigma V^{\mathsf{T}}$, the profile is the first component score vector $t = \sigma_1 U_{:,1}$. PCA used one component, the ARPACK solver, and a random state of zero, with the default solver as a fallback if needed[140]. The signed Spearman correlation between the two profiles is retained, using the library's component-sign convention. Profiles require at least ten jointly finite positions and nonzero variance. This score measures agreement between the first-principal-component profiles. All 25 configuration–cell-line combinations are covered, with 25 whole-map and 17 fine-structure evaluations.

**Contact directionality.** The scoring implementation first sums the map along one matrix axis, giving $s_j = \sum_i X_{ij}$ over finite entries. The summed track is padded with 20 copies of its first value at both ends. At each profile position, $A_j$ sums the preceding 20 bins and $B_j$ sums the current bin and following 19 bins. With $E_j = (A_j + B_j)/2$, the directional profile is

$$D_j = \frac{B_j - A_j}{|B_j - A_j|} \left[ \frac{(A_j - E_j)^2}{E_j} + \frac{(B_j - E_j)^2}{E_j} \right].$$

Ties with $A_j = B_j$ or zero $E_j$ give undefined values before masking. The first and last $\lfloor 0.1N \rfloor$ positions are then set to zero. Predicted and measured profiles are compared by Spearman correlation[136]. The 20-bin span corresponds to 20, 40, or 200 kb on the respective scoring grids. Undefined scores remain missing.

**Multiscale insulation.** The additional insulation series contains 5, 10, 15, 25, 50, and 100 kb windows for EPCOT; 10, 20, 30, 50, 100, and 200 kb for AlphaGenome and Akita; and 50, 100, 150, and 250 kb for C.Origami and Epiphany. These entries use the same cooltools operator as the fixed five-bin metric. Maps are exponentiated to observed/expected space before applying the diamond operator, with two diagonals ignored and median normalization. The fixed five-bin score corresponds to the smallest reported physical scale on each scoring grid.

**Aggregation and distributions.** For each metric, comparison configuration, and cell line, both models are restricted to windows with finite scores in both. These paired windows are used for all displayed means, violin plots, and multiscale summaries. Figure 1b gives each available cell line equal weight. A finite score of zero is retained. The whole-map Spearman analysis contains 98,314 union windows and 97,924 jointly finite window pairs across the 25 comparisons; these counts represent genomic-window evaluations, including separate comparisons of the same interval. Violins use Gaussian kernel density estimation with Scott's bandwidth[130], restricted to the observed score range and normalized to the same maximum width; dots and printed numbers show medians, and bars show the interquartile range. Multiscale curves show medians and interquartile bands. Figure 1b uses ratios of cell-line mean scores rounded to four decimal places.

**Direction of agreement.** Larger correlation and SSIM values indicate greater agreement; smaller MSE indicates smaller error. Supplementary Figure 2 pairs whole-map and fine-structure rows for each comparison configuration, reporting the ratio of the equal-cell XChroma mean to the corresponding comparison-model mean. These ratios use unrounded means and are displayed to two decimal places. Ratios are omitted when the comparison-model mean is nonpositive. The window-level distributions report the corresponding absolute scores. The cell-win count is the number of evaluated cell lines with a strictly higher XChroma paired mean, or a strictly lower mean for MSE; ties do not count as wins. The denominator is the total number of evaluated cell lines for that configuration and metric. Each metric is reported separately.

**Reporting comparisons.** The intact Hi-C head represents EPCOT in Fig. 1b. Across the four equally weighted benchmark cell lines, it performed best among the three EPCOT heads on eight of the nine whole-map metrics; the Micro-C head had higher distance-enrichment correlation. All three heads are retained in the distributions.

#### Difference of Gaussians filtering

Fine-structure evaluation complements whole-map agreement by applying DoG filtering[141, 142] at a common physical scale across scoring grids. Filtering defines spatial features; scoring uses the metrics described above, including those of Gjoni *et al.*[136].

The filter uses the scale-space construction applied in Mustache[142]. The Gaussian widths are $\sigma_1 = 3.20\,\mathrm{kb}$ and $\sigma_2 = \sigma_1 2^{1/10}$, converted to bins for each scoring grid. Their difference has a peak wavelength of approximately 14.72 kb. EPCOT, AlphaGenome, and Akita support these widths; C.Origami and Epiphany are omitted because $\sigma_1 = 0.32$ bin on their 10-kb grids. SSIM is evaluated on both whole maps and DoG-extracted fine structure; MSE is reported for whole maps only in both the genome-wide benchmark and the germline case study.

**Gaussian widths and nominal peak wavelength.** The Gaussian widths specify a filter whose strongest response occurs at a longer wavelength. For an unmasked continuous Gaussian, let $k$ denote spatial frequency in cycles per kilobase. The DoG transfer function is

$$H(k) = \exp(-2\pi^2\sigma_1^2 k^2) - \exp(-2\pi^2\sigma_2^2 k^2), \qquad \sigma_2 > \sigma_1.$$

The positive-frequency maximum satisfies $H'(k_*) = 0$, giving

$$k_* = \sqrt{\frac{\log(\sigma_2^2/\sigma_1^2)}{2\pi^2(\sigma_2^2 - \sigma_1^2)}}, \qquad \lambda_* = \frac{1}{k_*}.$$

For the benchmark filter, $\sigma_1 = 3.20\,\mathrm{kb}$ and $\sigma_2 = \sigma_1 2^{1/10}$ give a nominal peak wavelength of 14.72 kb. On a grid of $r$ kb per bin, the implemented widths are $\sigma_1/r$ and $\sigma_2/r$ bins. Specifying widths in physical units preserves the intended genomic scale across comparison grids. The mask-normalized implementation is described below.

Each Gaussian is normalized by the smoothed validity mask. With map $X$ and binary validity mask $M$, define $X_M$ as $X$ at valid positions and zero elsewhere. Let $G_\sigma$ denote a Gaussian kernel and $*$ convolution. The mask-normalized Gaussian smoothing is

$$\widetilde{G}_\sigma(X) = \frac{G_\sigma * X_M}{G_\sigma * M},$$

where values are retained only when the denominator exceeds $10^{-6}$. In $X_M$, zero placeholders contribute to the mask-normalized convolution, with validity determined by $M$. The DoG is $\widetilde{G}_{\sigma_1}(X) - \widetilde{G}_{\sigma_2}(X)$, retained only at positions valid in the original nonzero finite-value mask. Gaussian smoothing uses nearest-edge extension. This mask excludes genuine zero log-ratios as well as any entries encoded as zero; NaN entries remain excluded. The same filter parameters are applied to the measured map and both predictions within a comparison. The illustration in Supplementary Figure 3 and the three-cell measured-depth analysis in Supplementary Figures 26–28 use finite pixels, including zero log-ratios, for normalized filtering. Missing entries remain missing. The illustration uses Gaussian widths of 4 and 10 kb on a 2-kb grid, truncation at four standard deviations, and the same nearest-edge extension. Measured-map validity was reconstructed from the original count tiles through balancing, $2 \times 2$ aggregation, and observed/expected normalization before clipping. AlphaGenome uses the existing human prediction cache, followed by the observed/expected normalization used for this example. Whole-map and signed filtered-map correlations use the intersection of all three finite masks with $|i - j| > 2$, which is identical before and after filtering for all five reference windows.

**Spatial components and low-frequency controls.** Supplementary Figure 4a–c used 60 previously specified 500-kb windows at 1-kb resolution, with 15 from each of GM12878, HCT116, HepG2, and K562. Measured counts were balanced over their 1-Mb parent before extracting each 500-kb block. Measured blocks and exponentiated predictions were separately normalized by their positive finite mean at each genomic separation, transformed to natural-log observed/expected, and clipped to $[-2, 2]$. Missing values remained missing; finite zero log-ratios were retained.

For Supplementary Figure 4a, six components were constructed for each measured and predicted map from the original map and finite-mask-normalized Gaussian smoothers with widths of 0.8, 1.6, 3.2, 6.4, and 12.8 kb. The components comprise the difference between the original and least-smoothed map, four successive differences of smoothed maps, and the smoothest map. Nearest-edge extension, truncation at four standard deviations, and a denominator threshold of $10^{-6}$ were used throughout; original missing positions were restored. Each component variance was calculated over the same pixels finite in both original maps, using a divisor of $n$, and divided by the sum of the six component variances for that map. Percentages express each component's share of the sum of the six component variances. The exact definitions are given in Supplementary Note 2.

For Supplementary Figure 4b,c, the smooth prediction component was $L = C_5(P)$ and the fine residual was $H = \sum_{j=0}^{4} C_j(P) = P - L$. The same finite-mask-normalized Gaussian smoothing used a standard deviation of 12.8 kb (12.8 bins), nearest-edge extension, truncation at four standard deviations, and a denominator threshold of $10^{-6}$. Original missing prediction positions were restored after smoothing. The fine residual was not clipped further. Whole-map, smooth-only, and residual-only predictions were each compared with the same original measured map. All correlations, covariances, and standard deviations used the same pixels finite in the measured map, $P$, $L$, and $H$, over the full matrix without an additional diagonal exclusion. Population covariance and standard deviation used a divisor of $n$. The additive contributions to Pearson correlation are defined in Supplementary Note 2. All 60 windows were retained; four chromosome-1 start windows had fewer than 1,000 shared pixels and are shown as open points. Medians and interquartile ranges summarize the 60 windows.

**Experimental validation of fine-structure agreement.** Two independent mESC Micro-C pools[116] combined disjoint sets of five WT or untreated libraries and contained 10,737,690,027 and 11,025,690,855 contacts. We used native 1-kb mm39 maps. Non-overlapping 1-Mb tiles on chromosomes longer than 5 Mb were shuffled with NumPy random seed zero, and the first 250 formed a fixed candidate set. Twenty windows with fewer than 10% nonzero entries in either map were excluded, leaving 230 windows. Counts were balanced separately within each window by 20 ICE iterations[129], after removing bins whose log coverage lay more than five scaled median absolute deviations below the median. Contacts were divided by the mean positive contact value at each genomic separation, natural-log-transformed, and clipped to $[-2, 2]$. Zero counts remained missing; finite zero log-ratios were retained.

With one pool fixed as reference, the other was evaluated unchanged and after mask-normalized Gaussian smoothing with pre-specified standard deviations of 2 and 6 kb. The original missing mask was restored after smoothing. Each map also received the benchmark DoG filter with widths of 3.20 kb and $3.20 \times 2^{1/10}$ kb. Gaussian operations used nearest-edge extension, truncation at four standard deviations, and a denominator threshold of $10^{-6}$. Pearson and Spearman correlations were computed on one common mask per window: pixels finite in both original maps, all four smoothed maps, and all six DoG maps, excluding $|i - j| \leq 2$. At least 50,000 common pixels were required. The analysis was repeated with the pools exchanged. Both directions retain the same 230 windows. For the display in Supplementary Figure 5a, we considered six named mESC locus windows outside the 230-window quantitative cohort. Selection used focal enrichment in both original maps. Focal contrast was the central $3 \times 3$ mean minus the mean over a surrounding ring at Chebyshev distances $> 3$ and $\leq 8$ bins. The joint score was the smaller contrast across the two pools. We counted $5 \times 5$ local maxima with joint score $\geq 0.40$ at separations of 20–400 kb, suppressing neighboring maxima within five bins. Windows were ranked by this count, with median joint contrast in the two original maps breaking ties. The top-ranked *Nanog* window (mm39 chr6:122–123 Mb) was displayed in full at native 1-kb resolution. The same window and common mask were used for all eight images, without additional smoothing or interpolation. Whole maps share pooled finite 1st–99th percentile color limits. DoG displays show positive peaks with shared limits from zero to the pooled 99th percentile of positive values; correlations retain the full signed values. Panels b,c and the accompanying source data retain all 230 windows.

#### Measurement-depth and mouse reference comparisons

To assess the effect of measurement depth during evaluation, fixed XChroma predictions were compared with full-depth ENCODE Hi-C maps[135] and separately downsampled maps containing approximately 24.4 billion contacts in GM12878, HCT116, and K562. Each downsampled map was balanced and its distance-dependent expected values recomputed. Scoring used 1-Mb windows on a 2-kb grid with missing values retained. Windows required at least 1,000 finite paired pixels after excluding the central two diagonals on either side. Whole-map and fine-structure Pearson and Spearman correlations, the HiCRep SCC operator described above, and cooltools insulation correlations at 10, 20, 30, 50, 100, and 200 kb were evaluated. Each metric was compared on the intersection of windows with finite scores at both measured-map depths; the paired counts were 2,638, 2,656, and 2,645. The comparison measures the effect of reference-map sequencing depth on scores for fixed predictions.

The AlphaGenome reference comparison used 185 previously specified 1-Mb windows on mouse chromosomes 8, 9, and 10 with 2-kb bins. Native 1-kb Micro-C measurements and each XChroma prediction were aggregated to this grid, normalized by their distance-dependent expected values, and clipped to $[-2, 2]$ before scoring. Spearman correlation was evaluated outside the central two diagonals on either side, with the same whole-map and fine-structure operations as the original comparison. Existing AlphaGenome scores and all window coordinates were retained. The EPCOT mouse reference comparison was summarized separately using its 182 windows of 500 kb at 1-kb resolution.

#### Loop-strength agreement and anchor composition

Loop analyses used comparison-specific autosomal windows: 500-kb windows at 1-kb resolution for the three EPCOT contact heads, and 1-Mb windows at 2-kb resolution for AlphaGenome and Akita. EPCOT comparisons included GM12878, HCT116, HepG2, and K562; AlphaGenome included the first three cell lines; Akita included GM12878 and HCT116. The three EPCOT heads shared the same measured-map source and cached reference calls within each cell line. Reference loops were called with Mustache[142] using a reporting threshold of 0.1, initial scale of 1.6, sparsity threshold of 0.88, and maximum separation of 400 kb. For calling, log(O/E) matrices were exponentiated and stored in Cooler format[117] with unit balancing weights, retaining upper-triangle pixels at least two bins from the diagonal. Missing log-space values were set to zero before exponentiation, corresponding to an

O/E baseline of one for calling; this preparation was separate from the DoG filtering used to measure loop strength.

**Loop-strength agreement.** Reference positions were retained from the measured-map calls. Measured and predicted maps were transformed to the common log(O/E) space, clipped to $[-2, 2]$, then filtered with the mask-normalized DoG operator described above, treating exact zero values as missing. At each reference position, loop strength was the mean of the central $3 \times 3$ patch minus the mean of the surrounding $7 \times 7$ border. The border mean concatenated the four seven-bin edges, so each corner was counted twice. Each measured, XChroma, and comparison-model $7 \times 7$ patch was required to contain at least 80% finite values; positions were retained when all three resulting strengths were finite. Pearson correlations were computed between measured and predicted strengths across the shared retained loop positions within each configuration and cell line. Akita used reference positions from the AlphaGenome comparison on shared windows with identical measured maps; 2,425 GM12878 and 2,281 HCT116 windows contributed scored loops. Correlations for all 17 comparisons are shown in Supplementary Figure 25a. This continuous-strength analysis compared all three maps at the same measured-loop positions.

**Anchor composition.** Measured and predicted loops were called independently with the settings above across chromosomes 1–22. The Akita composition analysis used 2,437 GM12878 and 2,304 HCT116 windows. SCREEN cCRE annotations[143] within ±2.5 kb of each anchor midpoint were assigned with promoter taking precedence over enhancer and enhancer over CTCF. Low-DNase entries were excluded, and anchors without the remaining labels were classified as other. Unordered anchor pairs formed ten loop classes. The same calls were annotated after shifting both anchors by 20 kb. Fractions were calculated from loop-category counts within each configuration, cell line, map source, and position set. Supplementary Figure 25b shows equal-weight means of these cell-line fractions.

#### Germline contact-map display and cross-model evaluation

***Fgf5* promoter-contact strips.** Figure 3b compares XChroma predictions with stage-matched RCMC for ESC, EpiLC, d4c7PGCLC, and GSC[114]. Predictions cover mm39 chr5:97,902,000–98,902,000; RCMC maps cover the corresponding mm10 chr5:97,754,000–98,754,000 interval, with bin indices aligned. The full 1-Mb maps and 300-kb close-ups (bins 350–649) are displayed at 1 kb; finite off-diagonal values define the 1st–99th percentile limits separately for each source and crop. The promoter is assigned to bin 502, corresponding to the *Fgf5* TSS at chr5:98,255,514 in mm10. The strips contain rows 486–518 and columns 502–582, spanning the promoter-centered 33-kb interval and downstream positions from 0 to 80 kb. The same bin indices are used in the aligned mm39 prediction window. For each strip separately, the mean of its finite log-contact values at each absolute bin separation is subtracted from every value at that separation. Detrending is performed within the strip, not over the full parent map. No additional diagonal mask or smoothing is applied. All eight strips share a fixed display range from 0 to 0.626823; negative values are displayed at the lower limit, while the numerical arrays retain their signed values. Missing measurements are white. The ESC and GSC accessibility inputs for the *Fgf5* predictions and tracks are the same processed sources used for the corresponding *T*-locus predictions. ATAC-seq tracks span the same 81-kb horizontal interval as the contact strips (mm39 chr5:98,404,000–98,485,000; bins 502–582). Native 1-bp log1p-encoded accessibility values are inverse-transformed, averaged in 25-bp bins, and square-root-transformed. The maximum of each adjacent pair is displayed in 50-bp bins, with a common upper limit across stages. No smoothing or stage-specific rescaling is applied. *Fgf5* RNA expression is the arithmetic mean of the two replicate $\log_2$ RPM values in the supplied gene-expression table, using the same procedure as for *T* in Fig. 3d. A narrow bar at the annotated *Fgf5* TSS displays gene-level expression on a common scale across the four stages. The TSS is 486 bp upstream of the strip start and is positioned accordingly. Zero values in ESC and GSC are retained.

***T*-locus contact-map display.** For the measured RCMC maps in Fig. 3d, each full 1-Mb map was divided by its own distance-dependent expectation, calculated from finite positive balanced contacts at each bin separation. Natural-log observed/expected values were clipped to $[-2, 2]$. The pooled finite values from the four full maps defined shared 1st–99th percentile color limits, which were applied to the displayed 135-kb crops. Predictions and their insets retained a separate shared scale defined by the pooled 1st–99th percentiles of the seven 135-kb prediction maps.

***T*-locus accessibility display.** For Fig. 3d, we extracted the native 1-bp accessibility arrays over the same mm39 chr17:8,582,000–8,717,000 interval as the current predicted maps. The corresponding native RCMC interval is mm10 chr17:8,363,000–8,498,000, aligned by corresponding bin indices. Stored $\log(1 + x)$ values were inverted at each base before calculating means in fixed 25-bp bins. The square root of each bin mean was taken, and the maximum of each consecutive pair was displayed as a filled 50-bp bin. All seven stages share a 0–22 square-root axis. No background subtraction, smoothing, thresholding, or per-stage rescaling was applied.

For the d2PGCLC H3K27ac track in Fig. 3d, pooled ChIP–seq signal in counts per million (25-bp source bins) was mapped from mm10 to mm39 through a gap-free forward-strand alignment, averaged within the 135 corresponding 1-kb bins, and displayed on the shared linear H3K27ac axis.

Supplementary Figures 47–49 show all nine loci at the four measured stages, using native 1-kb arrays over each 1-Mb interval. All four measured stages use RCMC from Nagano et al. (GEO GSE352731)[114]. The quantitative analyses in Fig. 3c and Supplementary Figures 50 and 51 retain the original RCMC measurements. Measured maps retain balanced counts, with distinct masks for missing bins and zero counts. Display uses the natural logarithm of positive balanced counts; zero counts have no finite logarithm and are shown in white. Symmetric XChroma log observed/expected predictions are converted to log observed contacts by adding the shared training log expectation at each separation. Each locus uses one color scale set by the pooled 1st–99th percentiles of finite pixels with $|i - j| > 2$ across the four measured and four predicted maps. The band within two bins of the diagonal is masked. Predictions retain the full interval, including areas outside measured capture coverage. No smoothing or interpolation is applied to the native maps.

**Cross-model evaluation.** The same nine loci were evaluated in mESCs, EpiLCs, d4c7 PGCLCs, and GSCs, comparing XChroma with the Micro-C and RCMC outputs of the mouse-adapted EPCOT model and the intact Hi-C output of its human model[131] (Supplementary Figures 50 and 51). EPCOT predictions cover two adjacent 500-kb diagonal blocks within each 1-Mb locus interval. We therefore used those two blocks from every locus and stage, giving 72 matched evaluation windows at 1-kb resolution. Contacts between the two blocks were outside the comparison. XChroma subwindows were extracted from its existing 1-Mb predictions. The human intact Hi-C head was applied across species. The RCMC training intervals overlap *Klf1*; all loci were retained. The mESC stage shares its cell type with mouse training data, whereas EpiLCs, d4c7 PGCLCs, and GSCs represent transfer across cell states.

**Coordinates and contact representation.** RCMC coordinates use GRCm38/mm10 and EPCOT sequence/accessibility inputs use GRCm39/mm39. Lifting each 1-kb bin start gave exact correspondence to the uniform prediction grid at eight loci. At *Tfap2c*, 997 of 1,000 starts mapped, with non-uniform correspondence. EPCOT predictions used two consecutive 500-kb blocks from the mapped interval start. Scoring retained corresponding array indices without per-bin regridding, including at *Tfap2c*.

Each 500-kb block was normalized separately. XChroma log-observed predictions and EPCOT outputs were exponentiated using natural and base-2 exponentials, respectively. For each source, contacts were divided by their positive finite mean at each genomic separation, natural-log-transformed, and clipped to $[-2, 2]$. Zero and missing contacts remained undefined. The upper triangle was mirrored to form a symmetric map. These normalized maps were used for cross-model scores. Fig. 3c and the preceding full-window display use observed-contact representations.

**Support, filtering, and summaries.** Scores used the intersection of finite measured and predicted entries, excluding $|i - j| \leq 2$. Each subwindow required at least 1,000 common finite pixels; undefined metric values remained missing. We evaluated each EPCOT head with XChroma on head-specific common support and repeated the comparison on support shared by measurements and all four predictions. Both definitions yielded identical scores in this dataset. DoG filtering was applied after restricting maps to common support, using finite-mask-normalized Gaussian convolutions with widths 3.20 kb and $3.20 \times 2^{1/10}$ kb and nearest-edge extension; missing input positions remained missing. Nine metrics are reported for whole maps and eight metrics for fine structure: seven correlation-based metrics and SSIM, using the definitions above, including five-bin cooltools insulation. MSE is reported for whole maps only. The figures show all 72 window scores with medians and interquartile ranges. Repeated XChroma entries were counted once in each plotted distribution.

**Paired contact displays at the *T* locus.** Supplementary Figure 52 shows XChroma predictions and six EPCOT human intact Hi-C maps, each paired with the same stage-matched measured reference. The EPCOT head follows the selection in the four-cell benchmark (Methods); all three heads remain in the complete germline benchmark. EPCOT outputs were converted from base-2 logarithms to linear contacts and divided by the positive finite mean at each genomic separation over the full 500-kb parent window. Values were natural-log-transformed, clipped to $[-2, 2]$, and cropped to bins 180–314 (zero-based). EPCOT color limits remain $[-2, 2]$. All four available measured stages use RCMC from Nagano et al. (GEO GSE352731)[114]. Measurements and XChroma predictions were distance-normalized over their respective full 1-Mb parents before the same logarithm, clipping, and 135-kb crop. Measured maps share the limits $-1.696480$ and 1.133331, obtained from the pooled finite values of the four full 1-Mb RCMC maps after normalization and clipping, as in Fig. 3d. XChroma retains fixed limits of $-1.102155$ and 0.729643. Both prediction rows reuse identical measured values, masks, and color mapping; unavailable d1 and d2 measured triangles are gray. No smoothing or interpolation was applied.

**CTCF and cohesin profiles at the *T* locus.** Supplementary Figure 53a displays native 25-bp CPM signals from the same pooled CTCF and RAD21 ChIP-seq samples[115] used in Fig. 3d across mm10 chr17:8.369–8.449 Mb, with fixed ranges across stages of 0–30 CPM for CTCF and 0–1.5 CPM for RAD21.

***Irf8* accessibility display.** For Fig. 4c, stored $\log(1+x)$ ATAC tracks over mm39 chr8:121,403,000–121,563,000 were inverted per base, max-pooled in fixed 2-bp bins, square-root-transformed, and divided by the largest transformed value across the four stages. No background subtraction, smoothing, or stage-specific rescaling was applied.

#### Regulatory-element knockout series

The main Methods summarize the procedure; guide-plasmid preparation, transfection, genotyping, and phenotype analysis are described below.

**Paired-guide deletion strategy.** Guide design, plasmid generation, and mESC editing followed a previously described procedure with modifications[144]. Each of the seven candidate elements was targeted with two flanking sgRNAs designed using CRISPOR[145] against the mm10 mouse reference genome for SpCas9 with an NGG PAM. Each guide was cloned separately into pSpCas9(BB)-2A-Puro (PX459) V2.0 (Addgene plasmid 62988, a gift from Feng Zhang)[146]. The two sgRNA plasmids were delivered together to delete the intervening target region. Guide oligonucleotides are listed in Supplementary Table 3.

**Guide-plasmid preparation.** Oligonucleotides (GENEWIZ) were phosphorylated, annealed, and ligated into the BbsI site of PX459 using BbsI (New England Biolabs, R3539M). The ligation products were transformed into Mix & Go! chemically competent *E. coli* (Zymo Research, T3007) and plated on LB agar containing 100 $\mu$g ml$^{-1}$ carbenicillin. Individual colonies were expanded in liquid culture, and plasmid DNA was purified using Quick-DNA Miniprep (Zymo Research, D3025). Correct sgRNA insertion was confirmed using the Plasmid-EZ whole-plasmid sequencing service (GENEWIZ).

**Transfection and clone expansion.** Transfection, genotyping, and passage were carried out largely as previously described, with modifications[144]. mESCs at approximately 70–80% confluence were dissociated from 12-well plates using TrypLE Express Enzyme (Thermo Fisher Scientific, 12605010). Each transfection used approximately $8 \times 10^4$ cells and 1 $\mu$g total DNA, comprising the two sgRNA–PX459 plasmids at a 1:1 molar ratio. DNA and Lipofectamine 2000 (Thermo Fisher Scientific, 11668019) were complexed in Opti-MEM (Gibco, 31985062) according to the manufacturer's protocol. Cells were divided between 15-cm and 10-cm culture dishes in a 3:2 ratio. Selection with 1 $\mu$g ml$^{-1}$ puromycin began 24 h after transfection and continued for 24 h. Cells were then cultured in puromycin-free medium until individual colonies became visible. Colonies were manually picked and expanded in parallel 96-well plates: one for genotyping and the other for continued culture and cryopreservation in CELLBANKER (Zenoaq, 11910).

**Genotyping workflow.** Genomic DNA was prepared from individual clones using squish buffer containing 10 mM Tris–HCl (pH 8.0), 1 mM EDTA, and 25 mM NaCl. Internal (In–In) and external (Out–Out) primer pairs were designed using Primer-BLAST[147]. PCR used KOD One PCR Master Mix–BLUE (Sigma-Aldrich, KMM-201NV-5X1ML), and products were resolved on 1% agarose gels. Candidate deletion clones lacked the internal amplicon and yielded an external amplicon of the expected deletion size. These external bands were purified using the Zymoclean Gel DNA Recovery Kit (Zymo Research, D4008) and sequenced by Plasmidsaurus. Genotypes were confirmed by alignment to the expected deletion sequence and identification of two distinct indel patterns corresponding to the two alleles. Independent knockout clones were expanded for subsequent experiments. Primer sequences and expected product sizes are listed in Supplementary Table 3.

**Genotyping primer pairs.** The internal primer pairs amplify within the targeted intervals, yielding 251–802-bp products from unedited alleles. External primer pairs flank these intervals, yielding 1.8–3.9-kb products from unedited alleles and 1,225–1,600-bp products after deletion. Targeted deletions span 352–2,287 bp. Both primer pairs were used for clone screening. Reactions used an annealing temperature of 60 °C and an extension time of 20 s; primer melting temperatures ranged from 59.2 to 60.4 °C. Primer sequences and expected products are listed in Supplementary Table 3.

**Copy-number summaries.** Supplementary Table 3 reports clone-level internal-amplicon measurements relative to wild type. In the validated deletion lines, the internal-amplicon signal was at or below 2.1% of the wild-type level.

**Validated knockout lines.** Four validated biallelic deletion lines were obtained for each of E1, E4, E5, E6, and E7. At E2, two clones carried biallelic deletions, one was heterozygous, and one had an anomalous genotype. E2del_H4 was advanced to expression and PGCLC-induction phenotyping and is included in Fig. 3f and Supplementary Table 3. Phenotyping covered E1, E2, E4, E5, E6, and E7.

**Clone-level phenotype and loop-strength comparison.** Figure 3f uses E1del_C3, E2del_H4, E4del_D8, E5del_A7, E6del_C1, and E7del_C7, one clone per regulatory element. Figure 3g includes all ten measured clones in Supplementary Table 3: two each for E1, E4, E5, and E6, and one each for E2 and E7. Technical RT-qPCR wells were averaged within each RNA-sample identifier, followed by averaging the two RNA-sample means within each clone. Each clone was plotted separately as $-\log_2$ of its day-2 *T* expression fraction relative to wild type. Loop-strength changes were extracted from XChroma predictions after full-window per-diagonal normalization and before clipping or display scaling. For each element, the central $5 \times 5$ linear observed/expected mean in EpiLC was subtracted from that in d1PGCLC. Clones targeting the same element therefore share their loop-strength-change coordinate. Across the ten clones targeting six regulatory elements, Pearson $r = 0.816$.

**Matched ATAC-only comparison of developmental changes.** To compare XChroma with accessibility alone (Supplementary Fig. 53b,c), we used the same ten clones, six elements, and expression values as in Fig. 3g. The ATAC-only score was the d1PGCLC-minus-EpiLC change in mean accessibility over the enhancer-side interval of the corresponding loop-strength patch (5 kb). Accessibility values were taken directly from the normalized per-base inputs used for the XChroma predictions: $\log(1 + \text{fragment coverage})$ divided by the original genome-wide 99th-percentile constant, 4.769531 for EpiLC and 3.367188 for d1PGCLC. These scores were paired with the same clone-level $-\log_2(\text{day-2 } T/\text{WT})$ measurements. Pearson correlations were 0.816 for XChroma and 0.557 for ATAC-only.

#### PGCLC induction and germline culture

The full experimental protocol, including catalogue numbers, is described below; the main Methods provide a condensed version.

**Cell line and maintenance.** The BDF1-2-1 mESC line (XY, DBA/2 × C57BL/6 background) carrying the *Blimp1*–mVenus and *Stella*–ECFP germline reporter transgenes (BVSC)[148, 149, 115] was used to generate every *T*-enhancer knockout clone. Cells were maintained feeder-free on plates pre-coated with 0.1 % sterile gelatin (Sigma-Aldrich G1890-100G), in KnockOut DMEM (Thermo Fisher 10829-018) with 15 % fetal bovine serum (HyClone SH30396.03, lot AE28209315), 1,000 U $\text{ml}^{-1}$

leukemia inhibitory factor (Cell Guidance Systems GFM200-1000, lot 0916), 1 mM MEM non-essential amino acids (Thermo Fisher 11140-050), 2 mM GlutaMAX (Thermo Fisher 35050-061), 100 $\mu$g ml$^{-1}$ penicillin–streptomycin (Thermo Fisher 15140-122), and 0.1 mM $\beta$-mercaptoethanol (Sigma-Aldrich M-3148), further supplemented with 2i: 10 $\mu$M MEK inhibitor (Tocris 4192) and 3 $\mu$M GSK inhibitor (Sigma-Aldrich SML1046). Cells were dissociated and passaged every two to three days with TrypLE Express (Gibco 12604-021) and held at 37 °C in air with 5 % $CO_2$.

**Preconditioning.** Induction followed the mouse BVSC system[150, 115, 151, 152] with the modifications below. mESCs were preconditioned for six days in N2B27 with 0.4 $\mu$M PD0325901 (Stemgent 04-2006), 3 $\mu$M CHIR99021 (BioVision 4423), and 1,000 U ml$^{-1}$ LIF (Merck Millipore ESG1107), seeded in 12-well plates coated with 0.01 % poly-L-ornithine (Sigma-Aldrich P3655) and 100 ng ml$^{-1}$ laminin (BD Biosciences 354232).

**EpiLC induction.** $1 \times 10^5$ preconditioned mESCs were seeded per well of a 12-well plate coated with human plasma fibronectin (16.7 $\mu$g ml$^{-1}$, Merck Millipore FC010) and cultured for two days in N2B27 with 20 ng ml$^{-1}$ activin A (PeproTech 120-14), 12 ng ml$^{-1}$ basic fibroblast growth factor (Invitrogen 13256029), and 1 % (v/v) KnockOut Serum Replacement (Gibco 10828028).

**PGCLC induction.** $4 \times 10^3$ day-2 EpiLCs were seeded per well of a low-cell-binding U-bottom 96-well plate (Thermo Fisher 174925) and cultured as floating aggregates for four days in Glasgow's minimal essential medium (Thermo Fisher 11710035) with 15 % KSR, 0.1 mM non-essential amino acids (Thermo Fisher 11140-050), 1 mM sodium pyruvate (Thermo Fisher 11360-070), 0.1 mM $\beta$-mercaptoethanol (Thermo Fisher 21985023), 100 U ml$^{-1}$ penicillin, 0.1 mg ml$^{-1}$ streptomycin (Thermo Fisher 15140122), and 2 mM L-glutamine (Thermo Fisher 25030149), further supplemented with 500 ng ml$^{-1}$ BMP4 (R&D Systems 314BP01M), 1,000 U ml$^{-1}$ LIF (Merck Millipore ESG1107), 100 ng ml$^{-1}$ stem cell factor (R&D Systems 455MC), and 50 ng ml$^{-1}$ epidermal growth factor (R&D Systems 2028EG).

**Dissociation and flow cytometry.** After two days (d2 PGCLC) or four days (d4 PGCLC), aggregates were incubated in TrypLE Express (Gibco 12604-021) for 10 min and dissociated to single cells by vigorous pipetting. Flow cytometry was performed on a FACSAria IV sorter (BD Biosciences) with FACSDiva v9.0.1 and analyzed in FlowJo v11.1.0. The germline induction readout of Fig. 3f is the *Blimp1*–mVenus-positive fraction at day 4.

**RT-qPCR.** Total RNA was isolated from approximately $5 \times 10^4$ to $1 \times 10^5$ cells with the RNeasy Micro Kit (QIAGEN 74004) and eluted in 30 $\mu$l of RNase-free water according to the manufacturer's instructions. Reverse transcription and quantitative PCR were performed in a single reaction using the Luna Universal One-Step RT-qPCR Kit (New England Biolabs E3005), following the manufacturer's protocol.

#### Phenotype summary statistics

Technical RT-qPCR wells were averaged within RNA samples before calculating clone means and sample standard deviations (denominator $n - 1$). Each clone and stage had two RNA samples, except wild-type and E7del_C7 mESCs, which had three. The two day-4 induction measurements are listed individually and averaged. Figure 3f normalizes mean induction to the wild-type mean (23.3%).

#### CTCF-depletion analyses

Measured and predicted maps and accessibility tracks were prepared over GRCh38 chr2:182–183 Mb for Fig. 5a. Supplementary Figure 54a shows the right-hand 500-kb interval, chr2:182.5–183 Mb. Raw contact matrices from untreated and 6-h HCT116 cells[135] were depth-matched within the full 1-Mb window by binomial downsampling of the deeper 6-h matrix, with a retention probability equal to the ratio of untreated to 6-h counts and random seed 0. Each matrix was then balanced using its own stored bin weights. The expectation was the mean of finite positive untreated contacts at each genomic separation and was shared between conditions. Missing expectation values were carried forward from the preceding available separation. Only finite positive contacts were retained; contacts and expectations were floored at $10^{-9}$ before taking the natural-log ratio. Predictions retained the model's natural-log observed/expected output. The band $|i - j| \leq 2$ was masked for display. In Fig. 5a and Supplementary Figure 54a, native per-base ATAC-seq fragment coverage was plotted directly on a linear scale shared between conditions. The 500-kb supplementary crop retains the vertical range of the full 1-Mb tracks.

**Corresponding CTCF ChIP-seq profiles.** For Fig. 5a and Supplementary Fig. 54a, CTCF ChIP-seq profiles were obtained from the untreated and 6-h auxin-treated HCT116 CTCF-degron experiments ENCSR059BCO and ENCSR160GVO (ENCFF082DZZ and ENCFF404ZKM, respectively)[135]. Native GRCh38 bigWig values for chr2:182–183 Mb were extracted without transformation and displayed as 50-bp maxima on a shared 0–40 fold-enrichment-over-control scale. Supplementary Fig. 54a shows the chr2:182.5–183 Mb crop with the same scale. These data use the same CTCF/OsTIR1 engineering and treatment conditions as the Hi-C data, from distinct biosamples.

**EPCOT predictions at the same interval.** For Supplementary Figure 55a, EPCOT used GRCh38 sequence and condition-specific ATAC-seq inputs. The Micro-C and intact Hi-C outputs came from the human-trained model; the RCMC output came from the mouse model applied across species[131]. Two adjacent 500-kb output windows were generated at 1-kb resolution. Outputs were symmetrized and placed in the corresponding diagonal blocks, leaving contacts between blocks undefined. Display retained the native $\log_2(\text{observed/expected})$ values, with $|i-j| \leq 2$ masked. For each head, color limits were the pooled 1st and 99th percentiles across both conditions over the full 1-Mb interval. Supplementary Figure 55a shows the right-hand 500-kb block, chr2:182.5–183 Mb, with these limits retained. Measured contacts and XChroma in Fig. 5a and Supplementary Figure 54a use natural-log observed/expected values. Each source retains its native logarithm convention and a color range shared between conditions.

**Genome-wide contact preparation.** Genome-wide evaluation used untreated and 6-h contact counts from ENCFF040CMB and ENCFF541GZF, respectively, with the corresponding accessibility inputs. XChroma predictions used the same model parameters in both conditions. Each measured window was ICE-balanced[129] for 20 iterations after filtering low-coverage bins at five median absolute deviations on log coverage. Windows with fewer than 50 covered bins were excluded. The balanced maps were divided by their mean finite positive contact at each genomic separation, transformed to natural-log observed/expected, and clipped to $[-2, 2]$. Zero contacts remained excluded in this scoring representation. Predictions were clipped to the same range. Analyses used the intersection of finite entries across both measured and predicted states, excluding $|i-j| \leq 2$; at least 500 common entries were required.

**Common-window comparison with EPCOT.** The analysis used EPCOT's native 500-kb, 1-kb-resolution output tiles and its default human intact Hi-C head, channel 0. EPCOT received the untreated and 6-h degron ATAC inputs for the respective conditions. XChroma supplied a continuous 500-bin subwindow from its 1-Mb prediction; tiles crossing a prediction-window boundary were excluded. Measured 500-kb counts were balanced and distance-normalized anew using the procedure above. EPCOT's native $\log_2(\text{observed/expected})$ output was multiplied by $\ln 2$ before clipping. The common support included both conditions from measurements and both models. Of 5,714 candidate tiles, 5,359 were retained; 304 failed the coverage criterion, seven did not fit within one XChroma window, and 44 had fewer than 500 common entries.

**Insulation profiles at loop anchors annotated by CTCF binding.** Figure 5b uses the existing CTCF–CTCF loop annotations, defined below, independently of the insulation response. The full CTCF–CTCF annotation class contained 49,004 loops, yielding 51,226 unique anchor midpoints. Midpoints were assigned to their containing 1-kb bins and deduplicated again, yielding 45,529 candidate bins. We extracted 10-kb diamond profiles at offsets from $-25$ to $+25$ kb on the native 1-kb grid. The same 39,342 anchors in 4,595 tiles had complete finite profiles for measured Hi-C, XChroma, and EPCOT in both conditions. We excluded 1,168 candidates on chromosomes without exported tracks and 160 in unexported or excluded tiles. A further 4,398 profiles crossed tile edges and 461 lacked complete common support. For the complete-profile anchors selected by the coverage and geometry criteria above, native profiles were averaged across anchors within each tile, then equally across tiles. The six curves use identical anchors and a shared vertical scale.

**Insulation responses.** On the common contact support, we evaluated cooltools diamond windows[118] of 5, 10, 15, 25, 50, and 100 kb. For cooltools, maps were exponentiated to linear observed/expected, retaining the common $|i-j| \leq 2$ mask and setting `ignore_diags=2`. Each profile was divided by its own window-wide median and transformed by $\log_2$. For each source, the change was $\Delta I = I_{6\mathrm{h}} - I_{\mathrm{un}}$. Predicted and measured changes were compared by Spearman correlation at shared finite positions, requiring at least ten positions and non-constant profiles. Positive $\Delta I$ indicates increased normalized cross-boundary contact, corresponding to relatively weaker insulation; correlation quantifies agreement in the spatial pattern of this change. The change analysis retains the same 5,348 tiles with finite change correlations for both models. Eleven EPCOT change correlations were undefined and were retained as missing in the source tables. Supplementary Fig. 59a reports full distributions for all six diamond windows on this same common-finite cohort.

**Insulation agreement within each condition.** Figure 5c compares predicted and measured profiles within untreated cells and, separately, within 6-h cells. Spearman correlations were calculated across jointly finite positions within each 500-kb tile, requiring at least ten positions and non-constant profiles. We used the same 5,348 tiles and the 10-, 25-, and 50-kb diamond profiles defined above. Both models used the same eligible positions within each condition. The plotted values are medians of per-tile correlations, measuring agreement with the corresponding measured insulation profile in each condition.

**Loop annotations.** Loops were annotated using independent HCT116 CTCF ChIP-seq peaks (ENCFF498FLW; ENCSR954MUZ) and candidate cis-regulatory elements (ENCFF186JEA)[143]. The ChIP-seq source cells carried a SUPT16H degron; these peaks served as fixed annotations of CTCF binding at loop anchors. Overlaps were evaluated within $\pm 5$ kb of each anchor, including intervals that touched at their endpoints. Promoter annotations comprised promoter-like signatures (PLS) and DNase–H3K4me3 elements; enhancer annotations comprised proximal and distal enhancer-like signatures. E–P loops had a promoter annotation at one anchor and an enhancer annotation at the other, in either orientation. Loops satisfying both this rule and CTCF overlap at both anchors formed a separate class. The CTCF–CTCF and E–P classes exclude loops carrying both annotations. The E–P class can include loops with CTCF at one anchor. The 60,545 geometrically eligible APA loops partitioned into 27,368 CTCF–CTCF, 12,458 single-CTCF-anchor, 5,529 overlapping CTCF–CTCF/E–P, 10,766 E–P, and 4,424 other loops. For this 60,545-loop set, measured maps were normalized by the positive finite mean at each genomic separation within the corresponding 1-Mb parent and transformed to natural-log observed/expected; predictions retained their stored $\ln(\mathrm{O/E})$ values. Aggregate pixels averaged finite contributions separately for each source and condition. Central enrichment was the exponential of the central $3 \times 3$ aggregate mean.

**Class-specific aggregate displays.** We enumerated all 101,225 annotated ENCODE loop calls and retained 39,927 loops with a 22–440-kb span, a complete $41 \times 41$-bin patch within an existing native 500-kb EPCOT tile and the corresponding XChroma 1-Mb parents in both conditions, and at least one central pixel finite across measured Hi-C, XChroma, and EPCOT's human intact Hi-C head in both conditions. The five mutually exclusive classes contain 16,203 CTCF–CTCF loops excluding enhancer–promoter overlap, 8,230 loops with one CTCF anchor excluding overlap, 3,973 loops with both annotations, 8,149 enhancer–promoter loops excluding CTCF at both anchors, and 3,372 other loops. For measured Hi-C, each condition's observed/expected normalization uses the positive finite mean at each genomic separation in its full 1-Mb parent before patch extraction. EPCOT $\log_2(\mathrm{O/E})$ outputs are converted to natural logarithms. All six source–condition combinations use identical loop membership and, at every patch pixel, identical finite support. Native patch values from the coverage- and geometry-defined cohort were averaged directly. Conditions share a color scale within each class and source, set from pooled 1st–99th percentiles. Printed values are central $3 \times 3$ mean $\ln(\mathrm{O/E})$. Supplementary Figure 56 retains the original separate 60,545-loop measured/XChroma and 1,400-loop three-head EPCOT cohorts. Supplementary Figures 57 and 58 report the full-universe class analysis with the intact Hi-C head as a separate cohort.

**CTCF motif orientation.** Figure 5d subdivides the 16,203 CTCF–CTCF loops in the common-support cohort above, excluding loops with overlapping enhancer–promoter annotations. Wild-type HCT116 CTCF ChIP-seq peaks (ENCFF803RIY; ENCSR240PRQ) overlapping $\pm 2.5$ kb around each anchor were scanned on both strands against JASPAR motif MA0139.1[153] using GRCh38 sequence. The strand of the highest-scoring motif across these peaks defined the anchor orientation. Scores were $\log_2$ odds against a uniform nucleotide background, and both anchors required a score of at least

8. With anchors ordered by genomic coordinate, $+/-$ pairs were convergent, $-/+$ pairs divergent, and same-strand pairs tandem. This gave 8,409 convergent, 4,750 tandem, and 178 divergent loops; 2,866 unassigned loops were retained in the source annotation but excluded from the three displayed orientation groups. Each $41 \times 41$ aggregate retained the common finite-pixel support of measured Hi-C, XChroma, and EPCOT's intact Hi-C head in both conditions. Figure 5d displays measurements and XChroma; Supplementary Fig. 60a adds the matched EPCOT intact Hi-C predictions. Color limits use pooled 2nd–98th percentiles shared across the three orientations and both conditions within each source. The displayed enrichment is the exponential of the central $3 \times 3$ mean $\ln(\mathrm{O/E})$.

**Accessibility-only loop-response baselines.** Supplementary Figure 60b used 52,545 deduplicated ENCODE loops (ENCFF302ANN) spanning 50 kb–2 Mb, with both anchors inside one 1-Mb prediction window, excluding chromosome X and requiring an untreated central $3 \times 3$ raw-count threshold of 10. Let $A_{1,c}$ and $A_{2,c}$ denote mean linear ATAC-seq coverage within $\pm 2$ kb of each anchor in condition $c$. The sum baseline is $\log_2[(A_{1,\mathrm{6h}} + A_{2,\mathrm{6h}} + \epsilon)/(A_{1,\mathrm{un}} + A_{2,\mathrm{un}} + \epsilon)]$. The product baseline is $\log_2[(A_{1,\mathrm{6h}} + \epsilon)(A_{2,\mathrm{6h}} + \epsilon)/((A_{1,\mathrm{un}} + \epsilon)(A_{2,\mathrm{un}} + \epsilon))]$, with $\epsilon = 10^{-3}$. Within each motif-orientation group, Spearman correlations used all paired rows. Contact-change operators are defined in Main Methods.

**Matched loop-class response analysis.** Loop coordinates were joined exactly by chromosome and the two anchor coordinates across the measured/XChroma response set, the EPCOT response set, and the existing loop annotations. All 1,400 EPCOT loop coordinates matched the other two sources. Requiring finite changes for all five sources retained 1,128 loops. Each coordinate pair occurred once per input, and loop classes were fixed before finite-value filtering.

For measured loop strengths $G_{\mathrm{un}}$ and $G_{\mathrm{6h}}$, both conditions were required to be positive and the change was $\log_2(G_{\mathrm{6h}}/G_{\mathrm{un}})$. These strengths are mean linear observed/expected contacts in the anchor-centered $3 \times 3$ patches. XChroma changes were $(P_{\mathrm{6h}} - P_{\mathrm{un}})/\ln 2$, where $P$ is the mean predicted natural-log observed/expected contact in the corresponding patch. EPCOT changes used the stored per-loop natural-log differences divided by $\ln 2$. Zero changes remained valid. Within each class, medians, first and third quartiles, and model-versus-measurement Spearman correlations used the same loop subset. Quartiles used linear interpolation. The shared coordinate set is restricted by the EPCOT evaluation coverage, whose supplied loops span at most 440 kb.

#### Sequence-based accessibility prediction

**Experimental supervision.** A separate convolutional sequence-to-accessibility model was used for each of GM12878, HCT116, HepG2, and K562. Targets were experimental ATAC insertion-site signals from the released AlphaGenome GRCh38 Fold 0 records[132]. The underlying ENCODE experiments were ENCSR095QNB and ENCSR637XSC for GM12878, ENCSR872WGW for HCT116, ENCSR042AWH and ENCSR291GJU for HepG2, and ENCSR483RKN and ENCSR868FGK for K562. Each input comprised 1,048,576 bp of one-hot DNA, with unknown bases encoded as zero vectors. The target was the corresponding single-base insertion-site signal. Its nonzero-base mean, $\mu$, was 0.37652507, 1.5315732, 0.34572423, and 0.3458327 for these four cell lines, respectively.

**Architecture.** Two width-9 convolutions produced 64 features per base. Six encoder stages, each containing two width-9 convolutions, used 96, 512, 512, 512, 512, and 512 channels. Max-pooling factors of 5, 5, 5, 1, 1, and 1 reduced the sequence to 125-bp resolution. Group normalization[120] and GELU activation[121] preceded the convolutions. The 512-channel trunk contained 13 residual blocks, each comprising a width-3 dilated convolution followed by a width-1 convolution, with dilations $1, 2, 4, \ldots, 4096$. Three decoder stages used fivefold repeat upsampling and 128, 64, and 32 channels, combining projected encoder features by addition with residual convolutional refinement. A pointwise head followed by softplus, multiplied by a learned positive scale, produced the single-base output. Internally, 49 zeros were appended on the right to make the sequence length divisible by 125; the output was cropped back to its original length.

**Target transformation and objective.** We used the track normalization, soft-clipping transformation, and total-intensity and positional objective of AlphaGenome[132], with auxiliary supervision derived from the pooled single-base output. For linear signal $y$, the transformed target was $g(y/\mu)$, where

$$g(u) = \begin{cases} u, & u \leq 10, \\ 2\sqrt{10u} - 10, & u > 10. \end{cases}$$

The inverse transformation for a model output $z$ was

$$g^{-1}(z) = \begin{cases} z, & z \leq 10, \\ (z+10)^2/40, & z > 10, \end{cases} \qquad p = \mu g^{-1}(z).$$

The auxiliary 128-bp output was formed by summing the inverse-transformed single-base predictions within non-overlapping 128-bp bins and applying the same target transformation with mean $128\mu$. Measured targets were pooled and transformed identically.

At each resolution, the supervised interval was divided into eight equal segments. Let $p_i$ and $t_i$ denote transformed predictions and targets within a segment of $m$ positions, with $P = \sum_i p_i$, $T = \sum_i t_i$, and $\epsilon = 10^{-7}$. The segment loss was

$$\mathcal{L}_{\text{seg}} = \frac{P - T\ln(P+\epsilon) - T + T\ln(T+\epsilon)}{m} - \frac{5}{m}\sum_{i=1}^{m} t_i \ln\left(\frac{p_i}{P+\epsilon} + \epsilon\right).$$

The first term measures agreement in total signal and the second in its positional distribution. Losses were averaged across segments and examples, then summed with equal weight across the 1-bp and 128-bp resolutions. The accessibility objective used the experimental ATAC targets.

**Conversion to the XChroma input.** Inference used the full 1,048,576-bp DNA context and retained its central 1,000,000 positions, discarding 24,288 bp from each side. The inverse-transformed insertion-site prediction $p(x)$ was converted to the intensity range of the experimental fragment-coverage input with a fixed cell- and accessibility-model-specific scalar. Sixteen 1-Mb training intervals, one on each of chromosomes 1–16, were selected with seed 20261008 and shared across the four cell lines. For linear experimental fragment coverage $c_w(x)$ and predicted insertion signal $p_w(x)$ in interval $w$, the scalar was

$$S = \frac{\sum_{w=1}^{16} \overline{c_w}}{\sum_{w=1}^{16} \overline{p_w}}, \qquad a(x) = \frac{\ln[1 + Sp(x)]}{q_{99}}.$$

Here bars denote interval means and $q_{99}$ is the fixed genome-wide 99th-percentile normalization constant of the experimental $\ln(1 + \text{fragment coverage})$ track. The same $S$ was applied to every prediction interval for a given accessibility model. XChroma received the central DNA sequence together with $a(x)$, and its parameters remained frozen. Model-specific scaling constants and checkpoint identities accompany the numerical exports.

#### Accessibility and DNA-only contact benchmarks

**Model snapshots and averaging.** The human accessibility comparison, *MYC* display and genome-wide contact comparison, and the mESC and HAP1 editing applications used cell-specific accessibility models at steps 41,000–50,000, spaced by 1,000 steps. Each output was inverse-transformed to native counts, and the ten per-base predictions were averaged with weight 0.1 before input conversion. The contact predictor used the main XChroma ensemble, with frozen parameters. The *MYC* display and four-cell genome-wide accessibility inference used BF16 forward passes, FP32 inverse transformation, and FP64 accumulation; contact inference used FP32 with FP64 accumulation. Editing applications used FP32 forward passes.

The mESC accessibility model used V6.5 bulk ATAC-seq (4DNESQIDKLL7), with two replicates combined at 100 million reads and converted to insertion counts. Training used mm10 sequences, a nonzero-base track mean of 1.6330664373887727, batch size 8, AdamW[154] learning rate $2 \times 10^{-4}$ declining to $2 \times 10^{-5}$, 250 warm-up steps, weight decay 0.01, and gradient clipping at 1. Reverse complements were sampled with probability 0.5, and sequence shifts spanned $\pm 1$ kb. The synEP editing sequences used their native mm39 references. At this locus, the mean WT experimental fragment signal divided by the mean WT predicted insertion signal gave a scale of 552.1600623033937. This scale was held fixed across all twelve edited clones, followed by $\log(1+x)/5.5273$. HAP1 used two untagged WT DMSO ATAC-seq libraries (GSE148175). Per-library deduplication and proper-pair filtering (MAPQ $\geq 30$) preceded ChromBPNet conversion of hg38 alignments to 1-bp insertion counts. Counts were summed and normalized jointly to 100 million insertions. WT-derived scaling was fixed per locus across edits, with normalization constant 3.783203.

***MYC* contact-map display.** Figure 2a pairs measured Hi-C in the upper-right triangle with DNA-only XChroma prediction in the lower-left triangle. Contacts are shown as $\ln(\mathrm{O/E})$, with independent 1st–99th percentile color limits for each cell and source, calculated from finite map values.

**ATAC comparison with ChromBPNet.** We used 24 non-overlapping regions per human cell line: eight on each of chromosomes 1, 3, and 6, selected with seed 20261009 from the common Fold 0 test partition. Complete 1,048,576-bp sequence contexts contained only A/C/G/T bases; scored target intervals did not overlap the accessibility model's training or validation input windows or the ENCODE blacklist. The central 196,608-bp target was trimmed by 304 bp on each side, giving 196,000 bp per region and 4,704,000 scored bases per cell. Experimental targets were the released AlphaGenome insertion-site tracks[132].

ChromBPNet[155] used released Fold 0 weights and its native 2,114-bp sequence context for each central 1,000-bp output. The full prediction combined the profile and count contributions of the regulatory and bias components. The count-head inverse was $\exp(z) - 1$, with returned values retained. Our models used their full native sequence context and the inverse signal transformation above. Single-base predictions and experimental targets were summed into consecutive 1-kb bins for the corresponding resolution. Figure 2b reports Pearson correlation pooled over the 24 regions for each cell. The 1-bp comparison used FP32 inference for both models; our accessibility predictions were generated on CUDA with TF32 disabled. The 1-kb comparison used BF16 accessibility inference for our model and FP32 for ChromBPNet. Region-level scores and 2,000-resample region-bootstrap intervals are retained with the source data.

**Genome-wide contact comparison.** Both inputs were benchmarked against measured ENCODE Hi-C[135] in fixed, non-overlapping 1-Mb windows on GRCh38 autosomes at 1-kb resolution. Measured-map coverage and variability filters retained 10,982 cell–window combinations; each metric used jointly finite scores. Whole-map and missing-preserving DoG comparisons followed the xbench processing above. Metrics comprised Pearson and Spearman correlations, SCC, SSIM, distance enrichment, eigenvector, contact directionality, whole-map MSE, and cooltools insulation at 5, 10, 15, 25, 50, 100, 150, 200, and 250 kb. Five-bin insulation therefore corresponds to 5 kb. Figure 2c averages the four cell-specific ratios of DNA-only to experimental-ATAC mean scores equally, with the reciprocal used for MSE. Supplementary Figures 39 and 40 show paired-score violins and mean insulation curves separately for whole maps and fine structure. Source tables retain per-cell absolute scores and paired-window counts.

#### DNA-only sequence-edit applications

Separate mESC and HAP1 accessibility predictors were trained against experimental ATAC (4DNESQIDKLL7[156] and GSE148175[157], respectively) and supplied the frozen contact model with predicted accessibility for WT and edited sequences. The same accessibility ensemble, contact ensemble, and WT-derived input scale were used within each edit series. The synEP application used twelve clone-specific mm39 sequences and the uninserted reference[144]. HAP1 comprised 13 edits with three locus-matched WT references[158]. For the insG and invB/Fwd+insB/Rev predictions, one adenine was inserted into the input sequence at the specified motif positions. For HAP1, indel-containing prediction axes were mapped to reference coordinates by the saved piecewise maps and linear interpolation before averaging $5 \times 5$ native pixels onto the 5-kb capture Hi-C grid.

**Synthetic enhancer–promoter sequence edits.** The synEP system combines a 1.9-kb synthetic enhancer and a 0.9-kb *Hsp68* promoter at a chromosome-2 integration site in mESCs[144]. The five distance-series clones lacked engineered flanking CTCF sites and placed the elements approximately 339, 253, 170, or 87 kb apart; the 87-kb configuration had two independently measured clones. Three additional clones retained engineered CTCF at the enhancer side, promoter side, or both sides. Two controls had the enhancer and promoter excised. E11G8 retained engineered flanking CTCF sites; the labels-only construct, Dre+Vika-S+V-A6B8-E11, retained the parS and ANCH3 imaging-label sequences and contained no engineered flanking CTCF sites. Figure 2d shows the 87-kb clone 15C-A2, without engineered flanking CTCF sites, in the lower row, and G7B8G2 (G2), with a 339-kb enhancer–promoter separation and convergent engineered CTCF sites flanking the two elements, in the upper row. Figure 2e shows loop patches for the four separation configurations: 15C-A2 (87 kb), 15B-18G9 (170 kb), 15A-A6G9 (253 kb), and S+V-A6B8 (339 kb), all without engineered flanking CTCF sites. Two further clones, G3 and H8, contained a 1,186-bp CTCF cassette inserted between the enhancer and promoter in G2 and S+V-A6B8, respectively. Supplementary Figures 41–43 show all twelve clones. The two 87-kb clones had identical input DNA within the prediction context and therefore identical model predictions, paired with their separately measured RCMC maps.

**Prediction contexts and comparator outputs.** The accessibility predictor received 1,048,576 bp from chr2:178,195,712–179,244,288 in each edited genome. XChroma received the central 1,000,000-bp DNA sequence and predicted accessibility, producing a 1-kb-resolution contact map spanning chr2:178,220,000–179,220,000. AlphaGenome used its mouse all-fold model, EFO:0004038, and contact track 4DNFIC21MG3U, retaining the native $512 \times 512$ output at 2,048-bp resolution[132]. AlphaGenome 2[159] used SDK version 2.0.0 (`alphagenome.models.v2.dna_client`), `ALL_FOLDS`, and the mouse ES-E14 condition (EFO:0007075). We retained its `imputed_exploratory` intact-Hi-C contact output as the native $512 \times 512$ positive linear-O/E array at 2,048-bp resolution. The exact edited DNA sequences and 1,048,576-bp intervals matched the AlphaGenome inputs. AkitaV2 used the official mouse TensorFlow models, averaging the eight released folds after forward/reverse-complement averaging within each fold, with zero shift[160]. Its 1,310,720-bp input spanned chr2:178,064,640–179,375,360; the central 1,048,576 bp matched the accessibility-predictor and AlphaGenome sequence contexts exactly. Its $512 \times 512$ output at 2,048 bp covered the same interval as AlphaGenome. We displayed the mESC Micro-C target, Hsieh2019_mESC_uC. The two unpredicted AkitaV2 diagonals remained missing. Coordinates were native to each supplied edited genome.

**AkitaV2 retraining on deep mESC Micro-C.** We trained the official AkitaV2 architecture[160] from scratch with a single mESC output head on the same Micro-C resource used for XChroma[116]. The source contained 53,486,799,565 unique ligations (54B) in 250-bp bins. Integer counts were assigned to a 2,048-bp grid by source-bin midpoint, and autosomal ICE balancing[129] was recomputed. Targets followed the Akita pipeline[133, 160]: adaptive coarse-graining, distance normalization, natural-log transformation, clipping to $[-2, 2]$, missing-value interpolation and Gaussian smoothing. Training used autosomes other than chromosomes 9 and 10, reserved for validation and testing, respectively; the synthetic edited sequences and their RCMC measurements were used for evaluation. We retained the official convolutional trunk, reverse-complement and sequence-shift augmentation, batch size 2, SGD with momentum 0.98, and the 124-epoch learning-rate schedule. Predictions were averaged equally across epochs 115, 120 and 124, selected from the stabilized validation phase. Each checkpoint used forward/reverse-complement averaging with zero shift. The input and output intervals matched the released AkitaV2 comparison; native 2,048-bp predictions were averaged in $\ln(\mathrm{O/E})$ space, retaining the two unpredicted diagonals as missing. All thirteen named outputs used the same checkpoint ensemble and inference settings.

**Measured contacts and synEP map display.** Figure 2d,e uses clone-matched neighbor-balanced 800-bp RCMC[144, 117]. Each full 1-Mb parent is converted to linear O/E by dividing positive finite values by their mean at each genomic separation before cropping; zero and missing values remain masked. Full maps pair upper-triangle RCMC with lower-triangle predictions over the same native mm39-derived interval. The $60 \times 60$-kb patches span $\pm 30$ kb around the promoter transcription start site (horizontal) and enhancer center (vertical). All grids are native, without resampling. Measured RCMC and all five prediction arms are displayed as linear O/E. AlphaGenome 2 retains its native linear-O/E output; the other four models are exponentiated from their native $\ln(\mathrm{O/E})$ values. The fixed per-method enhancer–promoter limits are 0.267–3.240 for RCMC, 0.770–1.294 for DNA-only XChroma, 0.699–1.561 for AlphaGenome, 0.219–0.976 for AlphaGenome 2, 0.742–1.161 for released AkitaV2, and 0.605–1.385 for AkitaV2 (54B). These ranges are shared across the enhancer–promoter constructs, loop patches, and their labels-only controls. For each prediction arm, the separate CTCF range retains the enhancer–promoter lower limit and takes the larger of its upper limit and the 99.9th percentile of finite G2 values for which both native bin centers lie within the displayed 397-kb chr2:178,690,000–179,087,000 interval and their absolute separation is at least 4,000 bp. The percentile uses symmetric support; measured RCMC retains its unchanged fixed CTCF range. The resulting CTCF limits are 0.267–3.240, 0.770–5.337, 0.699–5.158, 0.219–1.022, 0.742–3.983, and 0.605–3.998 in the same method order. These ranges are fixed across the CTCF views and their controls in Main Fig. 2d. Reported endpoints are rounded; full-precision limits accompany the figure data. Native bins and missing-value masks are retained. Arrows mark enhancer–promoter anchors or engineered CTCF-cassette midpoints in both halves. Main diagrams locate enhancer, promoter, and CTCF sites.

Supplementary Figures 41–43 use neighbor-balanced 800-bp RCMC. The full-parent linear-O/E conversion and native-grid display match Main Fig. 2d,e; zeros and missing values remain masked. Predictions use the linear-O/E representations defined above. Maps pair edited constructs (upper) with labels-only controls (lower). The enhancer–promoter distance series uses the fixed enhancer–promoter limits. The CTCF configuration series uses two shared prediction ranges per model: one for V-C2b, S-G5H7 and the complete labels-only control (columns 1, 2 and 5), and one for G2 and E11G8 (columns 3 and 4). For the central-insertion comparisons, each model uses a separate range for G2/G3 and S+V-A6B8/H8. Within each configuration group or parent–insertion pair, finite native linear-O/E values from its constructs and one labels-only control are pooled, retaining positions with both bin centers inside their displayed intervals and absolute genomic separation of at least 4 kb. The pooled 1st and 99.9th percentiles define one range shared by the constructs and their control triangles. The color bars identify each group; measured RCMC retains its fixed range; complete controls are also shown. Each triangle uses its own native mm39-derived interval and grid: edited crops cover the enhancer–promoter span and flanks, and control crops cover both imaging labels and flanks. Arrows identify edited-construct anchors; diagrams also locate parS and ANCH3. For all displays, anchors were defined from clone sequences, with promoter positions matched to *Hsp68*. Enlarged diagram symbols use leader lines to their native coordinates. Source arrays, native coordinates, crops, and color limits accompany the figure data.

**Promoter-insertion responses at the *Sox2* locus.** We evaluated the uninserted reference and *Ef1a*, *Rpl13a*, and neutral insertions in both orientations from the published promoter-competition study[161]. Each insertion replaced 26 bp at GRCm39 chr3:34,781,381. The same mESC accessibility ensemble and frozen XChroma ensemble were applied to all seven sequences. The ratio of mean WT experimental fragment signal to mean WT predicted insertion signal defined a fixed scale $S$; all alleles used $\ln[1 + Sp(x)]/5.5273$ as the accessibility input.

Measured maps retain 5-kb balanced RCMC values; predicted maps retain their native 1-kb grid. Both are displayed as $\log_2$ observed signal. Predictions restore the distance-dependent expectation after distance normalization within each map; the log-expected curve was interpolated to 400 log-distance points, smoothed by a nine-point running mean with edge padding, and interpolated back. The pooled 1st–99th percentiles across all seven maps define a fixed color scale separately for each source. Zero and missing observed values remain white.

Insulation was calculated from native 1-kb maps over the full 1-Mb parent interval, chr3:34,281,000–35,281,000, using a 25-bin cooltools diamond[118] with `ignore_diags=2`. Measured observed/expected normalization retained finite zeros. Each profile was normalized by its full-parent median and transformed by $\log_2$. Displayed changes subtract the common 129-allele reference from the forward *Ef1a* sample for measurements and WT at the same native bin index for predictions. Native profiles appear below their corresponding maps. For quantitative comparisons, absolute profiles were mapped to standard GRCm39 coordinates, excluding inserted intervals without a reference counterpart, and averaged into fixed 5-kb bins. Each bin required at least three native samples from each of the measured, edited-prediction, and WT-prediction profiles. Edited and WT predictions were compared with the same edited RCMC profile by Spearman correlation at the same 10 positions within $\pm 25$ kb of the insertion (Supplementary Fig. 44h).

**HAP1 mutation-response metrics.** Loop strength was mean $\ln(\mathrm{O/E})$ over the anchor-centered $3 \times 3$ patch at 5-kb resolution. The same pixels had to be finite in measured and predicted WT and edited maps; a patch required at least six common finite pixels. Edited-minus-WT strengths were compared by Pearson correlation across 18 edit–loop pairs from six chromosome-8 edits (Fig. 2g) and 29 valid pairs across 12 edits at all three loci (Supplementary Fig. 45n). For insulation, $\ln(\mathrm{O/E})$ values finite in all four maps were exponentiated and scored with a 50-kb cooltools diamond[118], using `ignore_diags=3`. Profile positions required at least 66% common finite support and positive finite scores in all four maps; nine bins at each window edge were excluded. The response was the mean $\log_2(\mathrm{edited/WT})$ over valid bin centers within $\pm 7.5$ kb of any edit-operation center. Pearson correlation compared measured and predicted responses across all 13 edits (Fig. 2h; Supplementary Fig. 45o). Positive changes indicate more contacts crossing the site and weaker insulation. All metrics used numerical maps before display smoothing or color scaling.

**Complete HAP1 difference-map display.** For the 13 edits at three loci (Supplementary Fig. 45), chromosome-1 capture libraries and clones of the same edit class were pooled before balancing. Measured 5-kb $\ln(\mathrm{O/E})$ maps were clipped to $[-2, 2]$ during preprocessing; entries with $|i - j| < 2$ were masked for display. Gaussian smoothing (standard deviation, 2 bins) divided the convolution of finite measured values by that of their masks and restored the original missing mask. Smoothed WT maps were subtracted from smoothed edited maps. Predictions used the same diagonal mask without smoothing. Symmetric color limits were the 99th percentile of absolute differences, pooled by source across all 13 edits in Supplementary Fig. 45 or set per map in Fig. 2f. Blue denotes decreased contacts, red increased contacts, and gray missing values.

**Regulatory-element replacements in THP-1.** The CTCF1, CTCF2, c2 (CTCF3), CTCF4, and s1 alleles at the *PPIF* locus replaced 109, 123, 188, 69, and 122 bp, respectively, with 71-bp cassettes[162]. A separate THP-1 accessibility model was trained across the main chromosomes using pooled WT ATAC-seq from four clones (GSE347278). Predicted insertion counts were averaged across ten checkpoints at steps 49,100–50,000, at 100-step intervals. A single scaling factor, calculated from WT experimental fragment coverage and WT predicted accessibility, was held fixed for all edited alleles; accessibility input was $\ln[1 + Sp(x)]/4.8046875$. The locked XChroma ensemble received this input together with the corresponding WT or edited DNA sequence.

Measured RCMC maps (GSE347552) used native 1-kb balanced values over hg19 chr10:80,930,000–81,220,000. Positive finite values were divided by their mean at the same genomic separation and transformed by the natural logarithm. Full 1-Mb predictions spanned hg38 chr10:78,847,000–79,847,000 and were distance-normalized over the corresponding 291-bin display context. Supplementary Fig. 46 shows this 290-kb measured interval and the corresponding native hg38-derived prediction intervals. Missing and zero measured values remain white. WT and all edited maps share fixed color limits within each source. Edited predictions retain each cassette and the corresponding downstream coordinate shift; feature annotations follow the native molecule. Arrows mark the *PPIF*–e1 and *PPIF*–s1 loops.

**Developmental enhancer deletions.** Separate sequence-to-accessibility models supplied predictions for d2PGCLCs at *T*, and for MDPs, CDPs, pre-cDC1 cells, and cDC1 cells at *Irf8*. Accessibility predictions were averaged across checkpoints at 41,000–50,000 steps, at 1,000-step intervals, before conversion to the frozen XChroma input. The dendritic-cell accessibility predictors were trained on each stage's available ATAC-seq (GSE132240[163] and GSE210151[164]). Each deletion physically joined its flanking DNA; downstream reference sequence extended the edited input to its original length. A WT-derived depth scalar was held fixed across WT and edited sequences within each cell and locus. Deletion coordinates and scoring definitions accompany the figure data.

For *T*, the seven guide-defined deletions removed 358, 2,287, 1,254, 707, 1,643, 1,660, and 1,749 bp for E1–E7, respectively. WT and edited observed-contact predictions in d2PGCLCs were compared over mm39 chr17:8.583–8.663 Mb after alignment to complete homologous 1-kb bins. A common mask excluded the E1–E7 intervals and contact pairs within three bins of the diagonal, retaining 3,716 pixels for each deletion. For deletion $e$, the predicted net contact loss was

$$L_e = 100 \left( 1 - \frac{\sum_{(i,j)\in\Omega} K_e(i,j)}{\sum_{(i,j)\in\Omega} W(i,j)} \right),$$

where $K_e$ and $W$ are aligned edited and WT observed contacts, and $\Omega$ is the common mask. Negative values indicate net contact gains. Observed contacts retain the genomic-distance changes produced by sequence deletion. This exploratory contact summary was fixed for the clone-level display. Measured expression loss was 100 minus the clone's d2PGCLC expression percentage of WT. Technical wells were averaged within each RNA sample and the two RNA samples were then averaged within each clone. For Fig. 3h, we selected the seven clones with mean day-2 *T* expression below WT (expression loss $> 0$) from the ten assayed clones. These seven clones target four elements (E1, E4, E6, and E7); clones targeting the same element share their predicted contact response. Pearson correlation ($r = 0.859$) and a linear fit summarize the association in this selected subset. The full ten-clone measurements and the selection flag for each clone are retained in the figure source data.

**Matched ATAC-only comparison of deletion responses.** For Supplementary Fig. 53d,e, we compared XChroma and ATAC-only scores using the same seven clones, expression values, and retained genomic interval as Fig. 3h. The ATAC-only score was $100 \times (1 - A_{\text{edited}}/A_{\text{WT}})$, where $A$ is the sum of the accessibility input over the 64 complete 1-kb bins within mm39 chr17:8,583,000–8,663,000 that did not intersect any E1–E7 deletion. Edited and WT inputs were aligned by the reference positions of retained bases. Predicted accessibility used the same ten-member sequence-to-accessibility ensemble and WT-fixed input transformation used for the corresponding XChroma maps: $\log(1 + 94.51588433548727\,a)/3.785156$, where $a$ is the predicted site-count signal. Pearson correlations with day-2 *T* expression loss were 0.859 for XChroma and 0.566 for ATAC-only. Clones targeting the same element share predictor values and retain their individual expression measurements.

For *Irf8*, independent 1-kb deletions covered consecutive intervals from mm39 chr8:121,463,900 to 121,522,900, giving 59 positions at each of four stages. The scoring region was chr8:121,463,000–121,523,000. Each WT–edited comparison retained 58 complete homologous 1-kb bins. We summarized the mean absolute difference in native $\ln(\text{O}/\text{E})$ over the $58 \times 58$ aligned matrix, including diagonal entries, and ranked deletions within each stage. All four scan plots use the same vertical range. The three intervals containing the annotated +32-, +41-, and +56-kb enhancers are highlighted and shown separately as native promoter-contact difference patches.

For *Irf8*, the 1-Mb input was mm39 chr8:120.973–121.973 Mb, with the promoter at 121,463,097 bp. The 1-kb deletions spanned chr8:121,494,900–121,495,900 (+32 kb), 121,503,900–121,504,900 (+41 kb), and 121,518,900–121,519,900 (+56 kb). Each 11-by-11-bin patch used promoter rows and enhancer columns. WT patches were centered on the original enhancer midpoint; edited patches were centered on the joined flanks at the deletion start. The promoter is upstream of each deletion and retains its position. Observed-contact values were recovered using the training inverse, $O = \exp(z)[E(d) + \epsilon] - \epsilon$, with native $\ln(\text{O}/\text{E})$ output $z$, distance-specific expectation $E(d)$, and the training stabilizer $\epsilon$. Figure 4e displays $\log_{10} O_{\text{edited}} - \log_{10} O_{\text{WT}}$ between these corresponding native patches. All twelve maps share a symmetric range of $\pm 0.321631$, encompassing all values; patches are unsmoothed. Blue denotes decreased predicted contact and red increased predicted contact.

### Benchmark

**a** **Comparison models and evaluation coverage**

Each configuration is evaluated alongside XChroma against measured ENCODE Hi-C 2026.

| Comparison configuration | Cell lines | Grid | Whole map | Fine structure | Loops* |
| --- | --- | --- | --- | --- | --- |
| EPCOT · intact Hi-C | GM12878, HCT116<br>HepG2, K562 | 1 kb | 9 metrics<br>+ multiscale insulation | 8 metrics<br>+ multiscale insulation | Yes |
| EPCOT · Micro-C | GM12878, HCT116<br>HepG2, K562 | 1 kb | 9 metrics<br>+ multiscale insulation | 8 metrics<br>+ multiscale insulation | Yes |
| EPCOT · RCMC | GM12878, HCT116<br>HepG2, K562 | 1 kb | 9 metrics<br>+ multiscale insulation | 8 metrics<br>+ multiscale insulation | Yes |
| AlphaGenome | GM12878, HCT116<br>HepG2 | 2 kb | 9 metrics<br>+ multiscale insulation | 8 metrics<br>+ multiscale insulation | Yes |
| Akita | GM12878, HCT116 | 2 kb | 9 metrics<br>+ multiscale insulation | 8 metrics<br>+ multiscale insulation | Yes |
| C.Origami | GM12878, HCT116<br>HepG2, K562 | 10 kb | 9 metrics<br>+ multiscale insulation | — | — |
| Epiphany | GM12878, HCT116<br>HepG2, K562 | 10 kb | 9 metrics<br>+ multiscale insulation | — | — |

Epiphany in GM12878 is evaluated on held-out chromosomes 3, 11 and 17.

Grid = scoring bin size. All metrics and multiscale insulation are named in the workflow below.

* Loop cohort: 15 EPCOT/AlphaGenome and 2 Akita comparisons.

**b** **Map agreement and complementary loop analyses**

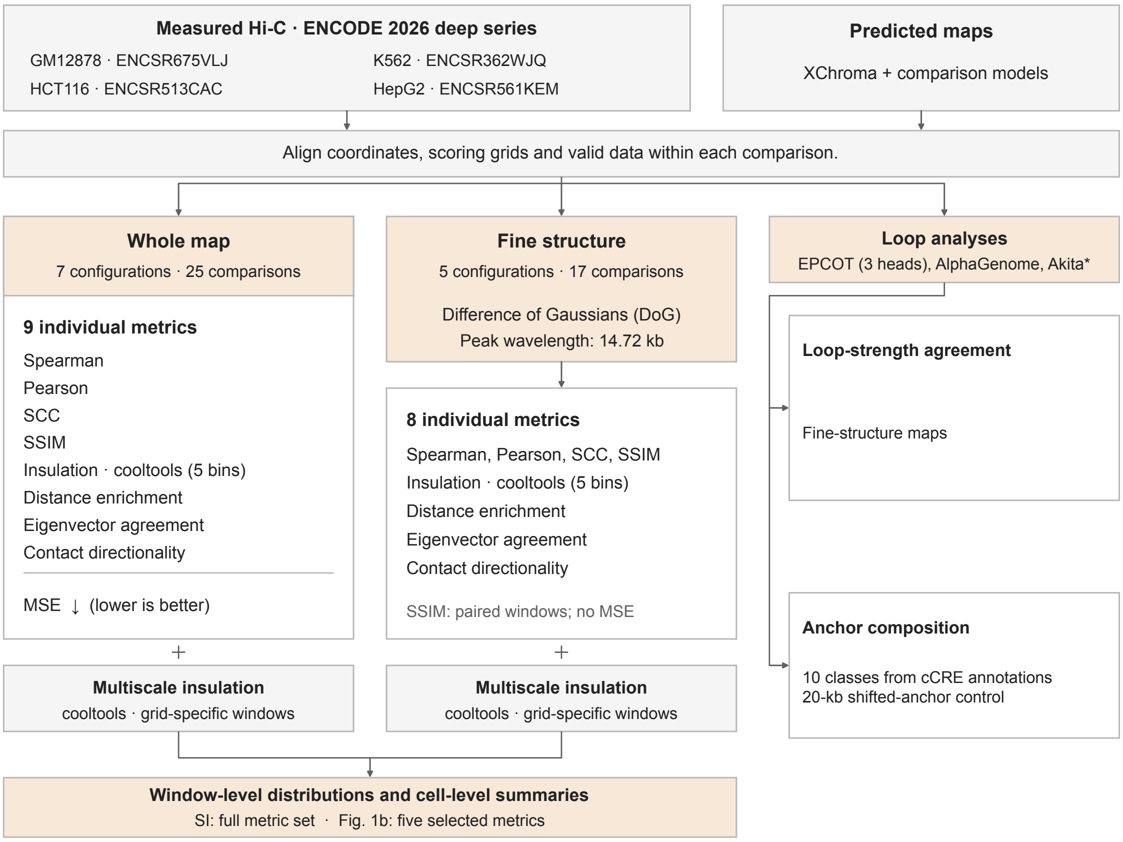

**Supplementary Figure 1 | Overview of the contact-map benchmark.** **a**, Seven comparison configurations and their cell-line coverage. Scoring grids may differ from native resolution; inputs and training exposure are specified in Supplementary Methods. **b**, Workflow, with ENCODE Hi-C reference identifiers[135]. Whole-map and fine-structure (DoG-filtered) comparisons include nine and eight metrics, respectively, plus multiscale insulation. The comparison combines seven metrics from the Gjoni framework[136] with Pearson correlation and cooltools insulation. Predictions and measurements receive the same filter; SSIM is evaluated on paired windows, and MSE is evaluated only on whole maps. Fixed insulation uses a five-bin cooltools diamond; additional physical windows are defined in Supplementary Methods. Pearson agreement of DoG-filtered loop strengths and regulatory-anchor composition cover 15 EPCOT/AlphaGenome configuration–cell-line comparisons and two Akita comparisons (Supplementary Figure 25). Loop strengths are evaluated at shared measured-map loop positions. Each model pair uses configuration-specific scoring windows.

| Comparison model | Maps | Spearman | Pearson | SCC | Insulation (5 bins) | Distance enrichment | Eigenvector | Contact directionality | SSIM | MSE ↓ lower |
|---|---|---|---|---|---|---|---|---|---|---|
| EPCOT intact Hi-C | Whole map | 1.16×<br>**4/4** | 1.18×<br>**4/4** | 1.21×<br>**4/4** | 4.07×<br>**4/4** | 1.32×<br>**4/4** | 0.95×<br>1/4 | 1.00×<br>2/4 | 1.16×<br>**4/4** | 0.95×<br>**4/4** |
| | Fine structure | 1.17×<br>3/4 | 1.15×<br>3/4 | 1.26×<br>3/4 | 2.62×<br>**4/4** | 0.80×<br>0/4 | 1.23×<br>3/4 | 1.16×<br>**4/4** | 1.05×<br>2/4 | — |
| EPCOT Micro-C | Whole map | 1.30×<br>**4/4** | 1.26×<br>**4/4** | 1.39×<br>**4/4** | NA*<br>**4/4** | 1.00×<br>2/4 | 1.30×<br>**4/4** | 1.14×<br>3/4 | 1.19×<br>**4/4** | 0.94×<br>**4/4** |
| | Fine structure | 2.71×<br>**4/4** | 1.94×<br>**4/4** | 2.35×<br>**4/4** | 3.13×<br>**4/4** | 0.85×<br>0/4 | NA*<br>**4/4** | 1.27×<br>**4/4** | 1.29×<br>**4/4** | — |
| EPCOT RCMC | Whole map | 1.55×<br>**4/4** | 1.53×<br>**4/4** | 1.64×<br>**4/4** | 12.56×<br>**4/4** | 1.80×<br>**4/4** | 1.78×<br>**4/4** | 3.42×<br>**4/4** | 1.37×<br>**4/4** | 0.91×<br>**4/4** |
| | Fine structure | 4.48×<br>**4/4** | 2.64×<br>**4/4** | 3.22×<br>**4/4** | 4.27×<br>**4/4** | 1.35×<br>**4/4** | 9.02×<br>**4/4** | 1.69×<br>**4/4** | 1.32×<br>**4/4** | — |
| AlphaGenome | Whole map | 1.05×<br>2/3 | 1.06×<br>**3/3** | 0.94×<br>0/3 | 1.31×<br>2/3 | 4.74×<br>**3/3** | 1.08×<br>2/3 | 0.54×<br>0/3 | 0.99×<br>1/3 | 0.98×<br>2/3 |
| | Fine structure | 1.68×<br>**3/3** | 1.55×<br>**3/3** | 1.54×<br>**3/3** | 1.15×<br>2/3 | 16.35×<br>**3/3** | 2.60×<br>**3/3** | 1.60×<br>**3/3** | 1.15×<br>**3/3** | — |
| Akita | Whole map | 1.24×<br>**2/2** | 1.24×<br>**2/2** | 1.33×<br>**2/2** | 6.83×<br>**2/2** | 1.15×<br>**2/2** | 1.15×<br>**2/2** | 0.49×<br>0/2 | 1.23×<br>**2/2** | 0.97×<br>**2/2** |
| | Fine structure | 150.96×<br>**2/2** | 68.53×<br>**2/2** | 87.60×<br>**2/2** | 3.74×<br>**2/2** | NA*<br>**2/2** | 45.56×<br>**2/2** | 3.92×<br>**2/2** | 1.24×<br>**2/2** | — |
| C.Origami | Whole map | 1.45×<br>**4/4** | 1.42×<br>**4/4** | 1.42×<br>**4/4** | 1.31×<br>3/4 | 1.99×<br>**4/4** | 1.64×<br>3/4 | 1.29×<br>3/4 | 1.62×<br>**4/4** | 0.67×<br>**4/4** |
| Epiphany | Whole map | 2.10×<br>**4/4** | 2.13×<br>**4/4** | 2.15×<br>**4/4** | 2.03×<br>**4/4** | 3.20×<br>**4/4** | 1.56×<br>**4/4** | 1.33×<br>**4/4** | 2.90×<br>**4/4** | 0.60×<br>**4/4** |

Upper: XChroma / comparison model  Lower: cells won / evaluated  Bold fraction: all cells won

— Not evaluated  NA* Nonpositive comparison-model mean

**Supplementary Figure 2 | Relative benchmark scores before and after DoG filtering.** Whole-map and fine-structure (DoG-filtered) results are paired within each comparison configuration, with shared metric columns. Each entry gives the ratio of XChroma to comparison-model mean score (upper) and the number of cell lines in which XChroma scores better out of those evaluated (lower). Scores are first averaged over jointly finite window pairs within each cell line and filter condition, then equally across cell lines. Cell wins use unrounded within-cell means; bold fractions indicate wins in every evaluated cell line. Ratios above 1 favor XChroma except for MSE, for which ratios below 1 are better. The same DoG filter, with a peak wavelength of 14.72 kb, is applied to measured and predicted maps. SSIM is evaluated for both whole maps and fine structure; MSE is evaluated only for whole maps. Dashes denote metrics outside the evaluated coverage; C.Origami and Epiphany were evaluated on whole maps at 10-kb resolution. *NA denotes a ratio not reported because the comparison-model mean is nonpositive; the cell-win fraction is retained. Cell-line coverage and scoring grids are given in Supplementary Figure 1. The fixed insulation score uses a five-bin cooltools diamond; Supplementary Figures 14 and 15 evaluate the same operator over multiple physical windows.

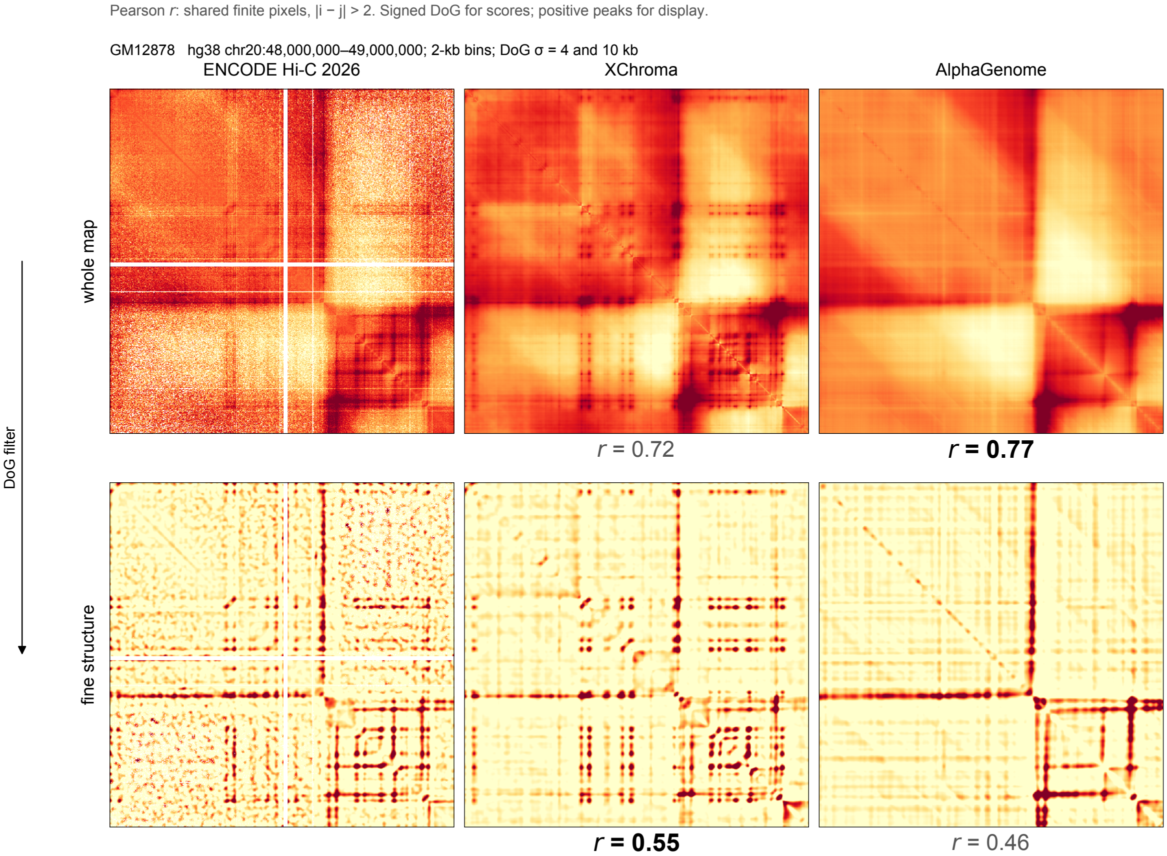

**Supplementary Figure 3 | Whole maps and fine structure.** GM12878, GRCh38 chr20:48–49 Mb, at 2-kb resolution. Measured ENCODE Hi-C contacts[135] and predictions from XChroma and AlphaGenome are shown as whole maps and fine-structure (DoG-filtered) maps. Whole-map Pearson correlations are 0.722 and 0.767, respectively; signed filtered-map correlations are 0.547 and 0.456. All comparisons use the same 228,776 jointly finite pixels with $|i - j| > 2$. Missing measured contacts are retained as missing, and finite zero log-ratios are retained. Gaussian widths are 4 and 10 kb, distinct from the 14.72-kb peak-wavelength filter used in Supplementary Figures 6–21. The filtered display shows positive peaks only; correlations use the full signed values. Color limits use the finite 1st and 99th percentiles separately in each panel. Filtered-map standard deviations over the comparison pixels are 0.079 for measured Hi-C, 0.029 for XChroma, and 0.022 for AlphaGenome. This locus illustrates how model ordering can differ between whole-map and local-structure comparisons; genome-wide distributions are reported separately.

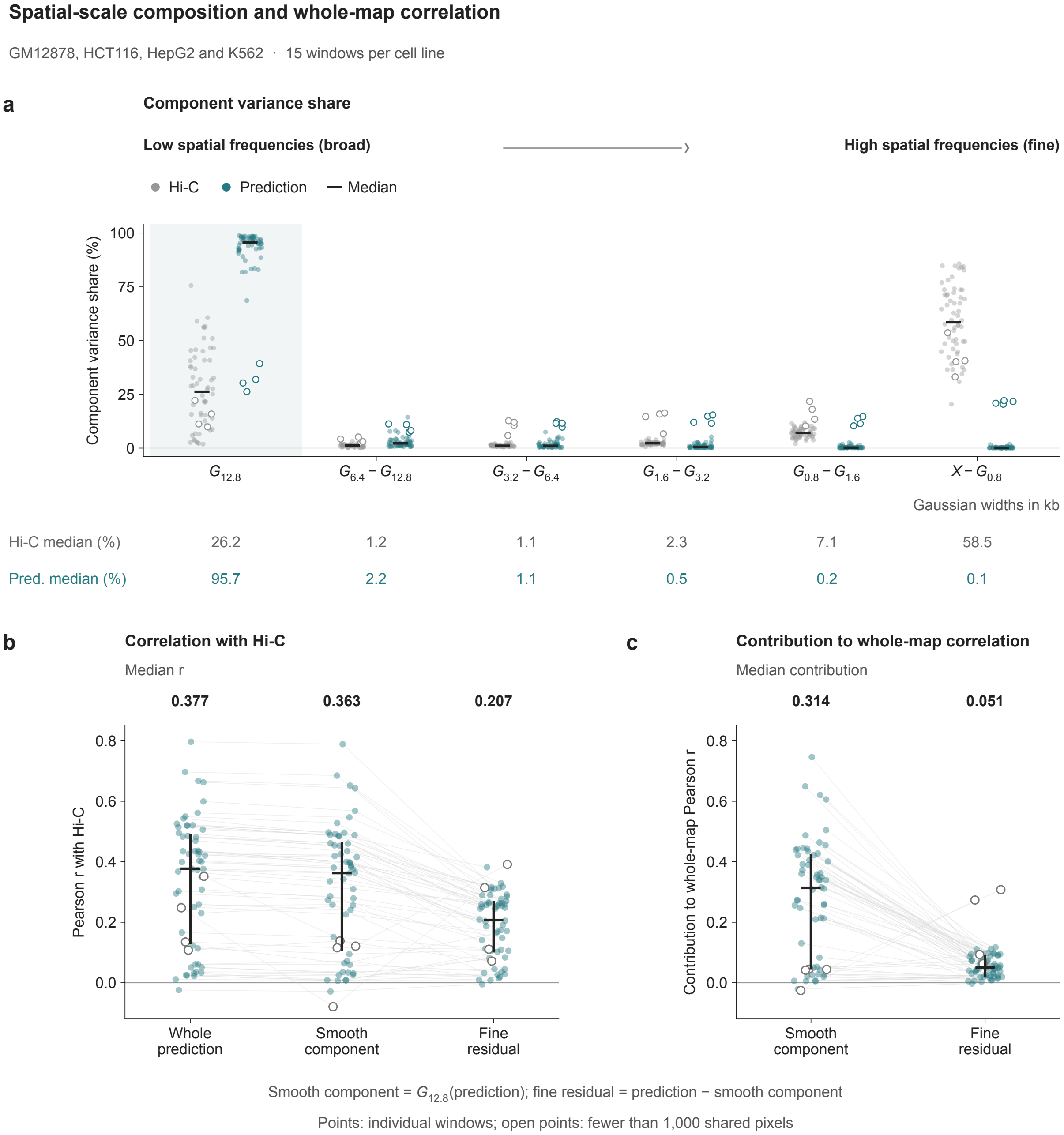

**Supplementary Figure 4 | Spatial components underlying whole-map agreement.** Analysis of 60 previously specified 500-kb windows at 1-kb resolution, with 15 from each of GM12878, HCT116, HepG2, and K562. **a**, Relative variance of six Gaussian components in measured Hi-C[135] and predicted maps, ordered from smooth to fine. Each share is the component variance divided by the sum of all six component variances, expressed as a percentage. Gaussian widths are standard deviations in kilobases. The Gaussian components overlap. **b**, Pearson correlation of the whole prediction, its smooth component, and its fine residual with the same original Hi-C map. The smooth component is the leftmost prediction component in a ($L = G_{12.8}P$); the fine residual sums the remaining five components ($H = P - L$). **c**, Their signed additive contributions to whole-map Pearson correlation, defined by covariance with Hi-C divided by the original Hi-C and prediction standard deviations. Contributions add to the whole-map correlation within each window. The panel-by-panel definitions and interpretation are given in Supplementary Note 2. Points show windows; marks and printed values show the median of each plotted quantity. Panels b and c also show interquartile ranges. Open points identify four windows with fewer than 1,000 shared finite pixels; all windows are retained.

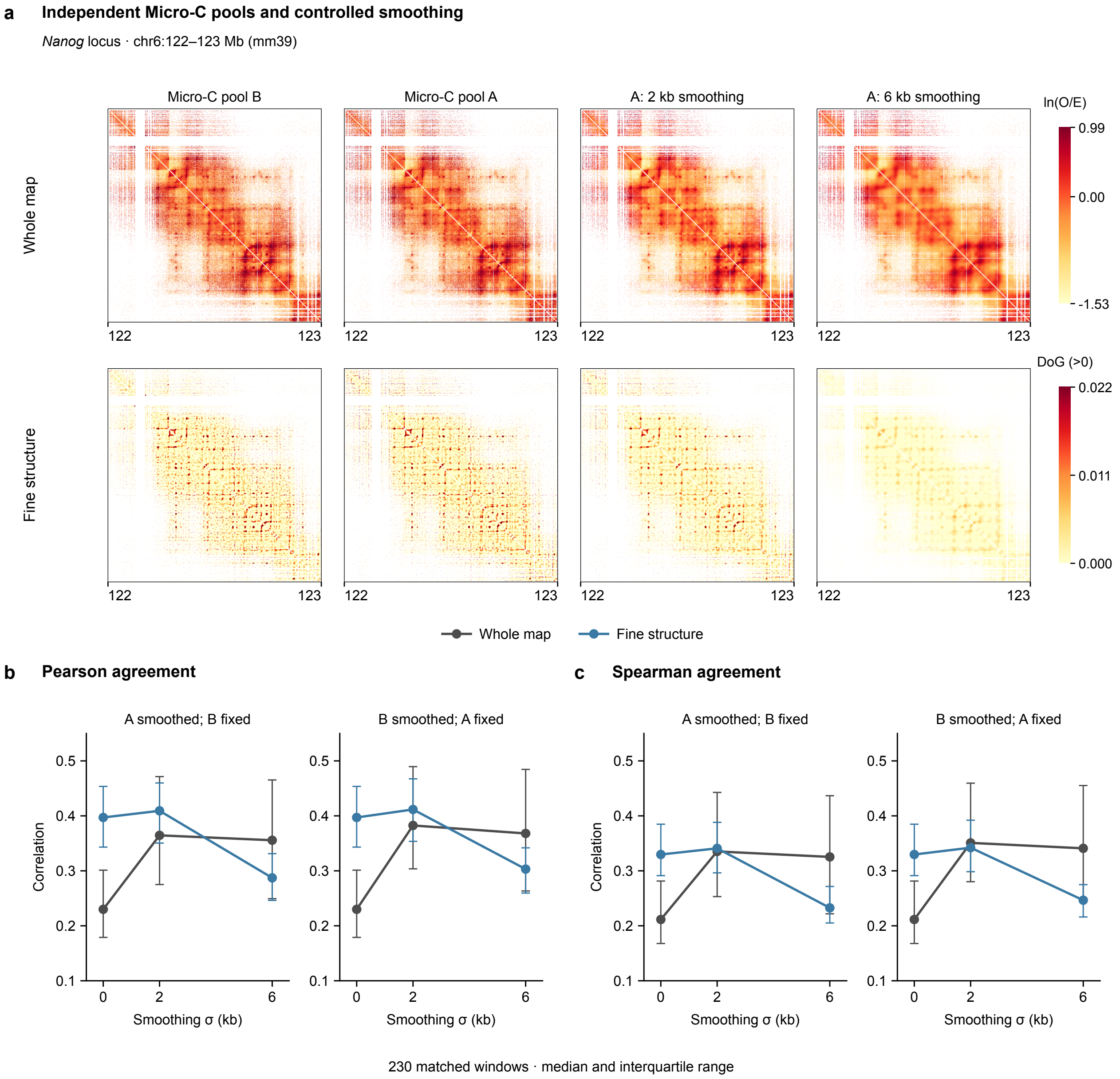

**Supplementary Figure 5 | Independent Micro-C validation of fine-structure agreement.** Experimental validation using two independent mESC Micro-C pools, each combining five non-overlapping WT or untreated libraries (10.74 and 11.03 billion contacts). **a**, Original pool B, original pool A, and pool A after Gaussian smoothing with standard deviations of 2 or 6 kb. Top, whole maps; bottom, positive peaks in the DoG-filtered maps. The displayed interval contains *Nanog* (mm39 chr6:122–123 Mb), at native 1-kb resolution. This additional illustrative window was selected for focal enrichment in both original pools and is separate from the 230-window quantitative cohort. All eight images use the same valid pixels. Whole maps share pooled 1st–99th percentile color limits; DoG displays share limits from zero to the pooled 99th percentile of positive values. Missing pixels are white; correlations use the full signed DoG values. **b,c**, Pearson and Spearman correlations, respectively, between each original or smoothed candidate and the unchanged other pool, before and after DoG filtering. Both reference directions are shown. Points and error bars denote medians and interquartile ranges across the same 230 non-overlapping 1-Mb windows; lines connect smoothing conditions. Gaussian DoG widths are 3.20 kb and $3.20 \times 2^{1/10}$ kb. Every comparison within a window uses the same finite pixels, excluding $|i - j| \leq 2$. Window selection, mask-normalized smoothing, and normalization are described in Supplementary Methods.

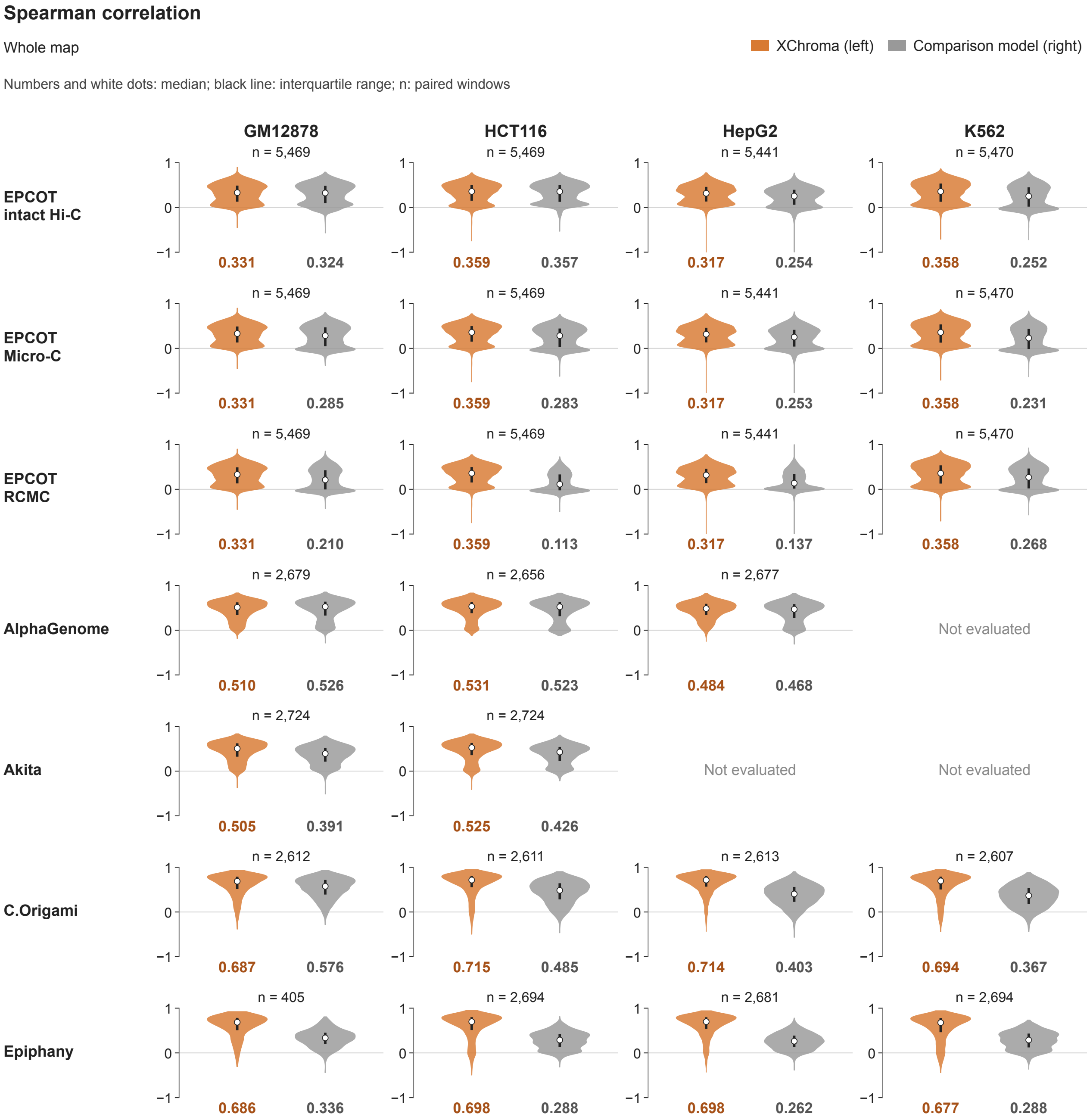

**Supplementary Figure 6 | Spearman correlation for whole maps. Whole map.** Whole-map Spearman correlation. Rows identify comparison configurations and columns identify cell lines. Vertical orange and gray violins show XChroma (left) and the comparison model (right), respectively, restricted to windows with finite scores for both. White dots and printed numbers mark medians; black bars show the interquartile range; $n$ is the number of these paired windows. Each density is normalized to the same maximum width and spans the observed score range. Valid zero scores are retained. Each configuration compares the two models on a shared scoring grid and paired genomic windows. Higher scores indicate greater agreement.

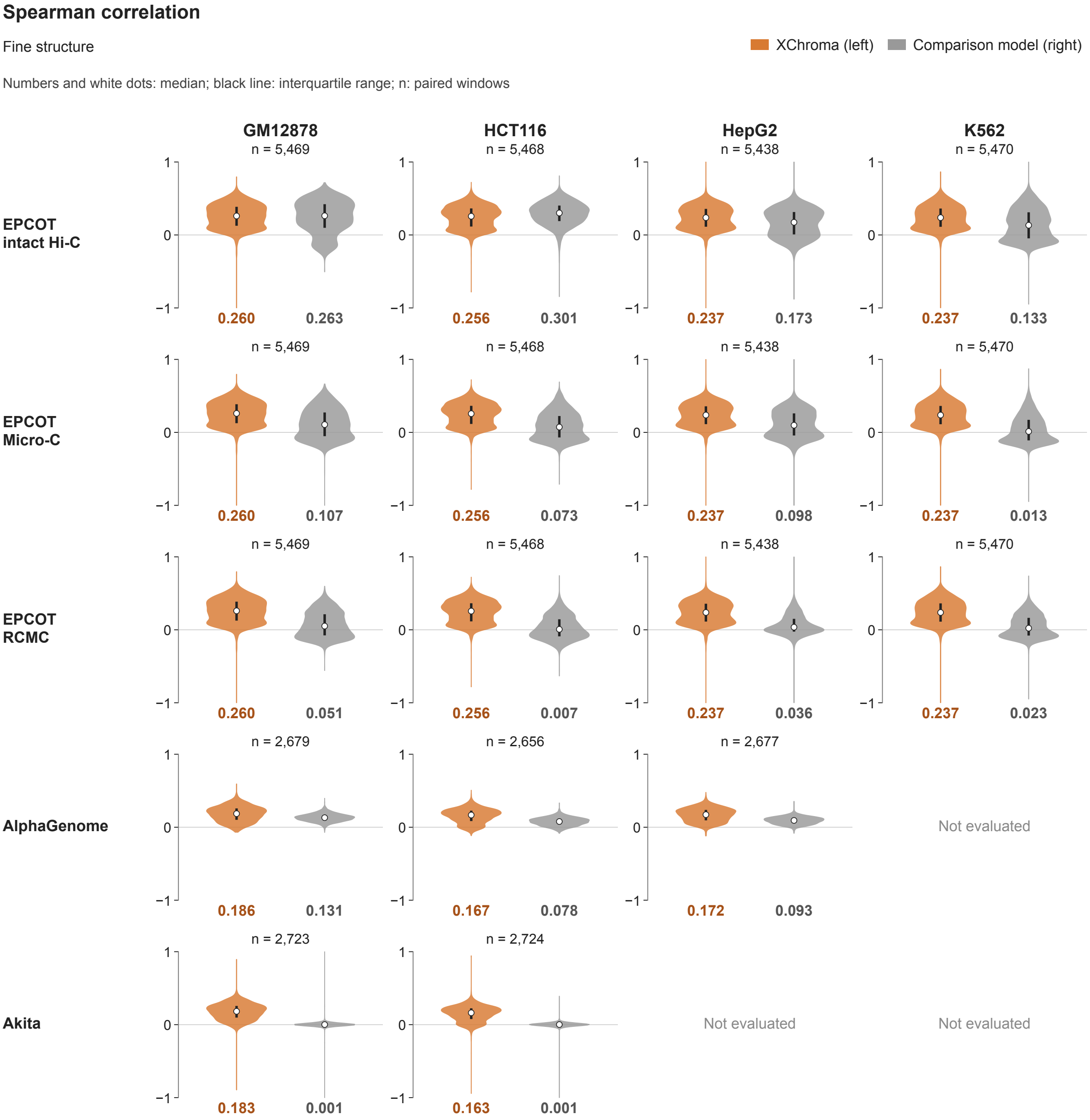

**Supplementary Figure 7 | Spearman correlation for fine structure. Fine structure (DoG-filtered maps).** Spearman correlation between fine-structure features. Rows identify comparison configurations and columns identify cell lines. Vertical orange and gray violins show XChroma (left) and the comparison model (right), respectively, restricted to windows with finite scores for both. White dots and printed numbers mark medians; black bars show the interquartile range; $n$ is the number of these paired windows. Each density is normalized to the same maximum width and spans the observed score range. Valid zero scores are retained. Each configuration compares the two models on a shared scoring grid and paired genomic windows. Higher scores indicate greater agreement. The same DoG filter was applied to measurements and predictions, with a peak wavelength of 14.72 kb.

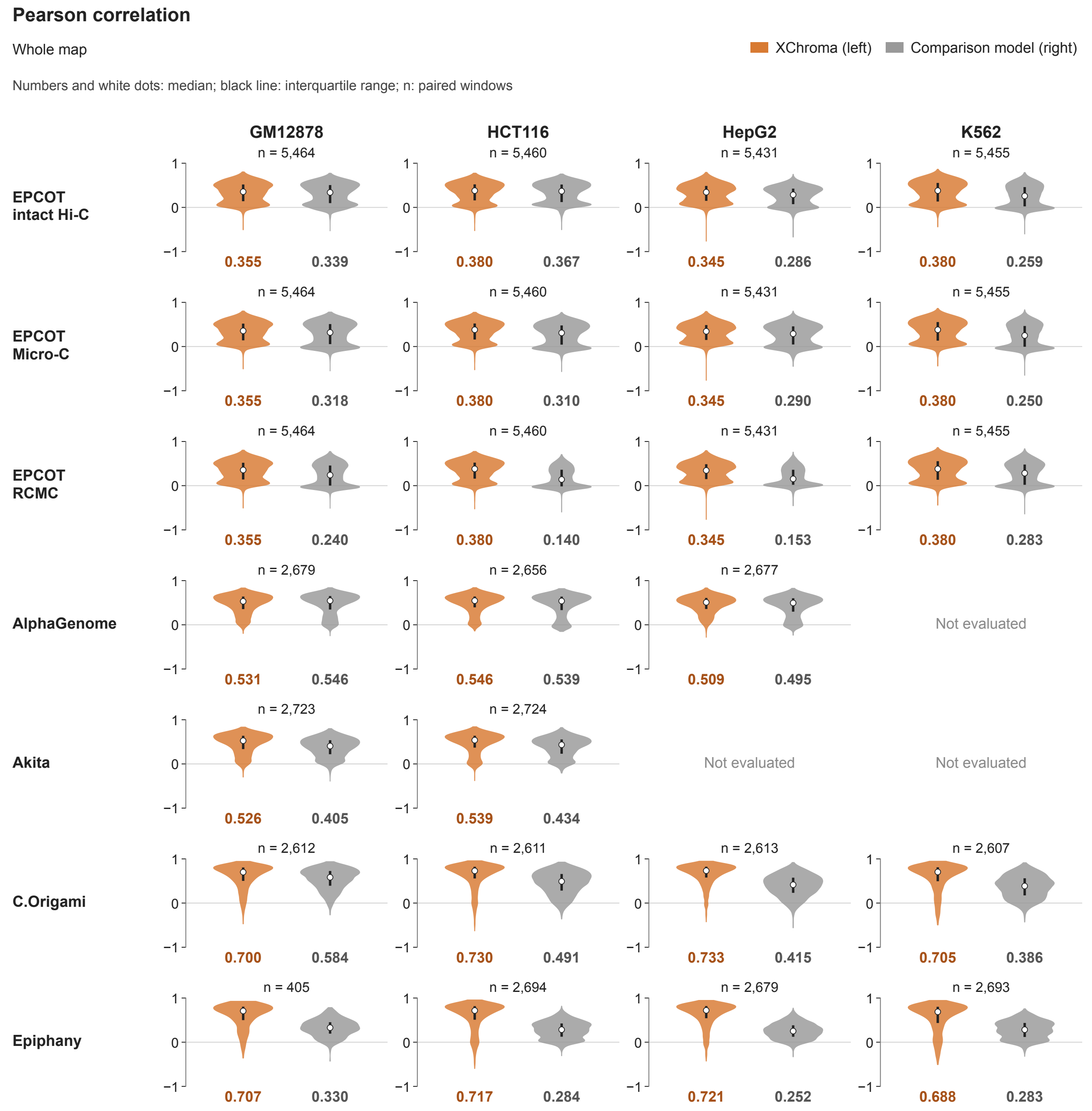

**Supplementary Figure 8 | Pearson correlation for whole maps. Whole map.** Whole-map Pearson correlation. Rows identify comparison configurations and columns identify cell lines. Vertical orange and gray violins show XChroma (left) and the comparison model (right), respectively, restricted to windows with finite scores for both. White dots and printed numbers mark medians; black bars show the interquartile range; $n$ is the number of these paired windows. Each density is normalized to the same maximum width and spans the observed score range. Valid zero scores are retained. Each configuration compares the two models on a shared scoring grid and paired genomic windows. Higher scores indicate greater agreement.

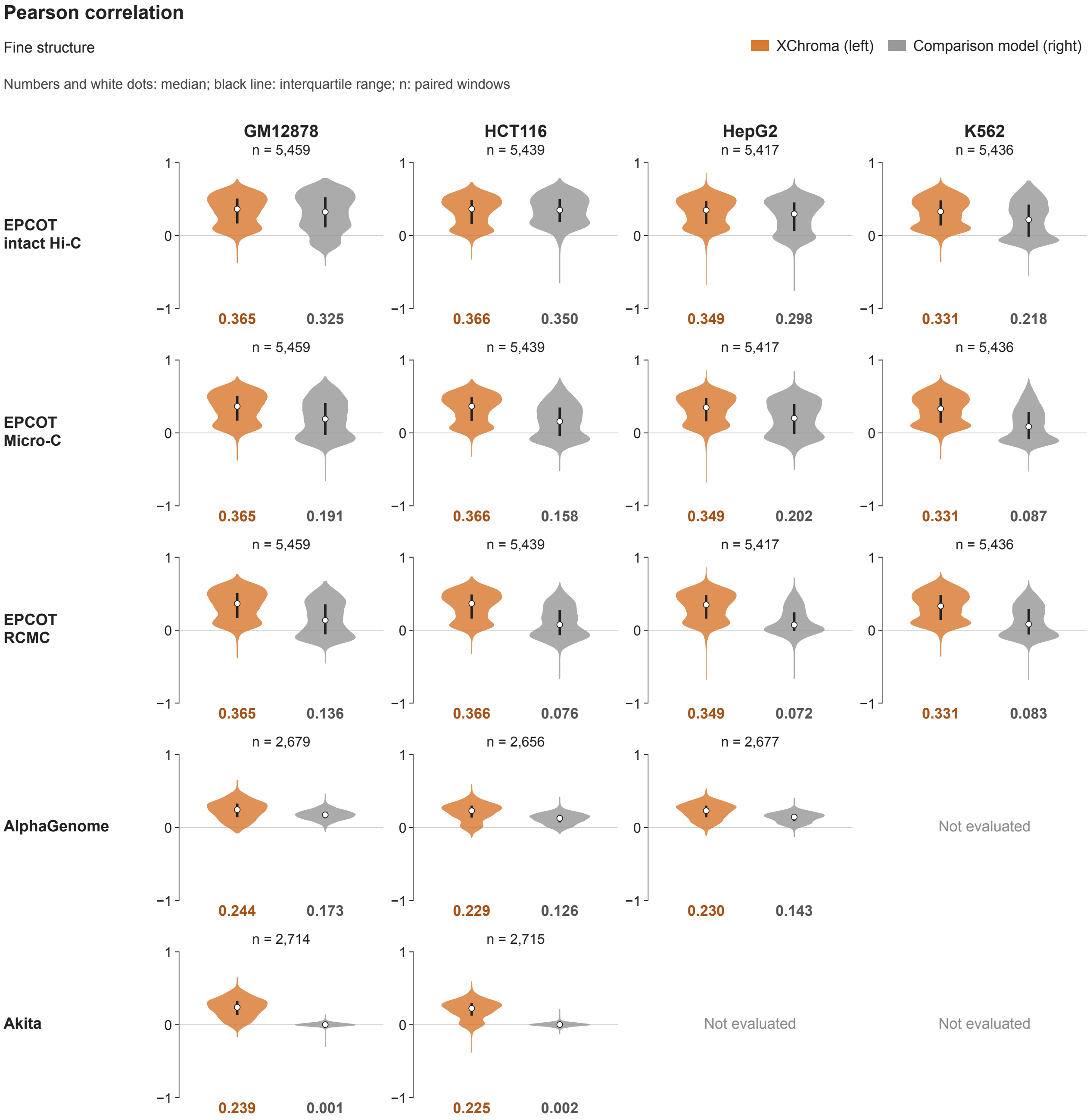

**Supplementary Figure 9 | Pearson correlation for fine structure. Fine structure (DoG-filtered maps).** Pearson correlation between fine-structure features. Rows identify comparison configurations and columns identify cell lines. Vertical orange and gray violins show XChroma (left) and the comparison model (right), respectively, restricted to windows with finite scores for both. White dots and printed numbers mark medians; black bars show the interquartile range; $n$ is the number of these paired windows. Each density is normalized to the same maximum width and spans the observed score range. Valid zero scores are retained. Each configuration compares the two models on a shared scoring grid and paired genomic windows. Higher scores indicate greater agreement. The same DoG filter was applied to measurements and predictions, with a peak wavelength of 14.72 kb.

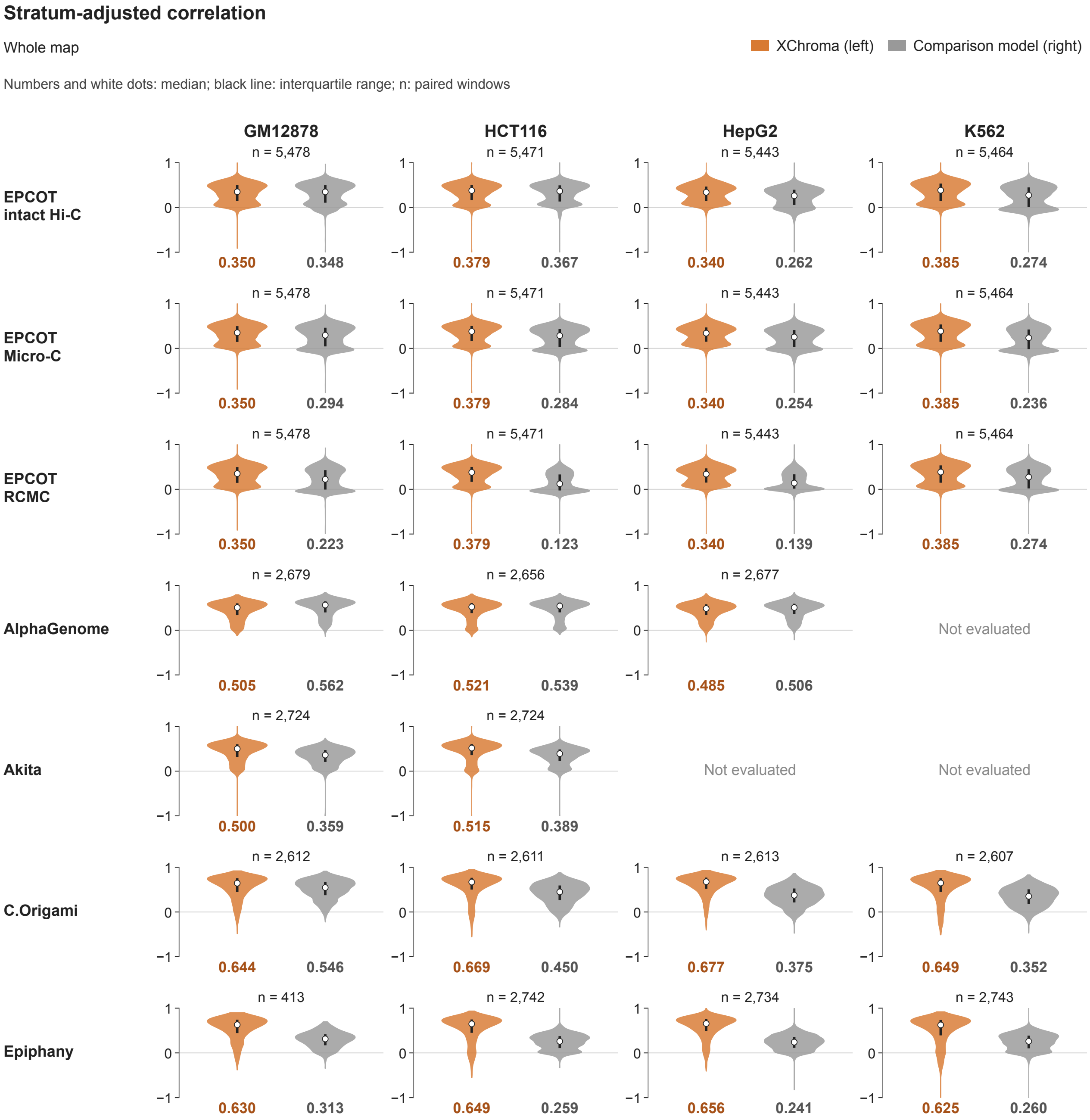

**Supplementary Figure 10 | Stratum-adjusted correlation for whole maps. Whole map.** Stratum-adjusted correlation (SCC). Rows identify comparison configurations and columns identify cell lines. Vertical orange and gray violins show XChroma (left) and the comparison model (right), respectively, restricted to windows with finite scores for both. White dots and printed numbers mark medians; black bars show the interquartile range; $n$ is the number of these paired windows. Each density is normalized to the same maximum width and spans the observed score range. Valid zero scores are retained. Each configuration compares the two models on a shared scoring grid and paired genomic windows. Higher scores indicate greater agreement.

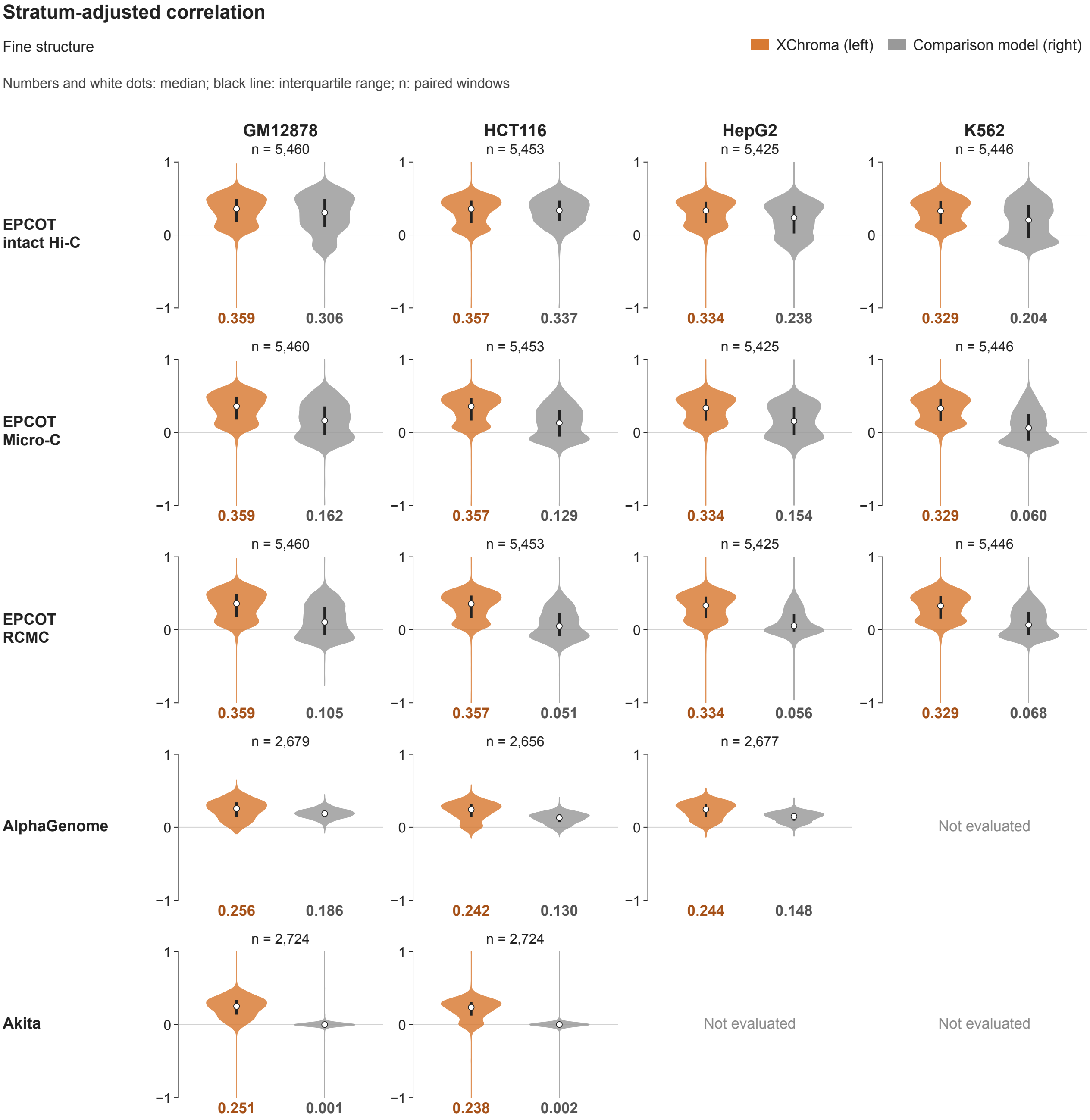

**Supplementary Figure 11 | Stratum-adjusted correlation for fine structure. Fine structure (DoG-filtered maps).** Stratum-adjusted correlation (SCC). Rows identify comparison configurations and columns identify cell lines. Vertical orange and gray violins show XChroma (left) and the comparison model (right), respectively, restricted to windows with finite scores for both. White dots and printed numbers mark medians; black bars show the interquartile range; $n$ is the number of these paired windows. Each density is normalized to the same maximum width and spans the observed score range. Valid zero scores are retained. Each configuration compares the two models on a shared scoring grid and paired genomic windows. Higher scores indicate greater agreement. The same DoG filter was applied to measurements and predictions, with a peak wavelength of 14.72 kb.

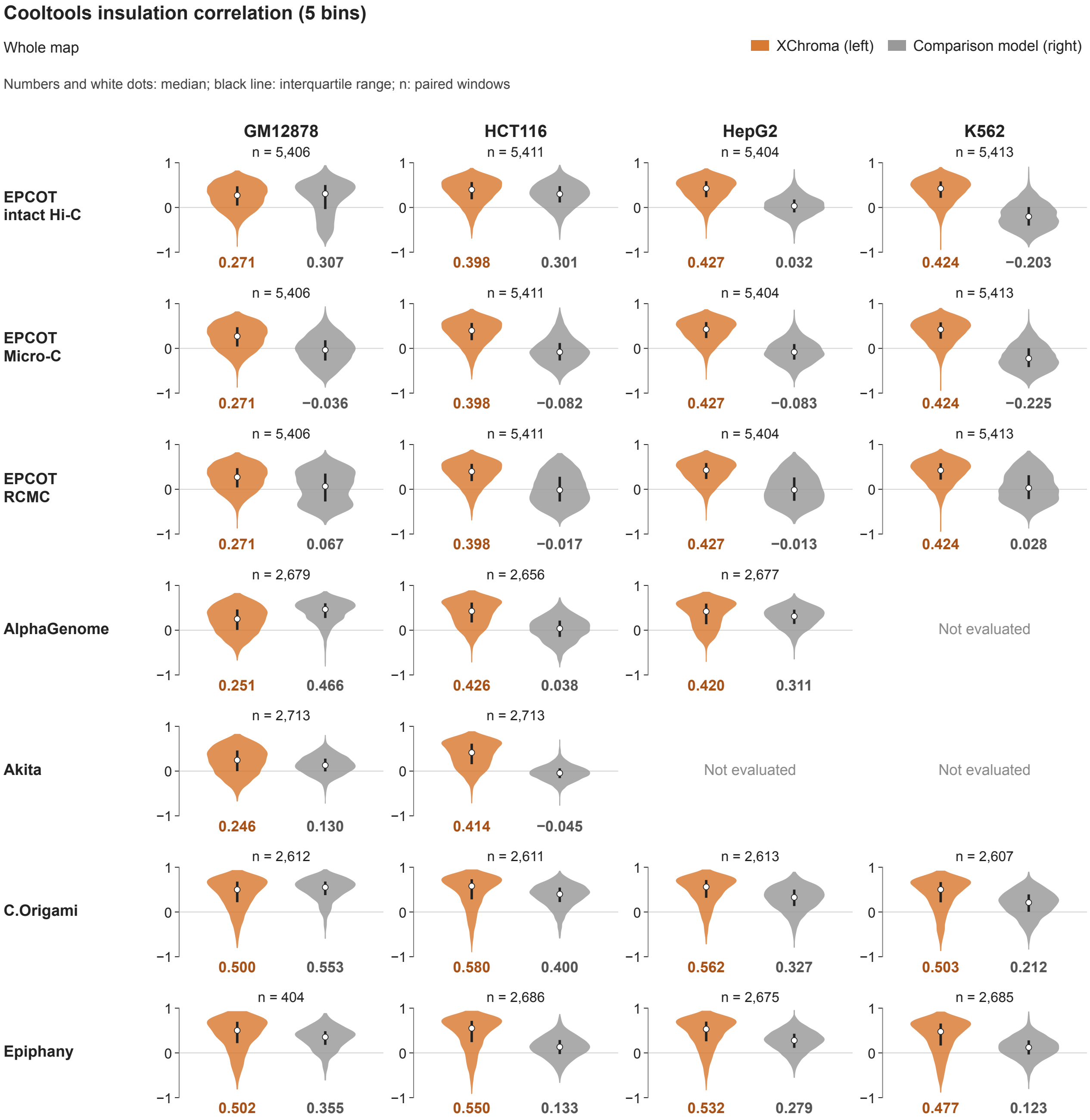

**Supplementary Figure 12 | Five-bin cooltools insulation correlation for whole maps. Whole map.** Fixed-window insulation correlation, using a five-bin cooltools diamond window. Rows identify comparison configurations and columns identify cell lines. Vertical orange and gray violins show XChroma (left) and the comparison model (right), respectively, restricted to windows with finite scores for both. White dots and printed numbers mark medians; black bars show the interquartile range; $n$ is the number of these paired windows. Each density is normalized to the same maximum width and spans the observed score range. Valid zero scores are retained. Each configuration compares the two models on a shared scoring grid and paired genomic windows. Higher scores indicate greater agreement. The five-bin window spans 5, 10, or 50 kb on the respective scoring grids.

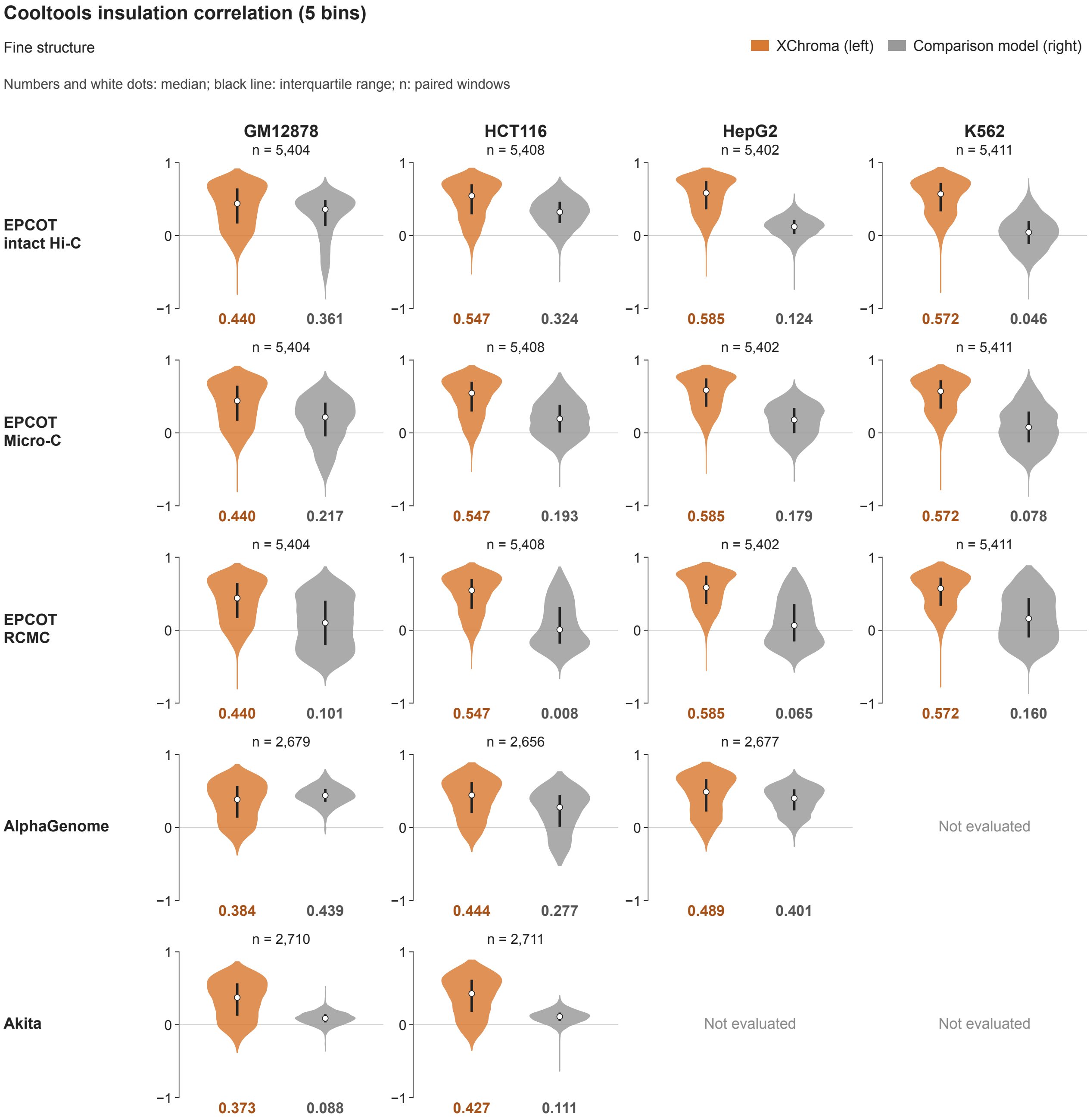

**Supplementary Figure 13 | Five-bin cooltools insulation correlation for fine structure. Fine structure (DoG-filtered maps).** Fixed-window insulation correlation. Rows identify comparison configurations and columns identify cell lines. Vertical orange and gray violins show XChroma (left) and the comparison model (right), respectively, restricted to windows with finite scores for both. White dots and printed numbers mark medians; black bars show the interquartile range; $n$ is the number of these paired windows. Each density is normalized to the same maximum width and spans the observed score range. Valid zero scores are retained. Each configuration compares the two models on a shared scoring grid and paired genomic windows. Higher scores indicate greater agreement. The five-bin window spans 5 or 10 kb on the respective scoring grids. The same DoG filter was applied to measurements and predictions, with a peak wavelength of 14.72 kb.

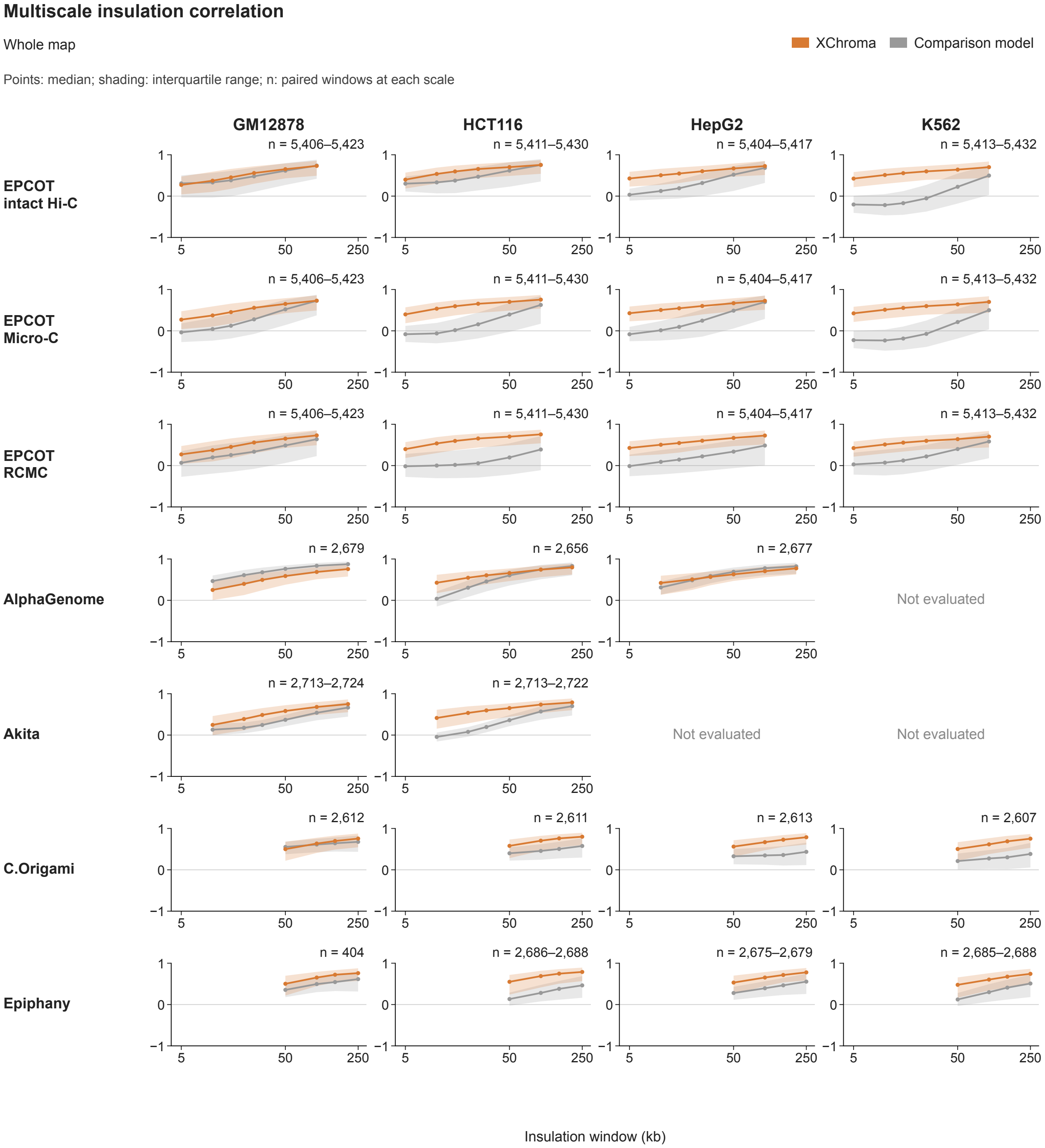

**Supplementary Figure 14 | Multiscale insulation correlation for whole maps. Whole map.** Each panel shows one comparison configuration in one cell line. Orange and gray curves denote the median window-level insulation correlation for XChroma and the comparison model, respectively; shaded bands span the first to third quartiles. At each insulation-window size, summaries use windows with finite scores for both models; contributing windows can differ between sizes. The horizontal axis gives physical insulation-window size in kilobases. The series is 5, 10, 15, 25, 50, and 100 kb for EPCOT; 10, 20, 30, 50, 100, and 200 kb for AlphaGenome and Akita; and 50, 100, 150, and 250 kb for C.Origami and Epiphany.

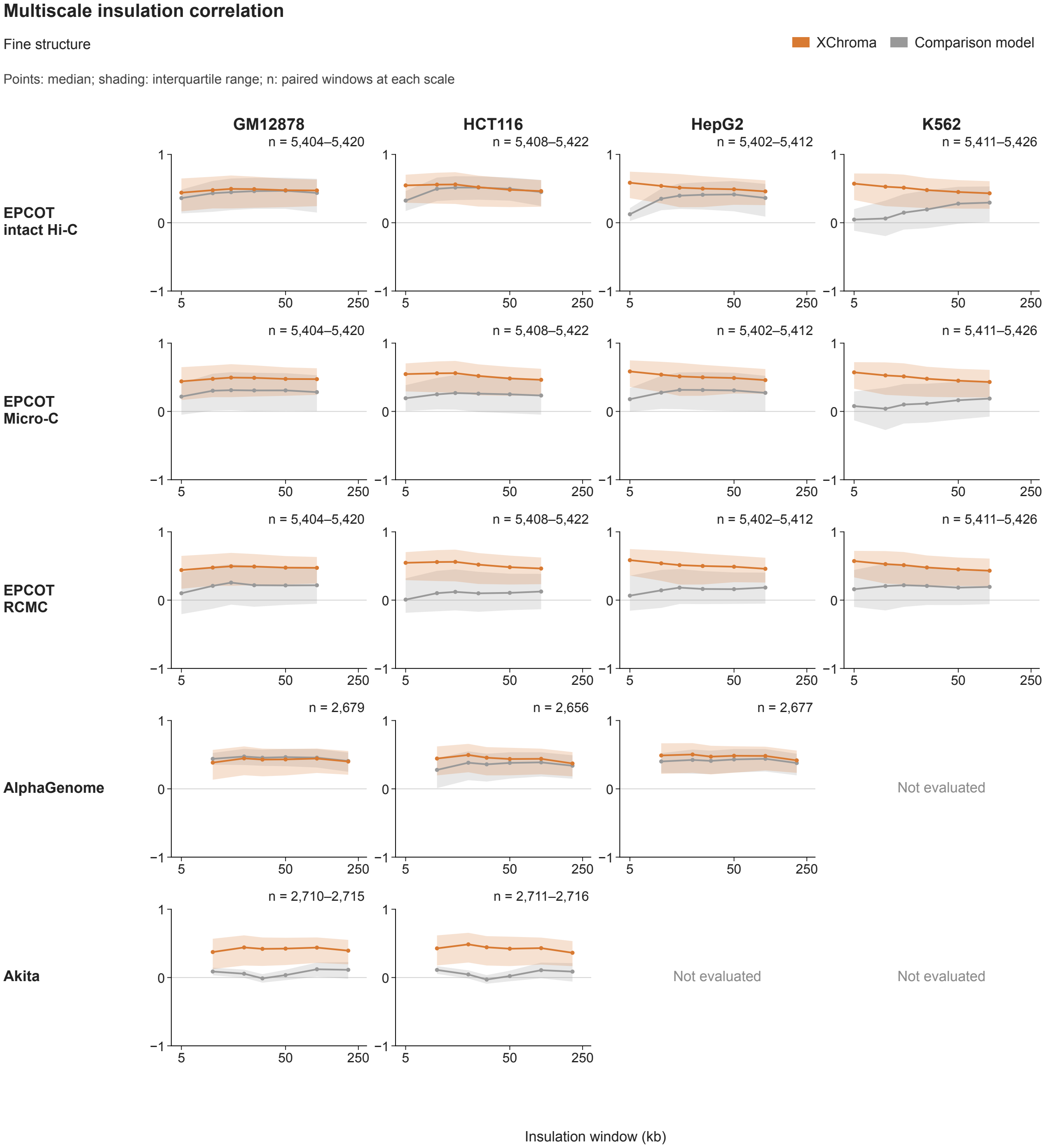

**Supplementary Figure 15 | Multiscale insulation correlation for fine structure. Fine structure (DoG-filtered maps).** Each panel shows one comparison configuration in one cell line. Orange and gray curves denote the median window-level insulation correlation for XChroma and the comparison model, respectively; shaded bands span the first to third quartiles. At each insulation-window size, summaries use windows with finite scores for both models; contributing windows can differ between sizes. The horizontal axis gives physical insulation-window size in kilobases. EPCOT was evaluated at 5, 10, 15, 25, 50, and 100 kb, and AlphaGenome and Akita at 10, 20, 30, 50, 100, and 200 kb.

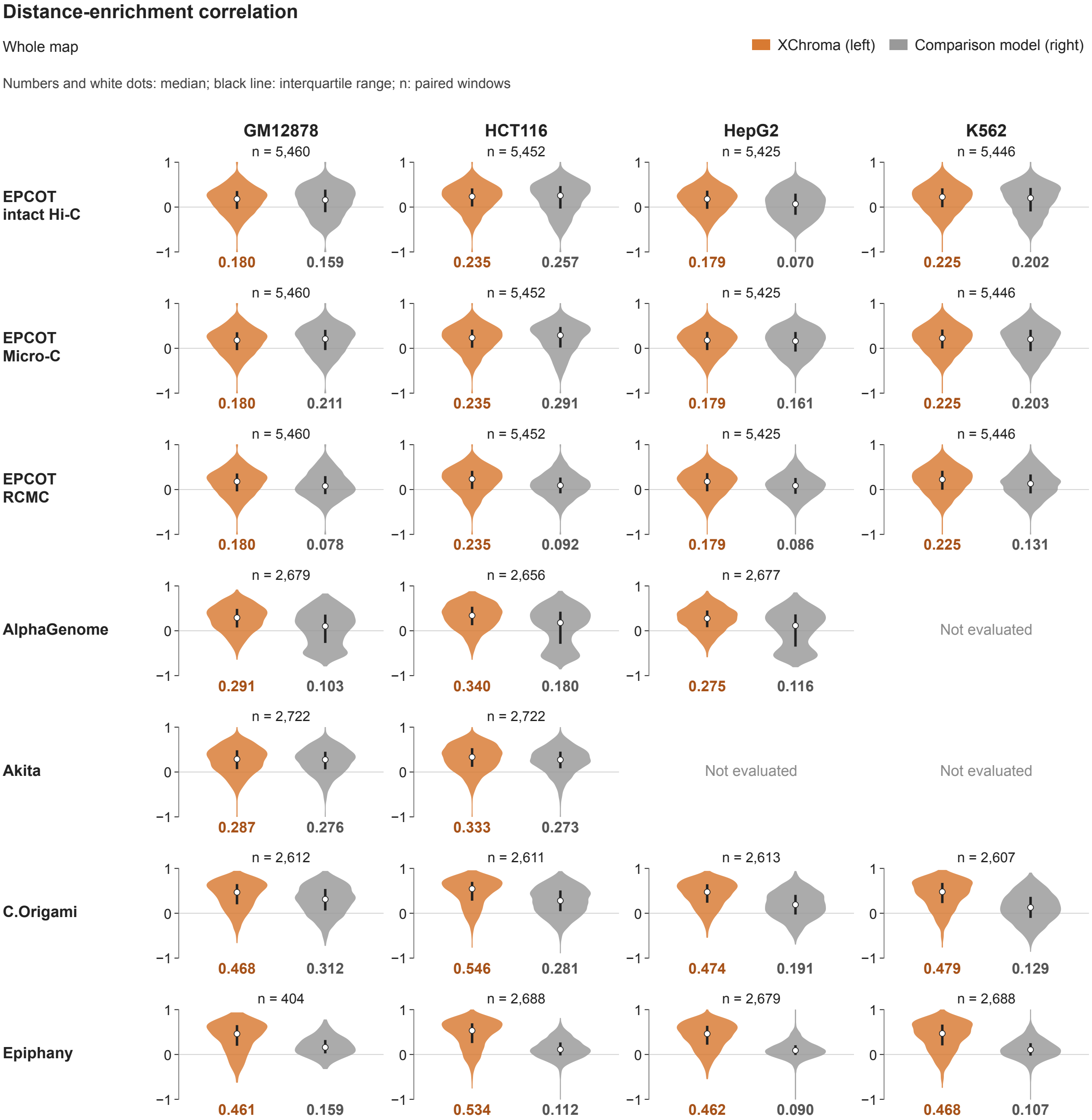

**Supplementary Figure 16 | Distance-enrichment correlation for whole maps. Whole map.** Distance-enrichment correlation. Rows identify comparison configurations and columns identify cell lines. Vertical orange and gray violins show XChroma (left) and the comparison model (right), respectively, restricted to windows with finite scores for both. White dots and printed numbers mark medians; black bars show the interquartile range; $n$ is the number of these paired windows. Each density is normalized to the same maximum width and spans the observed score range. Valid zero scores are retained. Each configuration compares the two models on a shared scoring grid and paired genomic windows. Higher scores indicate greater agreement.

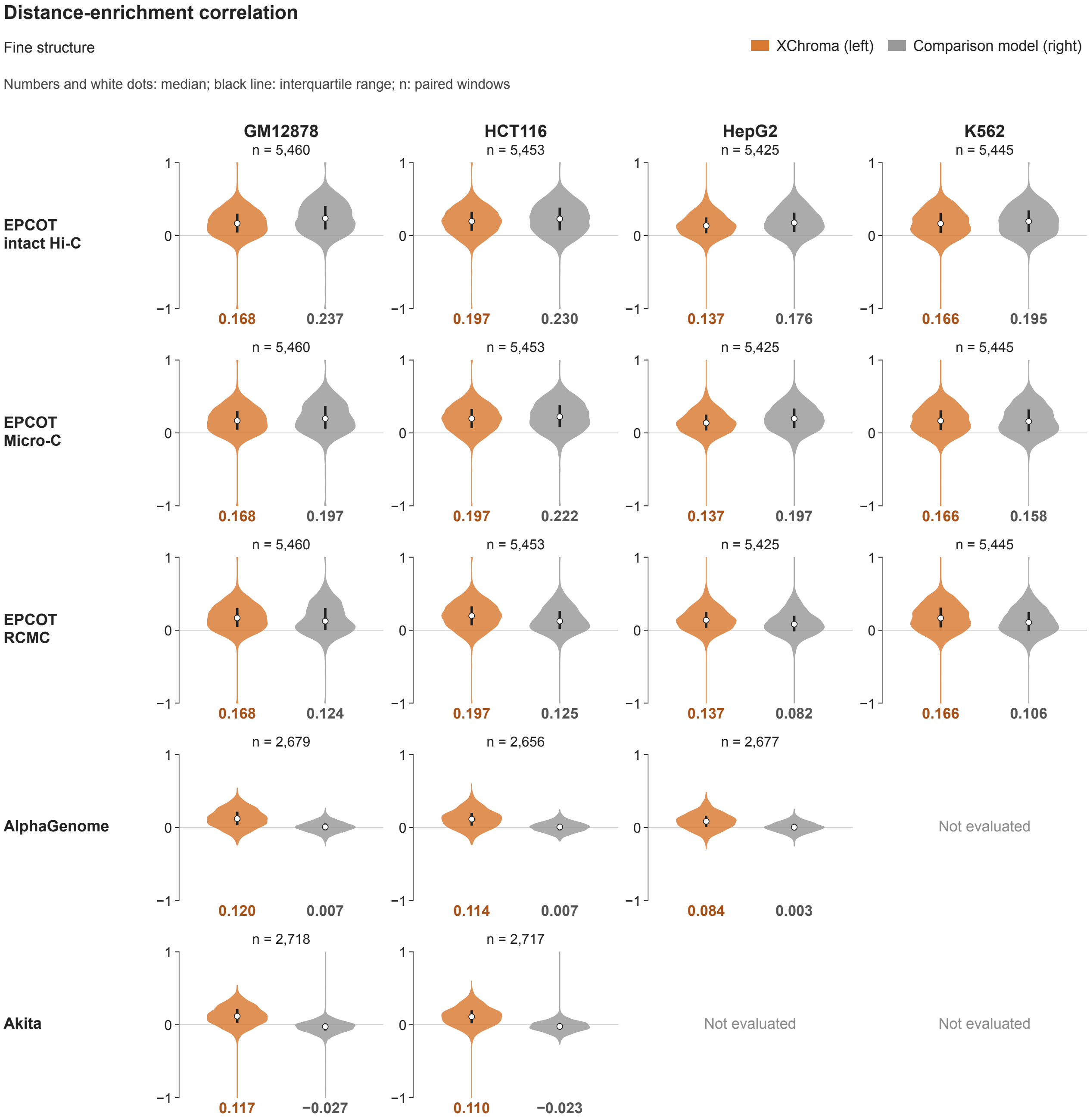

**Supplementary Figure 17 | Distance-enrichment correlation for fine structure. Fine structure (DoG-filtered maps).** Distance-enrichment correlation. Rows identify comparison configurations and columns identify cell lines. Vertical orange and gray violins show XChroma (left) and the comparison model (right), respectively, restricted to windows with finite scores for both. White dots and printed numbers mark medians; black bars show the interquartile range; $n$ is the number of these paired windows. Each density is normalized to the same maximum width and spans the observed score range. Valid zero scores are retained. Each configuration compares the two models on a shared scoring grid and paired genomic windows. Higher scores indicate greater agreement. The same DoG filter was applied to measurements and predictions, with a peak wavelength of 14.72 kb.

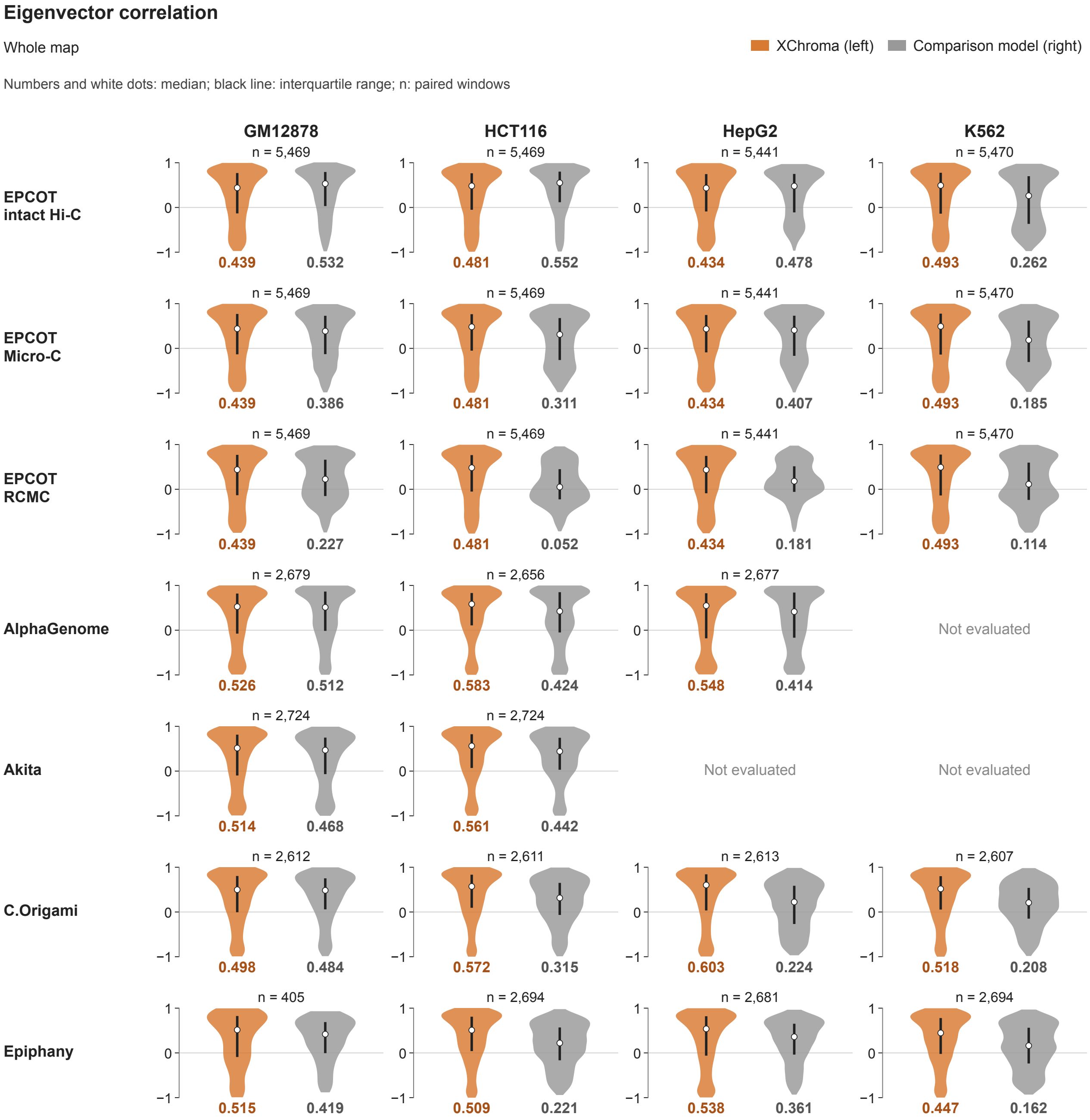

**Supplementary Figure 18 | Eigenvector correlation for whole maps. Whole map.** Eigenvector correlation. Rows identify comparison configurations and columns identify cell lines. Vertical orange and gray violins show XChroma (left) and the comparison model (right), respectively, restricted to windows with finite scores for both. White dots and printed numbers mark medians; black bars show the interquartile range; $n$ is the number of these paired windows. Each density is normalized to the same maximum width and spans the observed score range. Valid zero scores are retained. Each configuration compares the two models on a shared scoring grid and paired genomic windows. Higher scores indicate greater agreement. Eigenvector results are complete for all evaluated configuration–cell-line combinations; displayed values use the PCA calculation described in Supplementary Methods.

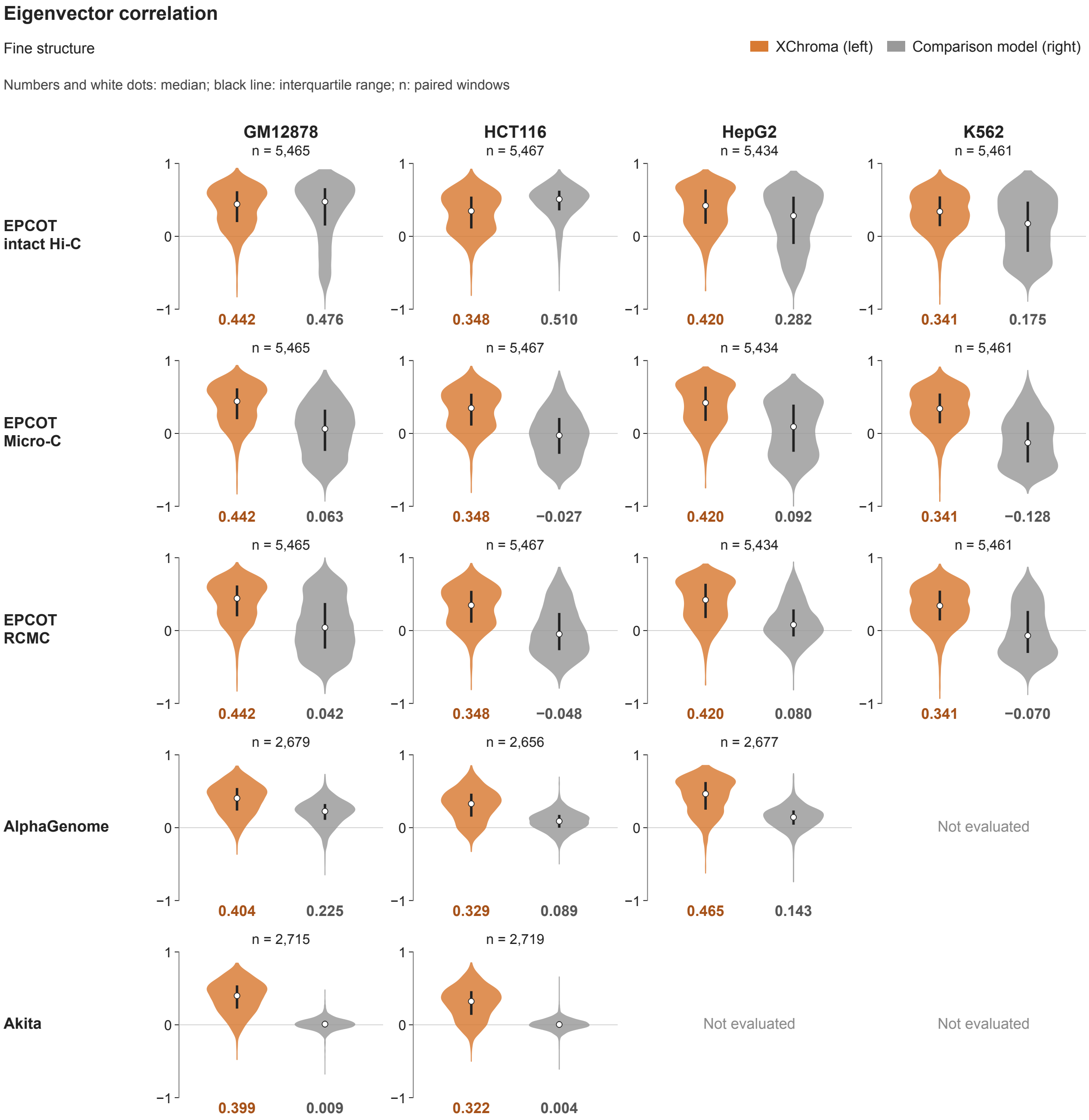

**Supplementary Figure 19 | Eigenvector correlation for fine structure. Fine structure (DoG-filtered maps).** Eigenvector correlation. Rows identify comparison configurations and columns identify cell lines. Vertical orange and gray violins show XChroma (left) and the comparison model (right), respectively, restricted to windows with finite scores for both. White dots and printed numbers mark medians; black bars show the interquartile range; $n$ is the number of these paired windows. Each density is normalized to the same maximum width and spans the observed score range. Valid zero scores are retained. Each configuration compares the two models on a shared scoring grid and paired genomic windows. Higher scores indicate greater agreement. Eigenvector results are complete for all evaluated configuration–cell-line combinations; displayed values use the PCA calculation described in Supplementary Methods. The same DoG filter was applied to measurements and predictions, with a peak wavelength of 14.72 kb.

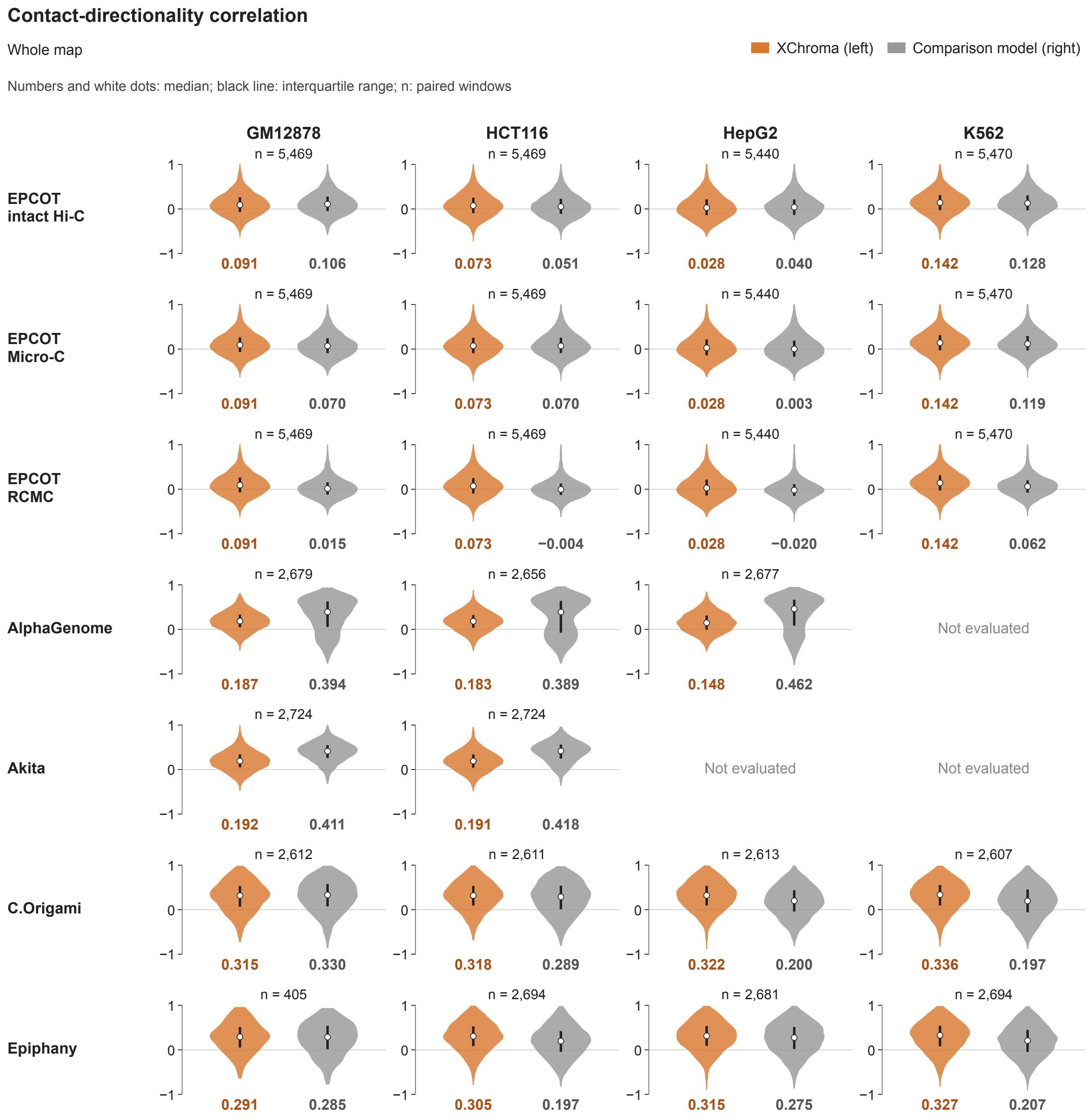

**Supplementary Figure 20 | Directionality correlation for whole maps. Whole map.**
Contact-directionality correlation. Rows identify comparison configurations and columns identify cell lines. Vertical orange and gray violins show XChroma (left) and the comparison model (right), respectively, restricted to windows with finite scores for both. White dots and printed numbers mark medians; black bars show the interquartile range; $n$ is the number of these paired windows. Each density is normalized to the same maximum width and spans the observed score range. Valid zero scores are retained. Each configuration compares the two models on a shared scoring grid and paired genomic windows. Higher scores indicate greater agreement.

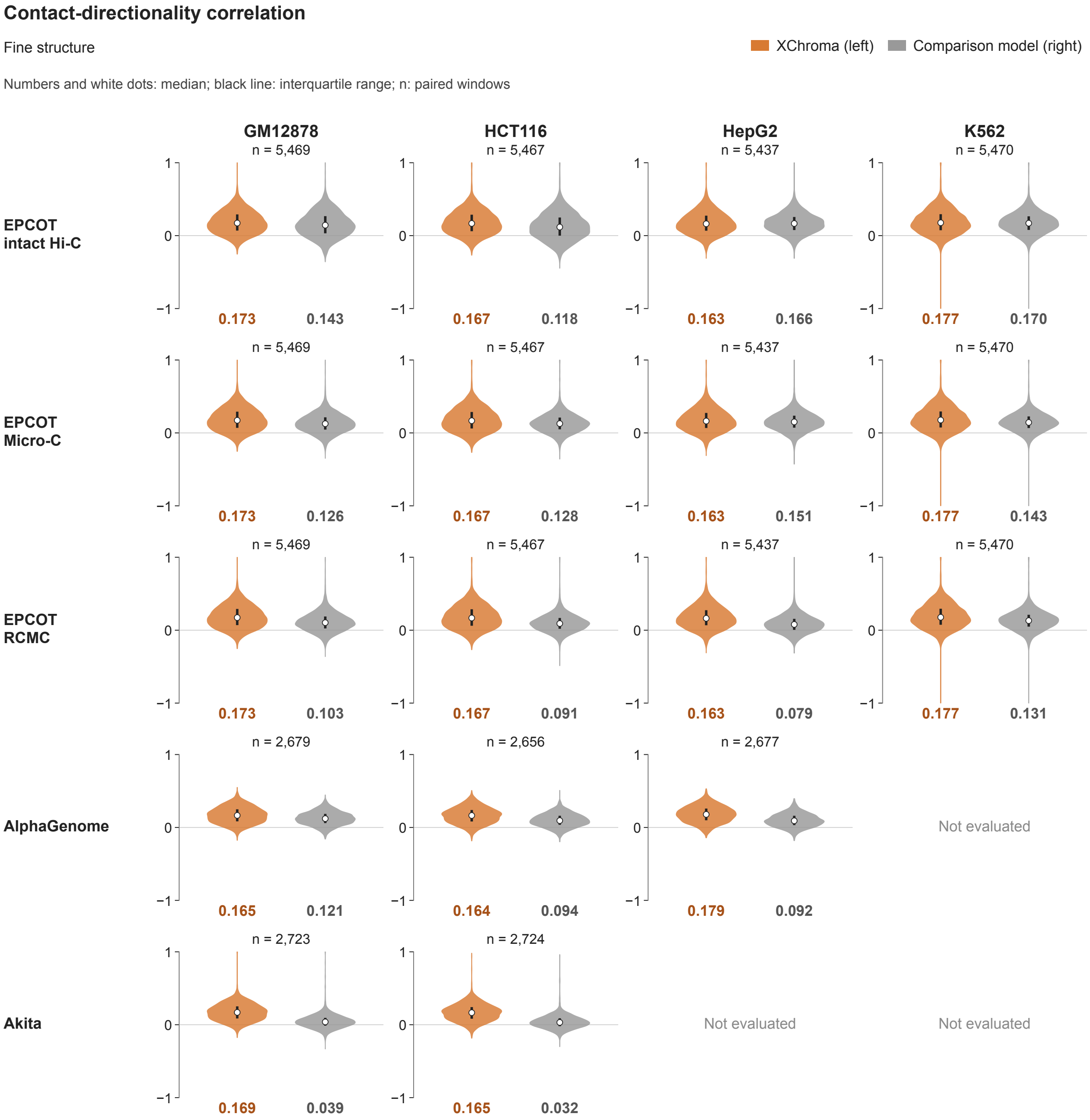

**Supplementary Figure 21 | Directionality correlation for fine structure. Fine structure (DoG-filtered maps).** Contact-directionality correlation. Rows identify comparison configurations and columns identify cell lines. Vertical orange and gray violins show XChroma (left) and the comparison model (right), respectively, restricted to windows with finite scores for both. White dots and printed numbers mark medians; black bars show the interquartile range; $n$ is the number of these paired windows. Each density is normalized to the same maximum width and spans the observed score range. Valid zero scores are retained. Each configuration compares the two models on a shared scoring grid and paired genomic windows. Higher scores indicate greater agreement. The same DoG filter was applied to measurements and predictions, with a peak wavelength of 14.72 kb.

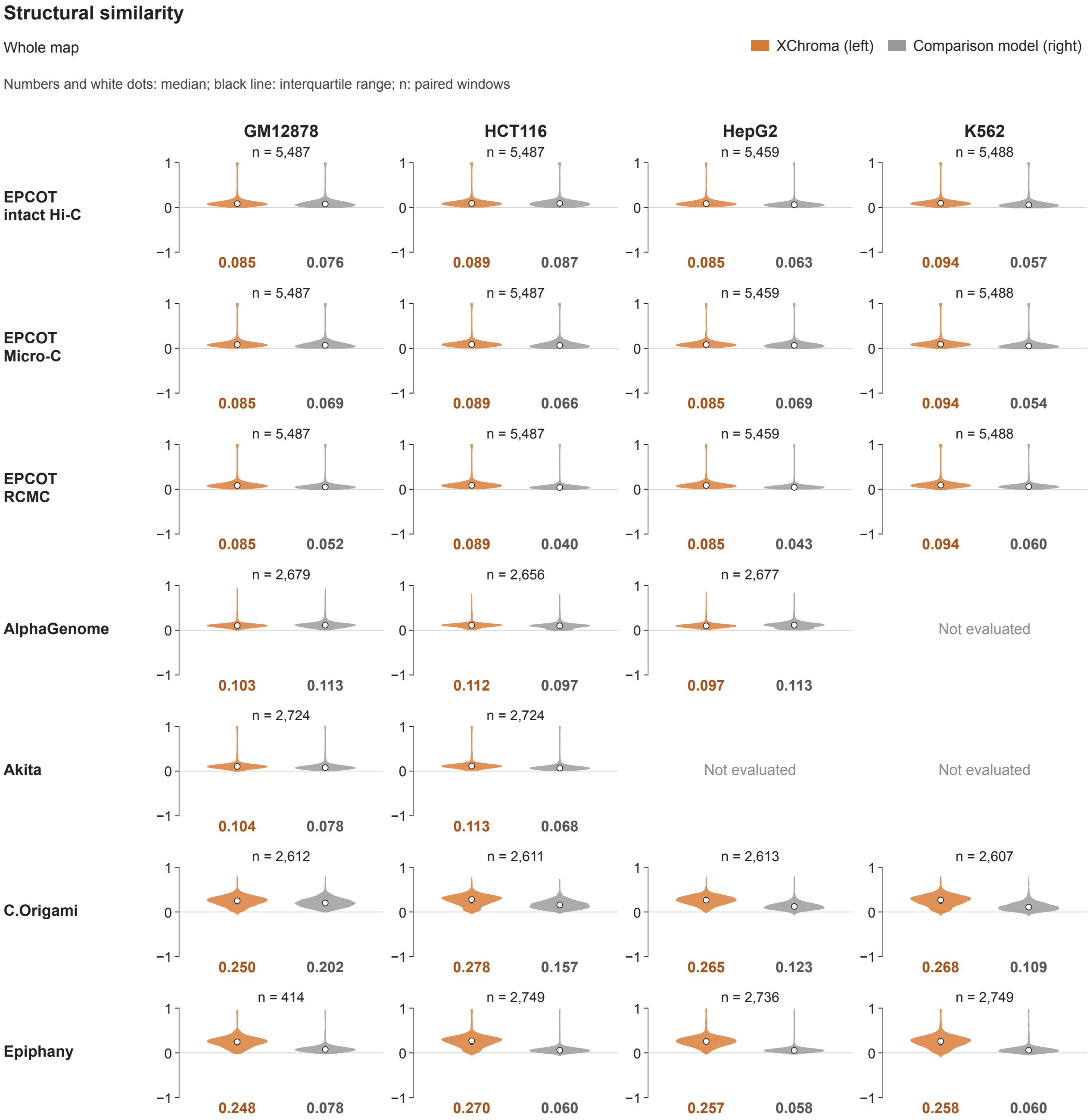

**Supplementary Figure 22 | Structural similarity for whole maps. Whole map.** Structural similarity (SSIM). Rows identify comparison configurations and columns identify cell lines. Vertical orange and gray violins show XChroma (left) and the comparison model (right), respectively, restricted to windows with finite scores for both. White dots and printed numbers mark medians; black bars show the interquartile range; $n$ is the number of these paired windows. Each density is normalized to the same maximum width and spans the observed score range. Valid zero scores are retained. Each configuration compares the two models on a shared scoring grid and paired genomic windows. Higher scores indicate greater agreement.

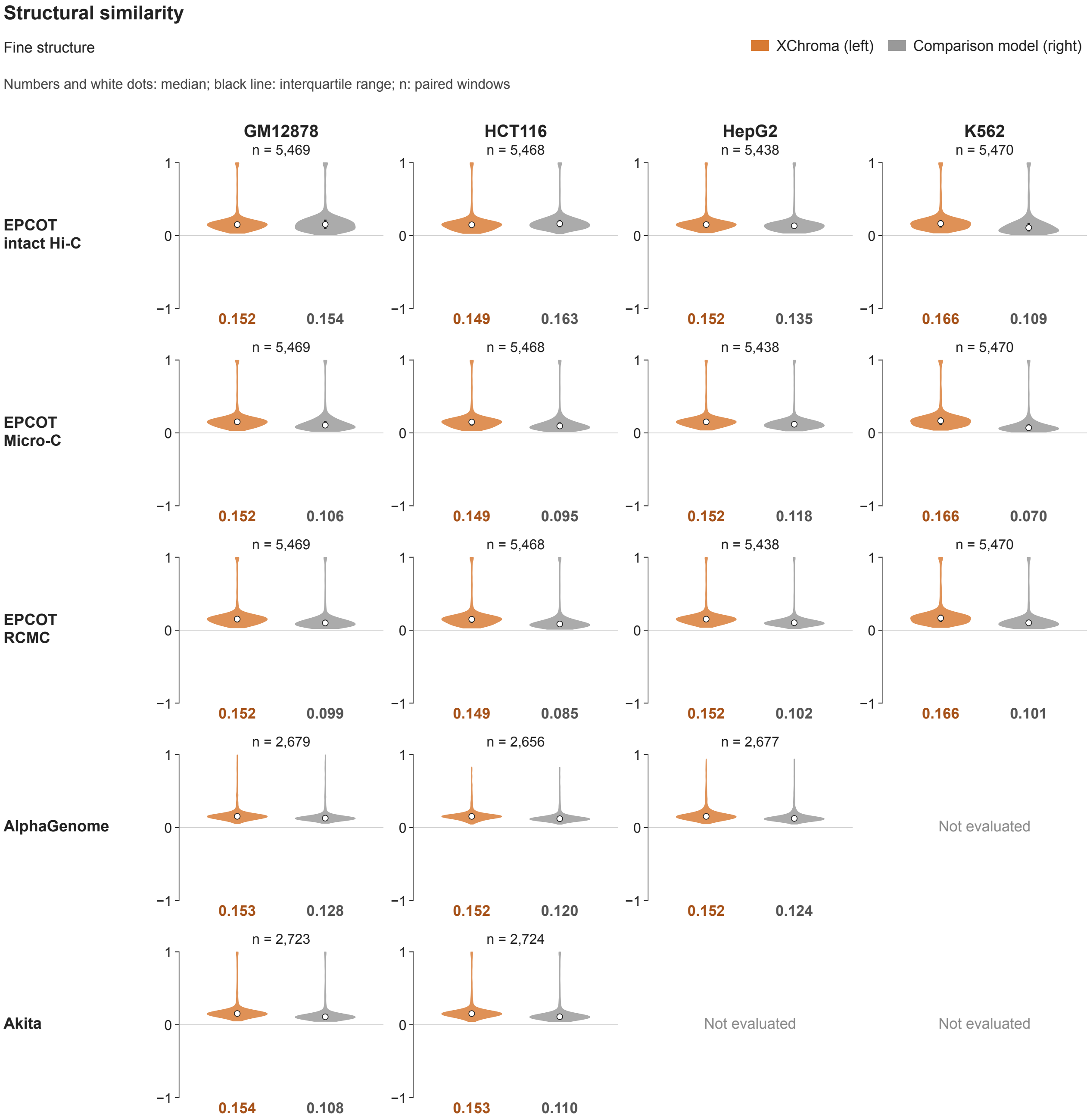

**Supplementary Figure 23 | Structural similarity for fine structure. Fine structure (DoG-filtered maps).** Structural similarity (SSIM) after DoG filtering. Rows identify comparison configurations and columns identify cell lines. Orange and gray violins show XChroma and the comparison model, respectively, using windows with finite scores for both. White dots and printed numbers give medians; black bars show interquartile ranges; $n$ gives the number of paired windows. Each density spans the observed score range, including valid zeros. Measurements and predictions receive the same DoG filter, with a peak wavelength of 14.72 kb. Within each paired comparison, the measured map supplies the SSIM dynamic range. Higher SSIM indicates greater structural agreement. C.Origami and Epiphany were evaluated on whole maps at 10-kb resolution.

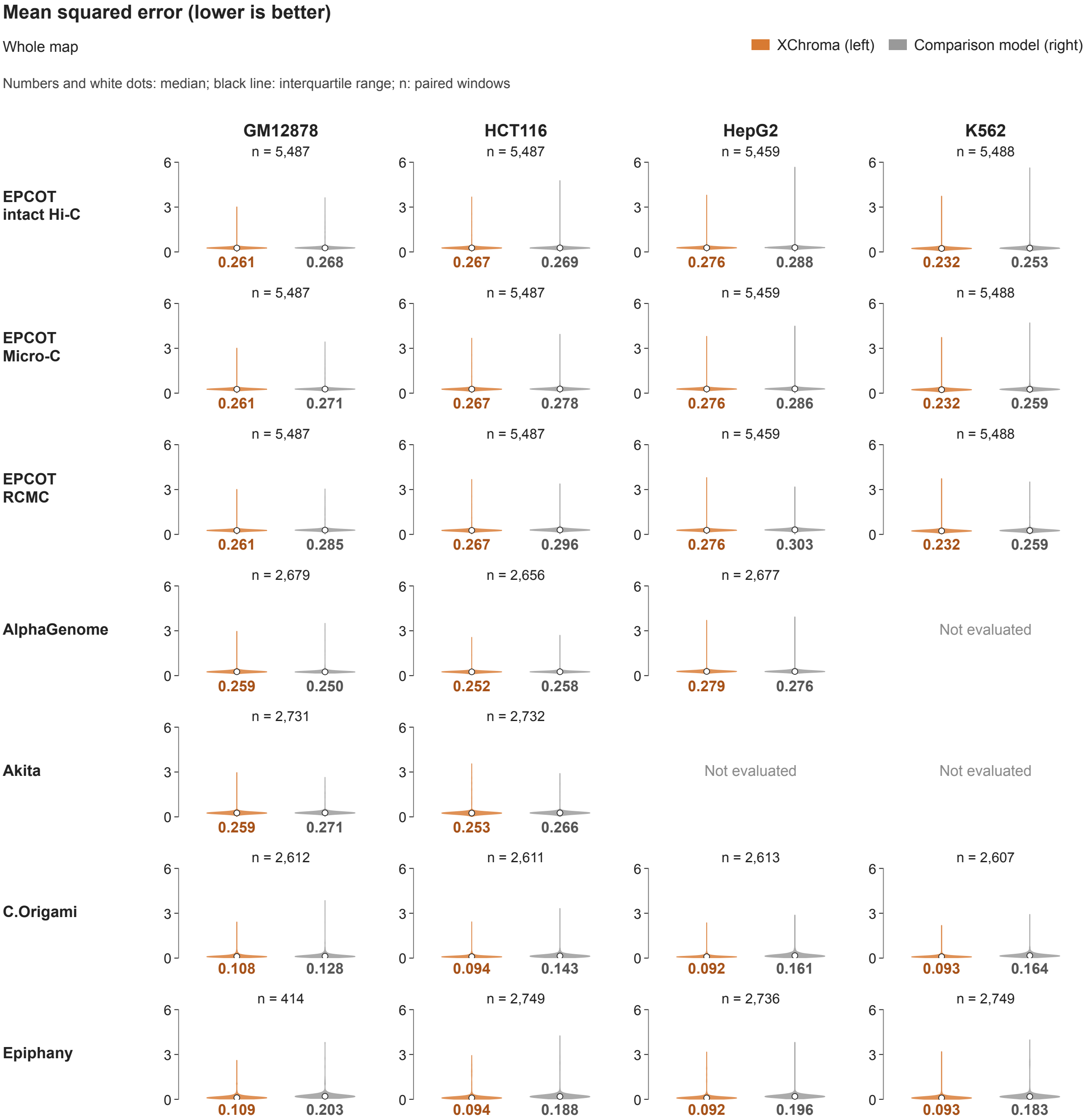

**Supplementary Figure 24 | Mean squared error of whole contact maps. Whole map.** Mean squared error (MSE); lower values indicate smaller error. Rows identify comparison configurations and columns identify cell lines. Vertical orange and gray violins show XChroma (left) and the comparison model (right), respectively, restricted to windows with finite scores for both. White dots and printed numbers mark medians; black bars show the interquartile range; $n$ is the number of these paired windows. Each density is normalized to the same maximum width and spans the observed score range. Valid zero scores are retained. Each configuration compares the two models on a shared scoring grid and paired genomic windows.

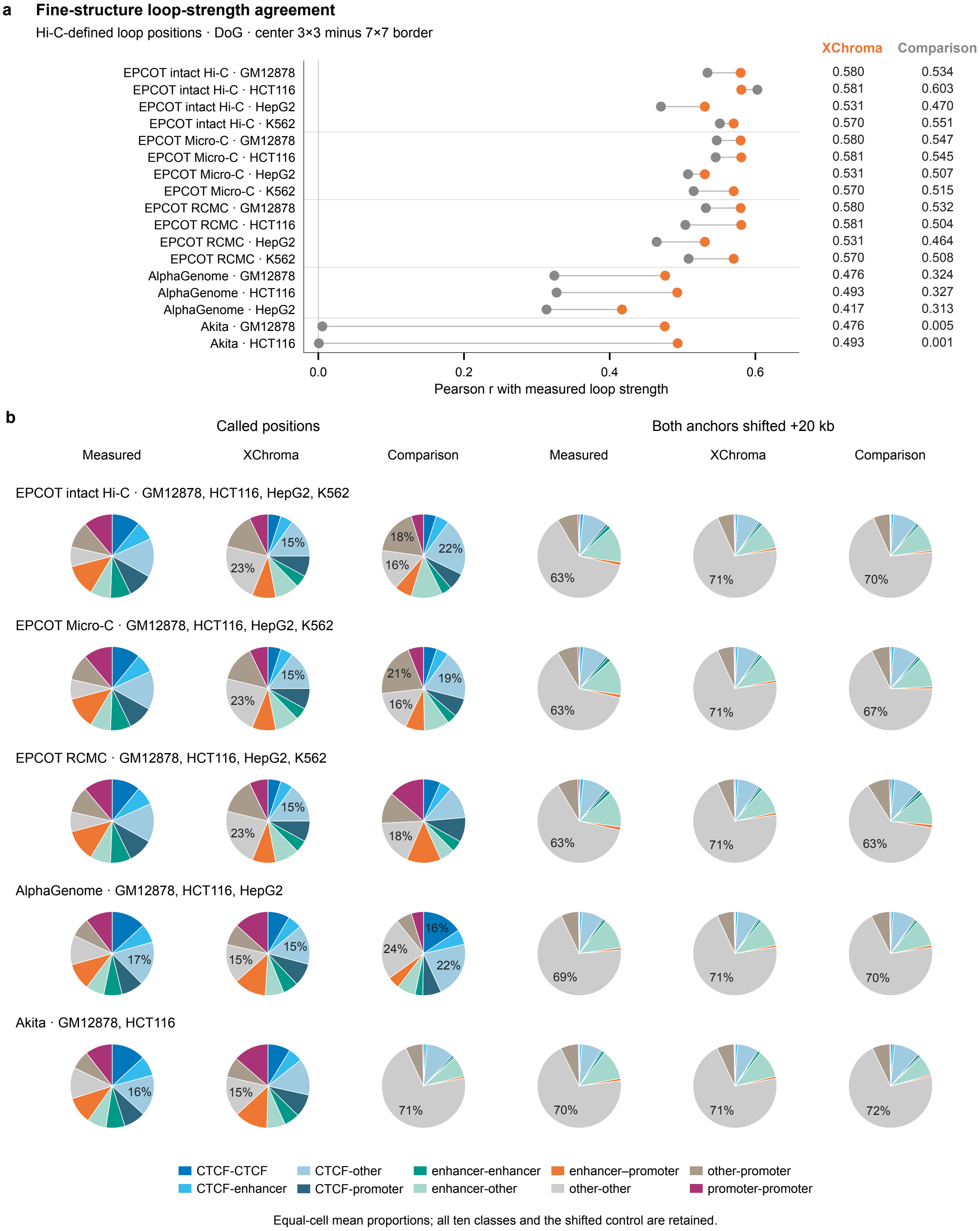

**Supplementary Figure 25 | Loop-strength agreement and anchor composition.** **a**, Pearson correlation between measured Hi-C[135] and predicted loop strengths after difference-of-Gaussians (DoG) filtering, across 17 configuration–cell-line comparisons. At shared measured-map loop positions, strength is the mean of the central $3 \times 3$ patch minus the mean of the surrounding $7 \times 7$ border. Orange and gray points denote XChroma and the comparison model, respectively; the corresponding Pearson values are shown on the right. **b**, Regulatory composition of called loops and loops with both anchors shifted by 20 kb. SCREEN cCRE annotations define ten unordered anchor classes (Methods). Each slice is the mean proportion across four cell lines for each EPCOT head, three for AlphaGenome, and two for Akita, with equal cell weights. Percentages are labeled for slices of at least 15%; all classes are retained. Comparison-specific grids, calls, and sample sizes are described in Methods.

#### Measured-reference depth and prediction in mESCs

Benchmark scores depend on the quality of the measured reference as well as on prediction accuracy. We therefore first evaluate the same XChroma predictions against full-depth and downsampled Hi-C measurements. A separate comparison in mESCs assesses prediction accuracy within XChroma's training cell type, using genomic regions excluded from its training. Representative maps then illustrate the structures recovered by XChroma and the comparison models.

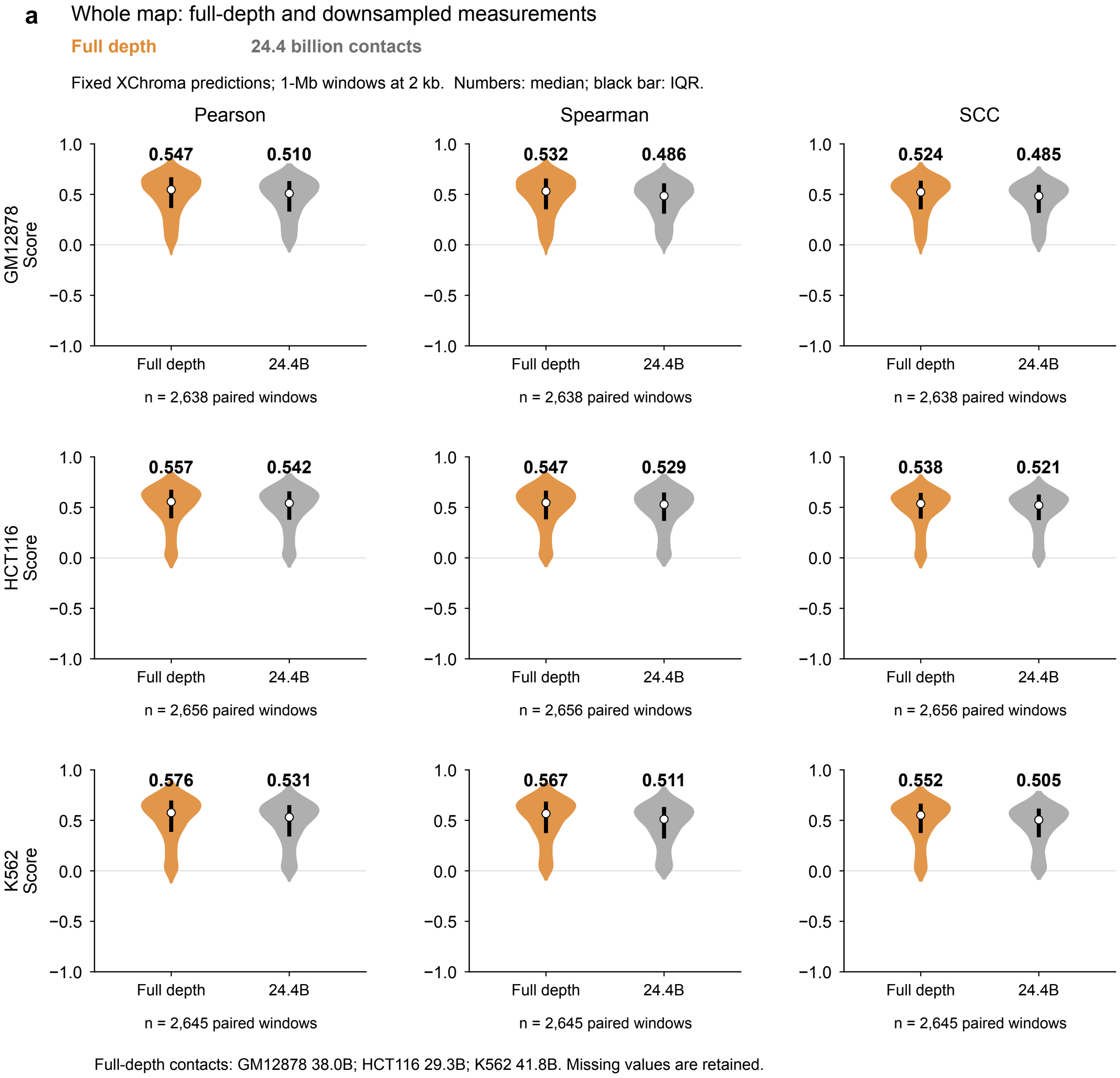

**Supplementary Figure 26 | Effect of measurement depth on whole-map agreement. a**, The same XChroma predictions were scored against full-depth ENCODE Hi-C and measurements downsampled to approximately 24.4 billion contacts in GM12878, HCT116, and K562. Full-depth measurements contain approximately 38.0, 29.3, and 41.8 billion contacts, respectively. Vertical violins show whole-map Pearson, Spearman, and HiCRep SCC scores on 1-Mb windows at 2-kb resolution. Orange denotes full-depth measurements and gray denotes downsampled measurements. Numbers and white dots mark medians; black bars give the interquartile range. Densities span the observed range. There are 2,638, 2,656, and 2,645 windows with finite scores at both depths in GM12878, HCT116, and K562, respectively. Predictions and DNA and accessibility inputs are fixed across depths.

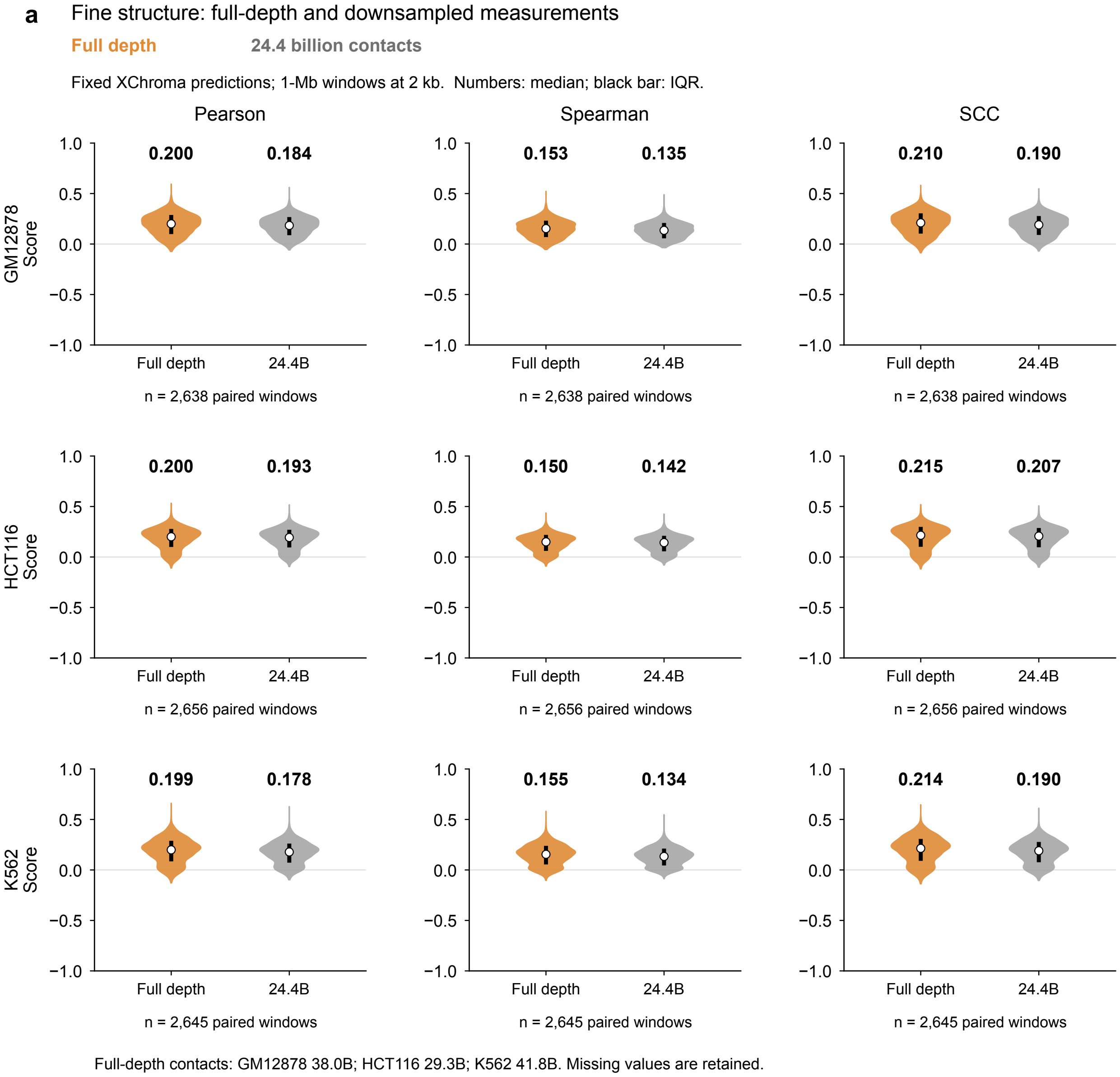

**Supplementary Figure 27 | Effect of measurement depth on fine-structure agreement. a**, Pearson, Spearman, and HiCRep SCC for DoG-filtered fine-structure maps on the same full-depth and downsampled Hi-C windows as in Supplementary Figure 26. Orange and gray denote full-depth and downsampled measurements, respectively. Vertical violins show finite paired-window distributions; white dots and numbers give medians, and black bars give interquartile ranges. Scores retain missing values during loading, and a window enters each comparison only when its score is finite at both depths.

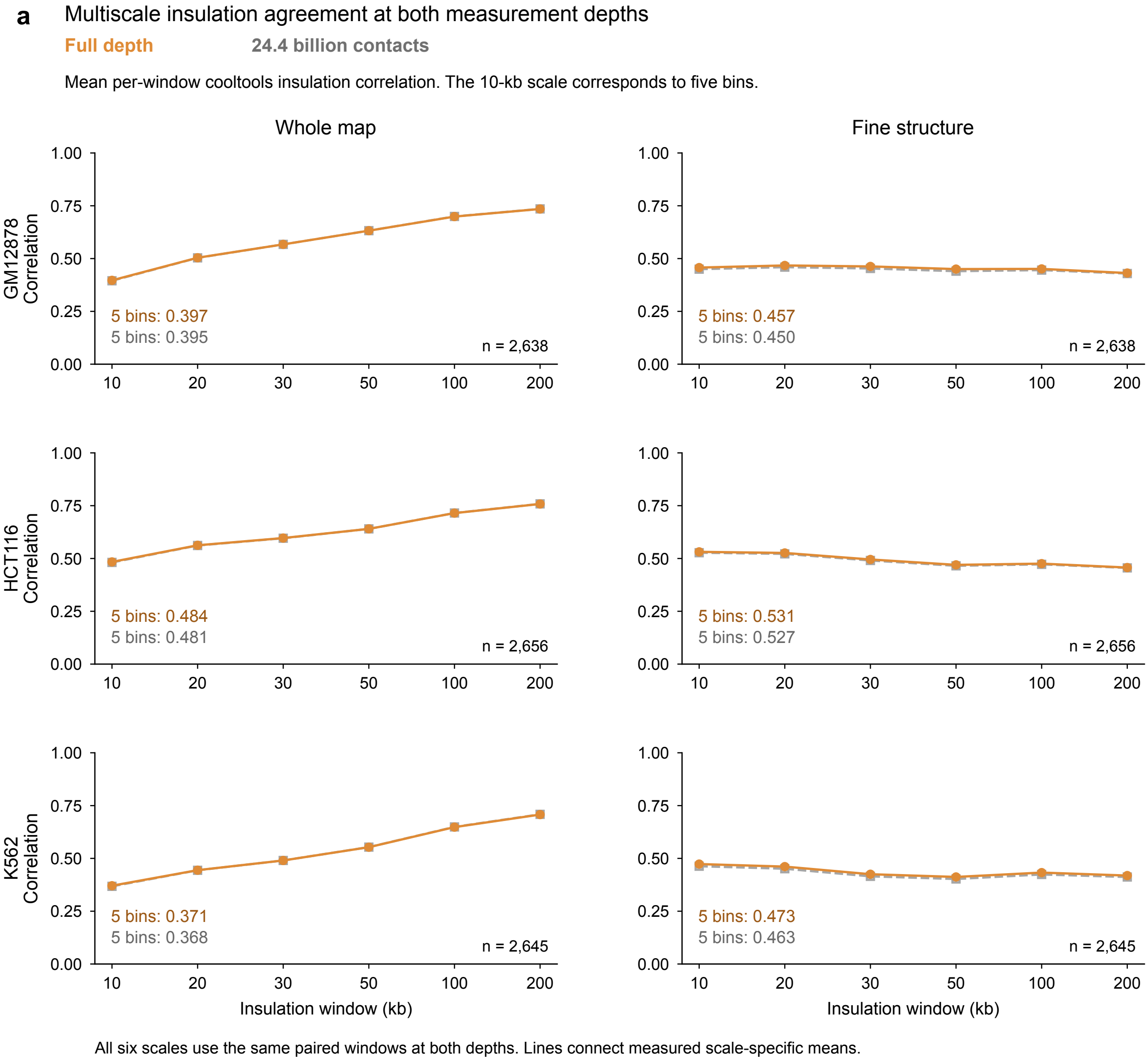

**Supplementary Figure 28 | Effect of measurement depth on multiscale insulation agreement. a**, Mean per-window cooltools insulation correlations at window sizes of 10, 20, 30, 50, 100, and 200 kb, for whole maps and DoG-filtered fine structure. Each cell line retains the paired full-depth and downsampled cohort in Supplementary Figures 26 and 27. The 10-kb window corresponds to five bins on the 2-kb grid; the two numerical labels give this value at full and downsampled depth. Lines connect the scale-specific means.

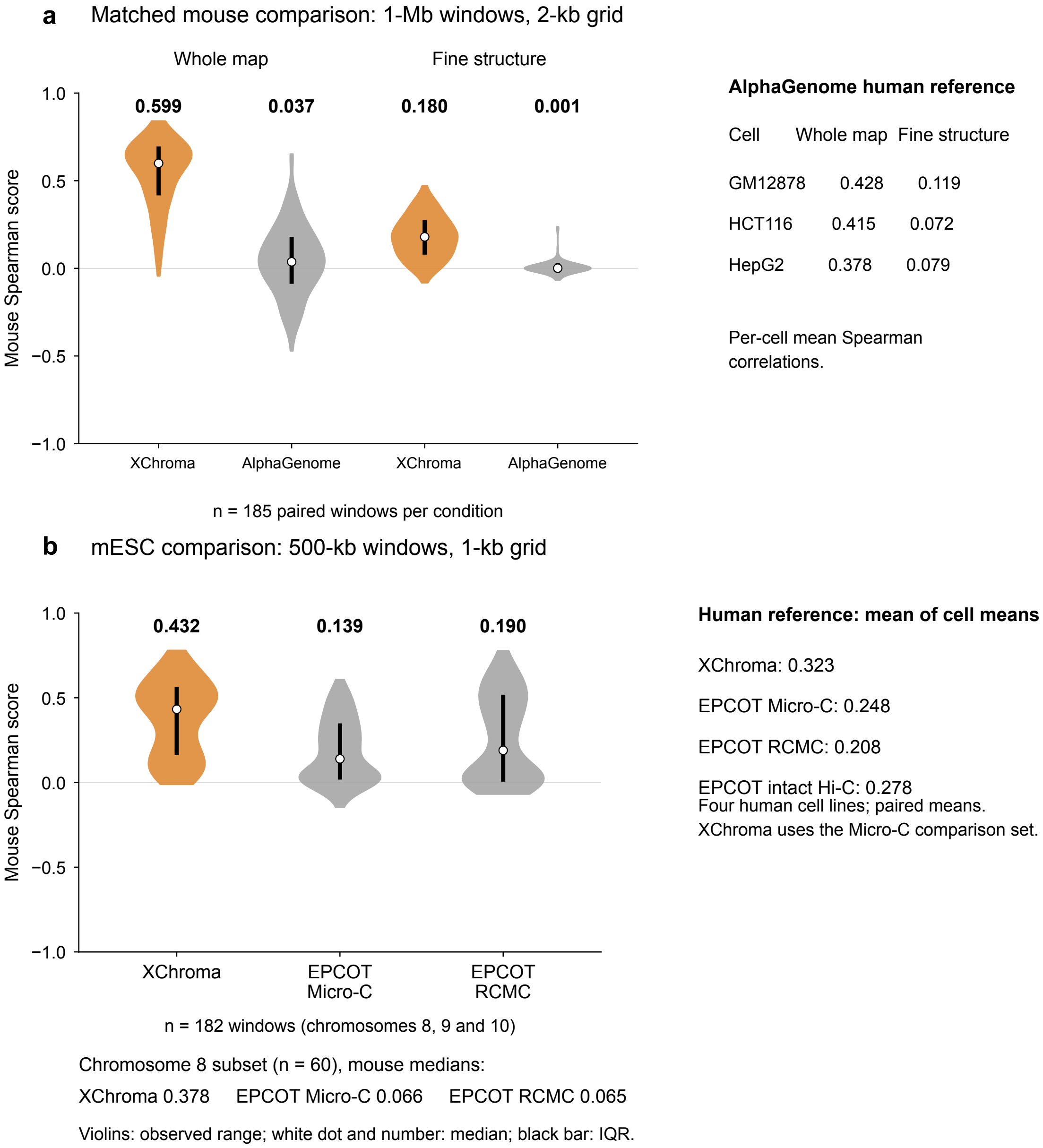

**AlphaGenome human reference**

| Cell | Whole map | Fine structure |
| --- | --- | --- |
| GM12878 | 0.428 | 0.119 |
| HCT116 | 0.415 | 0.072 |
| HepG2 | 0.378 | 0.079 |

Per-cell mean Spearman correlations.

**Supplementary Figure 29 | Prediction accuracy in the training cell type.** Vertical violins show per-window mouse Spearman scores; numerical labels and white dots give medians and black bars give the interquartile range. **a**, XChroma and AlphaGenome Spearman distributions on the same 185 mouse windows at 2 kb over 1 Mb, shown separately for whole maps and DoG-filtered fine structure. XChroma medians are 0.5993 and 0.1797, compared with 0.0374 and 0.0010 for AlphaGenome. The original AlphaGenome per-cell human means are shown separately as references. **b**, XChroma and the Micro-C and RCMC outputs of the mouse-adapted EPCOT model at 1 kb over 500-kb windows on mESC chromosomes 8, 9, and 10 (182 windows). Mouse medians are 0.432, 0.139, and 0.190 for XChroma, EPCOT Micro-C, and EPCOT RCMC, respectively. The chromosome 8 subset contains 60 windows. The human reference gives an unweighted mean of the four cell-line means from the current paired benchmark; XChroma uses the EPCOT Micro-C comparison set. The mouse chromosomes were excluded from XChroma training-window sampling. The mouse EPCOT Micro-C head was trained genome-wide, whereas its RCMC head was trained on four capture loci, with a fifth locus reserved for testing; all 182 evaluation windows are annotated as non-overlapping with those capture loci. Each panel pairs XChroma with the indicated model on the same mouse windows and scoring grid.

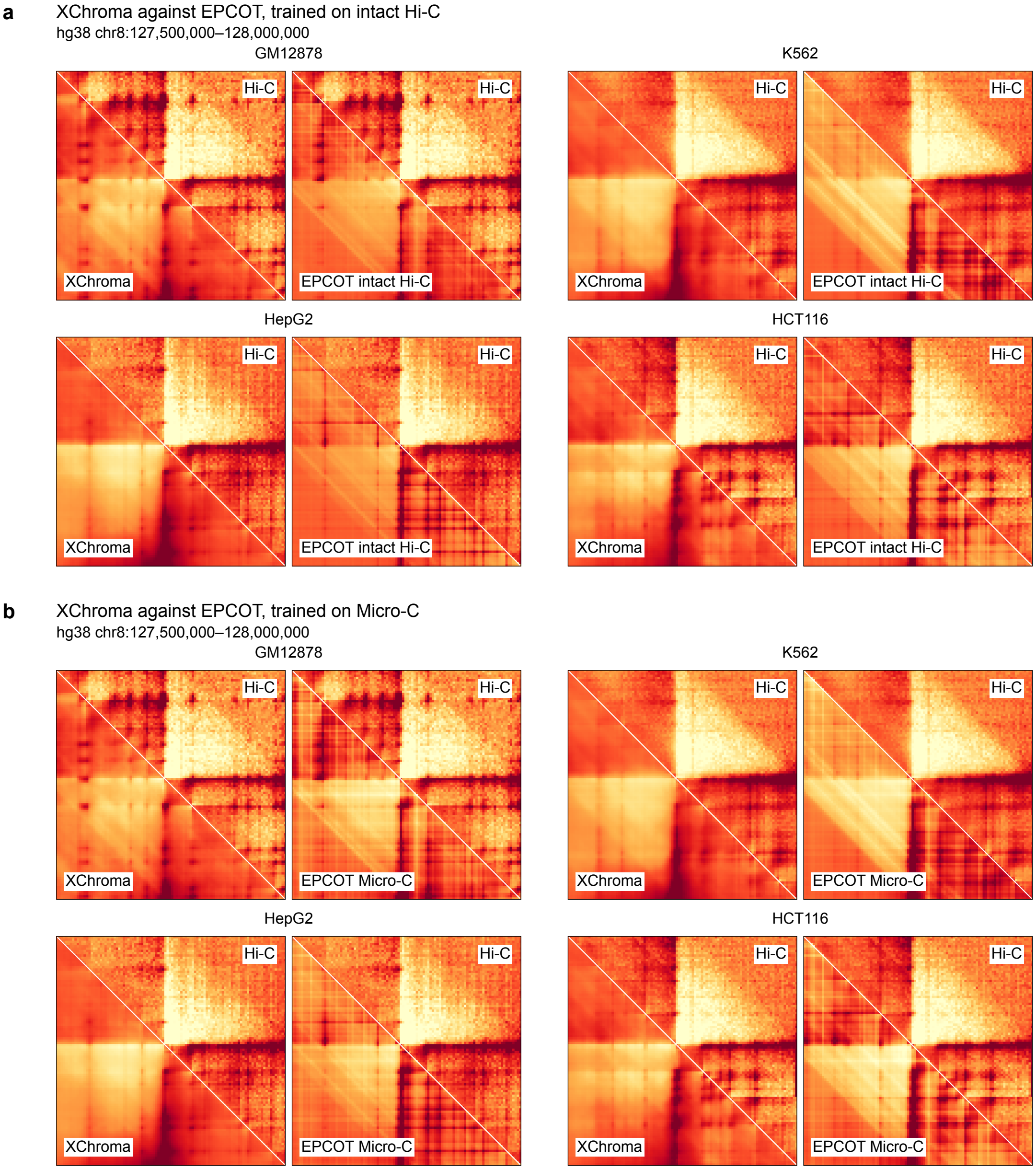

**Supplementary Figure 30 | XChroma and EPCOT intact Hi-C and Micro-C maps at *MYC*.** Each square combines measured Hi-C in the upper-right triangle with a prediction in the lower-left triangle. XChroma is on the left of each pair and the indicated comparison model on the right. The two squares share a color scale set by the 2nd and 98th percentiles of their pooled displayed values. Maps are aggregated to the display grids specified for each model comparison. **a,b**, EPCOT intact Hi-C and Micro-C comparisons at *MYC*, GRCh38 chr8:127.50–128.00 Mb, displayed at 5 kb. EPCOT's human intact Hi-C output was trained on the evaluated cell types, so it is an in-domain comparator. Genome-wide quantitative comparisons are in Supplementary Figures 6–24.

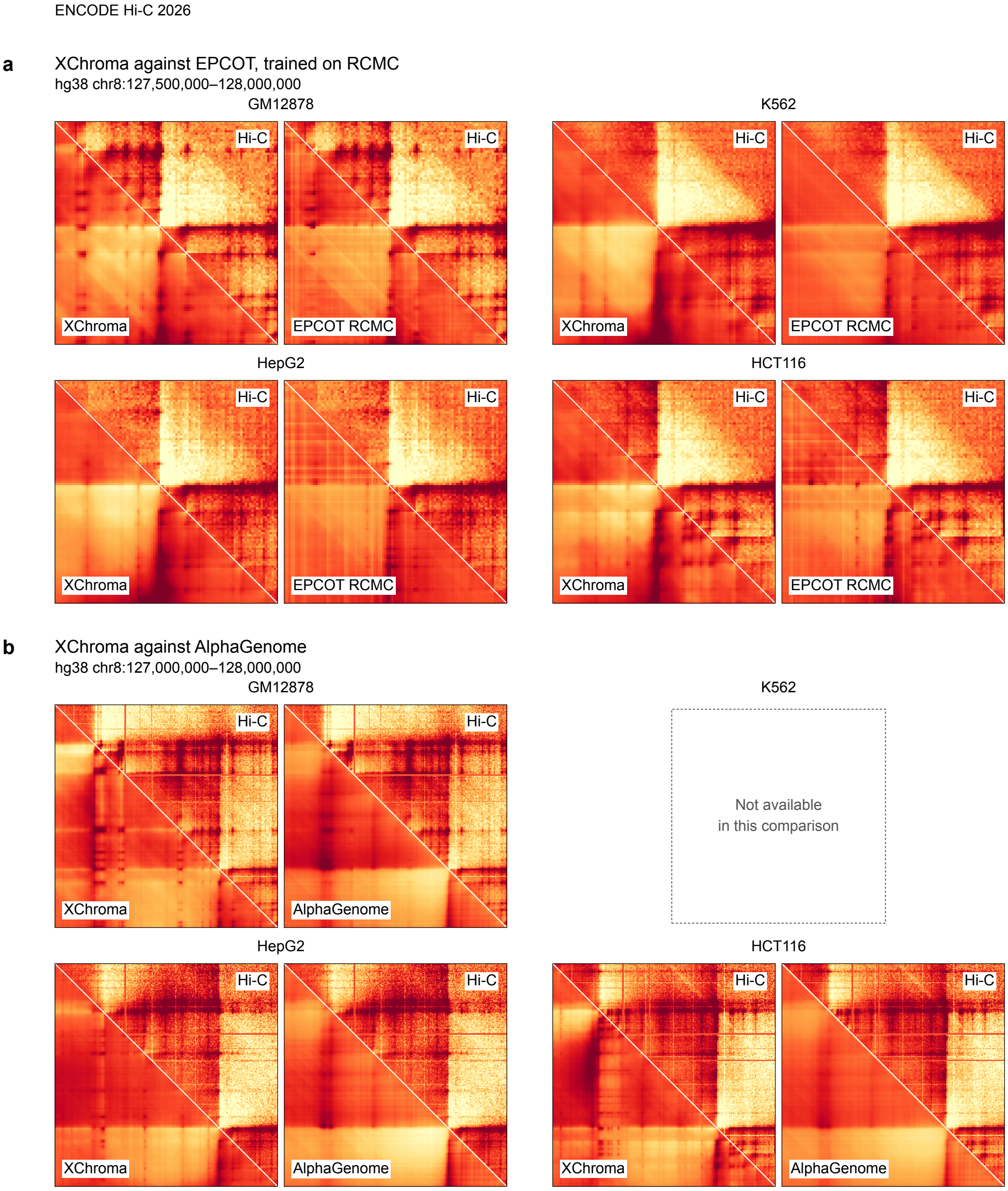

**Supplementary Figure 31 | XChroma, EPCOT RCMC, and AlphaGenome maps at *MYC*. a**, EPCOT RCMC at *MYC*, GRCh38 chr8:127.50–128.00 Mb, displayed at 5 kb. **b**, AlphaGenome at *MYC*, GRCh38 chr8:127.00–128.00 Mb, displayed at 4 kb. AlphaGenome comparisons are available for GM12878, HCT116, and HepG2. Each square pairs measured ENCODE Hi-C in the upper-right triangle with a prediction in the lower-left triangle. Within each cell-line pair, XChroma is on the left and the comparator on the right, with shared color limits set by the pooled 2nd and 98th percentiles.

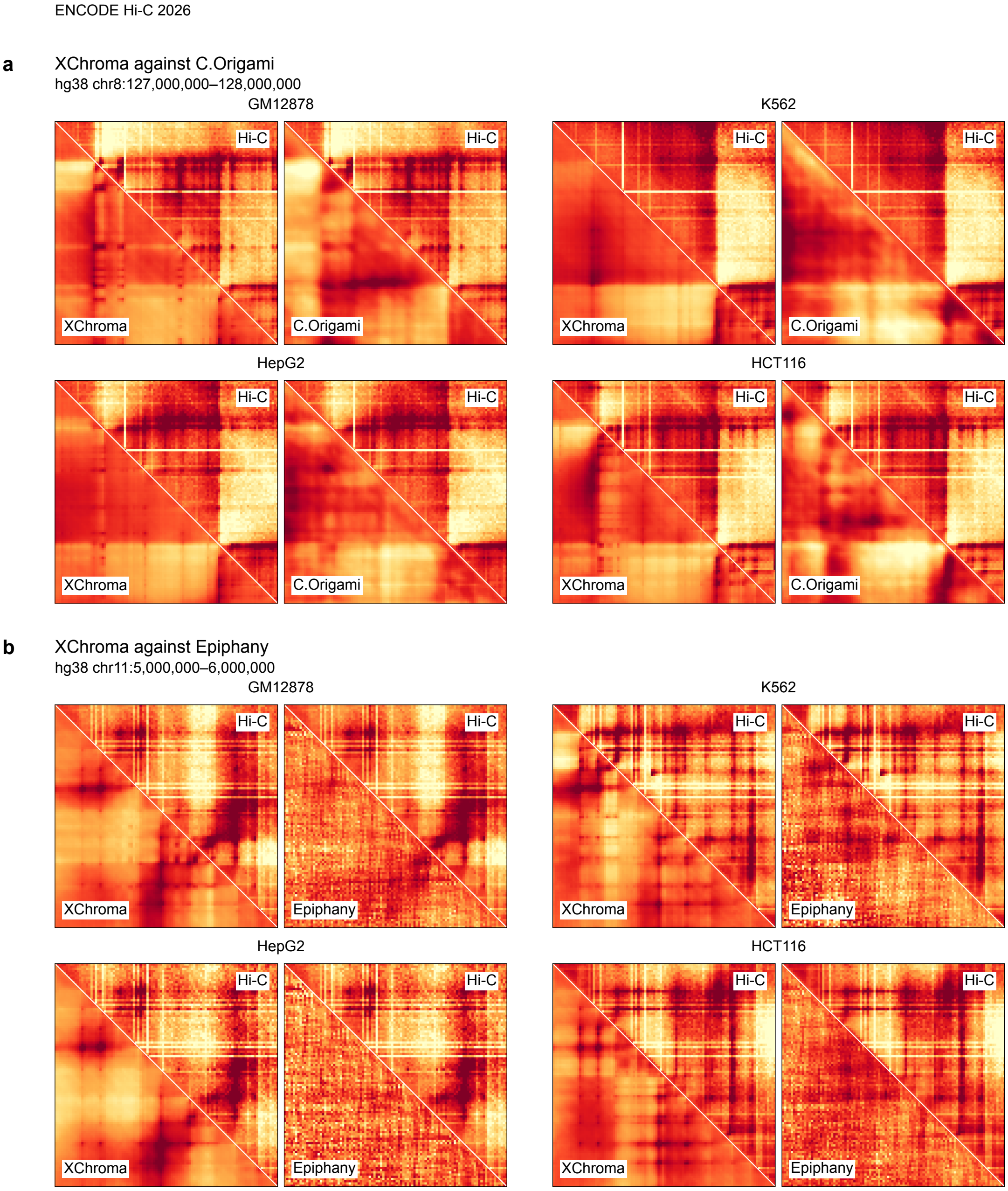

**Supplementary Figure 32 | XChroma, C.Origami, and Epiphany maps at *MYC* and *HBB*. a**, C.Origami at *MYC*, GRCh38 chr8:127.00–128.00 Mb, displayed at 10 kb. **b**, Epiphany at *HBB*, GRCh38 chr11:5.00–6.00 Mb, displayed at 10 kb. The Epiphany example lies on chromosome 11, one of the chromosomes excluded from its GM12878 training. Each square pairs measured ENCODE Hi-C in the upper-right triangle with a prediction in the lower-left triangle. Within each cell-line pair, XChroma is on the left and the comparator on the right, with shared color limits set by the pooled 2nd and 98th percentiles.

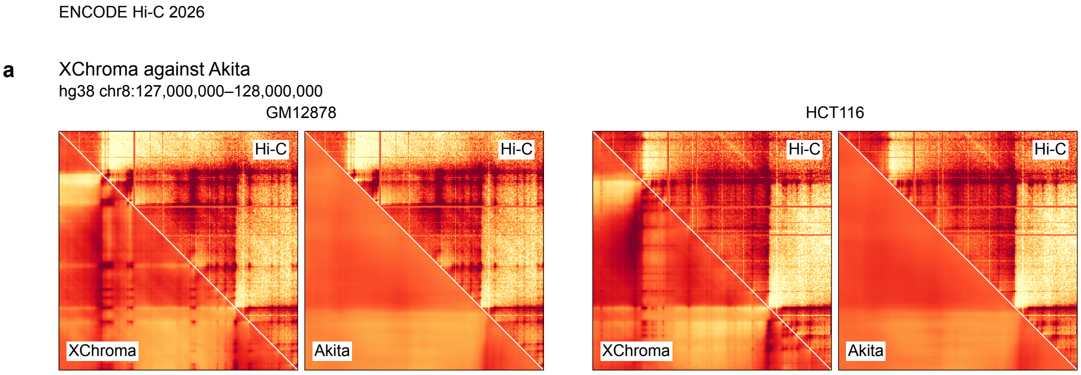

**Supplementary Figure 33 | XChroma and Akita maps at *MYC*. a**, Akita comparisons in GM12878 and HCT116 at *MYC*, GRCh38 chr8:127.00–128.00 Mb. Each $250 \times 250$ matrix is displayed on a 4-kb grid. Measured Hi-C occupies the upper-right triangle and the indicated prediction the lower-left triangle. The XChroma and Akita squares share the same measured pixels and color limits within each cell line; scales may differ between cell lines. Map values are log(O/E). The two evaluated cell lines are arranged side by side. The benchmark arrays are aggregated to the displayed 4-kb grid.

### Architecture and input ablations

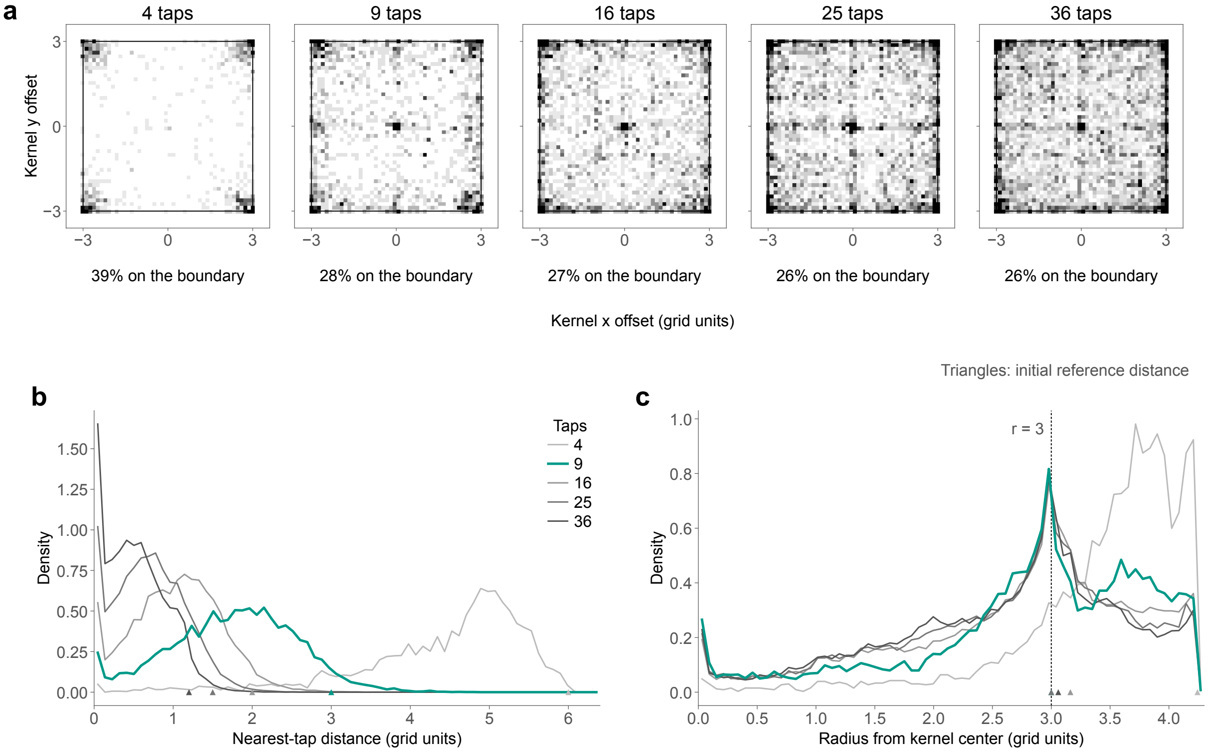

**Supplementary Figure 34 | Learned sampling patterns within the DCLS kernel.** Sampling positions from the five tap-count comparison checkpoints across 21 decoder blocks. The distributions show how training redistributes sampling within a fixed kernel support. **a**, Position densities for the first eight channels per block within the fixed $7 \times 7$ kernel support. Each setting uses its own 97th-percentile density limit; shading describes the spatial distribution within a setting. Percentages report taps on the support boundary. **b**, Nearest-neighbor distances between taps in the same channel, using all 64 channels per block. **c**, Radial distance from the kernel center for the same complete set. Distances are in kernel-grid units before dilation; triangles mark the initialization references. The dashed line at radius 3 marks the distance to the midpoint of a support edge; corner positions can reach $3\sqrt{2}$. For nine taps, the median nearest-neighbor distance was 1.81, compared with the initialization spacing of 3. The reduced spacing shows that the trained sampling positions depart from a regular grid.

The CNN, ConvNeXt, and DCLS decoder comparison at a matched training step is shown in Fig. 1c. Supplementary Figure 34 describes the learned sampling patterns in the earlier tap-count cohort; the comparisons below assess decoder architecture, accessibility-input depth, and C.Origami retraining on the mESC contact dataset.

#### Systematic comparisons of architecture and training data

At 16,000 optimization steps, the 21-block, nine-tap DCLS reference reached a median Pearson correlation of 0.5034, compared with 0.3394–0.5041 across the tested alternatives. The plots compare scores at this common training budget and the steps needed to first reach a correlation of 0.500.

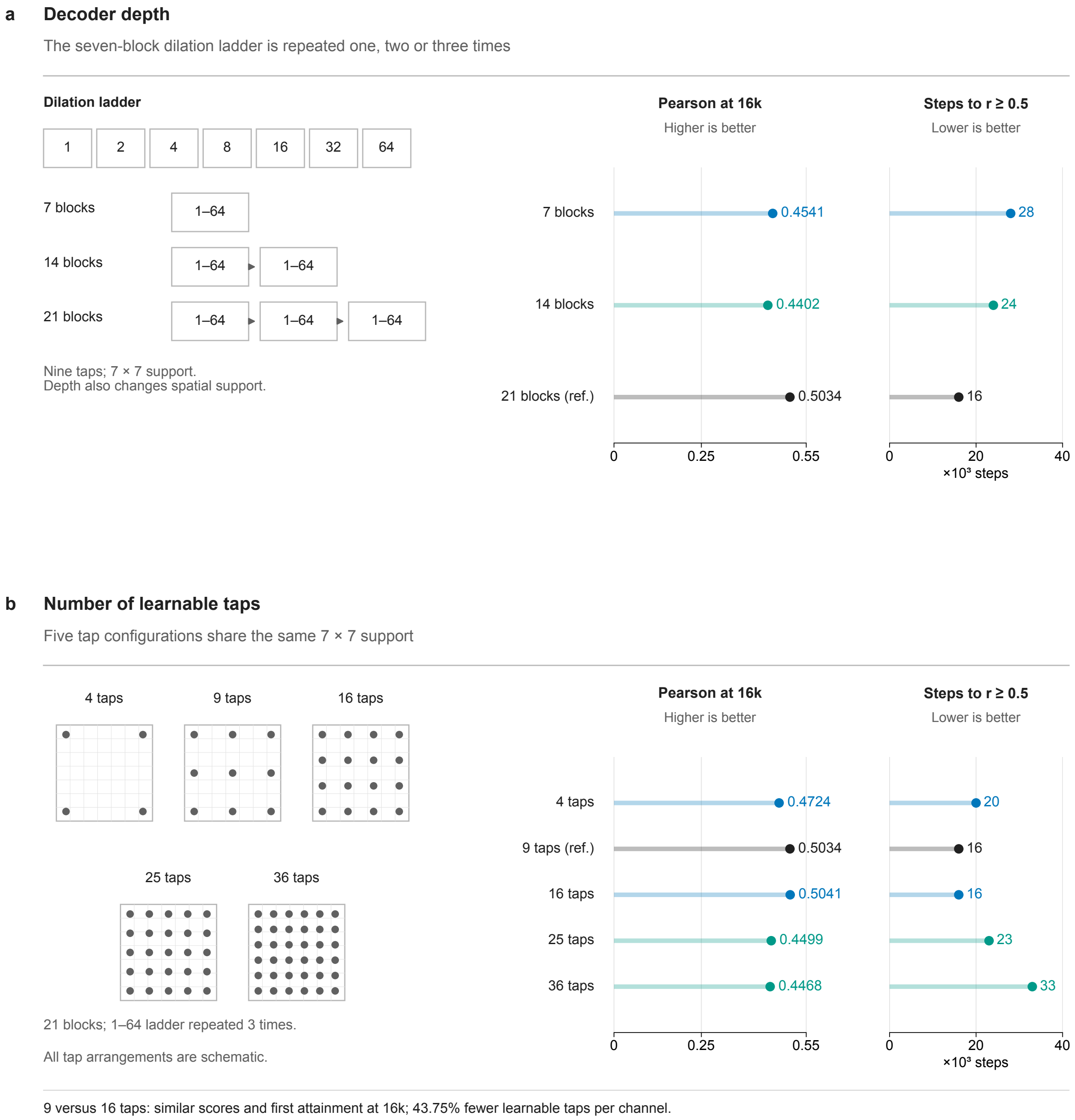

**Supplementary Figure 35 | Decoder-depth and sampling-density comparisons.** **a**, Decoder depth: the dilation ladder from 1 to 64 is repeated once, twice, or three times, giving 7, 14, or 21 blocks with nine DCLS taps per channel. Changing depth also changes the maximum spatial support. **b**, Sampling density: 4, 9, 16, 25, or 36 learnable taps per channel within the same $7 \times 7$ support and 21-block decoder. Tap positions are schematic. Nine taps use 43.75% fewer sampling points per channel than 16 taps; their scores at 16,000 steps were 0.5034 and 0.5041, respectively, and both first reached 0.500 at that recorded step. For each configuration, the left quantitative plot shows the median per-window Pearson correlation at 16,000 optimization steps, and the right plot shows the first recorded step at or above 0.500, in thousands. Scores use 1-Mb $\ln(O/E)$ development regions on chromosomes 9 and 10, with one recorded run per configuration. NR denotes no observed attainment by the stated last recorded step. The evaluation regions differ from the earlier cohort in Supplementary Figure 34.

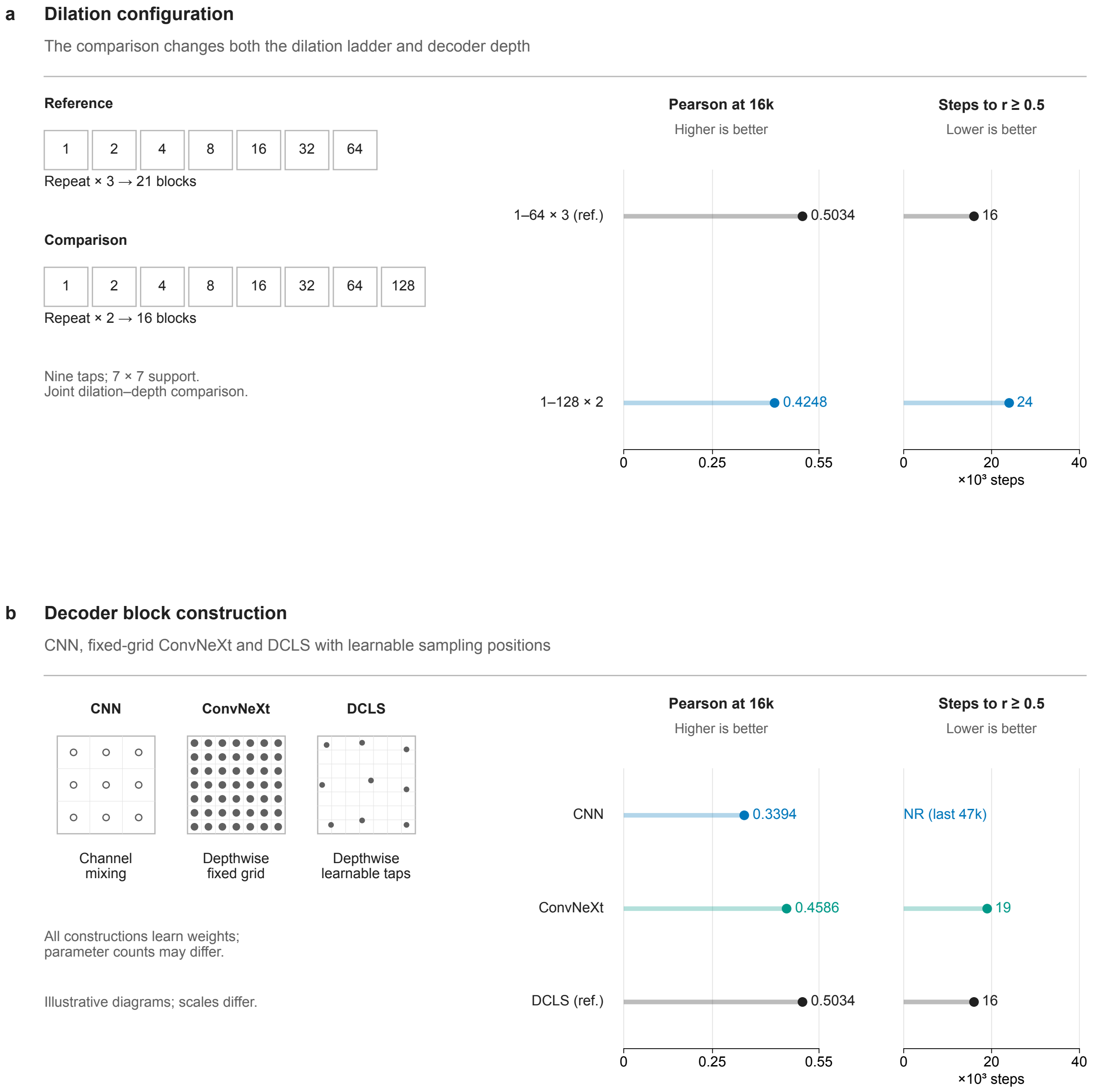

**Supplementary Figure 36 | Dilation and decoder-construction comparisons.** **a**, Dilation configuration: the reference ladder $[1, 2, 4, 8, 16, 32, 64]$ repeated three times is compared with $[1, 2, 4, 8, 16, 32, 64, 128]$ repeated twice. This changes both the ladder and the number of decoder blocks, from 21 to 16, and is therefore a joint configuration comparison. Sampling displacement describes the geometric support of each configuration. **b**, Decoder construction: conventional channel-mixing convolutions, fixed-grid depthwise ConvNeXt, and DCLS depthwise convolution with learnable sampling positions. All constructions learn weights. The diagrams illustrate their sampling geometries, and the comparison evaluates the complete decoder-block configurations. For each configuration, the left plot gives median per-window Pearson correlation at 16,000 optimization steps, and the right plot gives the first recorded step reaching 0.500. NR denotes no observed attainment by the last recorded step. Scores use 1-Mb ln(O/E) development regions on chromosomes 9 and 10, with one recorded run per configuration.

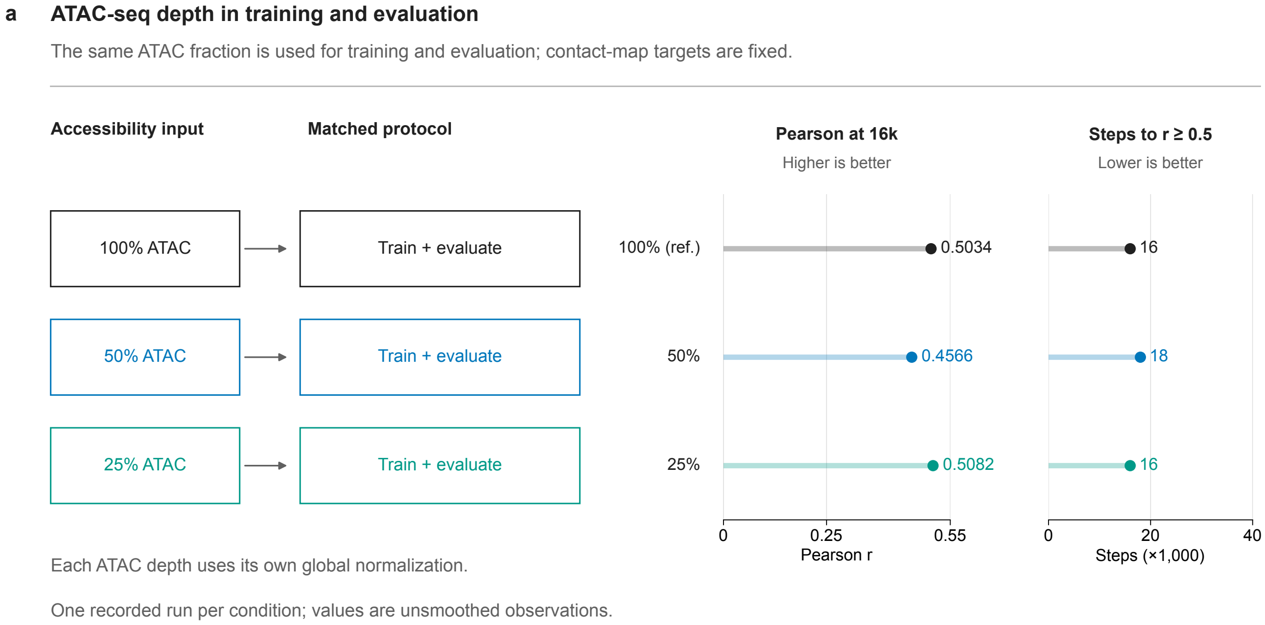

**Supplementary Figure 37 | Accessibility-depth comparison. a**, Accessibility depth: models were trained and evaluated with the corresponding 100%, 50%, or 25% ATAC-seq input, normalized using each input's global 99th percentile. Full-depth Micro-C targets were fixed. Plots show the median per-window Pearson correlation at 16,000 steps and the first recorded step reaching 0.500, using the same development regions as Supplementary Figures 35 and 36. Each condition contains one recorded run. This comparison changes accessibility depth during both training and evaluation.

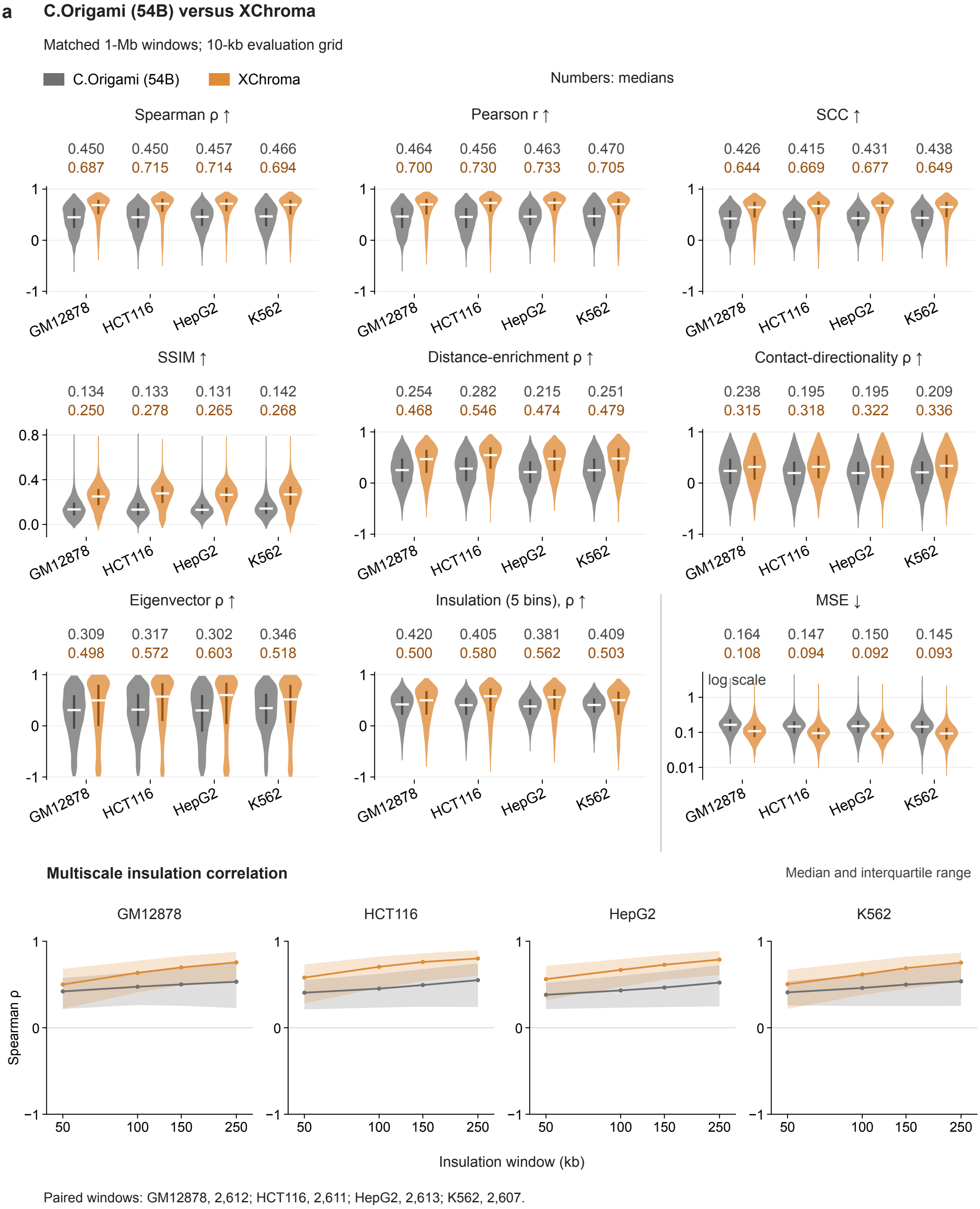

**Supplementary Figure 38 | XChroma and C.Origami trained on the same mESC Micro-C dataset. a**, XChroma and C.Origami retrained on the same 54-billion-ligation mESC Micro-C dataset. Vertical violin plots show per-window scores for the eight whole-map metrics and fixed five-bin (50-kb) insulation for the two models in GM12878, HCT116, HepG2, and K562, evaluated against human ENCODE Hi-C on a 10-kb scoring grid. The same 2,612, 2,611, 2,613, and 2,607 windows, respectively, were used for every metric. White horizontal bars and numerical labels indicate medians; dark vertical bars show interquartile ranges. Insulation is the Spearman correlation between predicted and measured cooltools profiles. For each cell line, multiscale curves show median insulation correlation at 50, 100, 150, and 250 kb; shaded bands span the first to third quartiles. Higher scores indicate better agreement except for MSE, for which lower is better; MSE is shown on a logarithmic axis.

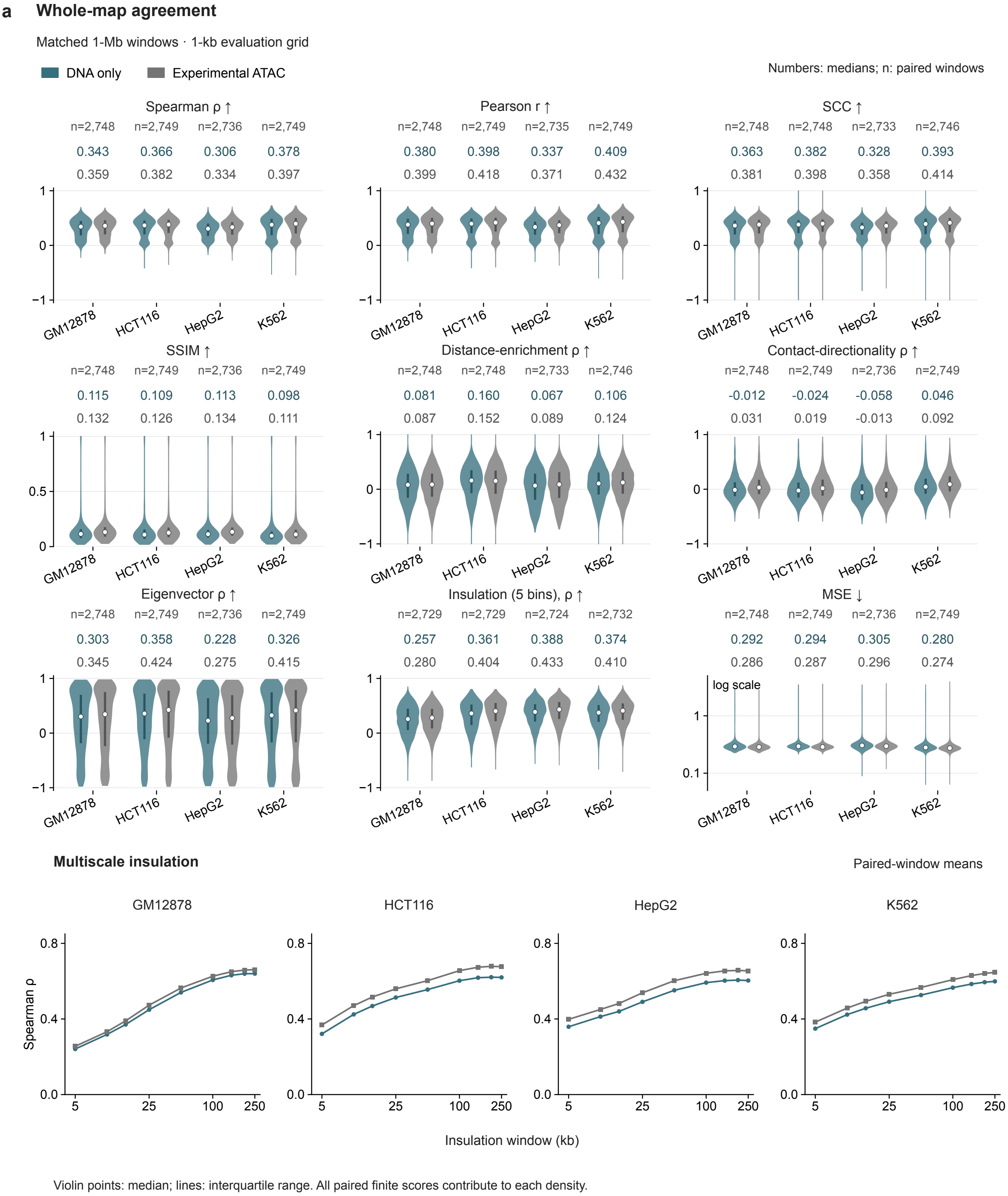

**Supplementary Figure 39 | DNA-only XChroma benchmark of whole maps. a**, Whole-map agreement with measured ENCODE Hi-C for DNA-only XChroma and the same contact model supplied with experimental ATAC-seq. Paired vertical violins show genomic-window score distributions for nine metrics in four human cell lines. Dots and printed values indicate medians; vertical bars indicate interquartile ranges. Both inputs use the same finite window pairs for each metric. MSE uses density estimation in $\log_{10}$ score space and a logarithmic axis. The four lower plots show mean Spearman correlation between predicted and measured cooltools insulation profiles at nine window sizes, 5–250 kb. All comparisons use 1-Mb windows at 1-kb resolution.

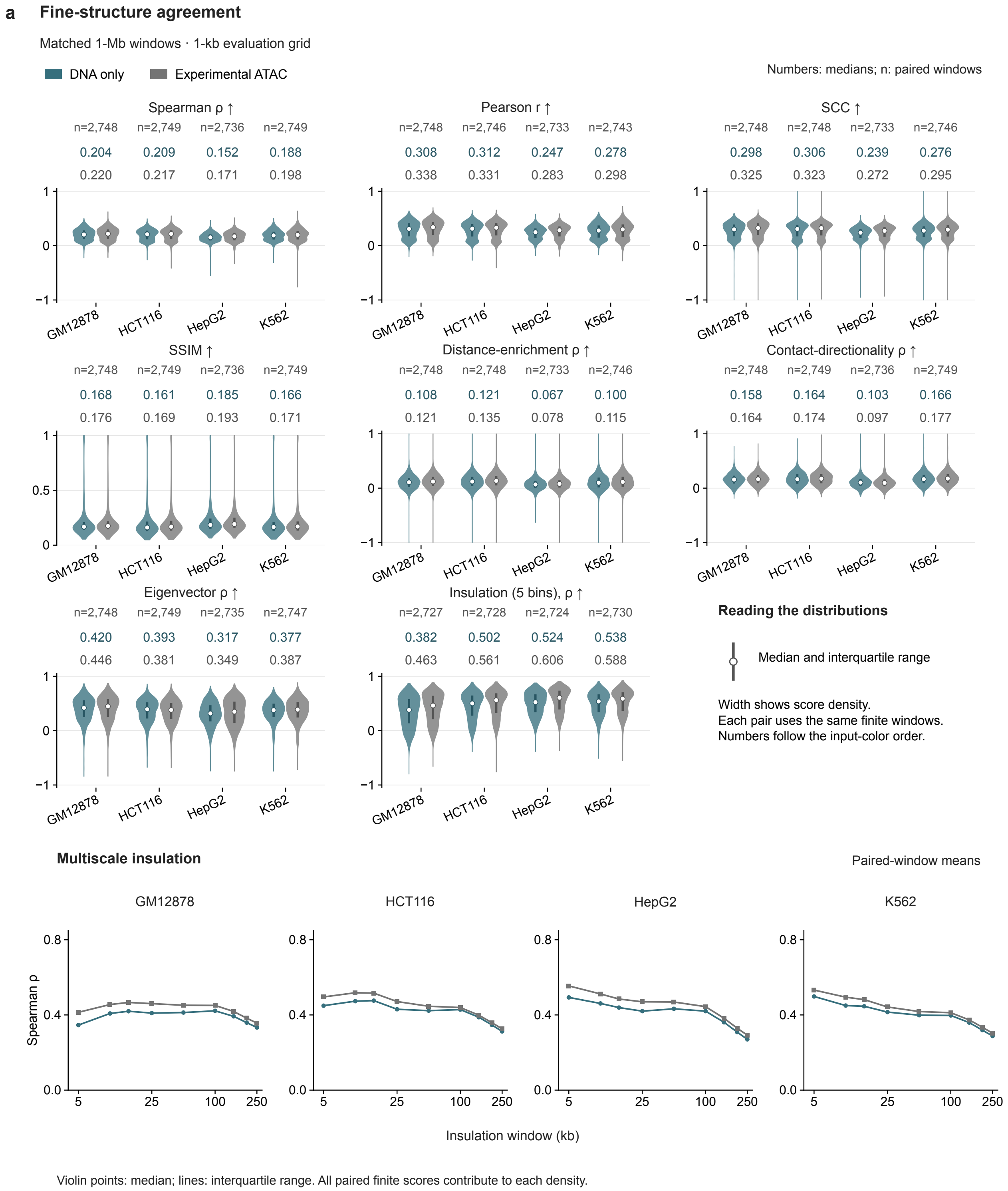

**Supplementary Figure 40 | DNA-only XChroma benchmark of fine structure. a**, Fine-structure agreement for DoG-filtered predictions and measured Hi-C, using the same difference-of-Gaussians filter. Eight metrics are shown as paired vertical violins, with white dots and numerical labels indicating medians, and bars indicating interquartile ranges. The lower plots show mean multiscale insulation correlations for the fine-structure maps. The DNA-only and experimental-ATAC inputs are compared on the same paired 1-Mb windows at 1-kb resolution as Supplementary Figure 39.

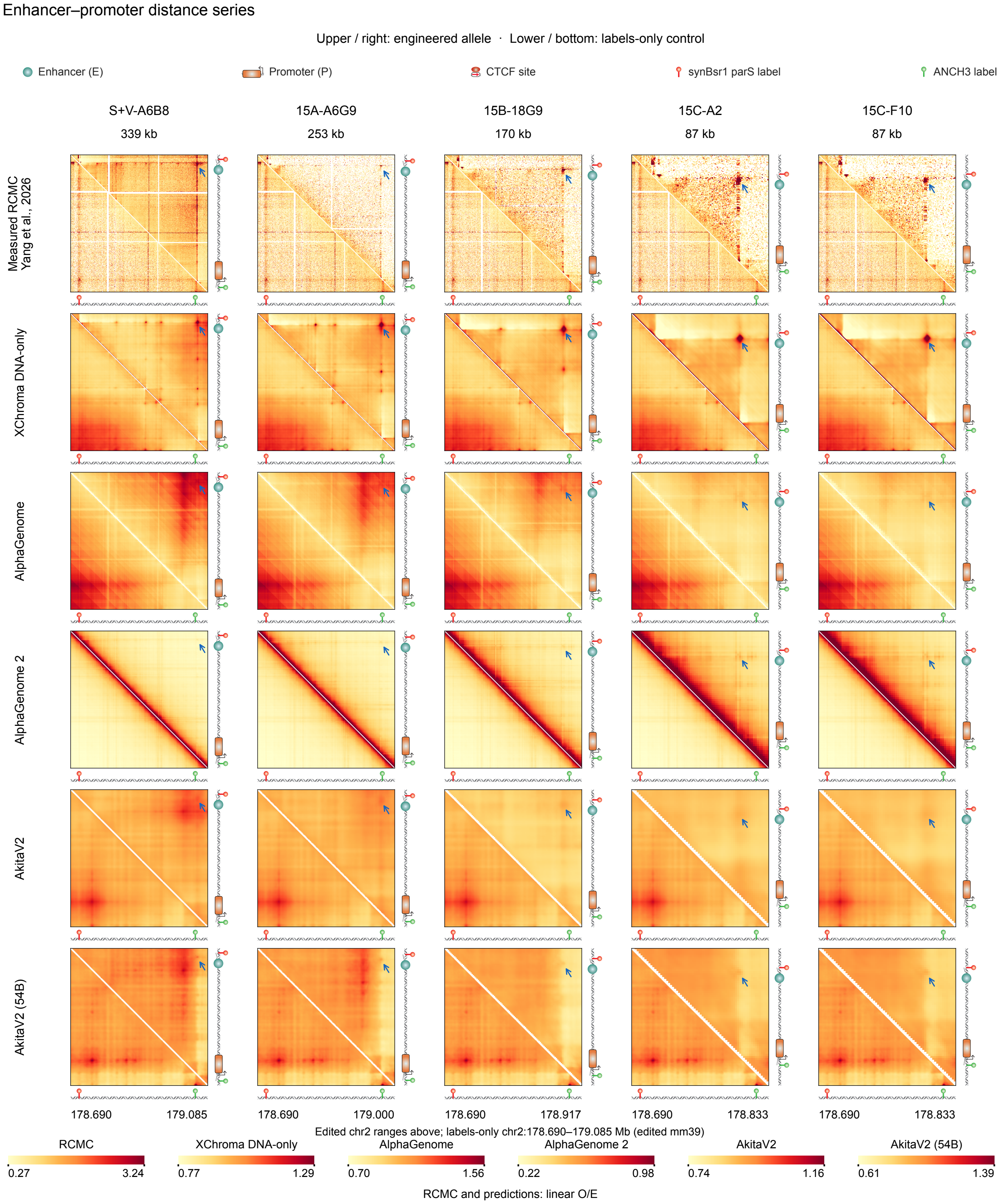

**Supplementary Figure 41 | DNA-only prediction across the synthetic enhancer–promoter distance series.** The synEP enhancer–promoter distance series without engineered flanking CTCF sites[144]. Columns span 339, 253, 170, and 87 kb; the two 87-kb clones have identical input DNA and predictions but separate RCMC measurements. Rows show RCMC, DNA-only XChroma, AlphaGenome, AlphaGenome 2, released AkitaV2, and AkitaV2 retrained on 54-billion-ligation mESC Micro-C (AkitaV2 54B). Upper triangles show edited constructs; lower triangles show the labels-only control, Dre+Vika-S+V-A6B8-E11, with parS and ANCH3 but no synthetic enhancer, promoter, or engineered CTCF sites. Each half uses its indicated native mm39-derived interval. Bin sizes are 800 bp for RCMC, 1 kb for XChroma, and 2,048 bp for the other models. Measured RCMC and all predictions are shown as linear O/E. Each method uses its fixed enhancer–promoter color range across the constructs and labels-only control (Supplementary Methods). AlphaGenome 2 uses the ES-E14 imputed contact output. Zero and missing measured values are white. Schematics identify the elements and imaging labels; arrows mark edited enhancer–promoter loops. Supplementary Methods describe processing and display scales.

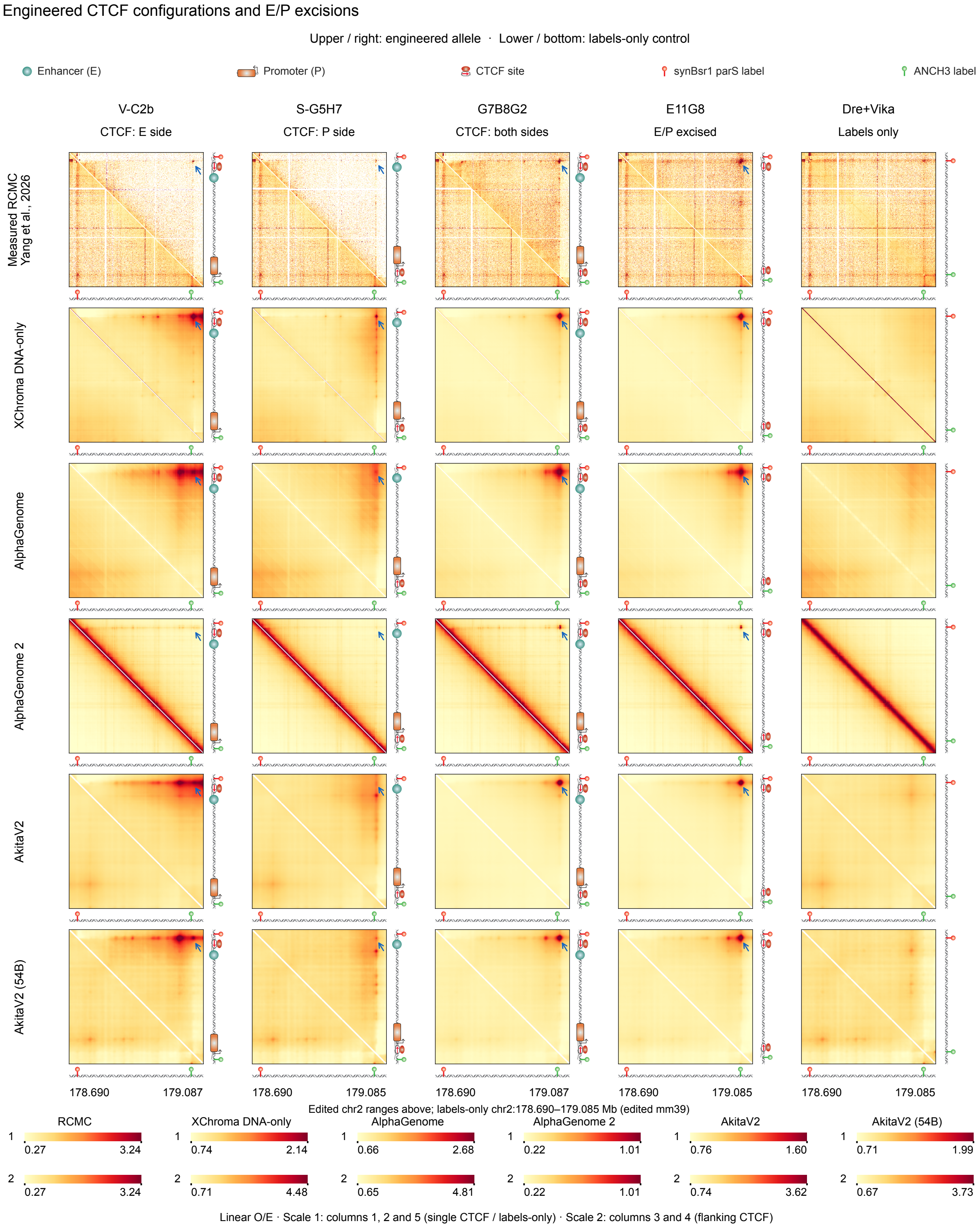

**Supplementary Figure 42 | DNA-only prediction of synthetic CTCF configurations and regulatory-element excisions.** Synthetic CTCF configurations and enhancer/promoter excision controls[144]. The first three columns retain engineered CTCF at the enhancer side, promoter side, or both sides. E11G8 retains flanking CTCF after enhancer/promoter excision; the final column contains only the parS and ANCH3 imaging labels. Rows, native bin sizes, and symbols match Supplementary Figure 41. All maps use linear O/E. Prediction scales 1 and 2 apply to columns 1/2/5 and 3/4, respectively, including matched control triangles (Supplementary Methods); measured RCMC retains its range from Supplementary Figure 41. Upper triangles show edited constructs and lower triangles the labels-only control; the final column shows the complete control map. Each half uses its indicated native mm39-derived interval. G7B8G2 (G2), also shown in the upper row of Main Fig. 2d, has convergent CTCF sites flanking the enhancer and promoter. Arrows mark enhancer–promoter loops or, when both engineered CTCF arrays remain, the flanking CTCF-anchor loop.

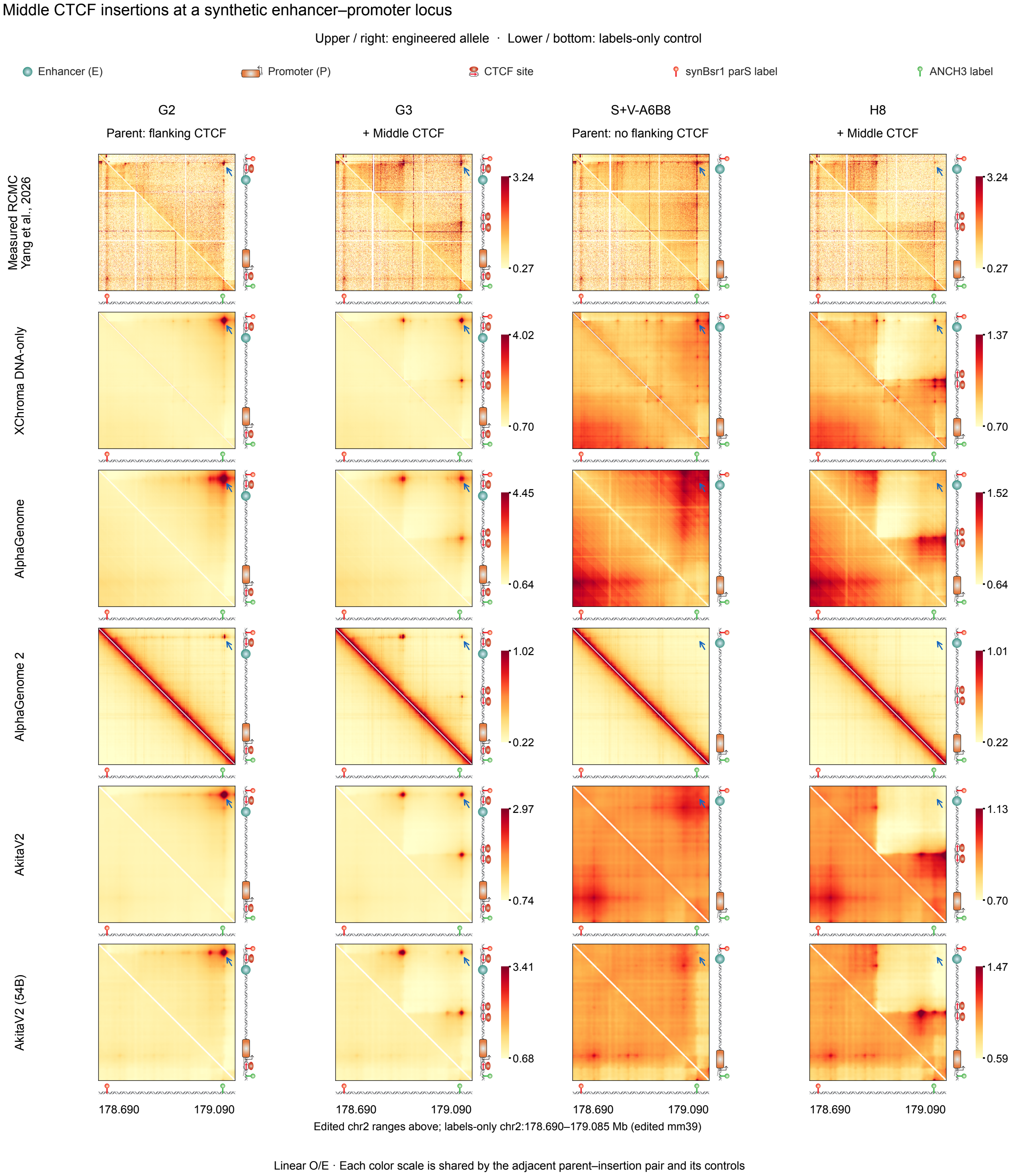

**Supplementary Figure 43 | DNA-only prediction of synthetic constructs with an intervening CTCF cassette.** Two synEP construct pairs with a CTCF cassette inserted between the enhancer and promoter[144]. The first pair, G2 and G3, retains flanking CTCF sites; the second, S+V-A6B8 and H8, lacks engineered flanking CTCF sites. G3 and H8 contain the same 1,186-bp central insertion. Rows show measured RCMC, DNA-only XChroma, AlphaGenome, AlphaGenome 2, released AkitaV2, and AkitaV2 (54B). Upper triangles show the indicated construct; lower triangles show the labels-only control. Maps retain their native grids and indicated mm39-derived coordinates. Measured RCMC and all predictions use linear O/E. Each parent–insertion pair and its labels-only control share a color range per model, shown beside the pair. Prediction ranges are the pooled 1st–99.9th percentiles across the parent, insertion, and control at genomic separations of at least 4 kb. Measured RCMC retains the range used in Supplementary Figures 41–42. Schematics locate the enhancer, promoter, CTCF sites, and imaging labels.

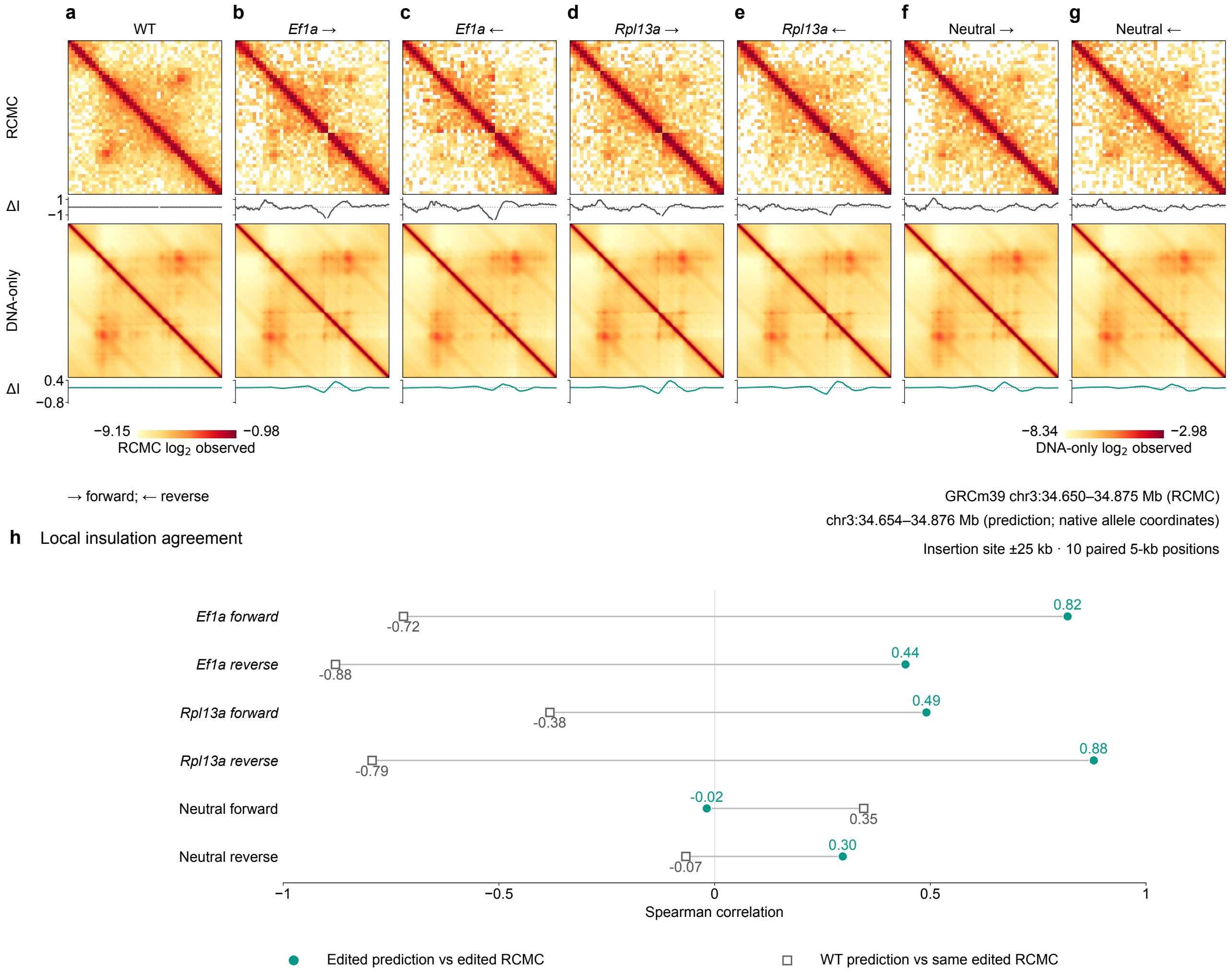

**Supplementary Figure 44 | Promoter-insertion responses at the *Sox2* locus.** Measured RCMC and XChroma DNA-only predictions for the published promoter-competition system[161]. **a**, Uninserted reference. **b,c**, Forward and reverse *Ef1a* insertions. **d,e**, Forward and reverse *Rpl13a* insertions. **f,g**, Forward and reverse neutral insertions. Measured maps retain their native 5-kb grid and predictions their native 1-kb grid. Colors show $\log_2$ observed values, with separate scales fixed across all seven alleles within each source. Predicted observed values restore the distance-dependent expectation to the observed/expected output. Each map is paired with its native 1-kb insulation change relative to the corresponding uninserted reference; vertical scales are shared across alleles within each source. **h**, Spearman correlation between predicted and measured absolute 25-kb insulation within ±25 kb of the insertion, evaluated at 10 common 5-kb positions. Filled circles denote edited predictions and open squares denote WT predictions, both compared with the same edited RCMC profile. Lines join the two predictions for each construct. Quantitative comparisons use the common GRCm39 coordinate grid described in Supplementary Methods.

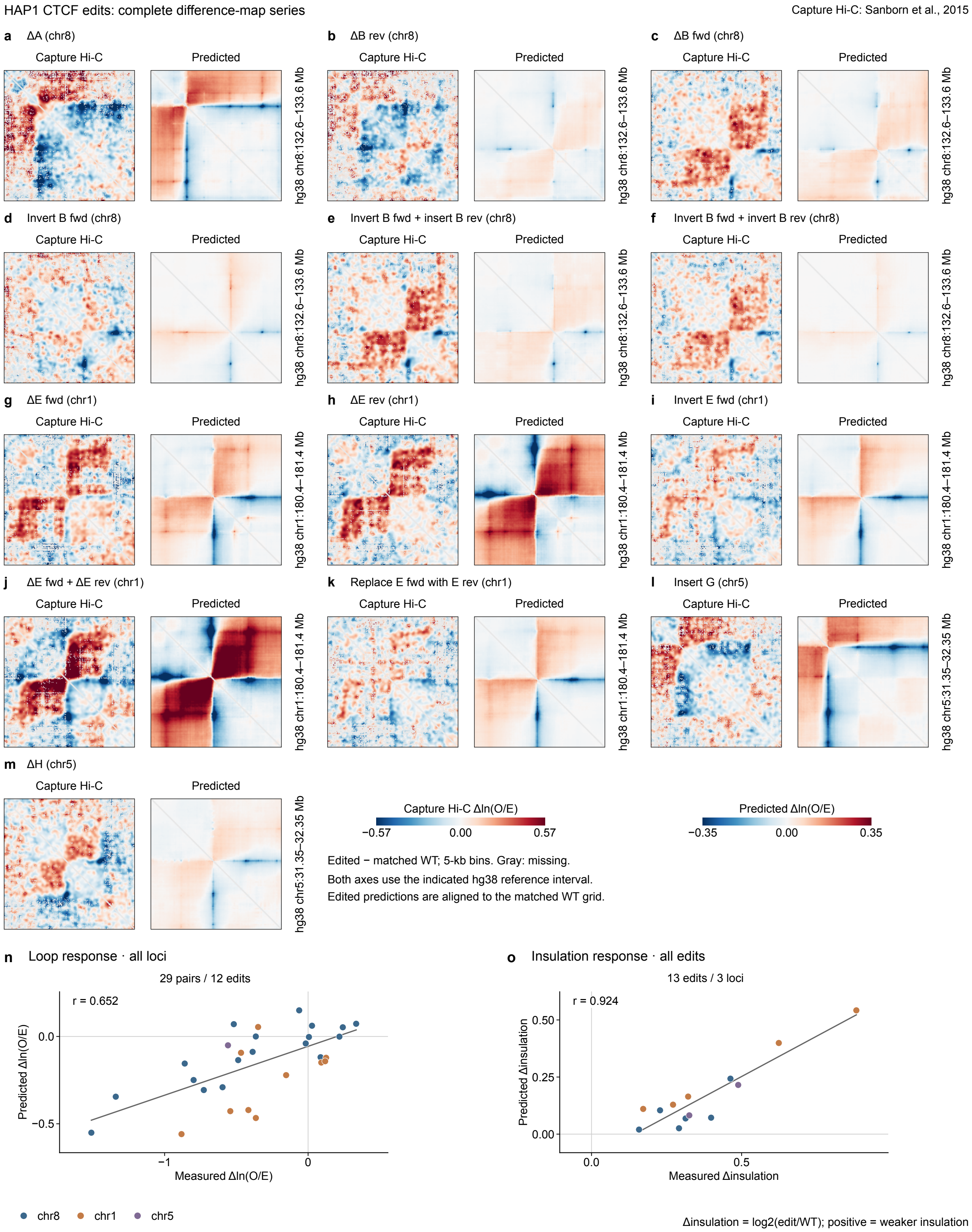

**Supplementary Figure 45 | Complete HAP1 CTCF-edit difference maps.** All 13 CTCF-site edits across three loci, extending Fig. 2f[158]. **a–f**, Chromosome 8 edits. **g–k**, Chromosome 1 edits. **l,m**, Chromosome 5 edits. Measured and predicted edited-minus-WT ln(O/E) maps at 5 kb are aligned to each locus's hg38 WT reference. Measured maps are smoothed before subtraction; predictions are unsmoothed. Blue denotes a decrease, red an increase, and gray missing values. Each source shares a symmetric color scale across all edits, set by its pooled 99th percentile of absolute differences. **n**, Measured and predicted focal loop responses across all three loci (29 edit–loop pairs, 12 edits). **o**, Insulation responses, $\log_2(\text{edited/WT})$, across all 13 edits; positive values indicate weaker insulation. Blue, chromosome 8; orange, chromosome 1; purple, chromosome 5. Lines are linear fits; $r$, Pearson correlation.

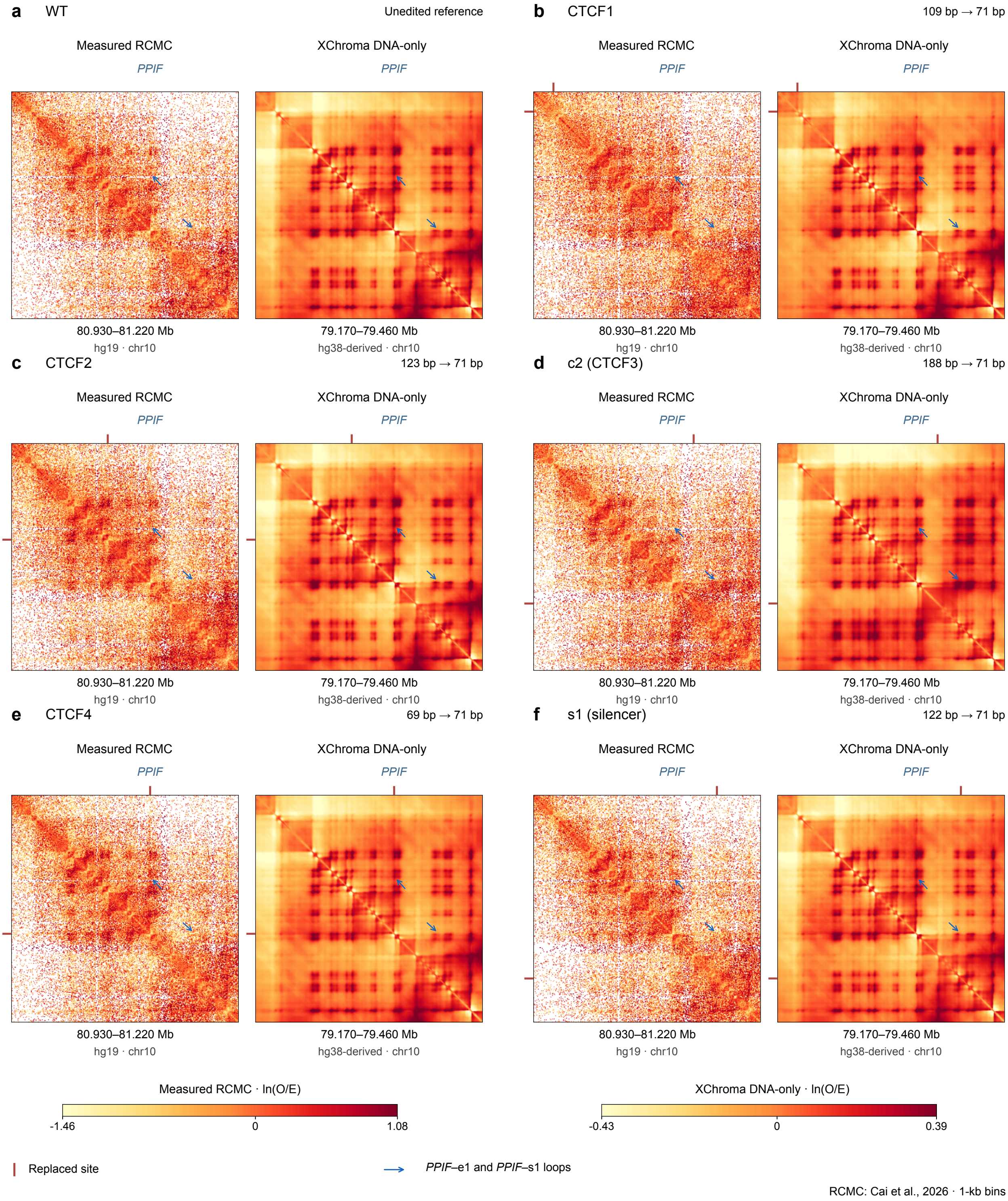

**Supplementary Figure 46 | Measured and predicted loop organization after regulatory-element replacement in THP-1.** RCMC measurements and XChroma DNA-only predictions at the *PPIF* locus in THP-1 cells[162]. **a**, WT. **b–e**, Replacement of the CTCF-binding elements CTCF1, CTCF2, c2 (CTCF3), and CTCF4. **f**, Replacement of the s1 silencer. Each edited allele replaces a 69–188-bp element with a 71-bp cassette. Each pair shows measured RCMC on the left and the corresponding prediction on the right, at 1-kb resolution. Arrows mark the *PPIF*–e1 and *PPIF*–s1 loops; red edge marks locate the replaced element or inserted cassette. Maps show ln(O/E), with fixed color limits across WT and all five edited alleles within each source. Coordinates refer to hg19 for RCMC and hg38-derived native molecules for predictions; annotations follow each edited molecule.

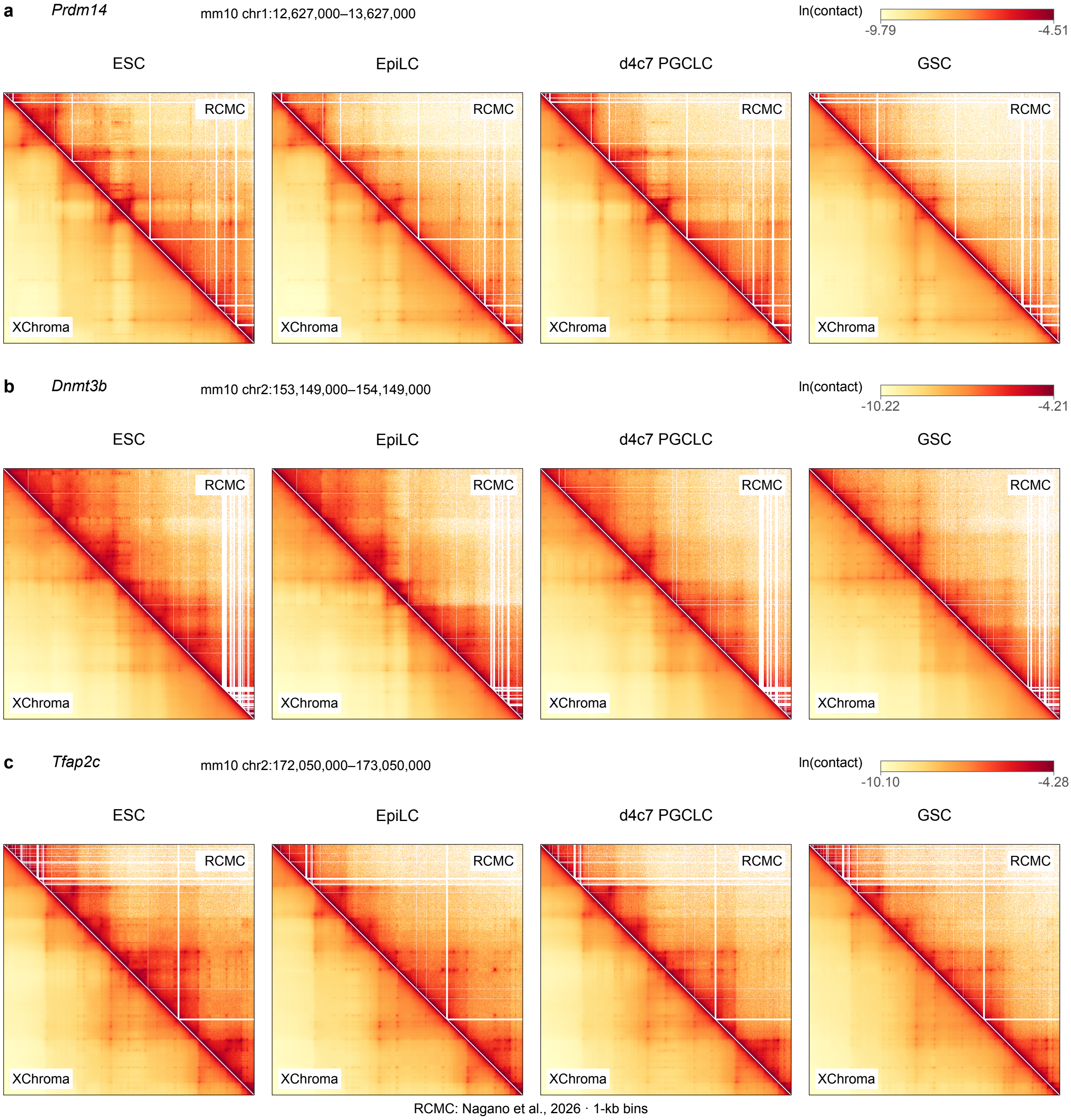

**Supplementary Figure 47 | Germline-stage maps at *Prdm14*, *Dnmt3b*, and *Tfap2c*. a–c**, The *Prdm14*, *Dnmt3b*, and *Tfap2c* loci across four germline stages. All four stages use RCMC from Nagano et al.[114]. Each square combines measured contacts in the upper-right triangle with XChroma predictions in the lower-left triangle. Columns show mESCs, EpiLCs, d4c7 PGCLCs, and GSCs. Both axes show the registered 1-Mb mm10 interval at 1-kb resolution, shared across the four stages. Colors show natural-log balanced observed contact: measured counts are log-transformed, and symmetric XChroma predictions are converted from log observed/expected by adding the shared training log expectation. Each locus uses one color scale set by the pooled 1st–99th percentiles of finite off-diagonal values across both sources and all four stages. Missing measurements and zero counts with undefined logarithms are white; prediction retains the full window. Pixels within two bins of the main diagonal are masked in both triangles.

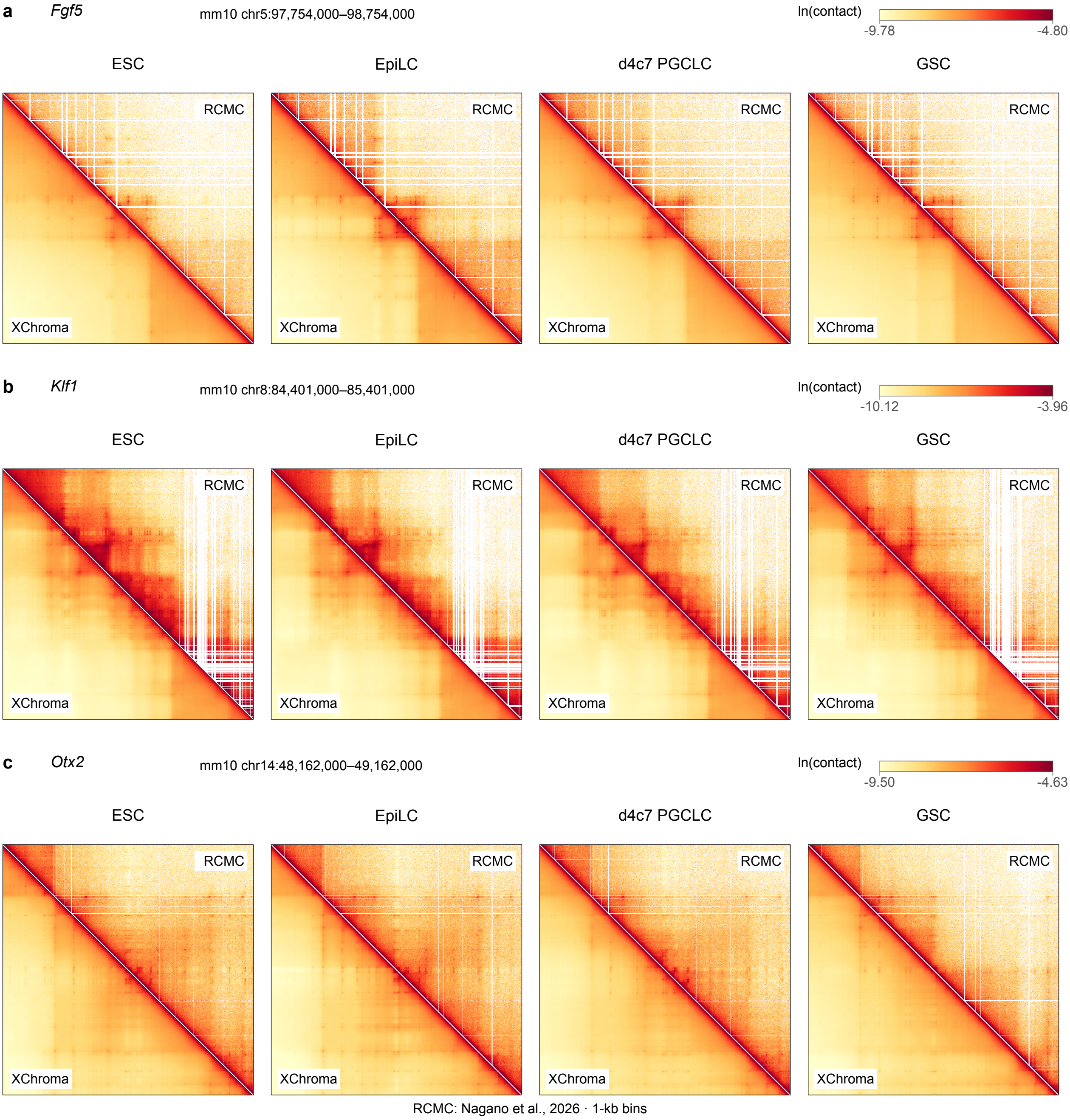

**Supplementary Figure 48 | Germline-stage maps at *Fgf5*, *Klf1*, and *Otx2*. a–c**, The *Fgf5*, *Klf1*, and *Otx2* loci across mESCs, EpiLCs, d4c7 PGCLCs, and GSCs. Measured contacts occupy the upper-right triangle and XChroma predictions the lower-left triangle of each square. Each locus has a shared natural-log contact color scale across both sources and all stages. Both axes span the indicated 1-Mb interval at 1-kb resolution. White pixels denote missing or log-undefined measured values and the masked diagonal band. All four stages use RCMC from Nagano et al.[114]; coordinates are mm10.

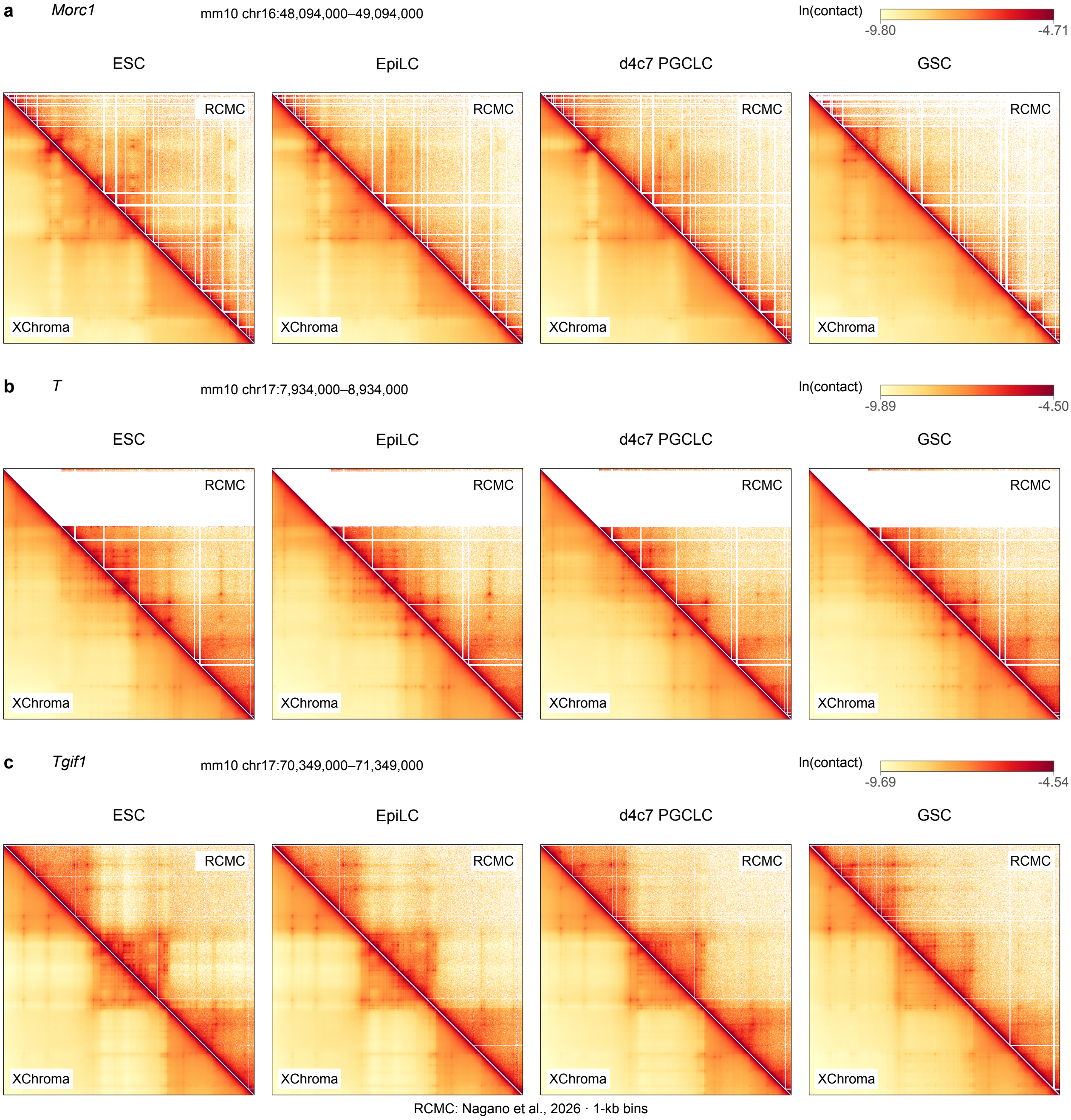

**Supplementary Figure 49 | Germline-stage maps at *Morc1*, *T*, and *Tgif1*. a–c**, The *Morc1*, *T*, and *Tgif1* loci across mESCs, EpiLCs, d4c7 PGCLCs, and GSCs. Measured contacts occupy the upper-right triangle and XChroma predictions the lower-left triangle of each square. Each locus has a shared natural-log contact color scale across both sources and all stages. Both axes span the indicated 1-Mb interval at 1-kb resolution. White measured pixels include positions outside capture coverage, unbalanced pixels, and zero counts with undefined logarithms; XChroma predictions retain the full interval. The band within two bins of the main diagonal is masked in both triangles. All four stages use RCMC from Nagano et al.[114]; coordinates are mm10.

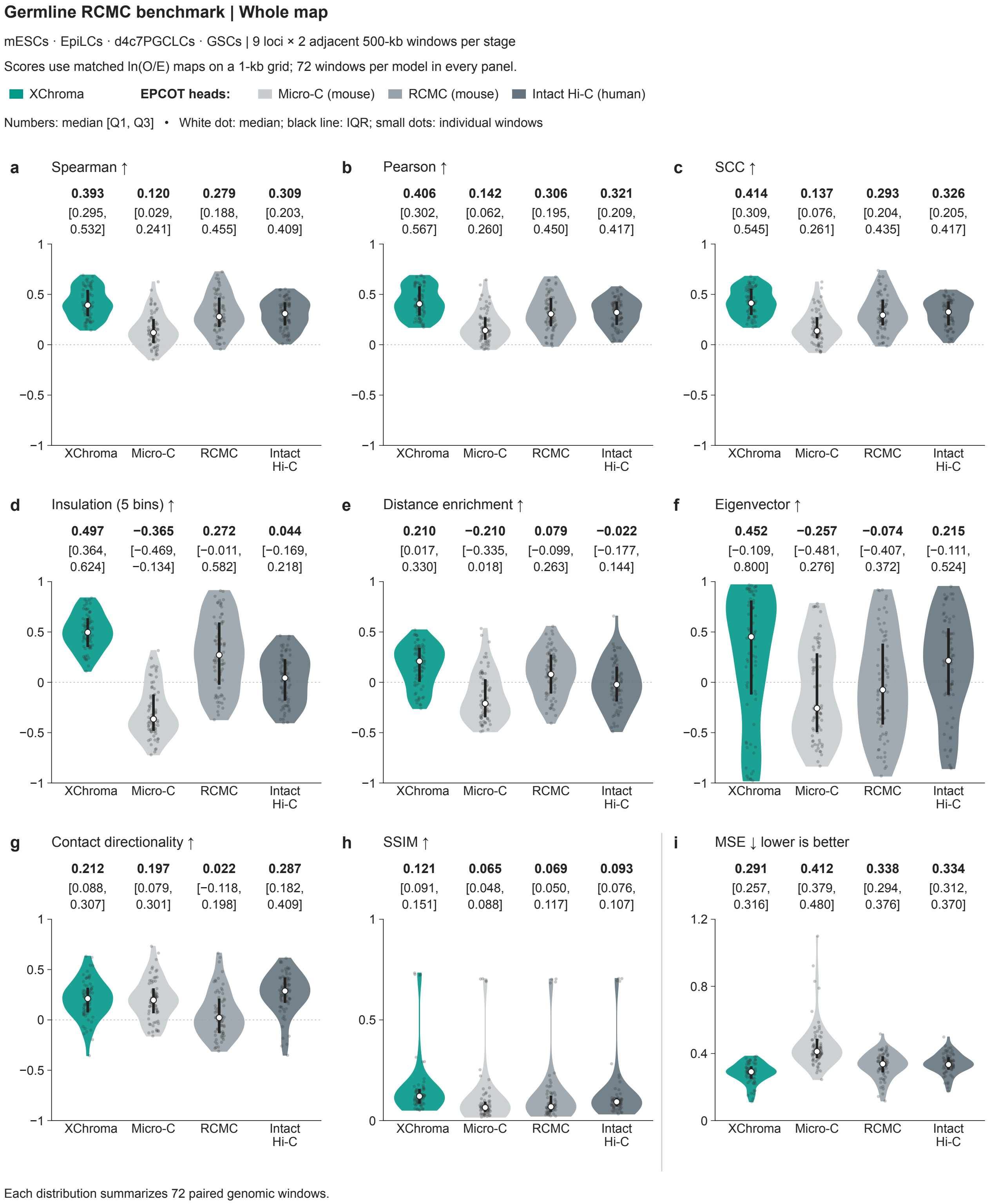

**Supplementary Figure 50 | Whole-map benchmark across the germline locus set. a–i**, Cross-model evaluation at nine germline RCMC loci, using RCMC from Nagano et al.[114] on matched 500-kb whole maps; insulation uses five-bin cooltools profiles. XChroma is compared with EPCOT's mouse Micro-C, mouse RCMC, and human intact Hi-C heads[131]. Each distribution contains 72 scores: two windows per locus at each of four stages (mESCs, EpiLCs, d4c7 PGCLCs, and GSCs). Labels give the median and interquartile range. All models are evaluated against the same measured RCMC on their common finite support, excluding the band within two bins of the diagonal. The displayed distributions use natural-log observed/expected maps clipped to $[-2, 2]$; they differ from the 1-Mb observed-contact correlations in Fig. 3c. Higher correlation and SSIM, and lower MSE, indicate greater agreement. Across the 72-window medians, XChroma had greater agreement in 26 of 27 head–metric comparisons.

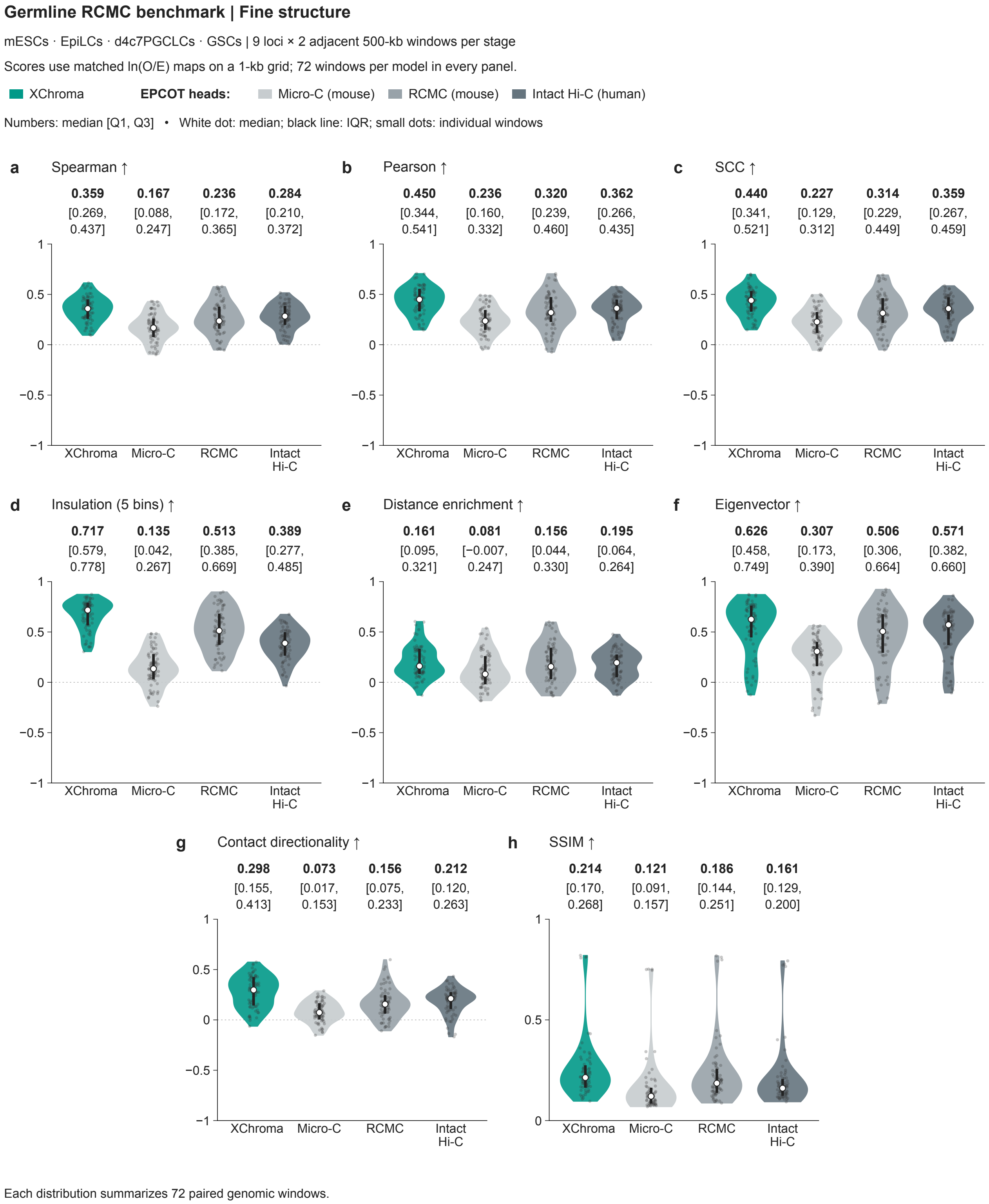

**Supplementary Figure 51 | Fine-structure benchmark across the germline locus set. a–h**, DoG-filtered fine-structure maps from the 72 germline windows in Supplementary Figure 50, comparing XChroma with the EPCOT mouse Micro-C, mouse RCMC, and human intact Hi-C heads across mESCs, EpiLCs, d4c7 PGCLCs, and GSCs. Gaussian widths were 3.20 kb and $3.20 \times 2^{1/10}$ kb on the common 1-kb grid, with finite-mask normalization applied after restricting maps to common support. Seven correlation-based metrics and SSIM are evaluated after filtering; MSE is reported only for whole maps. SSIM uses the measured map to define the dynamic range shared by all models within each window. Labels give the median and interquartile range. The intact Hi-C head is evaluated across species; the Micro-C and RCMC heads were trained on mouse data. All nine loci are retained, including *Klf1*, which overlaps an EPCOT RCMC training interval. Median agreement favored XChroma in 23 of 24 head–metric comparisons. Supplementary Methods describe the geometry and training coverage.

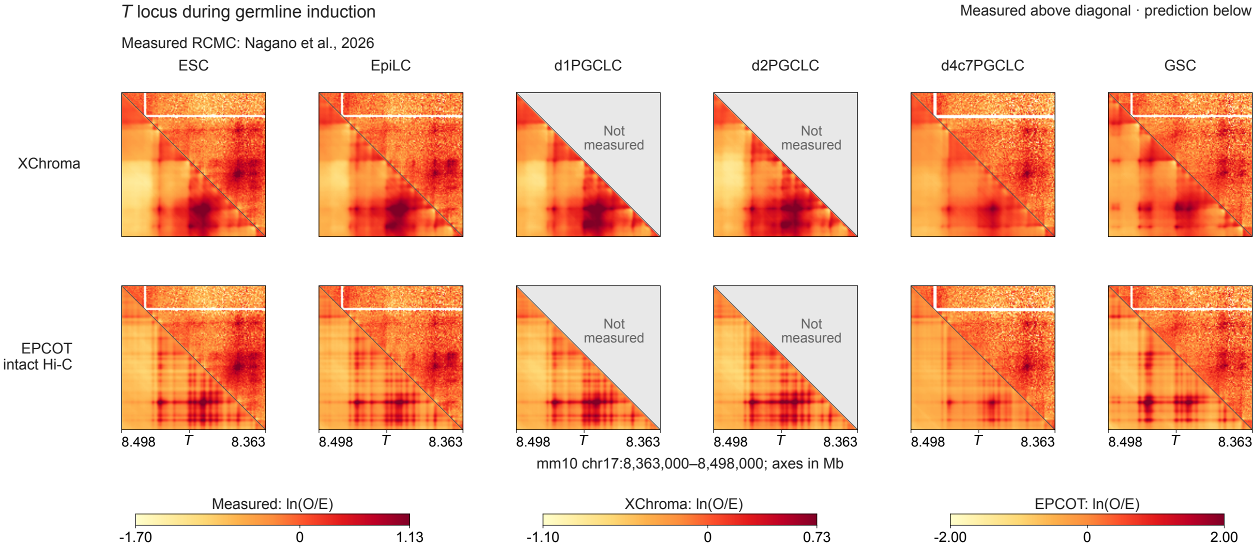

**Supplementary Figure 52 | Measured and predicted maps at the *T* locus. a**, Columns show six developmental stages. Each map pairs measured contacts above the diagonal with XChroma predictions below (top row), or the EPCOT human intact Hi-C head below (bottom row). The same measured reference is used in both rows. All available measured stages use RCMC from Nagano et al.[114]. EPCOT uses the head selected for the four-cell benchmark (Methods); all three heads are evaluated in Supplementary Figures 50 and 51. Display coordinates span mm10 chr17:8.363–8.498 Mb at 1-kb resolution. EPCOT crops are registered to the nearest 1-kb bins using the *T* promoter. Coordinates decrease rightwards and downwards. Maps show distance-normalized ln(O/E), calculated over the full parent windows before cropping. Measured contacts share the full-1-Mb 1st–99th percentile color limits used in Fig. 3d. XChroma uses fixed limits of $-1.102155$ to 0.729643; EPCOT uses $[-2, 2]$. The color bars identify the source-specific ranges. Gray upper triangles denote unavailable d1 and d2 PGCLC measurements.

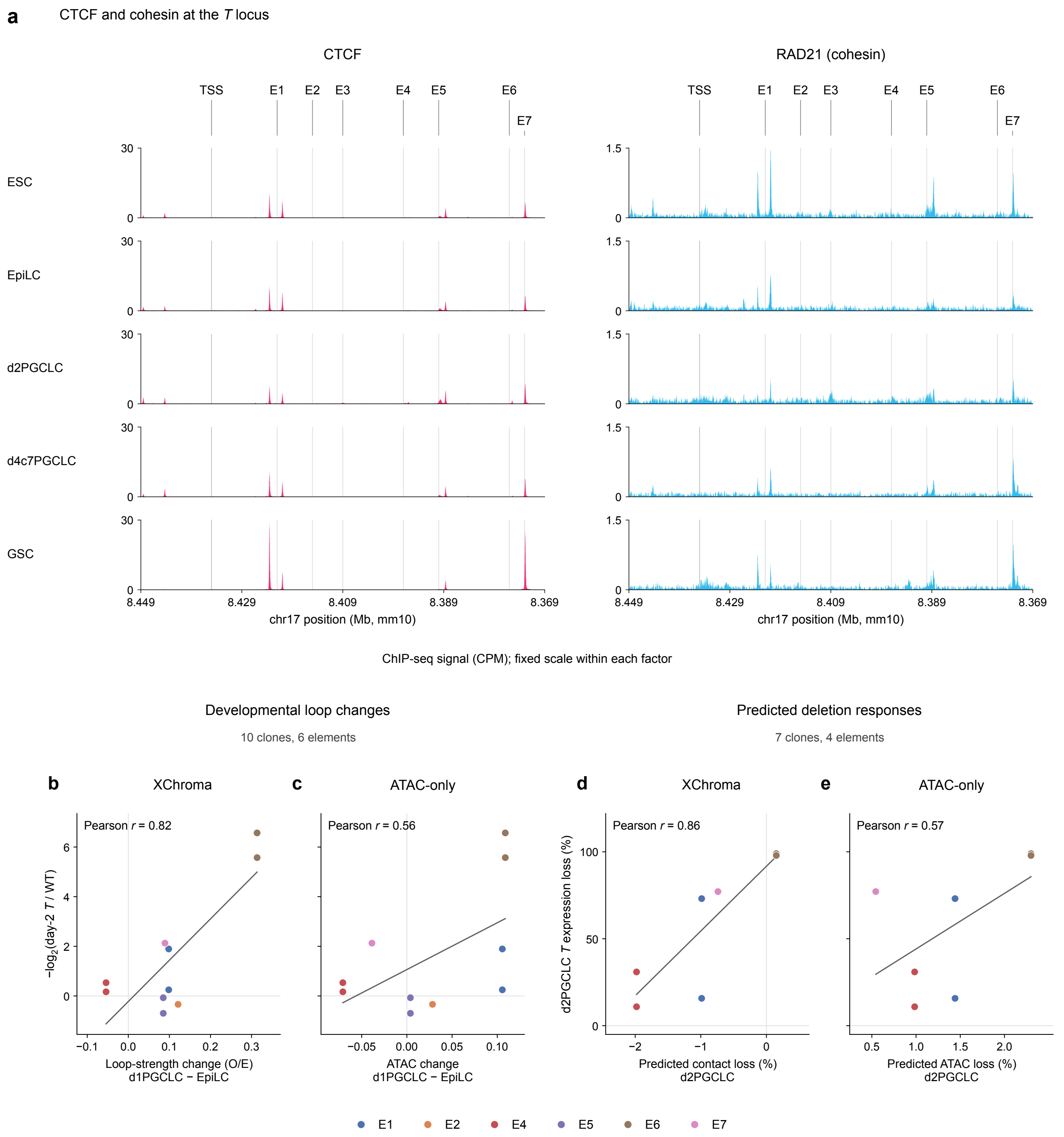

**Supplementary Figure 53 | Regulatory profiles and matched ATAC-only comparisons at the *T* locus.** **a**, CTCF and RAD21 ChIP-seq profiles across the *T* regulatory region in five developmental stages. Vertical lines mark E1–E7 and the *T* transcription start site. The same pooled ChIP-seq samples used in Fig. 3d are shown at their native 25-bp resolution over an 80-kb interval, in counts per million (CPM), with a fixed vertical scale for each factor across stages. Genomic coordinates decrease from left to right, matching the contact maps. **b,c**, Associations of developmental loop-strength change (XChroma, **b**) or accessibility change (ATAC-only, **c**) with deletion-induced expression loss, using the same ten clones, six regulatory elements, and expression endpoint as Fig. 3g. **d,e**, Associations of predicted deletion responses with expression loss, using the same seven clones and four regulatory elements as Fig. 3h (XChroma, **d**; ATAC-only, **e**). Matched comparisons use the accessibility inputs supplied to the corresponding XChroma predictions and the same expression measurements. Colors identify elements; clones targeting the same element share predictor values. Lines, linear fits; $r$, Pearson correlation. Score definitions are given in Supplementary Methods.

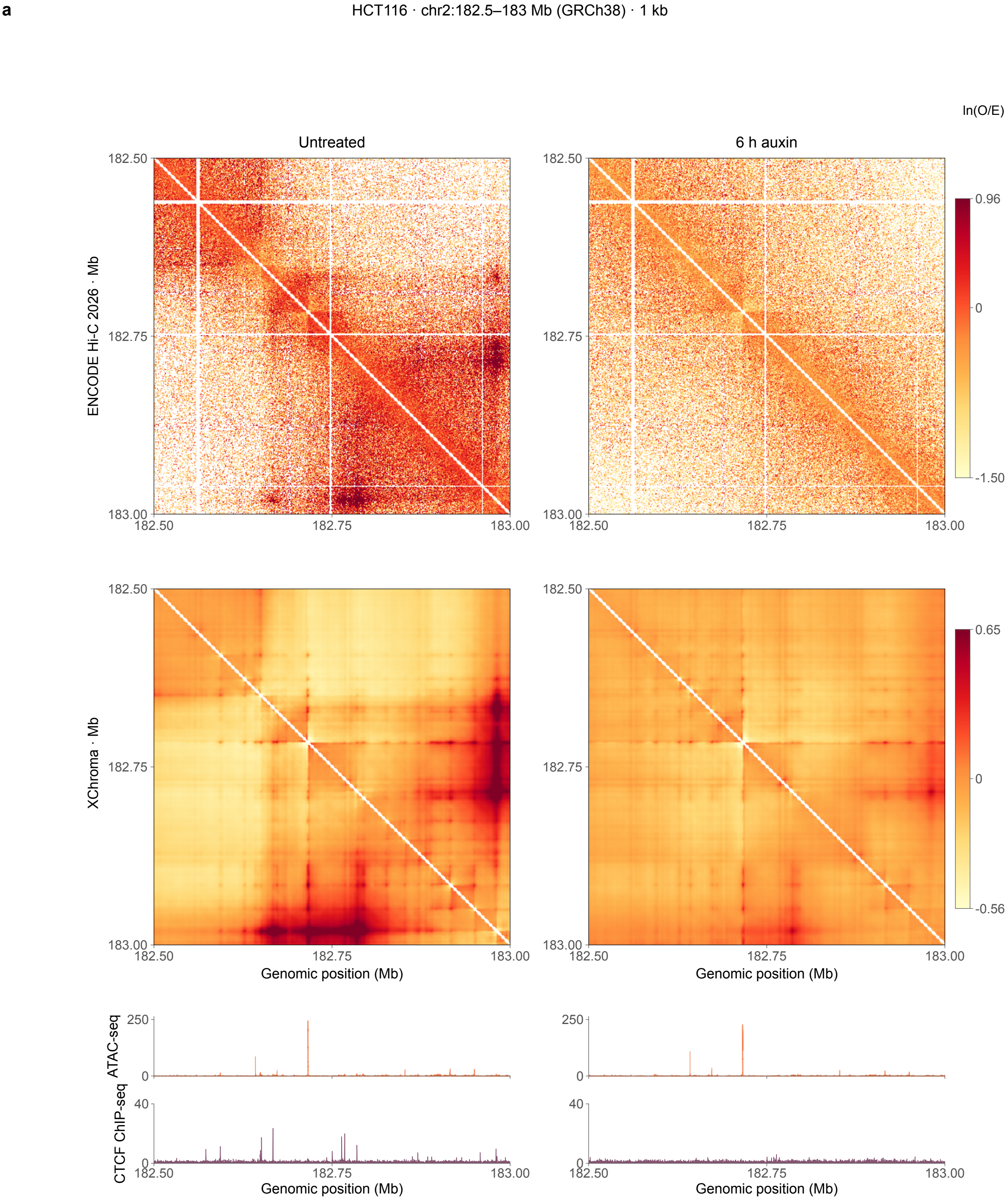

**Supplementary Figure 54 | Measured and XChroma maps at the CTCF-depletion interval. a**, HCT116 chr2:182.5–183 Mb (GRCh38), the right-hand 500 kb of the interval used in Fig. 5a. Columns show untreated cells and cells after six hours of auxin; rows show measured ENCODE Hi-C[135] and XChroma predictions at 1-kb resolution, with the corresponding ATAC-seq and CTCF ChIP-seq tracks below. The deeper measured map was downsampled to the untreated count depth before balancing, and both conditions use the untreated distance-dependent expectation (Supplementary Methods). Each source retains its natural-log observed/expected color scale from the full chr2:182–183 Mb interval, set by the pooled off-diagonal 1st and 99th percentiles across conditions. ATAC-seq tracks show native per-base linear fragment coverage with the same vertical range as Fig. 5a. CTCF ChIP-seq signals use 50-bp maxima and a shared 0–40 fold-enrichment-over-control scale. White pixels denote missing entries and the masked band within two bins of the diagonal. EPCOT predictions for the same 500-kb interval are shown in Supplementary Figure 55.

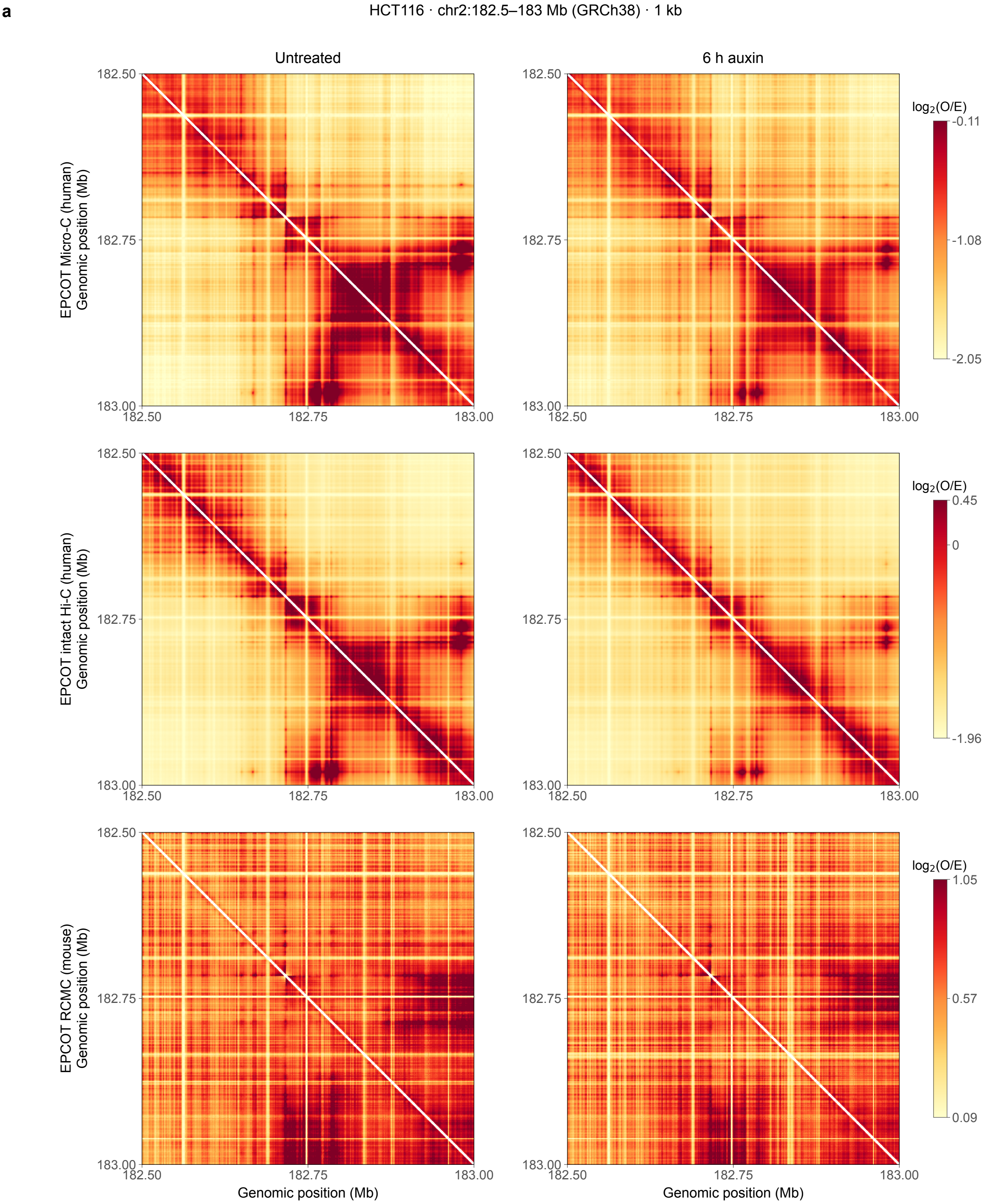

**Supplementary Figure 55 | EPCOT maps at the CTCF-depletion interval. a**, EPCOT predictions for HCT116 chr2:182.5–183 Mb (GRCh38), matching Supplementary Figure 54. Columns show untreated cells and cells after 6 h of auxin treatment. Rows show the human Micro-C and intact Hi-C heads and the mouse RCMC head applied across species[131]. Each map shows the right-hand 500-kb output block at native 1-kb resolution; the band $|i - j| \leq 2$ is white. Colors show native $\log_2$(observed/expected) output. Each head retains the color limits determined from the full chr2:182–183 Mb interval, using pooled 1st and 99th percentiles across both conditions. The native output values are displayed with a common orange palette and source-specific scales shared across conditions. Supplementary Figure 54 uses natural-log observed/expected values and independently set color ranges.

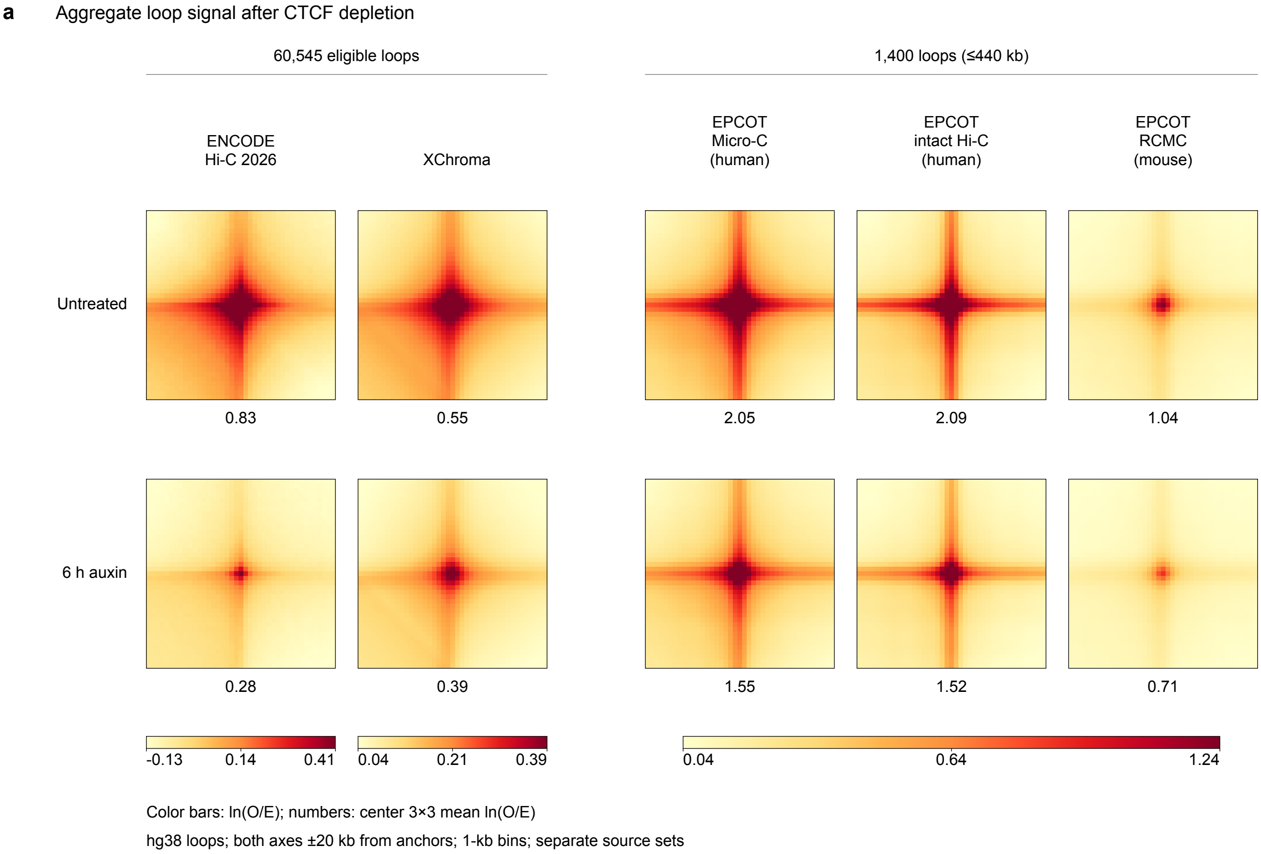

**Supplementary Figure 56 | Aggregate loop responses to CTCF depletion.** **a**, Measured ENCODE Hi-C[135], XChroma, and EPCOT contact predictions in untreated HCT116 cells and after 6 h of auxin. All panels use $41 \times 41$-bin APA patches at 1 kb. Measured and XChroma aggregates use all 60,545 geometrically eligible loops; EPCOT's human intact Hi-C, human Micro-C, and mouse RCMC heads use a separate set of 1,400 loops spanning at most 440 kb. These cohorts are labeled separately. Printed values are the means of the central $3 \times 3$ bins in the natural-log observed/expected aggregates. Each source's untreated and 6-h panels share a scale; all three EPCOT heads share one scale, while measurements and XChroma each use their own. Scale limits are the pooled 1st and 99th percentiles. The total-set panels summarize the two labeled cohorts. Supplementary Figures 57 and 58 compare measured Hi-C, XChroma, and the EPCOT intact Hi-C head across the full eligible loop universe.

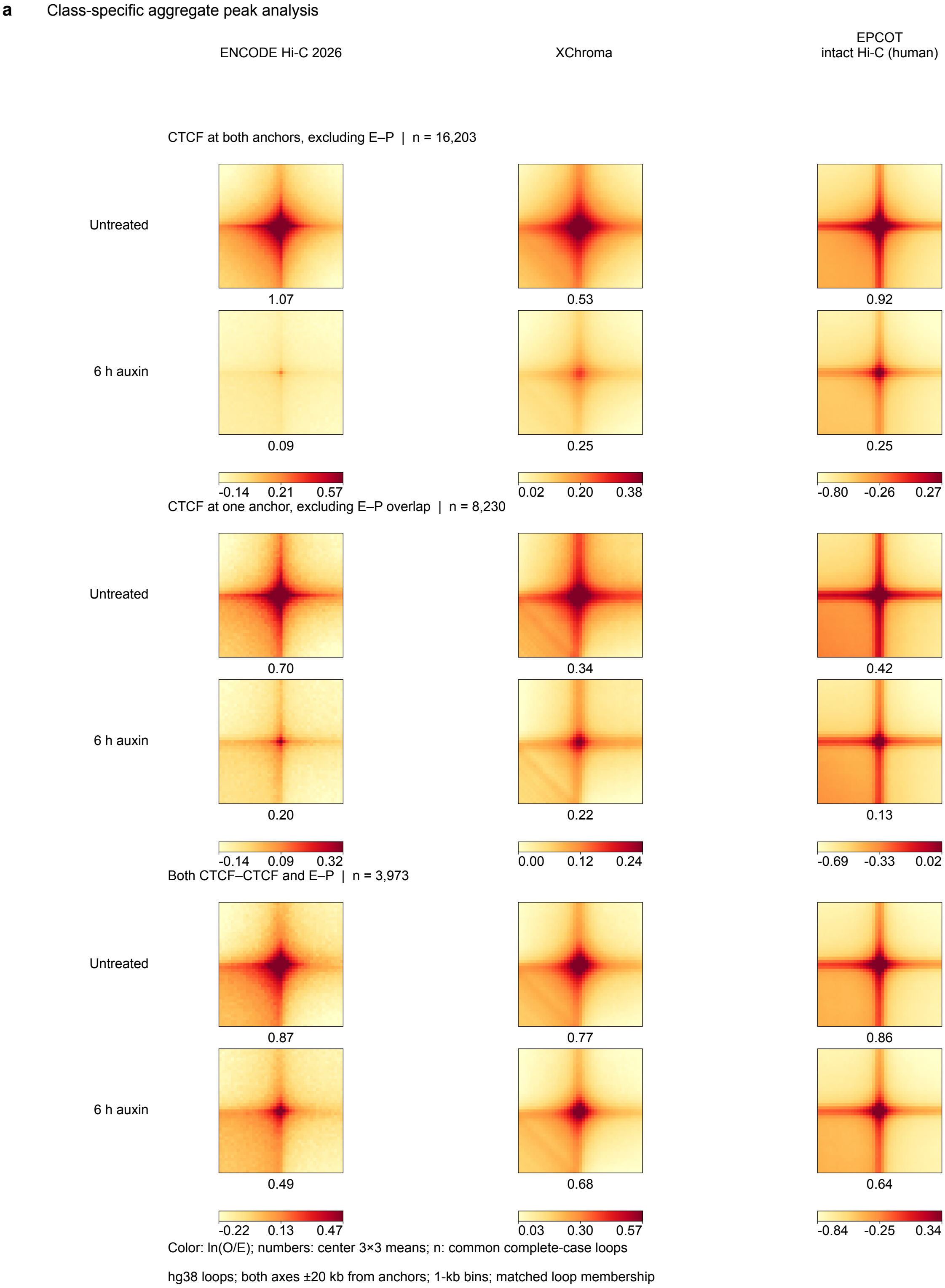

**Supplementary Figure 57 | Loops with CTCF-annotated anchors after CTCF depletion. a**, Class-specific APA for measured Hi-C, XChroma, and EPCOT's human intact Hi-C head: CTCF at both anchors excluding enhancer–promoter overlap ($n = 16{,}203$), one CTCF anchor excluding overlap ($n = 8{,}230$), and both CTCF–CTCF and enhancer–promoter annotations ($n = 3{,}973$). All sources and conditions use the same loops and finite pixels. Untreated and 6-h maps share color limits within each class and source. Numbers indicate central $3 \times 3$ mean $\ln(\mathrm{O/E})$. Patches span $41 \times 41$ bins at 1 kb.

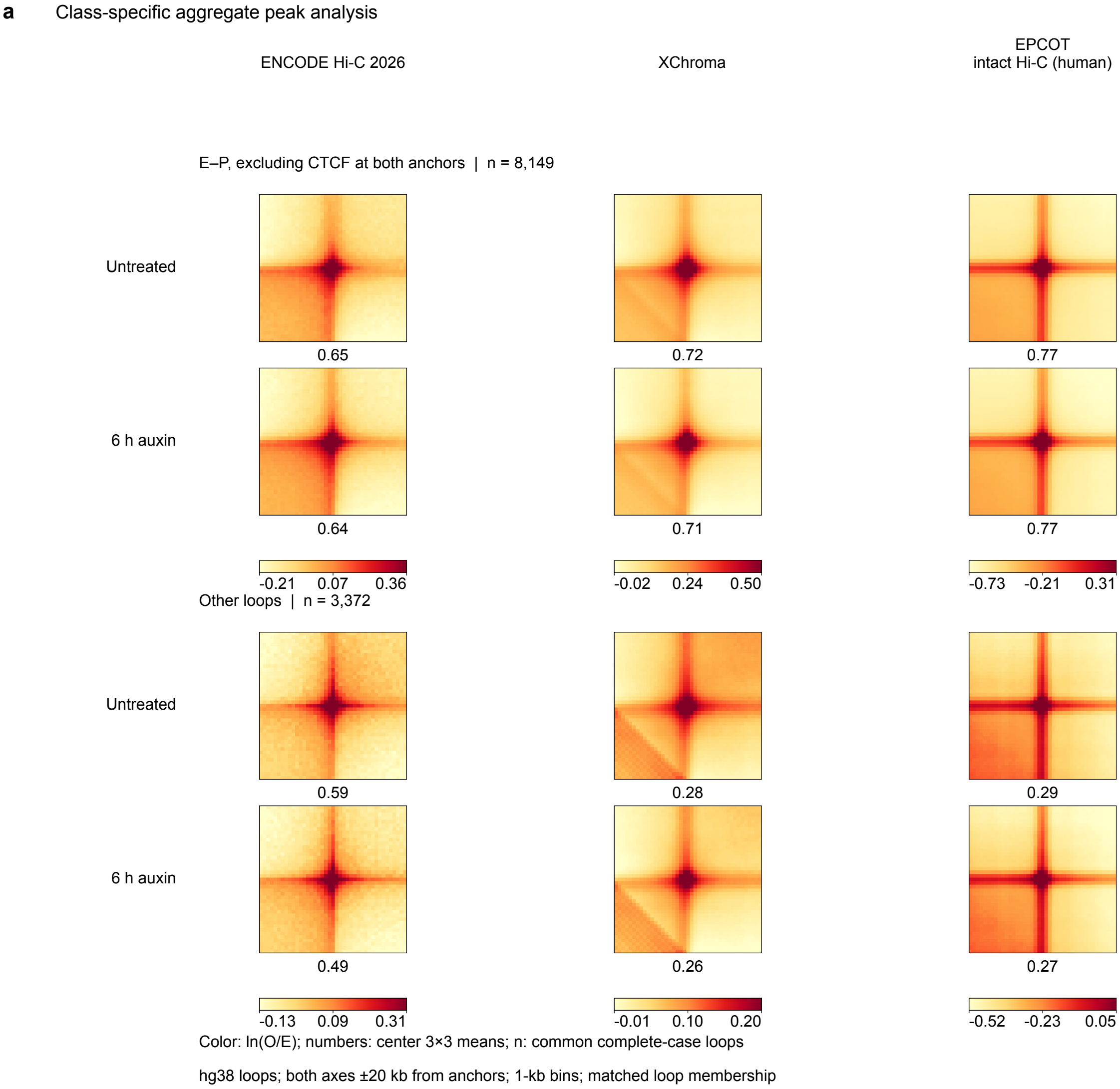

**Supplementary Figure 58 | Enhancer–promoter and other loop classes after CTCF depletion. a**, APA for enhancer–promoter loops excluding CTCF at both anchors ($n = 8{,}149$) and other loops ($n = 3{,}372$), comparing measured Hi-C, XChroma, and EPCOT's human intact Hi-C head on matched loops and finite pixels as in Supplementary Figure 57. The five classes partition 39,927 eligible loops from all 101,225 annotated ENCODE calls. Eligibility requires a 22–440-kb span, a complete patch within a native EPCOT tile and both XChroma parent windows, and at least one central pixel finite in all six source–condition combinations. Each aggregate pixel uses the same finite contributors across all six combinations; per-pixel counts are retained.

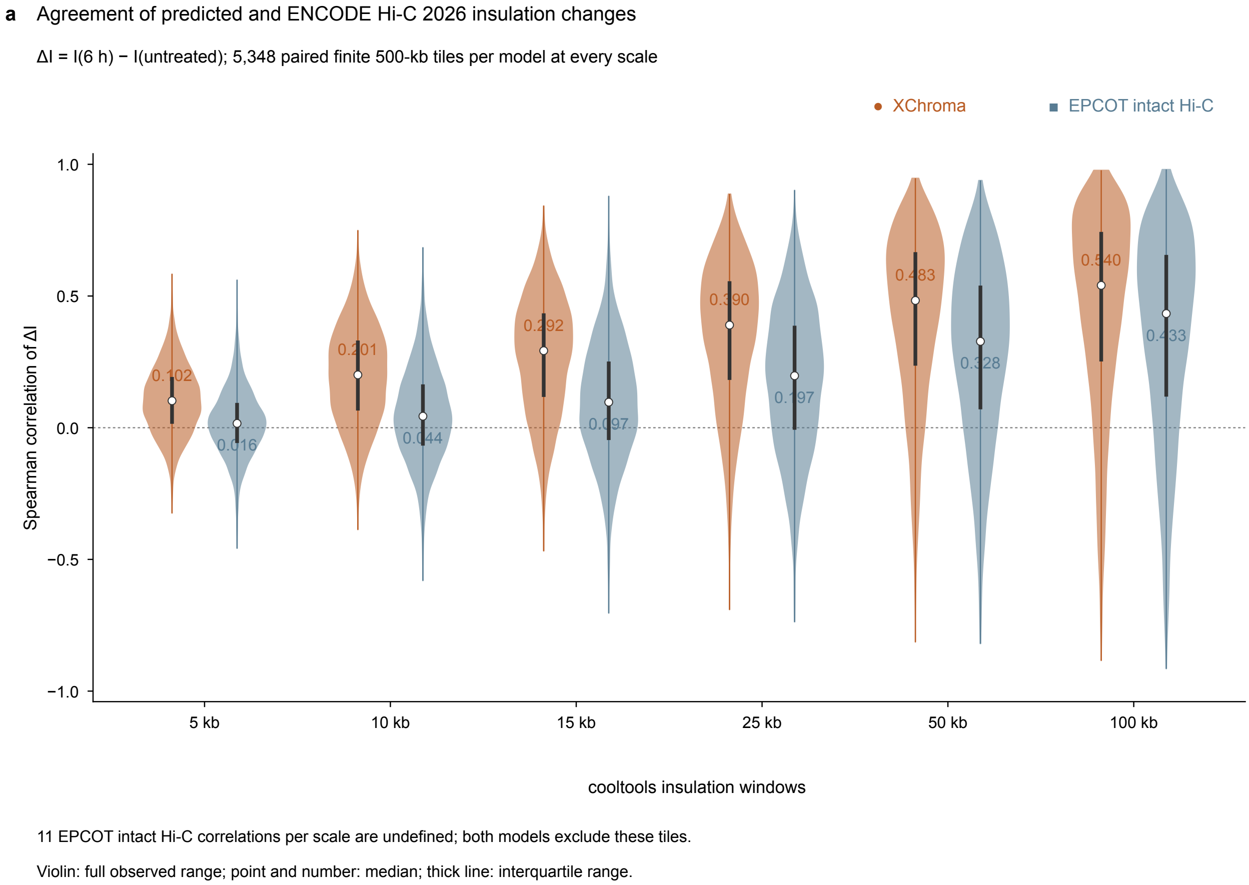

**Supplementary Figure 59 | Agreement of predicted and measured insulation changes.** **a**, Per-tile Spearman correlation between predicted and measured changes in insulation, $\Delta I = I_{6\mathrm{h}} - I_{\mathrm{un}}$, for cooltools diamond windows of 5–100 kb. XChroma and EPCOT's default human intact Hi-C head use the same 5,348 tiles with finite correlations at every scale; 11 tiles with undefined EPCOT change correlations are excluded from both models. Violins span the full observed ranges; white points and numbers denote medians, and thick lines denote interquartile ranges. Figure 5c instead reports agreement with measured insulation within each condition at the 10-, 25-, and 50-kb diamond windows. Details of normalization and common support are given in Supplementary Methods.

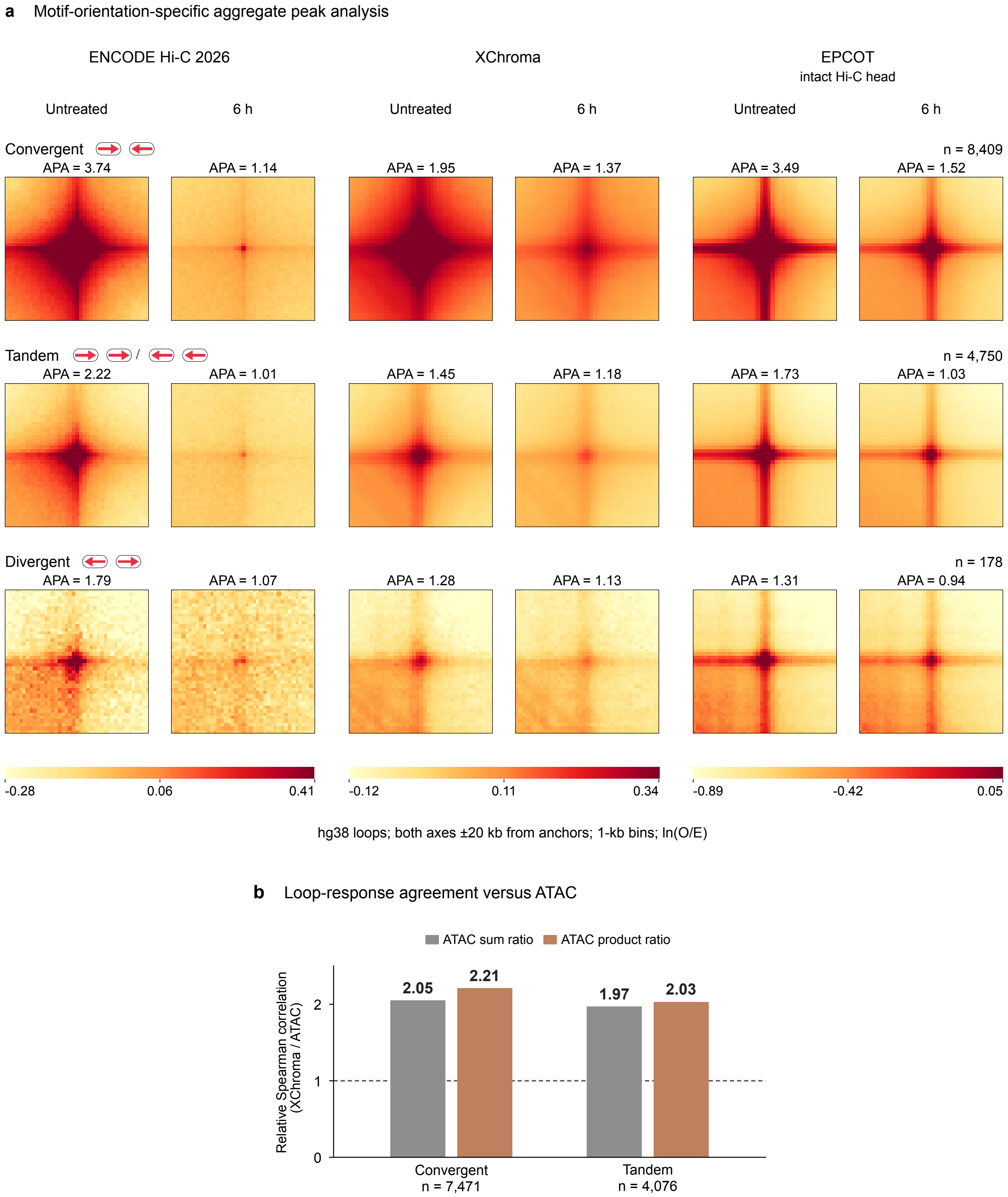

**Supplementary Figure 60 | CTCF-motif orientation and accessibility-only loop-response comparisons.** **a**, APA stratified by CTCF motif orientation for measured Hi-C, XChroma, and EPCOT's human intact Hi-C head. Convergent ($n = 8{,}409$), tandem ($n = 4{,}750$), and divergent ($n = 178$) groups use the same loops and finite pixels across all six source–condition combinations. Patches span ±20 kb at 1-kb resolution and show ln(O/E), with pooled 2nd–98th percentile color limits shared across orientations and conditions within each source. APA values are the exponential of the central $3 \times 3$ mean ln(O/E), as in Fig. 5d. **b**, Ratio of XChroma to ATAC-only Spearman correlations with measured loop changes in convergent ($n = 7,471$) and tandem ($n = 4,076$) CTCF loops. ATAC baselines compare the sum or product of anchor accessibility between 6 h and untreated. The dashed line indicates equal performance. Cohort definitions and response operators are in Supplementary Methods.

### Supplementary Notes

#### Supplementary Note 1 | Why the decoder learns its kernel spacings

The encoder holds 3.34 M parameters (89.4 %), the decoder 397 k (10.6 %), and the output projection 341, of a total of 3.74 M.

The encoder follows established practice, whereas the architectural modification is confined to the decoder.

A contact map at 1-kb resolution places two interacting loci hundreds of bins apart (a 250-kb contact spans 250 bins), so a decoder block must relate positions that no small kernel reaches. The standard remedy is a dilation ladder: successive blocks apply the same kernel at geometrically increasing spacings, so the receptive field grows without adding parameters. Hand-specified spacings fix the sampling positions within each block a priori.

We instead let each block learn where its kernel taps sit. Tap positions are continuous parameters, interpolated bilinearly onto the four surrounding lattice positions so that gradients reach them. Each block learns its own set. The dilation ladder remains fixed; sampling positions within each kernel are learned. Except for the depthwise convolution, the block matches a ConvNeXt block, allowing the ablation to isolate the spacing mechanism. The ablation in Fig. 1c holds everything but the block type constant.

Figure 1e illustrates the sampling geometry of one convolution at dilation $d = 1$: a fixed $3 \times 3$ grid for CNN, a fixed $7 \times 7$ grid for ConvNeXt, and nine continuously positioned taps with bilinear interpolation for DCLS. The schematic depicts the sampling geometry; learned tap positions are shown in Supplementary Figure 34.

Tap-coordinate optimization is described under Model training in the Supplementary Methods.

#### Supplementary Note 2 | Spatial-scale composition and whole-map correlation

Whole-map Pearson correlation summarizes agreement across spatial scales. Supplementary Figure 4 examines how the distribution of contact-map variation relates to this agreement, through component variance (a), component-only correlations (b), and additive correlation contributions (c). All three panels use the same 60 windows from four human cell lines. Within each window, statistics use the same pixels finite in the measured map $Y$ and prediction $P$, as described in Supplementary Methods.

**Component variance (Supplementary Fig. 4a).** For either measured or predicted map $X$, let $G_\sigma X$ denote finite-mask-normalized Gaussian smoothing with standard deviation $\sigma$ in kilobases. With $(\sigma_0, \ldots, \sigma_4) = (0.8, 1.6, 3.2, 6.4, 12.8)$, define

$$
\begin{aligned}
C_0(X) &= X - G_{\sigma_0} X, \qquad C_5(X) = G_{\sigma_4} X, \\
C_j(X) &= G_{\sigma_{j-1}} X - G_{\sigma_j} X \quad (j = 1, \ldots, 4).
\end{aligned}
$$

The six components sum to $X$ and are displayed from smooth to fine, $C_5$ to $C_0$. Each displayed share is

$$
v_j(X) = 100 \, \frac{\operatorname{Var}[C_j(X)]}{\sum_{k=0}^{5} \operatorname{Var}[C_k(X)]}.
$$

The smoothest component had a median share of 95.7% in predictions and 26.2% in measured maps. These percentages describe the relative variances of the six components. Their sum-of-variances denominator excludes the covariance terms between these overlapping components. Panels b and c quantify agreement with the measured Hi-C maps.

**Component-only correlations (Supplementary Fig. 4b).** For the prediction, let $L = C_5(P) = G_{12.8} P$ and $H = \sum_{j=0}^{4} C_j(P) = P - L$. Thus the smooth component in b and c is the leftmost component in a; the fine residual combines the other five components. We compared $P$, $L$, and $H$ with the same original measured map $Y$. Median Pearson correlations were 0.377, 0.363, and 0.207, respectively. Whole-map agreement therefore largely persisted after removing fine detail from the prediction. Each component-only correlation uses its own standard deviation; panel c uses a shared denominator to obtain additive contributions.

**Additive correlation contributions (Supplementary Fig. 4c).** To quantify each component's contribution, linearity of covariance gives

$$\mathrm{Cov}(Y, P) = \mathrm{Cov}(Y, L) + \mathrm{Cov}(Y, H).$$

Using the standard deviations of the original measured and predicted maps for both terms yields

$$r(Y, P) = q_L + q_H, \qquad q_L = \frac{\mathrm{Cov}(Y, L)}{\mathrm{SD}(Y)\,\mathrm{SD}(P)}, \qquad q_H = \frac{\mathrm{Cov}(Y, H)}{\mathrm{SD}(Y)\,\mathrm{SD}(P)}.$$

This covariance identity applies to the overlapping components on the same pixels. Each signed term quantifies its contribution to whole-map correlation. Median contributions were 0.314 for $q_L$ and 0.051 for $q_H$; $q_L$ exceeded $q_H$ in 51 of 60 windows. Smooth patterns therefore contributed more to whole-map correlation in most windows. Within each map, the six variance shares in a sum to 100%; within each window, the two contributions in c sum to $r(Y, P)$. The displayed medians summarize each quantity across windows.

The 12.8-kb Gaussian split is a diagnostic control, distinct from the narrower DoG filter used in the benchmark. Together, panels a–c show that agreement in broad patterns can persist after fine detail is removed. DoG-based comparisons (Supplementary Figs. 3–21) and loop analyses assess local contact structure directly.

**Controlled smoothing of experimental maps (Supplementary Fig. 5a–c).** We next compared two independent mESC Micro-C pools to assess how evaluation responds to controlled smoothing. The example in panel a shows focal loop enrichment in both original pools; panels b,c summarize the fixed 230-window cohort. With pool B fixed as reference, 2-kb smoothing of pool A increased median Pearson correlation from 0.230 to 0.365 for whole maps and from 0.397 to 0.409 for DoG features. At 6 kb, local structure was blurred: whole-map correlation remained above the original value at 0.356, whereas DoG correlation fell to 0.287. Relative to the original map, whole-map Pearson increased while DoG Pearson decreased in 209 of 230 windows (90.9%). Exchanging the pools gave the same paired response in 221 windows (96.1%); Spearman correlations behaved similarly. Thus, light smoothing improved agreement through denoising, whereas stronger smoothing reduced fine-structure agreement despite a higher whole-map score. Under strong smoothing, DoG agreement captured the loss of local structure that whole-map correlation overlooked.

#### Description of Supplementary Tables

The three supplementary tables are supplied as three Excel workbooks, with related data in named worksheets. Row counts exclude column headers.

**Supplementary Table 1 | Dataset sources.** Training, benchmark, developmental, and editing contact-map sources, with accession identifiers and contact counts where available (`Contact_maps`, 14 rows), and accessibility and ChIP-seq sources (`Accessibility_ChIP`, 27 rows). The ESC single-cell ATAC-seq aggregate and day-1 PGCLC Multiome source are listed separately from the published bulk ATAC-seq series. Germline contact maps are described by Nagano et al.[114].

`SupplementaryTable1.xlsx`.

**Supplementary Table 2 | Model training configuration.** Input geometry, preprocessing, optimization, chromosome partitions, objective, and hardware (`Training_configuration`, 14 rows). The main prediction model is defined in Methods.

`SupplementaryTable2.xlsx`.

**Supplementary Table 3 | Regulatory-element deletion reagents, genotypes, and phenotypes.** Guide oligonucleotides (`Guide_RNAs`, 28 rows), genotyping primers (`Genotyping_primers`, 28 rows), and expected products and deletion lengths (`Genotyping_reactions`, 7 rows). Clone genotypes include internal-amplicon genomic qPCR relative to wild type (`Clone_genotypes`, 25 rows). Phenotypes include all ten deletion clones and wild type: *T* expression means and sample standard deviations from RT-qPCR in mESCs and day-2 PGCLCs, and two day-4 flow-cytometry measurements with their mean (`Deletion_phenotypes`, 11 rows). Expression is relative to the stage-matched wild type; induction values are absolute percentages of Blimp1–mVenus-positive cells (wild-type mean, 23.3%). Asterisks identify clones in Fig. 3f. RNA-sample counts and summary calculations are defined in Supplementary Methods.

`SupplementaryTable3.xlsx`.
